# Evidence-weighted taxonomic classification of ancient metagenomes with TackleBox: Fillet

**DOI:** 10.64898/2026.12.09.771494

**Authors:** Tyler J. Murchie, Libby Natola

## Abstract

Ancient environmental DNA (aeDNA) preserves molecular fossils of entire past ecosystems, yet its reads are among the hardest in genomics to classify: ultrashort, deaminated at their termini, often matching multiple relatives equally well, and queried against incomplete reference databases. Fast k-mer classifiers yield abundant false species assignments, whereas strict alignment workflows are slow and overly conservative—our own Map-filter→BLASTn→MEGAN approach classified only 13.4% of unique reads across four simulated libraries (∼4.6 M read pairs). Here, we present TackleBox: Fillet (pronounced “fill-eh”), an open-source, end-to-end taxonomic classification pipeline with an interactive MEGAN-like browser. Fillet preprocesses then screens reads with KrakenUniq, builds kingdom-aware batch databases, aligns full reads with LAST using a damage-aware substitution matrix, and classifies them via RELIC-LCA (*Read Evidence-weighted Likelihoods for Inferred Classification*), which weighs candidate alignments continuously and assigns each read at the deepest supported rank. Across fourteen simulated ancient metagenomes with read-level ground truth, Fillet classified 85.8% of unique reads—67.6% to genus or better—while placing only 0.19% of calls on a wrong branch. On six pooled simulated Yukon libraries, Fillet recovered more correct lineages than any tested comparator (TAS-FN 0.85 vs. 0.08–0.63 for BLASTn→MEGAN, Kraken 2, MALT, and aMeta) while matching the wrong-branch rate of the strictest workflow (0.03% vs. 0.04% for BLASTn→MEGAN) without needing to reduce taxonomic scope. On four like-for-like calibration libraries, Fillet classified 89.6% of unique reads versus 76.7% for megablast→MEGAN, with wrong-branch assignments of 0.025% versus 0.270%. Among non-bacterial reads, Fillet recovered the correct genus or better for 49.0% of unique input versus 25.4% for megablast→MEGAN. Fillet’s seven-library batch required ∼72 CPU-hours per library, compared with up to 1,603 CPU-hours for BLASTn. Every called taxon carries an evidence tier (T1–T6) integrating damage, coverage, posterior support, read count, blank controls, and ecological plausibility. Across 1,242 taxon calls, only seven were false positives (four species-rank, three genus-rank), all restricted to sister genera within the correct family and occurring exclusively in the five non-calibration libraries (7 of 548 taxa vs. 0 of 694 in the nine calibration libraries).

## Introduction

Ancient environmental DNA (aeDNA) from sediments and coprolites can preserve molecular traces of entire past ecosystems—the plants, animals, fungi, and microbes that lived, died, and were buried at a site—which can yield transformative ecological and evolutionary insights (Capo et al., 2021; Crump, 2021; Fernandez-Guerra et al., 2025; Giguet-Covex et al., 2023; Heintzman et al., 2023; Kjær et al., 2022; Murchie, Cocker, et al., 2026; Murchie, Emery, et al., 2026; Murchie, Giguet-Covex, et al., 2023; Murchie, Kuch, et al., 2021; Murchie, Monteath, et al., 2021; Pedersen et al., 2015; Slon et al., 2017; Wang et al., 2021; Willerslev et al., 2014). Determining which species were present, when they lived, and whether their DNA is genuinely ancient depends on individual read-level taxonomic assignments. Yet few sequences in genomics are harder to classify than aeDNA. Ancient fragments are typically short (30– 60 bp), so a read frequently matches several close relatives equally well, and an exact match to a conserved plastid or ribosomal region reveals little about its species of origin. Post-mortem cytosine deamination leaves C-to-T substitutions at 5’ ends and, in double-stranded libraries, G-to-A substitutions at 3’ ends (Briggs et al., 2007; Dabney, Knapp, et al., 2013; Dabney, Meyer, et al., 2013; Sawyer et al., 2012)—creating a central paradox in which the very signal that authenticates a molecule as ancient can tip its best alignment toward an incorrect relative. Compounding these challenges, aeDNA reads are searched against reference databases that are taxonomically uneven, occasionally mislabeled, contaminated, and incomplete for many extinct or understudied lineages (Mukherjee et al., 2015; Steinegger & Salzberg, 2020). Metagenomically, there may be thousands of individual species represented in a single aeDNA sample, some outside of their previously understood biogeographical ranges, and modern airborne eDNA may be intermixed with an ancient signal, all complicating confidence in taxonomic classifications and interpretive judgements. Every call is therefore a statistical judgment about how far down the tree of life a short, damaged read can be reliably placed against an imperfect reference.

The field has largely navigated this trade-off through two paradigms, each carrying a steep cost. K-mer classifiers such as Kraken 2 and KrakenUniq search massive databases rapidly (Breitwieser et al., 2018; Wood et al., 2019), but on short, damaged fragments they routinely report taxa that were never present. This is less of a problem when studying discrete tissues with the identity of a primary endogenous host as the primary question, but becomes a larger issue with complex metagenomic samples and questions. Alignment followed by lowest-common-ancestor (LCA) assignment—using BLAST with MEGAN or MALT (Camacho et al., 2009; Herbig et al., 2016; Huson et al., 2007)—improves specificity, and dedicated ancient-DNA workflows such as HOPS, aMeta, quicksand, and Holi (pairing ngsLCA with metaDMG) integrate post-assignment authentication metrics (Hübler et al., 2019; Michelsen et al., 2022; Pedersen et al., 2021; Pochon et al., 2023; Szymanski et al., 2025; Wang et al., 2022). While these pipelines have made sedimentary aeDNA routine, rigid LCA parameters in tools such as MEGAN act like step-function cliffs: a read just inside a threshold receives a species call, whereas its near-twin just outside collapses to a broad higher rank. Consequently, strict Map-filter→BLASTn→MEGAN workflows used in our own palaeoecological reconstructions (Murchie, Cocker, et al., 2026; Murchie, Kuch, et al., 2021; Murchie, Monteath, et al., 2021) achieve high taxonomic trustworthiness precisely by discarding most of the dataset. In statistical terms, false positives act as Type I errors—falsely claiming an organism was present—which distort ecological reconstructions far more severely than Type II errors (false negatives), which merely leave gaps in the record. However, avoiding Type I errors with strict Map-filter→BLASTn→MEGAN left only ∼15% of unique input reads classified here (against `nt` 2026-06-11) and 10.3% in our earlier Yukon benchmark (`nt` 2024-04-09) (Murchie, Cocker, et al., 2026). What is needed is comparable Type I error control without sacrificing ∼85% of the sequencing data.

Existing classifiers fall short of this balance because they decouple ancient-DNA properties from the classification step itself. Post-mortem damage is typically evaluated post hoc as a filter or summary statistic rather than informing candidate competition during read placement (Michelsen et al., 2022; Skoglund et al., 2014). Most tools also weight all exact matches equally, giving a conserved locus shared across orders (such as *rbcL* or 16S) the same credit as a lineage-specific diagnostic sequence (Breitwieser et al., 2018; Huson et al., 2007), while uncurated reference gaps can multiply wrong calls tenfold (Results). Furthermore, many aDNA pipelines target narrow taxonomic slices (pathogens, microbes, mammalian mitogenomes, or eukaryotes), whereas palaeoecological reconstruction requires classifying whole multi-kingdom communities in a single pass. Finally, summary taxon tables rarely expose the underlying alignments, damage patterns, and coverage profiles, forcing readers—particularly outside the field—to accept species lists on trust.

To integrate ancient-DNA evidence directly into multi-kingdom classification, we present TackleBox: Fillet (Fig. 1), an open-source pipeline and interactive MEGAN-like browser built on three core principles:

1. Evidence-weighted descent (RELIC-LCA): Rather than applying hard thresholds, RELIC-LCA sums continuous evidence up the NCBI taxonomy and descends from the root only while a single clade clearly leads—placing ambiguous reads at their shared ancestor rather than guessing or discarding them (favoring a conservative form of Type II over Type I errors), while crediting terminal deamination mismatches back during candidate competition.
2. Batch-tailored, uniqueness-weighted references: A KrakenUniq pre-screen nominates candidate taxa across a sample batch (the candidates are pooled across all libraries in the batch so that a single compact database serves every sample), from which a kingdom-aware curation module (RefKing) extracts eukaryote organelle genomes, barcode markers, and complete microbial genomes (excluding eukaryotic nuclear genomes at this time to prevent database bloat and cross-species false positives errors)—weighted by sequence uniqueness across taxonomic orders—to build a compact, high-specificity alignment database.
3. Auditable, per-taxon evidence: Damage profiles, reference coverage, posterior support, blank-control comparisons, and ecological plausibility travel with every call into a single portable SQLite file, enabling users to inspect any taxon evidence tier (T1–T6) or node down to individual base alignments.

**Fig 1.**
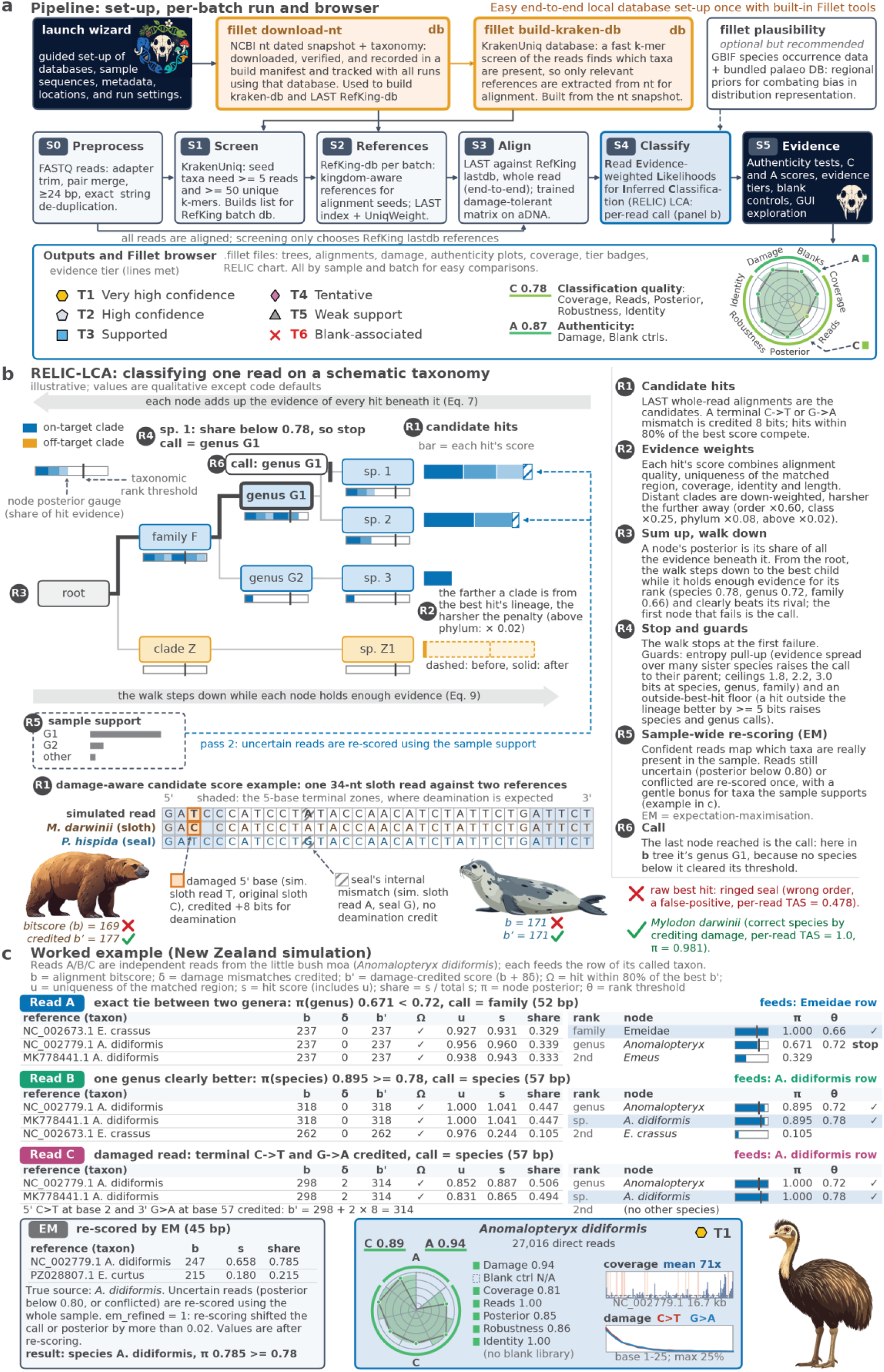
The TackleBox: Fillet pipeline. From set-up to browser and how RELIC-LCA classifies a read. (**a**) Fillet builds its own databases, runs six per-batch stages (S0-S5) and opens the results in a browser that reports, for every taxon, a classification score (C), an authenticity score (A) and an evidence tier (T1, strongest, to T6, likely contaminant). (**b**) RELIC-LCA on a schematic taxonomy: hit evidence is summed up the tree, and the walk descends from the root while each node holds enough of it. Inset: a 34-nt sloth read whose damaged 5’ base lets a ringed seal outscore it (171 vs 169) until the damage credit restores the sloth (177). (**c**) Worked example from the simulated NZ library: three independent moa reads, one EM re-scored read and the resulting taxon row.

Fillet is the analytical core of TackleBox, our open-source software suite for targeted palaeogenomics alongside FlyGuide (regional species lists and reference curation), Spinner (database decontamination and deduplication), FlyForge (custom bait design), MetaMerge (ensemble classification support), BenchMark (compute profiling), and PalaeoSCOPE (end-to-end scalable oligonucleotide bait design, in development). The suite draws on our Hakai Institute wet-lab training analogy: targeted ancient DNA research is like fishing, where each tool in the tackle box helps catch the DNA of interest. Yet catching the DNA is only half the work; what matters metagenomically is how the catch is prepared. Fillet is the kitchen knife, and the dish we aim for is sushi—where every cut is clean, nothing of value is wasted, and the diner can see every ingredient on the plate. In practice, this means naming every read at the deepest rank its evidence supports, serving every taxon alongside its damage, coverage, and ecological plausibility, and providing an authenticity case traceable back to raw alignments.

We benchmarked Fillet across fourteen simulated ancient metagenomes spanning eight globally distinct ecosystems with known read-level truth. In this preprint, we compare Fillet against newly run nf-core/eager→BLASTn→MEGAN and nf-core/eager→megablast→MEGAN workflows, alongside archived evaluations of Kraken 2, MALT, aMeta (KrakenUniq and MALT), and Holi Murchie, Cocker, et al. (2026) (Fig. 2). Complete cross-method runs across all fourteen libraries—plus a blinded 390-taxon community (SEA390) and direct comparisons with quicksand, euka, and metaJAM (eleven comparators in total)—are underway for the full journal submission. In the comparisons completed to date, Fillet classifies a larger fraction of unique reads than any tested comparator while maintaining a false-positive rate as low as the strictest alignment pipelines.

**Fig 2.**
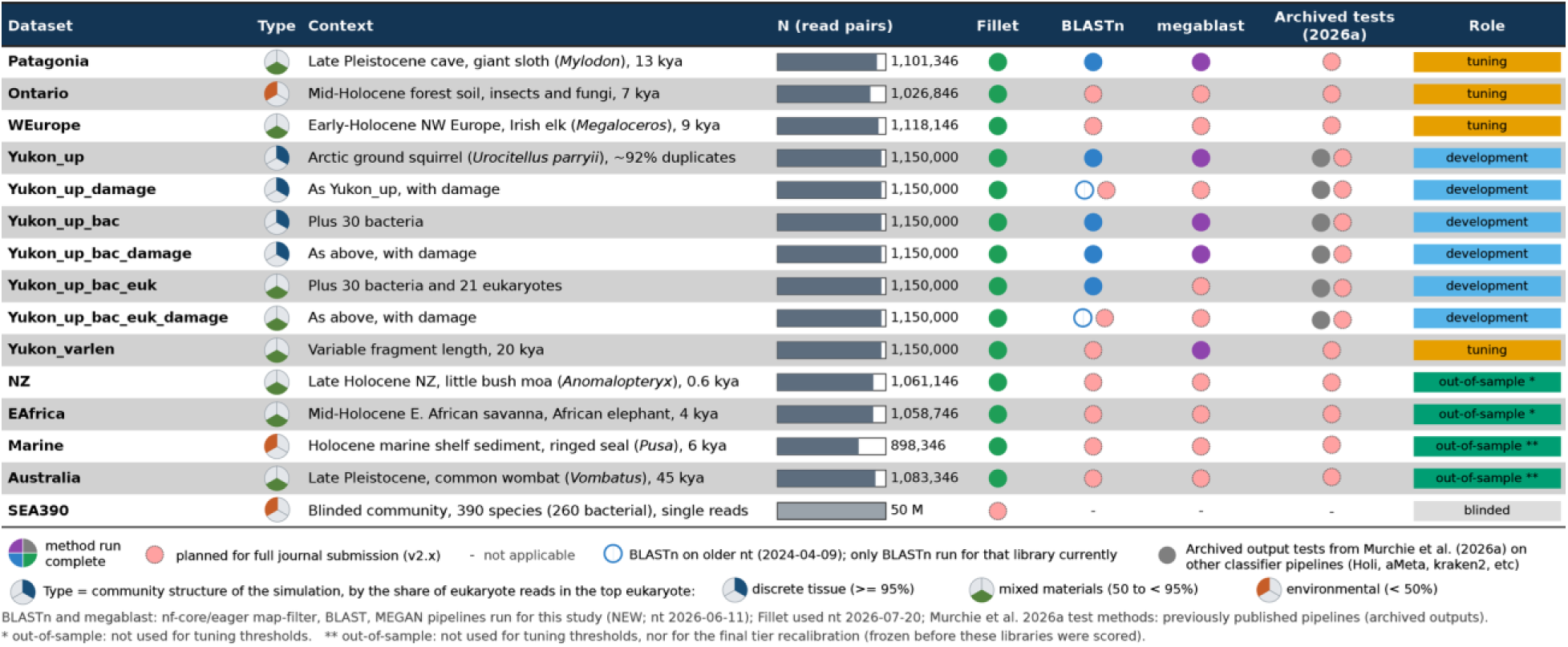
Multi-region metagenomic simulated libraries and classification state. See Tables S8, S13 and S14. Archived tests from previous coprolite aeDNA supplement (Murchie, Cocker, et al., 2026).

## Results

### Fillet classification evidence support

Fillet screens reads, builds a kingdom-aware reference subset from NCBI nt for detected candidate taxa, aligns full reads end-to-end with LAST using a damage-aware substitution matrix, and classifies reads via RELIC-LCA (Fig. 1). Two properties distinguish this classifier from thresholded LCA tools. First, each candidate hit receives a continuous evidence score, and in libraries flagged as ancient, terminal 5’ C-to-T or 3’ G-to-A mismatches are credited back (restoring the bitscore and identity that deamination would otherwise cost) during candidate competition so post-mortem deamination does not exclude the true taxon (Eqs. 3–5; *Methods*). Second, classification proceeds as a posterior-gated walk down the taxonomy that advances only while the leading child holds a rank-specific posterior share and clears its runner-up by a margin (Eqs. 7–10). Because LAST’s default local alignment clips terminal mismatches—preventing mismatches in the first two aligned bases and depressing measured 5’ C-to-T rates 1.9–4.5-fold below simulated levels—Fillet enforces whole-read alignment (*Methods*) to preserve damaged termini.

**Evaluation metrics** (*Methods*, Eqs. 18–23)

A call is *exact* when assigned at or below the true taxon, *near* when correct at genus rank (including a wrong species within the correct genus), and *ancestor* when correct at family rank or above; *exact* plus *near* denotes "correct to genus or better." A *wrong-branch* call (false positive, FP) shares an ancestor only above genus with the truth. For a read simulated from *Ursus arctos*, for example, a call to *U. arctos* is exact; a call to the genus *Ursus* is near; a call to the family Ursidae or the order Carnivora is an ancestor call; and a call to a different bear genus (e.g., *Ailuropoda*) or to a canid is a wrong-branch call. TAS (taxonomic accuracy score) and TAS-FN (penalizing unclassified reads as zero) measure mean lineage recall minus divergence across classified reads and across all unique input reads, respectively, while the false-discovery proportion (FDP) is the wrong-branch share of classified reads.

### Benchmark design

Methods were evaluated on gargammel-simulated ancient metagenomes (Renaud et al., 2017) with read-level ground truth (one source taxon per read pair; *Methods*). The fourteen regional datasets (Fig. 2) span Patagonia, Ontario, Western Europe (WEurope), New Zealand (NZ), East Africa (EAfrica), Marine (Arctic/North Atlantic), Australia, and seven Yukon libraries (an Arctic ground squirrel host with and without added bacteria, eukaryotes, damage, and variable fragment lengths), totaling 15.4 million read pairs (12.7 million unique after deduplication) across 543 library–taxon entries and 164 distinct species (Supplementary Table S13). Classifier defaults and initial evidence-tier thresholds were calibrated on nine libraries (Patagonia, Ontario, WEurope, Yukon_varlen, Yukon_up, Yukon_up_damage, Yukon_up_bac, Yukon_up_bac_damage, and Yukon_up_bac_euk); Yukon_up_bac_euk_damage was part of the development set but excluded from calibration. NZ and EAfrica served as out-of-sample tests for classifier defaults and initial tiers, though they informed a subsequent recalibration of how tiers penalize stacked coverage (*Methods, Evidence tiers*). Marine and Australia were held out until classifier parameters and the recalibrated tier rules were frozen. The later T1 safeguard was fitted across all fourteen libraries. Head-to-head comparator analyses use the calibration libraries completed by the BLASTn/megablast workflows to date (four like-for-like libraries and five of the six pooled Yukon libraries); full cross-method runs across all fourteen datasets plus a blinded 390-species, 50-million-read challenge (SEA390) are currently running and are planned for journal submission following Fillet v1.1.1+ tuning (Fig. 2).

### True/False Positives and True/False Negatives

Tracking the fate of every input read pair across the four non-duplicate-dominated Yukon libraries (4.6 M read pairs; Fig. 3) highlights the precision–recall gap across classifiers. Fillet assigned 51.6% of input read pairs to the exact species, 14.8% to the correct genus, and 12.5% to a valid higher ancestor (78.9% total true positives, with eukaryotic reads driving most ancestor-rank calls). Only 0.36% fell into the read-level false-positive group (0.33% wrong species within the correct genus and 0.026% wrong higher-rank branch), while 15.4% were removed as PCR duplicates (true negatives), 4.6% remained unclassified, and 0.7% were removed before alignment by the adapter-remnant filter (false negatives). By contrast, k-mer and unconstrained pipelines placed substantially larger fractions in the false-positive group—Kraken 2 (1.6%), aMeta + MALT (8.7%), aMeta + KrakenUniq (33%), and Holi (21% within N, plus 909% of N in surplus counts; *Methods*)—whereas strict eukaryote-only BLASTn (nt 2024-04-09; 0.007%) and MALT (0.086%) achieved minimal false positives only by leaving the vast majority of reads unclassified or out of scope.

**Fig 3.**
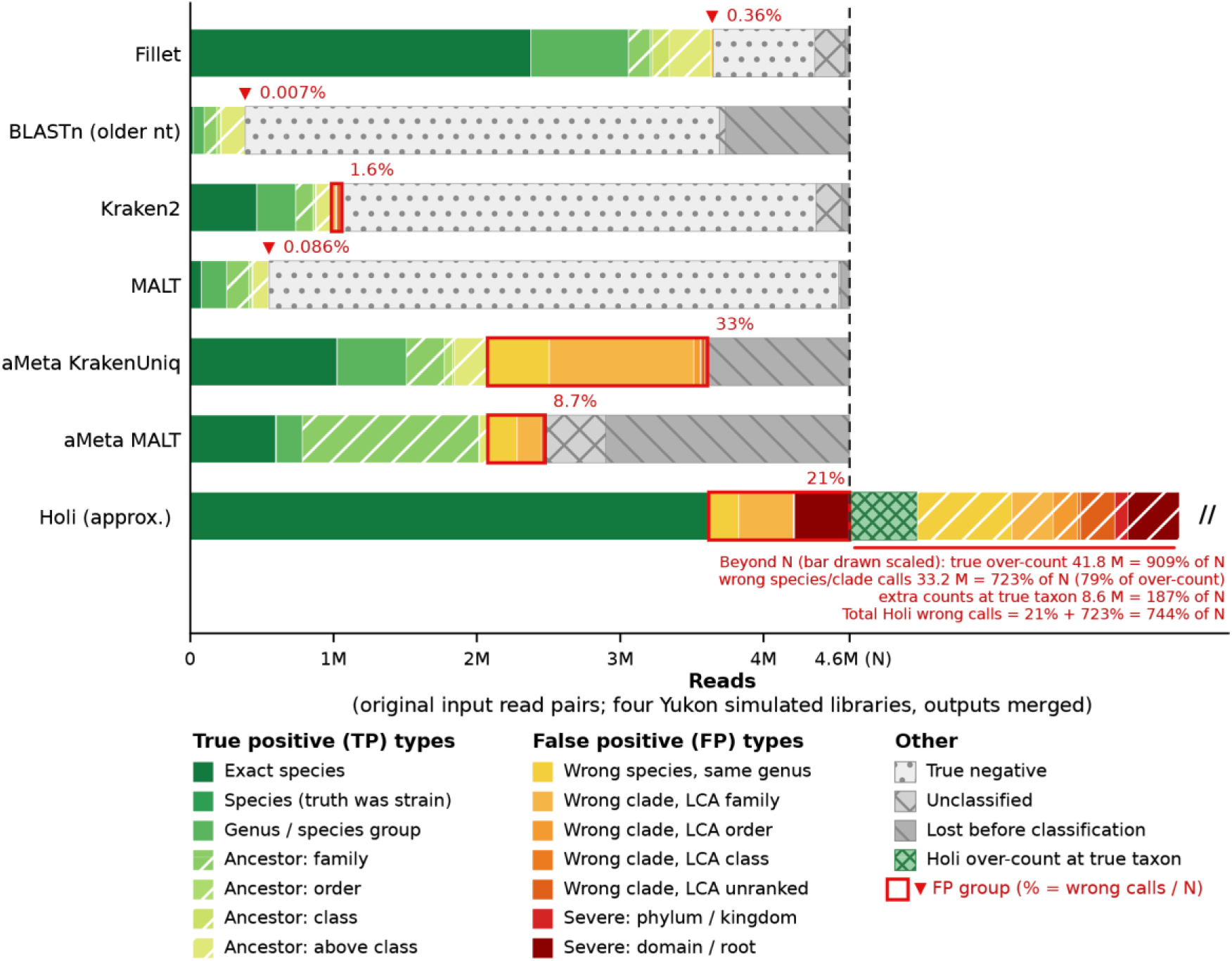
Read fate per method. Pooled over four Yukon libraries (Yukon_up_bac, Yukon_up_bac_damage, Yukon_up_bac_euk and Yukon_up_bac_euk_damage; the two *Urocitellus parryii* libraries (up and up_dmg) were excluded due to heavy duplication). Each bar partitions all input read pairs into gradations of true positives, false positives, true negatives, and false negatives. The false-positive group is wrong-branch calls plus the wrong-species calls in the correct genus (Methods, Per-read scoring); its percentage of N is printed beside the bar, and the box (or, if the group is under 0.5% of N, the triangle) marks it. Archived tests from previous coprolite study (Murchie, Cocker, et al., 2026).

### Per-taxon recovery in simulated communities

Across the twelve multi-taxon libraries (excluding the single-source, duplicate-dominated Yukon_up and Yukon_up_damage datasets; 13.1 million read pairs; Fig. 4b), Fillet assigned 80.02% of all input read pairs to a correct lineage, removed 5.75% as duplicates (true negatives), left 13.63% unclassified or filtered (false negatives), and placed 0.60% in the false-positive group (wrong species in the correct genus plus wrong-branch calls), achieving a pooled TAS of 0.913 and TAS-FN of 0.781. Across the six pooled Yukon libraries (Fig. 4a), Fillet outperformed all archived comparators from Murchie, Cocker, et al. (2026) in overall lineage recovery (TAS-FN 0.85 vs. 0.08–0.63). Taxon-by-taxon inspection revealed two predictable sources of reduced recovery: plants simulated from whole plastomes (e.g., *Chusquea culeou*, *Sorghum bicolor*, *Themeda triandra*, *Artemisia annua*) resolved primarily at ancestor ranks (67–80% of deduplicated reads) due to interspecific plastid conservation (Supplementary Table S13), and taxa whose source loci were absent from the batch database (due to a bug that has since been fixed) suffered elevated non-classification or misassignment.

**Fig 4.**
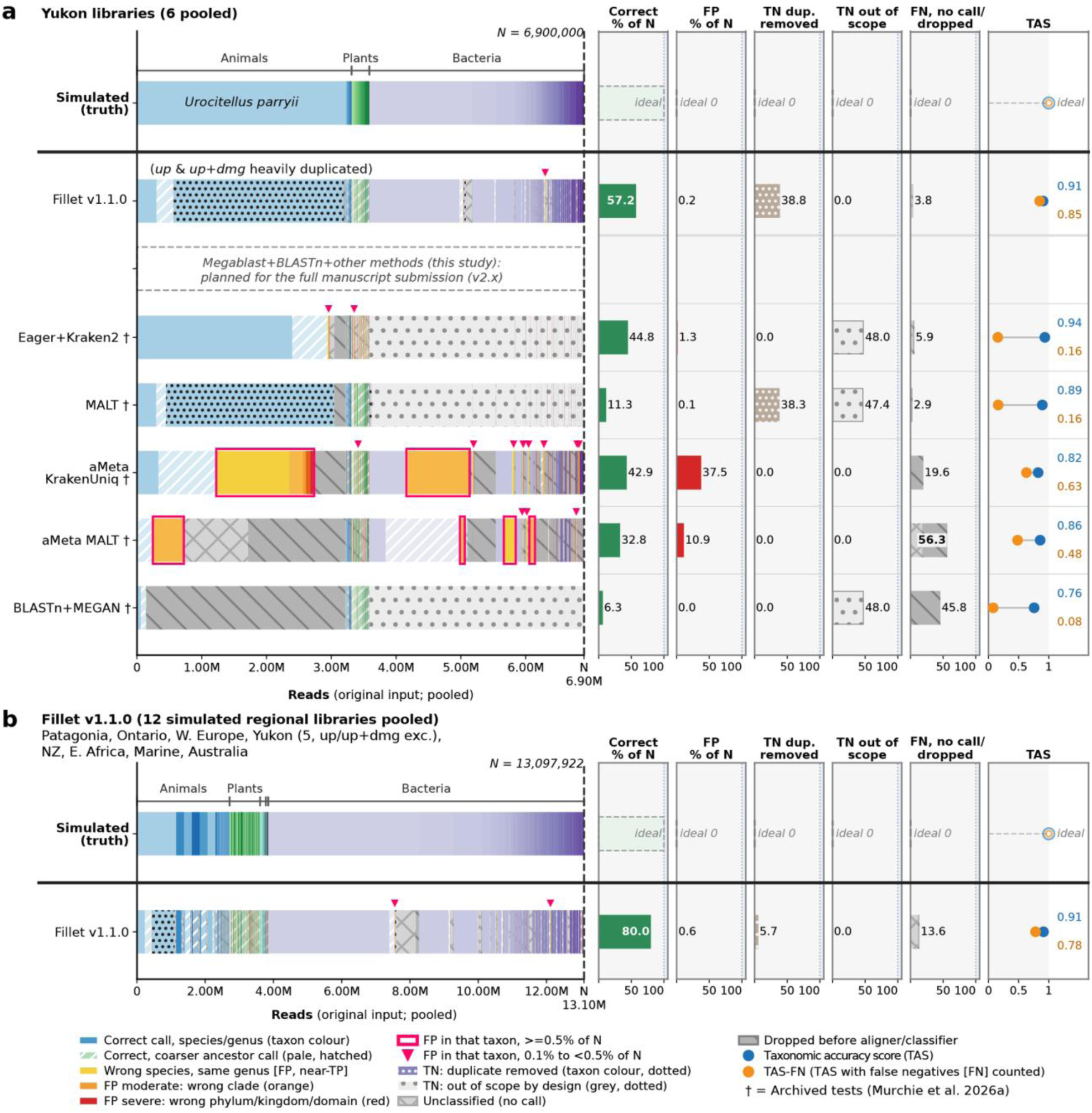
Per-taxon simulated libraries versus recovered reads by method. Each taxon block sits at the same x position in every row of a panel (Simulated = truth; hatching = correct but coarser call). Right-hand panels give percentages of N; the two dots give TAS over classified reads and TAS-FN. Rows are Fillet v1.1.0 and, in panel a, the archived tests of the coprolite study (Murchie, Cocker, et al., 2026), marked with a dagger, which include BLASTn+MEGAN on nt 2024-04-09; the megablast, BLASTn and other methods of this study are planned for the full submission (v2.x). (**a**) Six Yukon libraries pooled (N = 6,900,000). (**b**) Fillet over the twelve libraries other than Yukon_up and Yukon_up_damage, which are heavily duplicated (91.8% and 79.4% of their read pairs are duplicates), pooled (N = 13,097,922). Outline: false-positive reads (wrong species in the correct genus plus wrong-branch calls) at least 0.5% of N; triangle: 0.1% to under 0.5% (panel b false positives: *Lactiplantibacillus pentosus* 0.10% and *Raphidiopsis curvispora* 0.17%; no taxon reaches the outline, and all false-positive reads together are 0.60% of N).

Specifically, 28 simulated taxon entries lacked their exact simulated accession in the batch reference database. For 20 of these, conspecific accessions covering the same locus preserved normal classification accuracy. However, eight entries lost their locus entirely (100,800 reads, generating 5,875 wrong-branch reads): *Berberis microphylla* in Patagonia (a 723-bp *ycf6–psbM* spacer, MH495725.1) yielded zero LAST hits across 12,791 deduplicated reads, and 42% of *Allocasuarina thalassoscopica* reads in Australia went unclassified. Overall, these 28 accession-absent sources represented just 1.8% of input read pairs (274,466 reads) yet generated one-third of all wrong-branch calls across the entire benchmark (6,879 of 20,326 reads; 2.5% false positives). While the evidence-tier system contained the resulting *Casuarina* call at T3, *Albizia* (driven by *Acacia mearnsii* reads) reached T1 in the pre-guard benchmark before being capped at T2 by the v1.1.0 T1 guard. Most of these locus drops stemmed from a title-keyword gap in RefKing v1.1.0 that has been patched for v1.1.1 (*Discussion, The last false positives*).

### Fillet’s performance by simulation

Across all fourteen libraries, Fillet’s TAS-FN ranged from 0.731 (Yukon_varlen) to 0.875 (Yukon_up_bac_damage), with a pooled TAS-FN of 0.783 (TAS 0.913 over classified reads; Fig. 5). Fillet classified 85.8% of unique input reads (10,873,994 of 12,677,334; 85.1% excluding 0.5% root/"cellular organisms" and 0.3% domain-level roll-ups) and placed 67.6% at genus rank or better. Among classified reads, 99.27% fell on the true lineage, 0.54% named a sister species within the correct genus, and 0.19% fell on a wrong higher-rank branch (18,089 moderate and 2,237 severe false positives; 0.17% and 0.02%). False-discovery proportions were 0% in both single-taxon Yukon libraries and ≤ 0.19% in ten of the remaining twelve datasets (Yukon_varlen 0.19%, Yukon_up_bac_euk_damage 0.10%, Marine 0.10%, EAfrica 0.09%), rising only in NZ (0.86%) and Australia (0.79%).

**Fig 5.**
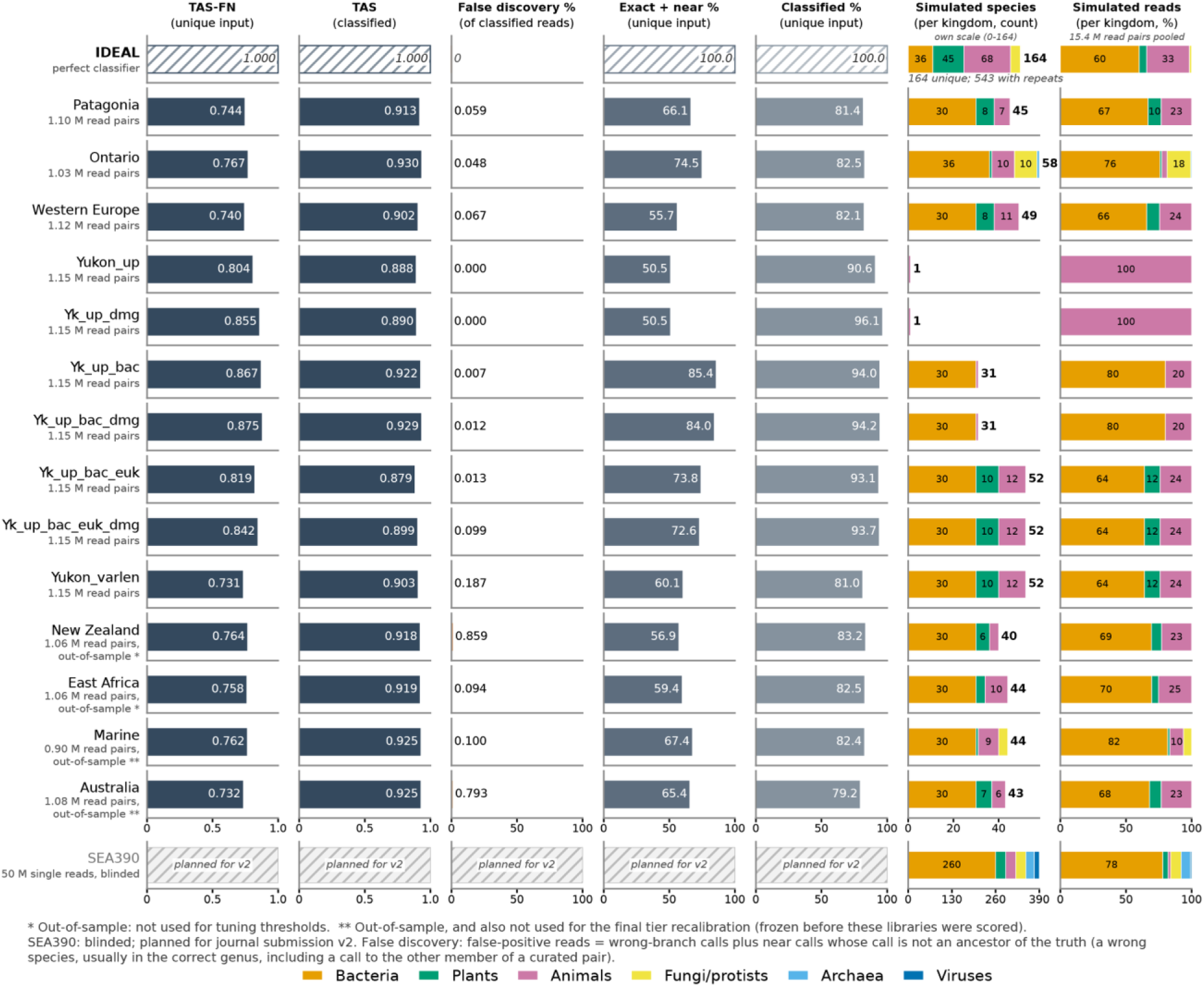
Fillet performance for each of the 14 simulated aeDNA libraries. Row labels give the read pairs simulated for each library, as in Fig. 2; in the row labels, Yk stands for Yukon and dmg for damage, and Western Europe, New Zealand and East Africa are WEurope, NZ and EAfrica elsewhere.

Because bacteria comprise 73% of unique input reads, eukaryotic performance was evaluated separately: on non-bacterial reads, pooled TAS-FN was 0.739 with a 0.61% wrong-branch rate (1.3% outside the calibration set; Fig. 7; Supplementary Table S16). Across the five non-calibration libraries, the overall wrong-branch rate rose from 0.054% (in-sample) to 0.39% (0.47% across held-out Marine and Australia). Whereas Marine matched calibration performance (TAS-FN 0.762, FDP 0.10%, 82.4% classified), 85% of all out-of-sample wrong-branch reads originated from just two events in NZ and Australia (*Discussion, The last false positives*): in NZ, 7,040 of 7,359 moderate false-positive reads (95.7%) came from the abundant little bush moa (*Anomalopteryx didiformis*), spilling primarily into sister moa *Emeus*/*Emeus crassus* (6,147 reads) and Neoaves (881 reads; Supplementary Results S5.3); in Australia, 4,595 of 6,565 came from *Allocasuarina thalassoscopica* reads misassigned to *Casuarina* after its source spacer was dropped.

### Broad comparisons with eager→BLAST→MEGAN and archived pipelines

On the four like-for-like datasets processed across both new BLAST workflows (Patagonia, Yukon_up, Yukon_up_bac, and Yukon_up_bac_damage; 4.55 M read pairs, 3.14 M unique; Figs. 6–7), Fillet achieved a pooled TAS-FN of 0.825 compared with 0.707 for megablast (unrestricted scope) and 0.094 for organelle-filtered BLASTn. Fillet classified 89.6% of unique reads (77.2% to genus or better) versus 76.7% (64.4%) for megablast and 13.4% (1.5%) for BLASTn, outperforming megablast on both prokaryotes (TAS-FN 0.838 vs. 0.742) and eukaryotes (0.764 vs. 0.550; genus-or-better 49.0% vs. 25.4%). While megablast matched Fillet’s precision on the reads it did classify (TAS 0.924 vs. 0.921), it left more reads unclassified and produced a tenfold higher wrong-branch rate (0.27% vs. 0.025%; Fig. 7).

**Fig 6.**
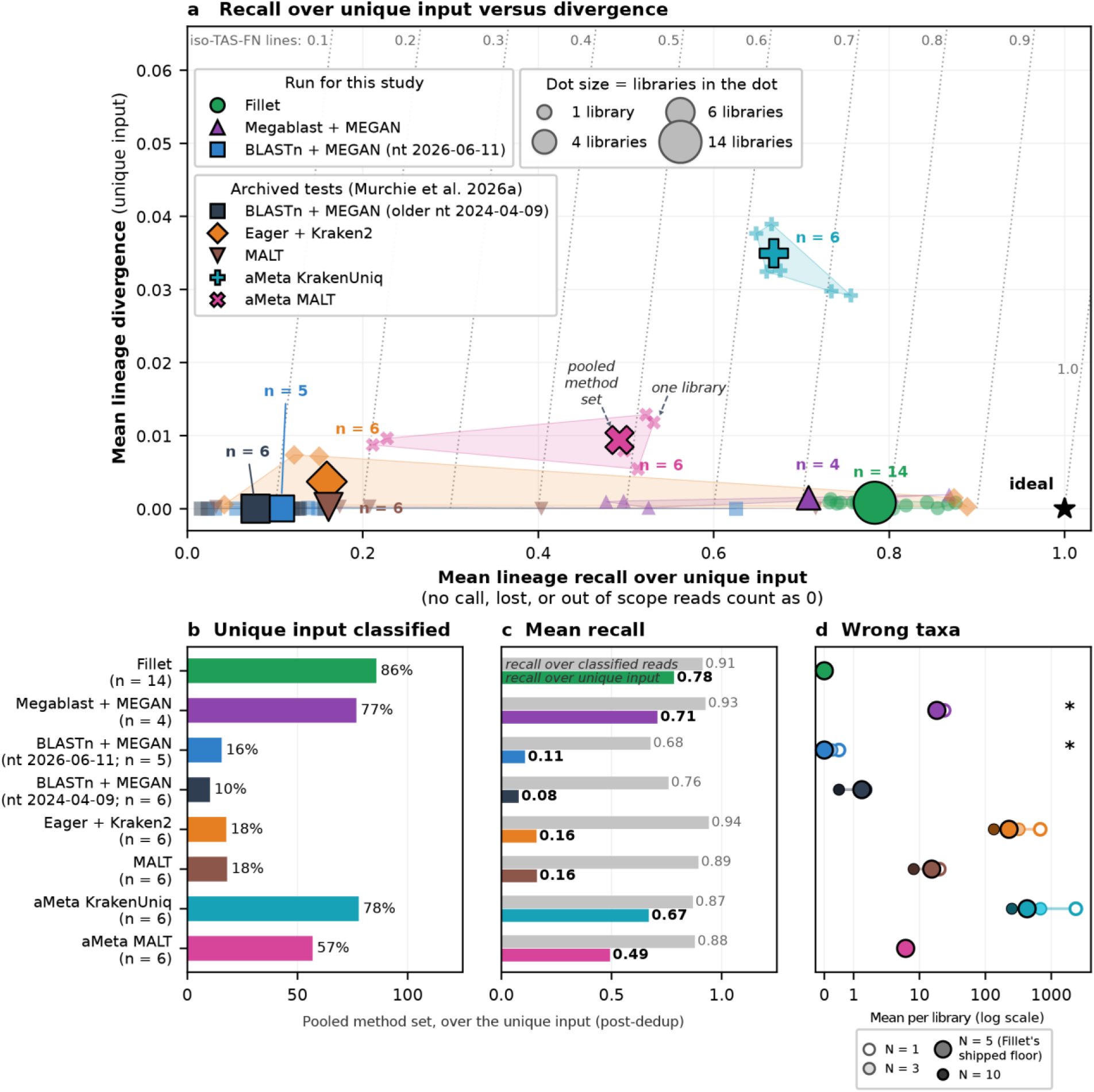
Accuracy per unique input read. (**a**) Mean lineage recall over unique input (how correct a call is—reads with no call, or out of scope count as zero) against mean lineage divergence (when a call is wrong, this measure assesses how wrong it is by how many wrong steps the classification would need to take away from the known true call). Fillet (final run) is pooled over all 14 libraries; the other methods exist only for the libraries on which they were run and scored as of the date of this preprint release (all will be classified before journal submission, v2 manuscript) (Fig. 2). (**b**) Share of unique input classified. (**c**) Mean recall over unique input (colour) and over classified reads (grey). (**d**) Wrong taxa among taxa with at least N reads. A taxon is a called taxon at any rank node; its support is the total number of reads called to it, and it is wrong when more of its reads are wrong than correct. Each marker is the mean number of wrong taxa per library for a floor of N = 1, 3, 5 or 10 reads (log axis with a zero tick; shade = N; fewer is better). Fillet’s shipped output floor is 5 reads per taxon (large marker, changeable setting). An asterisk marks means over only the Yukon libraries a method was run on (megablast + MEGAN 3 libraries, BLASTn + MEGAN (nt 2026-06-11) 4 libraries). Counts for every method, library and floor, with two wrong-taxon rules (majority of reads wrong; any wrong read) at any rank and at genus rank or below, are in Supplementary Table S12. Holi is omitted.

**Fig 7.**
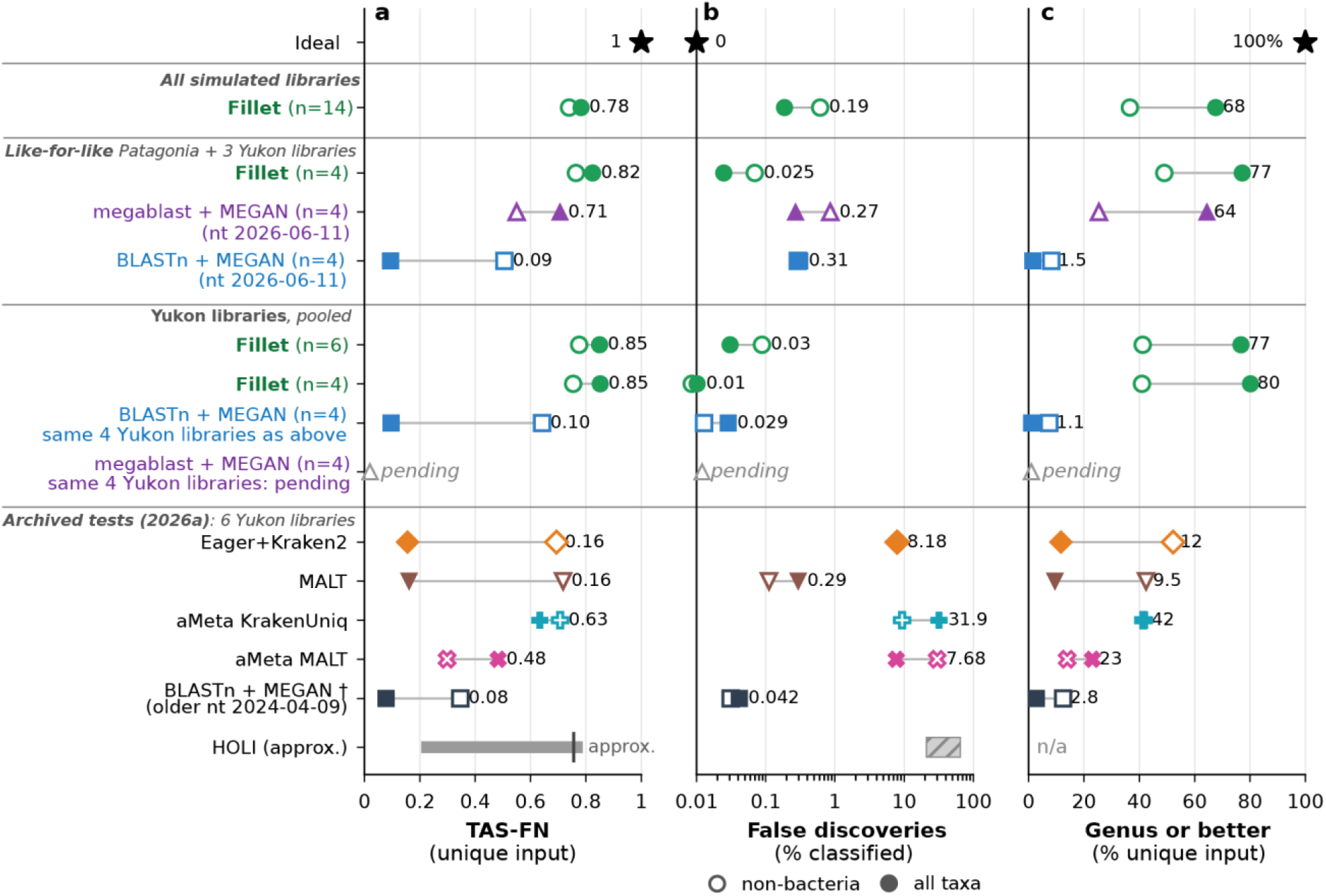
Taxonomic accuracy, false discovery and sub-genera precision metrics for all methods. (**a**) TAS-FN on the unique input (higher is better), (**b**) false discoveries as a percentage of classified reads (log scale; lower is better) and (**c**) the percentage of unique input reads assigned at genus level or better. Values over all classified copies are given in Supplementary Table S16. The Holi row (grey bar and hatched bar) is approximate with a dark tick at the neutral TAS-FN value, and no genus-level value is available. Pooled values are ratios of summed counts across the libraries of each set. Fillet values are from the final v1 run.

Across the six pooled Yukon libraries (6.9 M read pairs, 4.22 M unique; Fig. 7), Fillet reached a TAS-FN of 0.850, substantially ahead of aMeta + KrakenUniq (0.634), aMeta + MALT (0.483), MALT (0.161), nf-core/eager + Kraken 2 (0.155), and BLASTn (0.078 archived on nt 2024-04-09; 0.096 on nt 2026-06-11 across four Yukon libraries, where Fillet reached 0.852). While much of Fillet’s total margin over organelle-only pipelines reflects bacterial scope (48.0% of pooled input), Fillet also led on non-bacterial reads alone (TAS-FN 0.776 vs. 0.718 for MALT, 0.707 for aMeta + KrakenUniq, 0.694 for Kraken 2, 0.346 for archived BLASTn [0.642 on nt 2026-06-11], and 0.298 for aMeta + MALT). Fillet’s overall wrong-branch rate on Yukon (0.030%, or 99.97% precision; 0.010% across the four-library subset) matched strict BLASTn (0.042% archived; 0.029% new) and was 10–1,000-fold lower than MALT (0.29%), aMeta + MALT (7.7%), Kraken 2 (8.2%), and aMeta + KrakenUniq (31.9%). On non-bacterial reads specifically, archived BLASTn was slightly cleaner (0.031% vs. 0.088% wrong-branch) but resolved only 12.5% to genus or better compared with Fillet’s 41.2% (new BLASTn: 0.013% and 7.5% vs. Fillet’s 0.008% and 40.9%), whereas MALT performed comparably to Fillet (0.11% wrong-branch; 42.4% genus or better). Note that these metrics reflect raw read assignments without post-hoc authentication filtering for aMeta or Holi, and organelle-only databases for archived Kraken 2 and MALT; Holi’s conformed TAS-FN ranged from 0.205 to 0.789 (neutral 0.756), remaining below Fillet even at its optimistic bound (Supplementary Note S4).

Two caveats emerged where comparators outperformed Fillet on specific subsets. First, on non-bacterial reads in the pooled Yukon set, nf-core/eager + Kraken 2 resolved a higher share to genus or better (52.2% vs. 41.2% for Fillet), as Fillet conservatively held 32.2% of classified non-bacterial reads (285,983 of 886,878) at family rank or above—trading species-level resolution for lower wrong-branch error to achieve its higher overall TAS-FN. Second, on the two duplicate-dominated, single-taxon libraries, nf-core/eager + Kraken 2 achieved slightly higher TAS-FN (Yukon_up: 0.889 vs. 0.804; Yukon_up_damage: 0.872 vs. 0.855), though at the cost of 0.08% and 0.77% false discoveries where Fillet had none.

### Taxon-level evidence and evidence tiers

Across all 1,242 reported taxon calls in the fourteen libraries (counting each library–taxon detection once; Fig. 8; Supplementary Table S17), 459 fell in T1 (37.0% of taxa; 53.9% of direct reads), 227 in T2 (18.3%; 15.4%), 551 in T3 (44.4%; 30.7%), and five in T4, with T5 and T6 empty. Only seven of the 1,242 called taxa were false positives (four species-rank, three genus-rank), all restricted to sister genera within the true family and none more distant than family rank. With the T1 safeguard fitted to these libraries, observed tier precision in v1.1.0 was 100% for T1 (0/459 FP), 98.7% for T2 (3/227 FP), 99.3% for T3 (4/551 FP), and 100% for T4 (0/5 FP). All seven false-positive taxa occurred in the five non-calibration libraries (7 of 548 taxa vs. 0 of 694 in the nine calibration libraries), underscoring the potential for further false-positive reduction as future releases calibrate across broader regional datasets.

**Fig 8.**
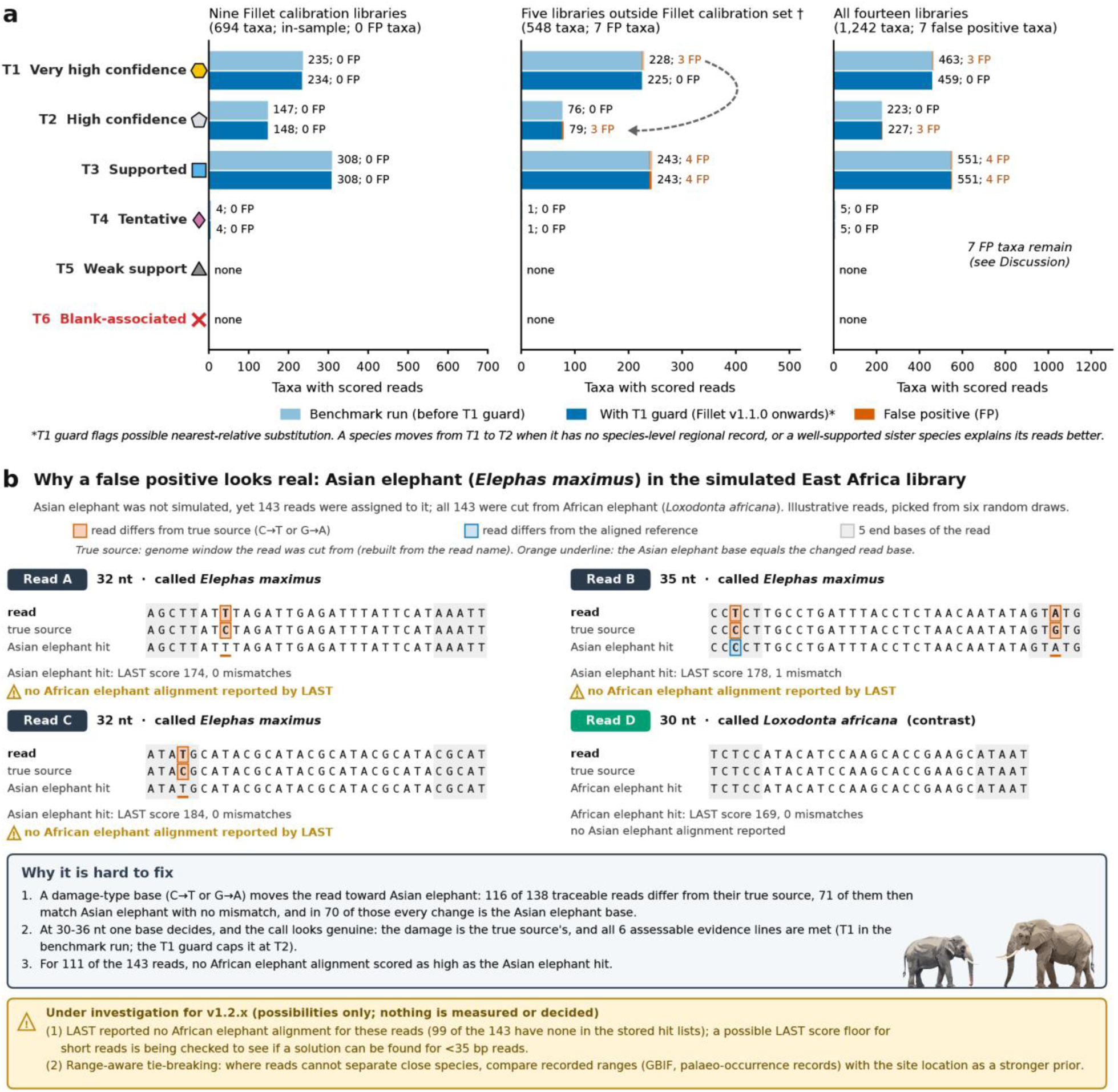
Evidence tiers for Fillet classifications and false positive challenges. (**a**) Observed tier (simulated benchmark, final run), shown twice for every tier: the pale bar is the benchmark run (frozen code snapshot, before the T1 guard), as scored; the solid bar is the same data with the T1 guard (Fillet 1.1.0 and 1.1.1+; the guard was introduced in Fillet 1.1.0, released 2026-12-01, and Fillet 1.1.1 gives identical tiers). Bars count taxa at any rank with scored reads per tier, coloured as true positives and false positives (FP); the FP segments are too narrow to see at this scale, so the counts are written beside each bar. (**b**) Why false positives can score better than their true source with short reads. Three Asian elephant (*Elephas maximus*) reads and one African elephant (*Loxodonta africana*) read from the simulated East African library; no Asian elephant was simulated and all 143 reads assigned to it were cut from African elephant. LAST reported no African elephant alignment for the Asian elephant reads. Its automatic minimum alignment score (about 165 raw score units; derived, not yet confirmed on the full database) appears to discard many one-mismatch alignments of 30-36 nt reads, and lowering it is being tested for v1.2.x.

In the pre-guard benchmark run, three sister-genus false positives reached T1 before being demoted to T2 by the post-hoc c6_t1_guard rule introduced in v1.1.0 (*Methods, Evidence tiers*): *Elephas maximus* (Asian elephant) in EAfrica (true source *Loxodonta africana*), *Albizia odoratissima* (kali siris, formerly classified under *Acacia*) (Bentham, 1844; Linnaeus, 1782; Willdenow, 1806) in Australia (true source *Acacia mearnsii*), and *Lasiorhinus krefftii* (northern hairy-nosed wombat) in Australia (true source *Vombatus ursinus*). Because T1 requires all assessable evidence lines to be met—and individual damaged reads cannot always separate an abundant species from a congeneric/sister relative—T1 denotes maximal metric support rather than an infallible species verdict. The remaining four false positives sat in T3: *Emeus* and *Emeus crassus* in NZ (true source *Anomalopteryx didiformis*), *Gephyrocapsa* in Marine (true source *Emiliania huxleyi*, a valid assignment reflecting recent taxonomic synonymization) (Bendif et al., 2019, 2023), and *Casuarina* in Australia (true source *Allocasuarina thalassoscopica*); their mechanisms are traced in the *Discussion*. (The family-level NCBI placeholder *Camelidae sp. PDM-2021* assigned in Patagonia for true source *Vicugna vicugna* is valid at family rank and counted as a true positive.)

### Interactive GUI browser for data exploration and analysis

All Fillet outputs are written to a single portable SQLite database opened by an interactive Qt desktop browser (Fig. 9). Users can navigate the taxonomic tree alongside per-taxon alignments, terminal deamination profiles, reference coverage plots, seven-spoke RELIC radar charts, C and A score arcs, ecological plausibility badges, evidence tiers, and explicit summaries of why unclassified reads failed to descend. Publication-ready vector graphics (SVG/PDF), raster exports (PNG), and standalone R plotting scripts are generated automatically for every sub-family detection and can be customized interactively in the GUI (Fig. 10), supported by an integrated manual (F1) and contextual tooltips.

**Fig 9.**
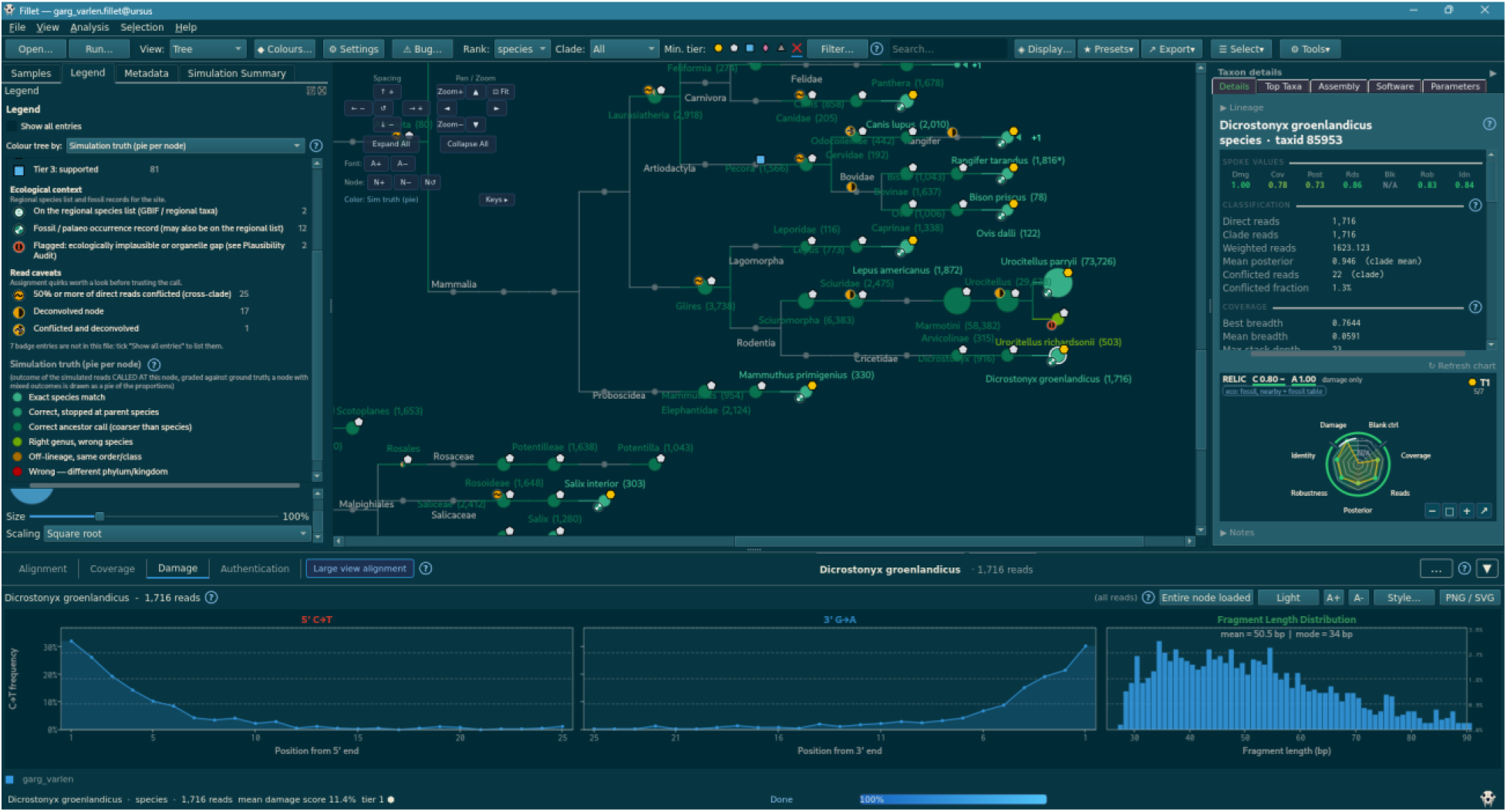
The interactive Fillet browser (dark theme) on a simulated library (Yukon_varlen).

**Fig 10.**
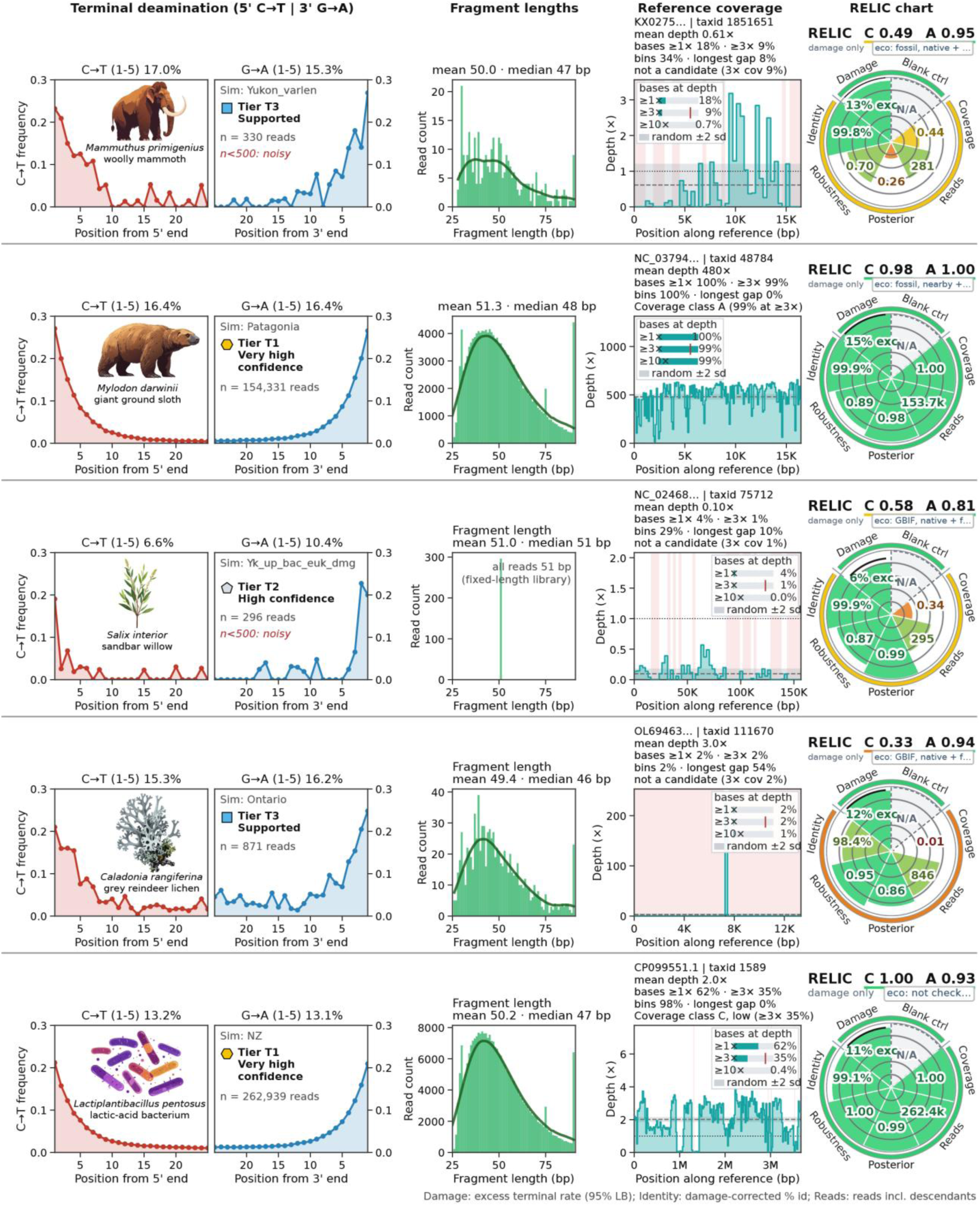
Fillet’s per-taxon evidence export for five true-positive taxa from five simulated libraries, chosen to span evidence tiers. Each row shows 5’ C-to-T and 3’ G-to-A deamination (pooled over terminal positions 1-5), the fragment-length distribution, read depth along the best-supported reference, and the RELIC chart (seven spokes; outer arcs give C, classification quality, and A, authenticity). The coverage header gives the coverage class, A to D, which describes how much of the reference is covered (A, at least 80% of the reference at 3x or more; B, partial; C, low; D, not an assembly candidate); it is separate from the evidence tier. RELIC chart ring colours show the RELIC scores, not the evidence tier. All tier systems (evidence, classification/authenticity/assembly candidate) are display aids for informing the researchers interpretations, none are final verdicts. Chart legend: Supplement S1.11.

### Computational resources and batch scaling

Reference database construction is executed once per batch and shared across all co-analyzed libraries (Fig. 11). For the seven-library Yukon batch, regional database construction required 48.3 h wall time (471 CPU-h) and the seven classification runs required 26.0 h combined (3.7 h and 5.0 CPU-h per library), yielding 74.2 h total (507 CPU-h), or 10.6 h and 72 CPU-h per library. By contrast, single-library batches carried the full build cost individually (40.0–47.1 h build plus 3.8–9.5 h run; 46.2–56.6 h total), demonstrating substantial compute savings when samples from a shared region or project are batched together.

**Fig 11.**
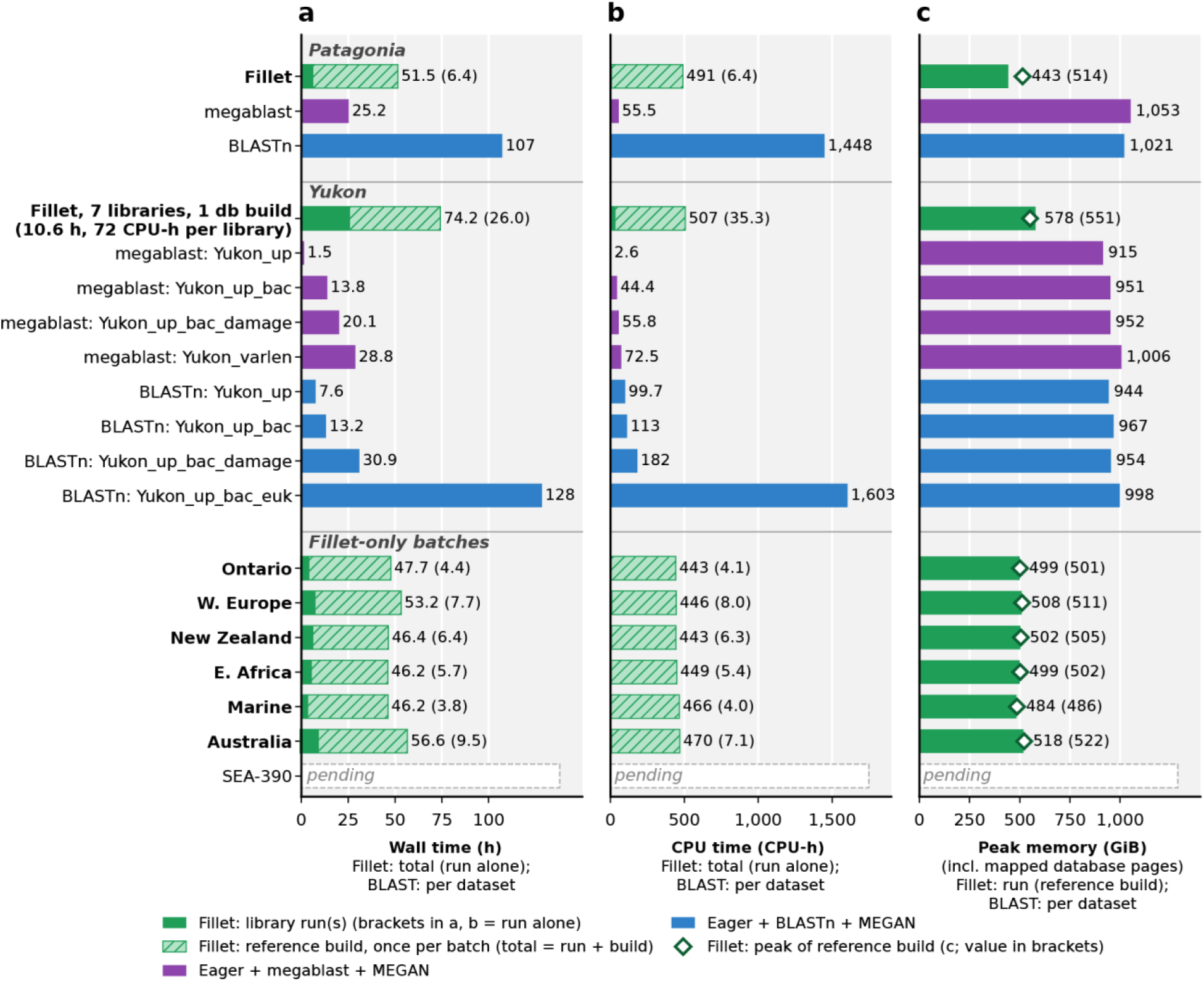
Computational cost of Fillet and of the two BLAST pathways. All methods will be tracked with BenchMark to generate equivalent datasets for all classifiers in the full journal manuscript submission. Wall time (**a**), CPU time (**b**) and peak memory (**c**, GiB, including memory-mapped database pages). Fillet bars (green) are batch totals: dark, the library runs of the batch added together; hatched, the single reference build that the batch shares. In (**a**) and (**b**) the number beside each Fillet bar is run plus build, with the run alone in brackets. In (**c**) the Fillet bar is the peak memory of the library run and the diamond marks the peak memory of the reference build; the number beside each bar is the run peak followed by the build peak in brackets (not a sum). Because the build is done once per batch, a batch of seven libraries (Yukon: 48.3 h and 471 CPU-h for the build, 26.0 h and 35.3 CPU-h for the seven runs, 74.2 h and 507 CPU-h in all) costs 10.6 h and 72 CPU-h per library, whereas a one-library batch carries the whole build (46-57 h). Eager+megablast+MEGAN (purple) and Eager+BLASTn+MEGAN (blue) have no shared build; each bar is one finished dataset (as in Fig. 2).

On Patagonia, Fillet’s total single-library cost (51.5 h wall, 491 CPU-h) exceeded megablast (25.2 h, 55.5 CPU-h) but was nearly threefold faster in CPU time than BLASTn (107.3 h, 1,448 CPU-h). Across the five datasets per BLAST workflow (Supplementary Table S22), megablast required 1.5–28.8 h (2.6–72.5 CPU-h) per library and BLASTn required 7.6–128.5 h (99.7–1,603 CPU-h). Fillet’s peak resident memory (including memory-mapped database pages) was ∼0.5 TiB on a 2 TiB host—roughly half the 915–1,053 GiB footprint of full-nt BLAST runs (Fig. 11c). Because lastal memory-maps the alignment database on demand, cold or contended network storage can severely degrade alignment speed; enabling sequential pre-warming (--prewarm-last-db) eliminates this I/O bottleneck. Local installation requires ∼1.0 TB for the nt snapshot and ∼740 GB for the reusable KrakenUniq screening database, initialized via two manifest-tracked CLI commands (`fillet download-nt` and `fillet build-kraken-db`).

### Community composition in the Yukon libraries

To illustrate multi-kingdom reporting across experimental conditions, we generated an evidence-tier community heatmap across the seven Yukon libraries using Fillet’s built-in plotting module (fillet plot --type evidence-heatmap; Fig. 12). The heatmap mirrors the stepwise complexity of the simulation series (Murchie, Cocker, et al., 2026): variable-length fragments (Yukon_varlen) yield the majority of T1 detections, whereas fixed-length libraries sit predominantly in T2 and T3. Across the 22 simulated eukaryotes (20 species and two subspecies), 12 received direct species-rank reads while 10 resolved cleanly at higher ranks (parent species for the alder subspecies, and genus or family for conserved plastid/mitochondrial sources), alongside 0.61–0.84 million prokaryotic reads in the five bacteria-bearing libraries. Only two unsimulated rows appeared—*Urocitellus richardsonii* (1,050 reads) and *Equus ferus* (113 reads)—reflecting a close congener and unresolved equine taxonomy (*Discussion, The last false positives*). Finally, because single-source Yukon_up and Yukon_up_damage suffer extreme artificial PCR duplication (91.8% and 79.4%), simulated deamination increased sequence diversity in Yukon_up_damage, yielding more post-deduplication classified reads than its undamaged counterpart (228,163 vs. 85,900).

**Figure 12.**
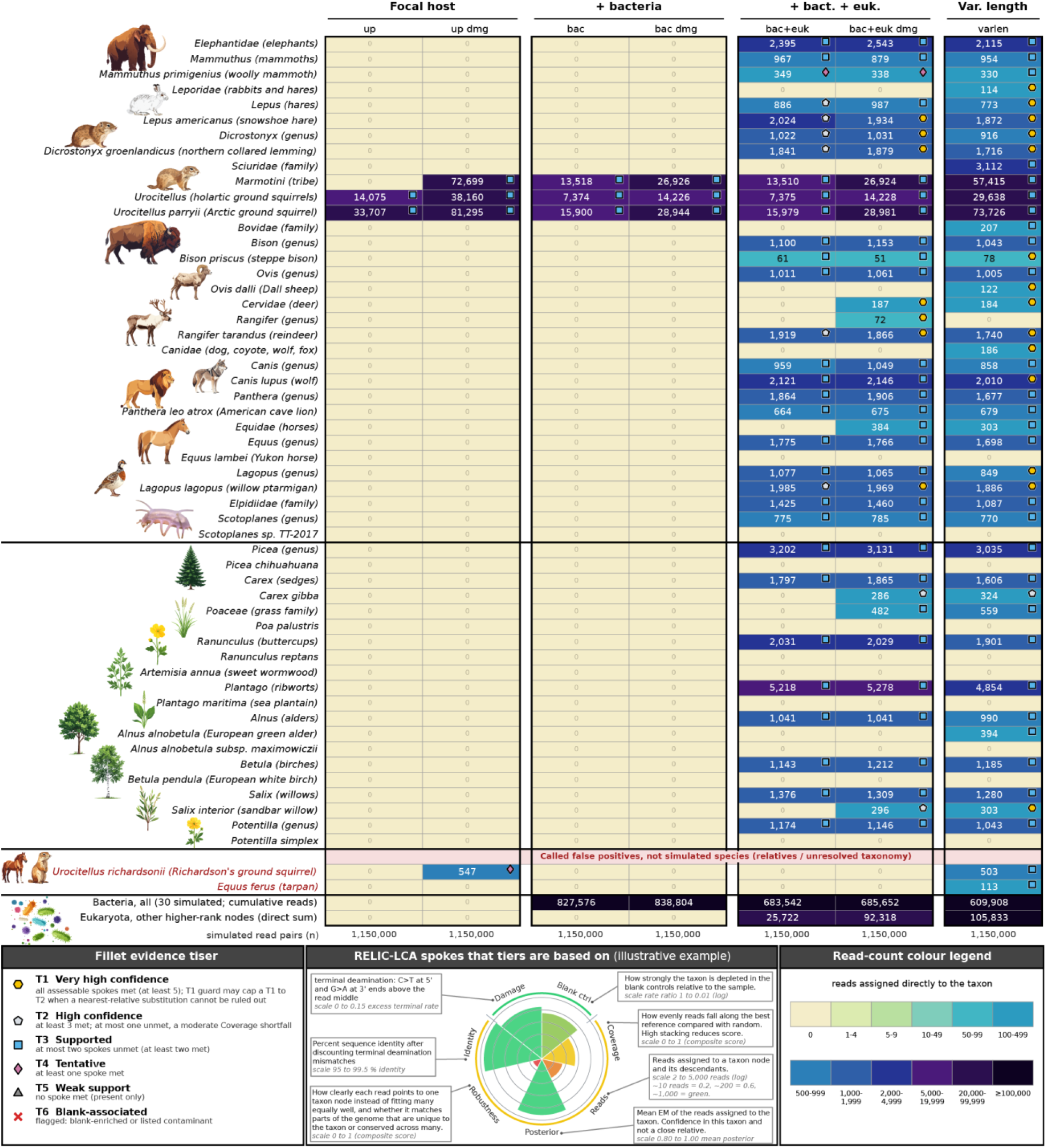
Example heatmap summary built with Fillet on the seven Yukon simulations. Community composition by sample with per-taxon evidence-tier support.

## Discussion

Ancient metagenomics has long been constrained by a difficult trade-off between maximizing data recovery from degraded libraries and maintaining confidence in taxonomic assignments—effectively forcing a choice between minimizing Type II errors (false negatives) and preventing Type I errors (false positives). While both are problematic, we have previously argued (Murchie, Cocker, et al., 2026; Murchie, Kuch, et al., 2021; Murchie, Monteath, et al., 2021) and maintain that Type I errors are particularly insidious in paleogenomic research, but often the cost of removing them results in most real data being lost in the process using available tools. Our intention with Fillet was to build a better tool to help balance between Type I and Type II errors, while also producing integrated metrics to help guide the researcher in evaluating ecological plausibility, classification support, and ancient authenticity. We wanted a tool capable of whole ecosystem taxonomic classification and we sought to improve accessibility to metagenomics research beyond dedicated bioinformaticians through a fully integrated GUI system including a launch wizard for setting up a run and local databases, a planned tool in progress for installing all missing dependencies, and a browser system for investigating and analyzing metagenomic results. We believe that the results presented thus far here (and those to come in the journal submission version of this manuscript in preparation now) demonstrate that Fillet helps make the compromise between Type I and Type II errors less stark than previously assumed.

On the same tested libraries as other methods, Fillet recovered more correct lineage than any other classifier with a false positive rate consistent with the strictest approaches. Across all eight regional sets, Fillet only placed 0.19% of classified reads on a wrong branch. The simulation sets used for iterative optimization of Fillet’s settings resulted in the fewest false positive classifications. The out-of-sample sets resulted in a very small proportion of false positives and future versions of Fillet will be optimized with these and other ground truth metagenomic data (and real aeDNA data) to further optimize the classification workflow.

### The last false positives

Seven of the 1,242 taxa were false positives (four species-rank and three genus-rank taxa) (Fig. 8), all calls to a sister genus within the correct family, and each has a traceable source. They fall into four classes.

*Class A, bug, the true locus is missing from the reference* (*Casuarina*, *Albizia*). In Australia, 4,595 reads of the simulated *Allocasuarina thalassoscopica* were called *Casuarina*; almost none had any hit to an *Allocasuarina* reference, and they matched *Casuarina* plastomes at 93-96% identity. Likewise 399 reads of *Acacia mearnsii* were called *Albizia odoratissima*, with no *A. mearnsii* hit among the reads of the *Albizia* row (Supplementary Table S19). The two sources were absent for different reasons. The *Allocasuarina* source is a 444-bp *trnH-psbA* intergenic spacer (ON594415.1). A keyword gap in the benchmarked version of RefKing (1.1.0; fixed in the new release) dropped all but a few dozen of the 175,738 plant *psbA-trnH* spacer records from the reference, and the simulation then drew 13,800 read pairs from that one spacer, a depth no real library would show. The *Acacia* source (ON881709.1), a 166.9-kb plastome fetched live from Entrez, is not in the nt snapshot used to build the databases (2026-07-20), so only five short *A. mearnsii* markers were available. We have patched this problem of incomplete local reference database curation.

*Class B, damage and error leakage from a very abundant true sister* (*Elephas*, *Lasiorhinus*). Here the true reference is present in the database. In East Africa, 121 *Loxodonta africana* reads were called *Elephas maximus*; the *Elephas* row held 143 direct reads against 30,108 for *Loxodonta*, 210 times more. In Australia, 92 *Vombatus ursinus* reads were called *Lasiorhinus krefftii*, whose row held 106 direct reads against 149,142 for *Vombatus*, 1,407 times more. The mechanism is sister-allele conversion by damage or sequencing error: in a short read one changed base can turn it into a perfect match to the sister allele. Of 40 *Elephas* reads whose source window could be reconstructed, 28 matched *Elephas* with no mismatch but the true genome with one to three, and 111 of the 143 reads have a strictly better *Elephas* hit. Because these reads show the damage profile of the true species, damage cannot separate the two and every assessable evidence line is met. This is a difficult problem to fix and we are experimenting with a negative plausibility score in cases such as *Elephas* and *Loxodonta* where a down weighted score would help drive calls correctly to the regionally plausible *Loxodonta* and away from *Elephas*, although the impact of a negative score (rather than positive) remains undetermined and in development. We are also exploring ways to tune the damage-aware scoring to reduce this leakage problem.

*Class C, exact ties with a better-represented sister (Emeus, Emeus crassus).* In NZ, 5,033 of the 5,139 direct reads of *Emeus* and 1,488 of the 1,642 of *E. crassus* tie exactly in bitscore with hits to the true *Anomalopteryx didiformis* and spread over the whole mitogenome, a conserved-region shadow. An exact tie carries no information about which genus is the source, so the reads belong at the shared family, and a family-rank call would have been correct. Some end at *Emeus* because the classifier credits support per reference accession, and the sister has more accessions in the tied hit lists (8 against 2). Both *Emeus* species are genuine New Zealand moa, so no ecological rule can flag them. The two rows count as one event. These hits are assigned T3 tier because Posterior and Robustness are unmet. This problem is a design flaw in our current classifier system and counting evidence per taxon is the remedy under development now.

*Class D, unsettled taxonomy (Gephyrocapsa; related cases Camelidae sp. PDM-2021, Equus, Urocitellus)*. NCBI keeps names that the literature has merged, split or left unresolved, so some calls that the scorer counts as wrong are naming problems. The one false positive of this kind is *Gephyrocapsa* in Marine: 315 of its 434 reads tie with the true *Emiliania huxleyi*, now placed in *Gephyrocapsa* (Bendif et al., 2019, 2023). Camelidae sp. PDM-2021 in Patagonia (182 reads, 180 tied with *Vicugna vicugna*) is an NCBI species-rank placeholder directly under unclassified Camelidae, correct at family level and we implemented a fix to count it as a true positive. *Equus lambei*, *E. ferus* and *E. caballus* are treated by many authors as one species, but the different taxonomic systems on NCBI can cause a species mismatch with simulated data due to the taxonomic debate (Heintzman et al., 2017; Murchie, Cocker, et al., 2026; Murchie et al., 2022; Murchie, Monteath, et al., 2021). *Urocitellus parryii* is another example which has been found to be paraphyletic and is in need of taxonomic revision (Murchie, Cocker, et al., 2026). The scorer grades the last two as near-correct through curated equivalences. About 23% of the wrong-species reads of eukaryotes come from unsettled taxonomy (Supplementary Methods S2.3).

#### Ongoing work

Fillet v1.1.0 still makes these seven errors, although its T1 guard (Methods, Evidence tiers) holds the three that reached T1 in the benchmark run at T2. Three further fixes are in progress. A damage-aware re-scoring of terminal positions against sister references addresses the Class B mechanism at its root. A reference-gap sentinel would flag calls whose likely true locus is absent from the database, as in Class A. A sister-margin readout would show beside every species call how it compares with its closest sister in the same library. The T1 guard itself was designed after the fact and tested on three cases; it ships by default in v1.1.0 (it caps a species at T2 when its only regional support is at genus level or a same-family sister has far more reads and longer fragments, and demoted one true taxon here).

RefKing (Fillet’s kingdom-aware reference-selection rules) keeps a capped number of sequences per exact NCBI taxid and molecule type, chosen by quality tier, RefSeq (NCBI’s curated reference sequences) status, and length. That keeps regional databases small enough to build in about two days on one host and excludes the short, anonymous, and nuclear records that we have found drive false positives. A limitation of Fillet is thus an absence of eukaryote nuclear references. This is an area of active development to find a computationally viable solution to expanding RefKing to all possible genome sources. We have found through experimentation that curating the batch reference database build was one of the biggest levers for reducing false positives from poor genomic sequences on NCBI. The side-effect being an imperfect filter that we are working to patch now.

Fillet also runs a within-clade deconvolution step at the end of classification. For every genus or family in which at least two species each hold 10 or more assigned reads, an expectation-maximization mixture over per-read alignment scores, with priors informed by ecological and fossil support, estimates each species’ share of the clade’s reads. The result appears in the browser but is display-only, so it does not influence classification or tiers. In East Africa it gives *Loxodonta africana* a share of 0.99987 and the false-positive *Elephas maximus* 0.00013 (7 supporting reads). A simple rule (share below 0.01 with a sister above 0.9) flags three of the seven false-positive taxa cleanly (*E. maximus*, *Lasiorhinus krefftii* and *Emeus crassus*, the Class B and C cases) and the genus-rank *Emeus* only through its species, but it cannot reach *Casuarina*, *Albizia* or *Gephyrocapsa* (Classes A and D), where the true source is missing from the database or the call sits at genus rank, and it would also flag 30 of the 247 true-positive taxa it could assess, all of them near-correct calls. All fourteen libraries are development data, so these counts are in-sample and the step is unvalidated; we treat them as a feasibility signal only, and building it into classification and tiering, together with range-aware evidence from GBIF and palaeo-occurrence records, is being explored for v1.2.x.

### Short reads and the precision-recall balance

Short fragments are where the trade-off between precision and recall is hardest, and ancient DNA is dominated by them. In the six libraries with a realistic short-fragment tail that were analysed (Patagonia, Ontario, WEurope, Yukon_varlen, NZ and EAfrica; Marine and Australia were not included; Supplementary Table S20), the false-positive rate climbs from about 0.12-0.15% of calls at 50 nt and above to 0.7-0.8% at 28-30 nt, and *Elephas maximus* is carried by shorter-than-typical reads (median 32 nt, against 47 nt for true calls). The mechanism is partly mechanical: a perfect 28-36 nt alignment scores only about 165-200 raw LAST score units and one deamination mismatch costs about 16 units, so the true, damaged alignment can fall under the aligner’s reporting floor before Fillet’s damage-aware scoring sees it, while a sister species carrying the damaged base survives. A blunt length cut is not an ideal answer, since removing reads under 34 nt would discard roughly 80-290 correct reads for every false-positive read removed. Fillet keeps these reads and lets the posterior-gated descent and the evidence tiers absorb most of the error (four of the seven false-positive taxa sit in T3); a damage-aware reporting floor is the principled next step in development for v1.2.x.

### Fillet among existing metagenomic approaches

Metagenomic classification forces a trade-off between the speed required to search massive reference databases and the alignment-level rigor needed to resolve ambiguous classifications. Existing tools largely occupy distinct points along this spectrum: fast k-mer classifiers, alignment-based lowest common ancestor (LCA) frameworks, dedicated ancient-DNA (aDNA) pipelines, and statistical reassignment models. Fillet bridges these paradigms by pairing a rapid k-mer screen with a damage-aware, continuous alignment-scoring, and taxonomic-descent framework.

For broad database screening, k-mer classifiers remain indispensable. Kraken and Kraken 2 assign reads by exact k-mer matches (Wood et al., 2019; Wood & Salzberg, 2014), while KrakenUniq adds unique k-mer counts that make detections more confident (Breitwieser et al., 2018). Neither requires a per-sample reference build—an operational advantage Fillet sacrifices, as its batch database construction required 40–48 h. However, k-mer classification alone lacks alignment resolution: in the archived Yukon datasets, standalone Kraken 2 (organelle-only database) and pre-filter KrakenUniq pipelines produced 2–25% wrong-branch calls compared to 0.03% for Fillet (Results). Fillet therefore uses KrakenUniq strictly as a candidate screen before re-examining reads by alignment. Unlike abundance profilers such as Bracken, MetaPhlAn, sourmash, and Metalign—which estimate overall community composition—Fillet assigns an explicit taxonomic call to every read (Blanco-Míguez et al., 2023; Irber et al., 2024; LaPierre et al., 2020; Lu et al., 2017; Segata et al., 2012).

When read-level specificity is required, alignment followed by LCA assignment remains the standard benchmark. BLAST and MALT generate the candidate alignments, while MEGAN provides the taxonomy-wide LCA formalism and interactive tree visualization that Fillet’s browser adapts (Camacho et al., 2009; Herbig et al., 2016; Huson et al., 2007, 2016). Faster, lighter-weight alternatives such as ngsLCA and metaDMG pair rapid LCA assignment with post-hoc damage estimation for environmental aDNA (Holman et al., 2025; Michelsen et al., 2022; Wang et al., 2022). However, standard LCA schemes rely on hard score and support thresholds, meaning a read just inside a threshold receives a species call while an almost identical read just outside collapses to a much higher rank. Fillet replaces these step functions with continuous weights, trading a more parameterized model for smoother taxonomic resolution.

Dedicated aDNA pipelines address post-mortem damage, and it is here that Fillet extends prior work most directly. Tools such as HOPS, aMeta, quicksand, and euka combine k-mer screening or pangenome mapping with post-alignment authentication to validate ancient microbial, mammalian, or arthropod taxa (Hübler et al., 2019; Pochon et al., 2023; Szymanski et al., 2025; Vogel et al., 2023), while the Holi workflow pairs competitive Bowtie2 mapping with ngsLCA, metaDMG, and Bamdam to authenticate nodes across large reference sets (De Sanctis et al., 2025; Michelsen et al., 2022; Pedersen et al., 2021, 2026; Wang et al., 2022). Crucially of course, these established pipelines have been validated across extensive real ancient datasets, whereas Fillet has not yet been tested on empirical aDNA at this time (we intend to for the full journal submission). Methodologically, however, Fillet differs by incorporating damage directly into alignment scoring and candidate selection rather than computing it solely as a downstream filter afterwards (Jónsson et al., 2013; Neukamm et al., 2021; Skoglund et al., 2014), separating per-taxon evidence tiers from read assignment, and dynamically constructing batch-specific alignment databases from screen hits.

Finally, Fillet’s RELIC-LCA expectation-maximization step draws on statistical read-reassignment methods. Tools like PathoScope, GRAMMy, Sigma, and Metalign use Bayesian or maximum-likelihood frameworks to probabilistically resolve reads mapping to multiple references (Ahn et al., 2015; Francis et al., 2013; LaPierre et al., 2020; Xia et al., 2011). Fillet applies similar probabilistic logic but resolves multi-mapping ambiguity along a hierarchical taxonomic descent rather than across flat reference lists.

Ultimately, like all reference-based classifiers, Fillet remains bounded by database incompleteness (Lu & Salzberg, 2018; Nilsson et al., 2006; Steinegger & Salzberg, 2020); while its record-quality tiers, uniqueness weights, and ecological priors mitigate database bias (Peters & McClennen, 2016; Williams et al., 2018), lineages absent from nt remain undetectable.

### Limitations

Several limitations stem from our simulation and benchmark design. First, all accuracy metrics reported here derive from synthetic read-level ground truth rather than empirical ancient sediments. While simulated fragments follow realistic length distributions and double-stranded deamination profiles scaled to regional ages (Renaud et al., 2017), they do not capture the full biochemical complexity of real extracts, nor did we simulate extraction or library blanks—leaving our blank-control veto logic implemented but untested. Second, the 1,242 taxon calls are not statistically independent: the seven Yukon libraries share a base community, all regional panels share a 30-taxon microbial background (with seven additional soil microbes in Ontario), and bacteria dominate the pooled read counts, weighting overall metrics toward prokaryotic performance. Third, because no simulated taxon had fewer than ∼4,000 read pairs and KrakenUniq requires at least five reads and 50 unique k-mers to seed a reference, detection limits for ultra-low-abundance taxa—common in sedimentary aeDNA—remain untested.

Fourth, the ecological prior was active in all runs, so its isolated effect has not yet been measured. Finally, readers should note a scoring convention difference across figures: curated sister-species equivalences (such as *Urocitellus parryii* and *U. richardsonii*) and wrong species within a correct genus are counted conservatively in the false-positive group at the read level (Figs. 3–4) but treated as true positives at the taxon level (Fig. 8), meaning read-level and taxon-level false-positive tallies are not directly interchangeable.

Additional boundaries are inherent to the Fillet classifier and its reference architecture. Densely sampled families with near-identical references remain challenging, and per-taxon evidence tiers cannot distinguish a true taxon from a closely related sister species when read-level evidence is indistinguishable (*The last false positives*). In New Zealand, the higher-rank gate retained a wrong-clade Neoaves call (881 false-positive reads) because its stricter composite authenticity threshold (0.60) triggers only when at least 25% of direct reads have an above-LCA candidate, whereas Neoaves reached 18.2%; an offline counterfactual indicates that lowering this trigger to 0.15 would eliminate the call while coarsening only 0.28% of correct-lineage reads (Supplementary Table S21), though v1.1.0 retains the 0.25 default.

Reference completeness and taxonomy also impose hard limits: lineages absent from nt (such as the *Acacia mearnsii* plastome) or dropped during reference curation (such as the *Berberis microphylla* spacer) cannot be recovered, while unresolved NCBI nomenclature creates naming mismatches.

Furthermore, Fillet’s damage model currently assumes double-stranded libraries (5’ C-to-T and 3’ G-to-A); single-stranded preparations (Gansauge & Meyer, 2013) and UDG-treated libraries are not yet benchmarked. Ecological priors necessarily inherit observer bias from GBIF and the sparsity of the fossil record, and by design, thinly referenced eukaryotes are conservatively pulled toward ancestor ranks rather than risked as false species calls.

By design, Fillet v1 excludes eukaryotic nuclear genomes. Nuclear sequences comprise roughly 76% of the base pairs in NCBI nt (59% animals, 16% plants; accession survey of 2026-09-03); including them would prohibitively inflate database construction—an unfiltered full-nt KrakenUniq build peaked near 22 TB for the sorted k-mer table alone before being abandoned, and LAST indexing of numerous nuclear genomes exhausted host memory. Eukaryotic nuclear sequences also harbor conserved multi-copy families and repeats that generated cross-species false positives during screening (such as wheat versus sedge and ground squirrel versus human).

Finally, comparator benchmarks carry practical caveats. Each comparator was evaluated at a single, deliberately strict LCA parameter set following prior studies (Murchie, Cocker, et al., 2026; Murchie, Kuch, et al., 2021; Murchie, Monteath, et al., 2021) (Supplementary Table S15); relaxing MEGAN’s thresholds would increase read recovery at the expense of higher false-discovery proportions.

Comparators also searched differently aged nt snapshots (although close in time), archived comparator outputs were available only for the Yukon series, and pipelines lacking built-in deduplication required statistical rescaling to the unique-read population. Additionally, Fillet has not yet been benchmarked on CAMI datasets (Meyer et al., 2022; Sczyrba et al., 2017), and its execution requires a large-memory host (∼0.5 TiB peak resident memory) as well as database pre-warming (--prewarm-last-db) to avoid severe I/O bottlenecks on contended network file systems.

### Future directions

Upcoming work for the journal submission will expand both empirical validation and mechanistic benchmarking. We will complete full head-to-head runs of BLASTn, megablast, aMeta, holi, quicksand, metaJAM, and euka across all simulated datasets, and apply Fillet to published sedimentary and ancient environmental DNA datasets. Alongside these benchmarks, we will conduct systematic ablation experiments to isolate the contributions of the ecological prior, uniqueness weighting, damage credits, expectation-maximization (EM) refinement, and entropy pull-up, paired with reference-exclusion tests (removing true species or genera from the database to test missing-lineage behavior), rare-taxon dilution series, and taxon-level bootstrap confidence intervals.

On the software side, the next point release (v1.1.1+) incorporates the plant *psbA-trnH* keyword patch (*The last false positives*), the sister-margin and reference-gap safeguards under *Ongoing work*, and a damage-aware reporting floor for ultrashort reads (<40 nt; the likely cause is LAST’s automatic minimum alignment score, about 165 raw score units, and lowering it with a matching E-value filter is being tested). We also plan to make the handling of close species less arbitrary. Where reads cannot separate them, we will compare each candidate’s recorded range (GBIF observations and palaeo-occurrence records) with the site, possibly through the deconvolution step described in *The last false positives*, because the current ecological prior boosts supported taxa but never penalises a taxon that has no record at all. In exact ties we will also credit evidence per taxon instead of per reference accession (Class C), starting from an existing per-taxon hit cap that is currently off. In the other direction, we will test whether species-level calls can be recovered where the evidence is strong, since the archived BLASTn run reaches species for some taxa that Fillet leaves at genus or family, and tune this together with false-positive control on held-out libraries. Longer-term development toward v2 will introduce per-position damage likelihoods, sample-specific substitution matrices, an explicit single-stranded library mode, and curated subsets of eukaryotic nuclear genomes, while adding a multi-panel Community Analysis tab, Krona visualization, and an interactive Geneious-like alignment viewer in the Qt browser.

## Conclusion

False positives are the Type I errors of ancient metagenomics, and they ultimately determine whether a reconstructed species list can be trusted. TackleBox: Fillet treats false-positive control as its central design principle. Across identical datasets, Fillet reduced wrong-branch calls roughly tenfold compared with megablast while classifying a larger share of the library; across fourteen simulated ancient metagenomes, it classified 85.8% of unique reads with fewer than one call in 500 falling on a wrong branch. Because authenticating ancient DNA requires building an auditable case rather than relying on opaque thresholds, every Fillet call carries its supporting evidence and confidence tier into a portable database that readers can inspect down to individual deaminated bases. By classifying plants, animals, fungi, and microbes simultaneously within a single unified framework, Fillet enables whole-ecosystem reconstruction through time. With empirical sediments, the blinded SEA390 challenge, and other upcoming optimization tests, version 1 establishes a transparent, open-source foundation for recovering ancient communities and provides the tools to help a researcher build the evidence to assess authenticity.

## Methods

Each measure developed for Fillet is introduced first in plain language—stating the biological or analytical question it answers, accompanied by a worked example where helpful—followed by its formal mathematical definition. Equation numbers follow their order of first appearance, and mathematical symbols are defined below under *Notation*.

### Pipeline overview

Fillet processes a sample batch across six sequential stages, S0 through S5, guided by an interactive setup wizard (Fig. 1a):

• **S0 (Preprocess):** Raw reads are adapter-trimmed and overlapping mates are merged using fastp (Chen et al., 2018), filtered to a minimum length of 24 bp, and deduplicated by exact sequence identity.

• **S1 (Screen):** Preprocessed reads are screened with KrakenUniq (Breitwieser et al., 2018) against a curated reference database built from the same NCBI nt snapshot. Taxa supported by at least 5 reads and 50 unique *k*-mers are nominated as candidate seeds; this stage determines which references are extracted for the batch database without discarding any reads.

• **S2 (References):** A kingdom-aware reference subset (RefKing) is extracted from NCBI nt for all nominated seed taxa and indexed with LAST (Kiełbasa et al., 2011), alongside a precomputed per-window sequence uniqueness index (UniqWeight).

• **S3 (Align):** Every deduplicated read is aligned end-to-end across its full length against the batch database using LAST.

• **S4 (Classify):** RELIC-LCA assigns each read to its deepest statistically supported taxonomic rank.

• **S5 (Evidence):** Each detected taxon receives a terminal deamination test, classification quality (C) and authenticity (A) scores, an evidence tier (T1–T6), and—when negative controls are supplied—a blank-library comparison.

This manuscript describes **Fillet v1.1.0** (*Data and code availability*). Benchmark evaluations were conducted on a frozen development snapshot using identical classification defaults (Supplementary Methods S1.9; *Software development and use of AI*).

**Notation.** Symbols used across Eqs. 1–23 are grouped by analytical level:

• **Read populations:** N and N_t_ denote total input read pairs (overall and for true taxon t); U = ∑_t_ U_t_ denotes unique input reads after deduplication, where U_t_ = N_t_ - d_t_ and d_t_ is the number of duplicate reads removed by Fillet; n_c_ is the number of classified reads.

• **Alignments and uniqueness:** For hit h, b_h_ is the raw alignment bitscore, δ_h_ is the count of terminal damage mismatches, u_h_ is the uniqueness weight, s_h_ is the composite hit evidence score, P_h_ is the ecological prior, and E_h_ is the sample-level expectation-maximization (EM) support term. κ denotes a 21-mer, ω a 50-bp window uniqueness score, and Ω the competing candidate hit set.

• **Taxonomy descent and EM:** For taxonomic node v, M(v) is the summed evidence mass, π(v) is the node posterior, θ is the rank-specific posterior threshold, μ is the minimum runner-up margin, β is the taxonomic diversity boost, H is the species-level Shannon entropy, and σ is the sample-wide EM support.

• **Taxon evidence:** k_d_ of n_d_ denotes observed versus total terminal damage opportunities, p₀ is the interior background substitution rate, n_eff_ is the effective number of child lineages, and C_auth_ is the internal composite authenticity score with weights w_j_ and trust factors t_j._

• **Benchmarking:** S and C denote true and called taxonomic lineages, m is the count of shared nodes, R, D, and T represent per-read lineage recall, divergence, and taxonomic accuracy score, τ_t_ is the sum of T across classified reads of taxon t, and k_t_ is the duplicate-rescaling factor.

### Databases and reference construction

#### Source data and set-up

All reference databases were constructed from a single NCBI nt snapshot (2026-07-20) paired with the NCBI taxonomy dump retrieved on 11–12 June 2026 (snapshot label 2026-06-11) (O’Leary et al., 2016; Schoch et al., 2020).

Two setup commands initialize the local environment: `fillet download-nt` retrieves and verifies nt and taxonomy files while building an accession index, and `fillet build-kraken-db` applies RefKing curation rules across nt to generate the reusable screening database (build FILLET-KRAKEN-2026-07-20-6a33038d; ∼740 GB total, including a 730 GB database.kdb *k*-mer table). Each build writes a reproducibility manifest recording snapshot dates, tool versions, parameters, and file checksums. To prevent silent reference corruption, a stratified accession-verification check aborts the build if sampled records fail to match their indexed accessions—a safeguard added after we discovered and reported an NCBI accession-index defect affecting large volumes of the 2026-03-31 and 2026-06-11 nt releases (Supplementary Methods S1.2). Sequence extraction during batch builds repeats this verification per record and discards any mismatched entry.

#### RefKing

Conserved sequences shared across kingdoms—such as plastid genes, ribosomal DNA, and housekeeping loci embedded within nuclear contigs or unverified records—can drive high-confidence false positives from ultrashort reads. To prevent this, RefKing selects sequence types reliable for short, damaged fragments for each seed taxon and its descendants by ranking records across eight quality tiers from complete organelle genomes and curated RefSeq chromosomes down to short GenBank marker records while excluding scaffolds, unverified entries, and eukaryotic nuclear genomes. Kingdom-specific caps limit redundancy within each tier; for example, animals retain up to 8 mitochondrial genomes per taxon (selected via greedy MinHash diversity from a pool of up to 15) alongside standard barcode markers (Supplementary Methods S1.3). Barcode loci are identified via title keywords (see *Discussion, The last false positives* for keyword gaps patched in v1.1.1). During construction of the chunked screening database, within-taxon sequences sharing ≥ 90% MinHash (31-mer) similarity are also collapsed. For batch alignment builds, candidate seed lists are pooled across all libraries in a batch so that a single compact LAST database serves all samples.

#### UniqWeight

An exact alignment to a conserved locus shared across many taxonomic orders (such as *rbcL* or 16S) carries far less diagnostic power than a match to a lineage-specific region. In plain terms, UniqWeight acts as a sequence-rarity weight: a 50-bp window present in references from four different orders could plausibly originate from any of them, so a read matching that window receives one-quarter the weight of a read matching a window unique to a single order. Formally, for every 21-mer κ in the batch database, let g(κ) be the number of distinct taxonomic orders whose references contain κ. A 50-bp window with 21-mer set W receives a uniqueness score ω, and the alignment uniqueness weight u_h_ is the mean score across the set of windows V_h_ spanned by alignment h (windows with ω ≥ 0.99 are omitted from storage and assigned 1):

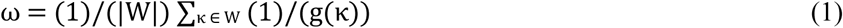

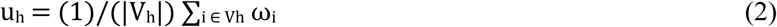

Consequently, sequence sharing among closely related species within the same order incurs no penalty, whereas sequence conservation across multiple orders scales the hit weight down roughly in proportion to the number of orders sharing the locus.

### Alignment and RELIC-LCA classification

#### RELIC-LCA in plain terms

For each read, the aligner returns all candidate reference matches. RELIC-LCA then proceeds in four steps: (i) it determines which references remain in contention, crediting back mismatches consistent with terminal post-mortem deamination; (ii) it assigns each contender a continuous evidence score rewarding high-identity, full-length matches to taxonomically distinctive and ecologically plausible regions; (iii) it sums these scores up the NCBI taxonomy so each node reflects the share of evidence supporting its clade, walking down from the root only while a single child clearly exceeds its rank-specific threshold; and (iv) in a second pass, it uses confident calls across the whole sample to gently nudge remaining ambiguous reads toward taxa that those confident calls already support. The read is assigned to the node where the walk stops. Each step is detailed below (Eqs. 3–11).

#### Alignment

Deduplicated reads are aligned with lastal (retaining MAF output) using end-to-end whole-read scoring (`-T 1`) and a bundled ancient-DNA substitution matrix (LAST release 1650) (Kiełbasa et al., 2011). This matrix was generated via last-train against NCBI nt (snapshot 2025-08-05; Supplementary Table S2) using 2,089,097 reads from eight PalaeoChip-captured aeDNA libraries spanning mammoth-steppe permafrost, lake sediments, and coprolites (Murchie, Cocker, et al., 2026; Murchie, Emery, et al., 2026; Murchie, Kuch, et al., 2021; Murchie, Long, et al., 2023; Murchie, Monteath, et al., 2021; Rowe et al., 2024). Because deamination reflects library chemistry rather than locus-specific properties, this capture-trained matrix generalizes to shotgun-like metagenomes (retraining directly on shotgun data is planned). Post-mortem damage enters classification at three distinct points: (1) the substitution matrix reduces C-to-T and G-to-A mismatch penalties across all read positions; (2) in libraries flagged as ancient (automatically by default; see Damage mode below), a terminal deamination credit adjusts candidate bitscores (Eq. 3) and restores terminal damage mismatches to matches when computing sequence identity (Eq. 5); and (3) a post-classification binomial damage test (Eq. 13) evaluates taxon authenticity (whether its reads carry the terminal damage expected of ancient DNA) without altering read assignments. Optional soft-clip recovery was disabled in all reported runs.

#### Whole-read alignment

Unlike LAST’s default local alignment (-T 0), which clips mismatching read ends whenever doing so increases bitscore, Fillet enforces whole-read end-to-end alignment (-T 1).

Under local alignment, the first one to three terminal positions cannot carry a mismatch (Supplementary Methods S1.4), artificially depressing measured terminal deamination rates and biasing both the per-taxon authenticity test and automatic damage-mode detection. Because whole-read alignments can also tie across distant lineages, Fillet applies two calibrated safeguards:

1. *Outside-best-hit floor:* Any call above genus rank is raised to the lowest common ancestor (LCA) of the called node and all equally scoring alignments outside that lineage (a zero-bit margin above genus, compared with the standard 5-bit margin at species and genus ranks; Supplementary Methods S1.5).
2. *Plurality-row composite gate:* Any internal node above order rank in which ≥ 25% of direct reads have a candidate LCA strictly above that node must achieve an internal composite authenticity score C_auth_ >0.60 (rather than 0.50) to be reported; reads from filtered rows roll up to the nearest surviving ancestor.

While whole-read alignment alone raised pooled TAS-FN across the ten development libraries from 0.793 to 0.800 and halved severe false positives (3,593 to 1,724), these two safeguards reduced moderate false positives from 7,442 down to 3,054 while leaving exact-species calls virtually unchanged (only 0.14% of exact calls shifted to conservative-exact; Supplementary Methods S1.4).

#### Damage mode

Activation of the terminal deamination credit (Eq. 3), damage-corrected identity (Eq. 5), and widened candidate window is controlled per library by `damage_mode`. In short, Fillet decides automatically by default, and users can override its decision. In the default automatic mode, Fillet probes the first 50,000 classified reads, computes the mean terminal damage rate (averaging 5’ C-to-T and 3’ G-to-A frequencies across five-base terminal windows) over reads with computable termini, and classifies the library as ancient if the mean exceeds 0.05 (users may also force ancient or modern via batch metadata, and UDG-treated libraries are forced to ancient). Recomputing this switch from final assignments across our benchmark confirmed that all nine damaged calibration libraries (0.061–0.112) as well as Marine (0.085) and Australia (0.169) resolved as ancient, whereas the three undamaged Yukon controls (0.001–0.002) resolved as modern. In development testing, toggling this switch altered exact-rank calls by ∼0.1% without affecting false positives, whereas the damage-tolerant LAST substitution matrix remained active in every library.

#### Hit scoring

*In plain terms*, each alignment carries a bitscore reflecting match length and quality, but a single deaminated terminal base penalizes a true match by ∼16 bits. Fillet therefore asks two questions: first, which references remain viable contenders? Any alignment is retained as a contender if it scores within 80% of the best hit after crediting back 8 bits per terminal deamination mismatch (5’ C-to-T or 3’ G-to-A). In the sloth example of Fig. 1b, one damaged 5’ base lowered the true sloth alignment to 169 bits against 171 for a ringed seal, until the 8-bit credit restored the sloth to 177 bits. Second, how strongly does each contender count? Fillet computes a multiplicative evidence score across normalized factors (uniqueness-weighted relative bitscore, query coverage, damage-corrected identity, alignment and read length, absolute quality, ecological plausibility, and pass-2 sample support), raising each factor to an exponent that governs its influence.

*Formally*, alignments meeting minimum quality filters (bitscore ≥ 40, *E*-value ≤ 10⁻⁵, identity ≥ 80%, length ≥ 24 bp) are retained. In ancient mode, the raw bitscore b_h_ of hit h carrying δ_h_ terminal C-to-T or G-to-A mismatches (within five bases of either end) is adjusted solely to define the competing candidate set Ω (for modern libraries, b’_h_ = b_h_):

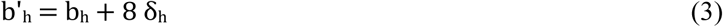

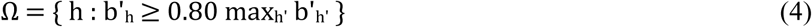

Each candidate receives an evidence score that is a product of factors:

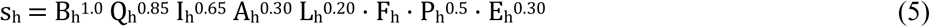

where B_h_ is the bitscore ratio relative to the read’s top hit scaled by the uniqueness weight u_h_, Q_h_ is query coverage, I_h_ is sequence identity (counting terminal deamination mismatches as matches in ancient mode), A_h_ and L_h_ are alignment- and read-length factors, F_h_ is a step-wise absolute-quality factor, P_h_ is the ecological prior (Eq. 12), and E_h_ is the pass-2 sample-level support multiplier E_h_ = 1 in pass 1; factor definitions in Supplementary Methods S1.5). To prevent weak alignments in distant clades from diluting strong signals, s_h_ is further multiplied by a cross-clade attenuation factor X_h_ determined by the taxonomic rank λ of the LCA between hit h and the read’s best-scoring hit:

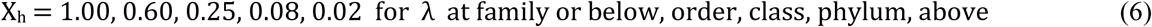

Scores are additionally modulated by lineage coherence and isolated-hit penalties, and ties across distinct clades cap the assignment at their shared ancestor.

#### Posterior-gated descent

*In plain terms*, imagine the taxonomy as a tree and each read as a walker starting at the root. Every candidate hit deposits its evidence score onto every node along its lineage, so each node holds a posterior representing its share of total hit evidence. At each step, the walker descends to the strongest child only if that child meets its rank-specific posterior threshold and clearly leads the runner-up; otherwise, the walk halts and assigns the read to the current node. In Fig. 1c, Read A splits its posterior 0.671 to 0.329 between two moa genera—falling below the 0.72 genus threshold—and therefore stops at family Emeidae, whereas Read B places 0.895 on *Anomalopteryx didiformis* (exceeding the 0.78 species threshold) and is called to species.

*Formally*, the evidence mass M(v) of node v sums the scores of all candidate hits whose lineages pass through v, and its posterior π(v) is its fraction of total candidate evidence:

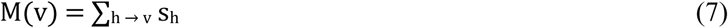

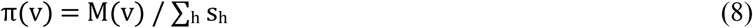

Starting at the root, let v₁ and v₂ be the top two children of node x. The walk advances to v₁ if and only if:

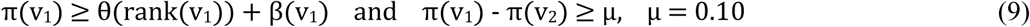

where rank thresholds θ are 0.78 (species), 0.72 (genus), 0.66 (family), 0.85 (order), 0.90 (superorder), and 0.65 (all other ranks), μ is the minimum runner-up margin, and β(v₁) = 0.10 per additional taxonomic class represented among the read’s candidate hits (Supplementary Methods S1.5). At default thresholds, the posterior condition always governs stopping, while μ acts as a safeguard if thresholds are lowered. If evidence is dispersed across many sister taxa, species-level Shannon entropy

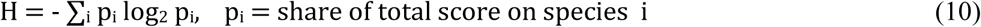

is evaluated against rank-specific ceilings (Supplementary Methods S1.5), stepping the call upward until the ceiling is satisfied. Finally, if a read’s highest raw alignment lies outside the called lineage and exceeds the best internal alignment by ≥ 5 bits, the call is raised to their shared ancestor. Cross-clade ties or outside-best-hit raises resolving at the root, "cellular organisms," or domain leave the read unclassified, whereas calls landing there via report-stage roll-up of filtered rows remain reported as classified (0.84% of classified reads across the fourteen libraries).

#### Sample-level EM refinement

*In plain terms*, the sample composition itself provides context: if high-confidence reads establish that a library contains woolly mammoth, an ambiguous read matching mammoth and a rarer relative equally well should lean gently toward mammoth. After pass 1 runs with flat sample priors, Fillet builds a sample support map σ(x) summing the posteriors of reads assigned directly to node x plus 0.5 times those assigned to its descendants (capped at genus rank). In pass 2, uncertain or conflicted reads (posterior < 0.80 or flagged as conflicted) are rescored using:

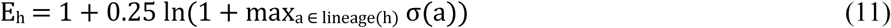

Because E_h_ enters Eq. 5 with exponent 0.30, logarithmic scaling prevents abundant taxa from overwhelming ambiguous reads: a sample support of σ = 100 increases s_h_ by only 2.15^0.30^ ≈ 1.26×, and σ = 10,000 by ≈ 1.43×.

### Ecological plausibility and taxon-level evidence

#### Ecological prior

*In plain terms*, the ecological prior asks whether a candidate taxon could plausibly have lived near the sampling site during the target time window, gently down-weighting hits to ecologically implausible taxa. An optional prior table is constructed from modern observation records (GBIF; download DOIs under *Data and code availability*, using bounding boxes scaled to sample age) and a bundled palaeo-occurrence database (147,796 records from 12 sources derived from the Paleobiology Database and Neotoma) (Peters & McClennen, 2016; Williams et al., 2018), scored by geographic distance, landmass, and age window. The prior of a hit takes the weight ρh of the most specific matching row from the hit’s taxon up to genus rank (defaulting to 1 if no row matches):

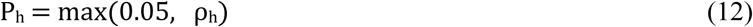

Because Ph enters Eq. 5 with exponent 0.5, a weight of 0.5 retains 71% of the hit’s evidence score and even the 0.05 floor retains 22%. Absence from occurrence records is treated neutrally, the prior is never applied above genus rank, domesticates, crops, and commensals are neutral by default, and the prior cannot generate a call independently. All benchmark runs used a frozen regional prior table (Supplementary Methods S1.8). While read-level prior weights came strictly from regional GBIF and palaeo-occurrence tables rather than simulated species lists, the separate fossil-support table—which included the simulated taxa—fed only the display tier’s ecological line (Supplementary Methods S1.8).

#### Damage and authenticity

*In plain terms*, the terminal damage test asks whether a taxon’s reads carry significantly more 5’ C-to-T and 3’ G-to-A substitutions at their ends than in their interiors, distinguishing deaminated ancient molecules from modern contamination. For example, at a 2% interior mismatch rate, 1,000 terminal opportunities yield ∼20 mismatches by chance; observing 120 provides strong evidence of ancient damage, whereas observing 24 does not. Post-classification, terminal 5’ C-to-T and 3’ G-to-A mismatches are pooled across all reads assigned to a taxon. The interior background rate p0 is estimated from internal read positions (shrunk toward 0.02), and a one-sided exact binomial test evaluates excess terminal deamination:

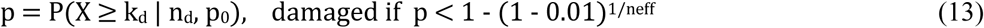

where k_d_ of n_d_ terminal opportunities are mismatched and neff = (∑i ci)² / ∑i ci² is the inverse-Simpson effective number of child lineages with read counts c_i_. To determine whether low-read detections above genus rank are reliable enough to report, Fillet computes an internal composite authenticity gate (C_auth_, distinct from the display scores C and A below): a weighted arithmetic average of seven scaled quality metrics—reference breadth, coverage evenness, read count, damage, depth ratio, mean posterior, and window coverage:

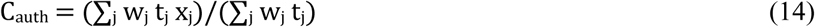

with terms x_j_ ∈ [0,1], weights w_j_ (0.29, 0.20, 0.18, 0.15, 0.11, 0.04 and 0.03 in that order) and trust factors t_j_ (Supplementary Methods S1.7). Detections above genus rank with C_auth_ below 0.50 (0.35 for terminal rows) are pruned without orphaning reads (rolling reads up to the nearest surviving ancestor), and taxa with fewer than five direct reads are suppressed. Each reported taxon also receives an evidence tier and two display scores, C and A (detailed below), which never act as pass/fail thresholds for read or taxon classification.

#### Evidence tiers

Each reported taxon is assigned to one of six evidence tiers under the default c6 scheme—T1 (strongest) through T5 (weakest), with T6 reserved for likely contaminants or blank-associated taxa. The tier summarizes eight binary evidence lines (met, unmet, or not assessable): the seven spokes of the RELIC spider chart (with Blank control active only when blank libraries are provided, and Identity active only at species rank and below) plus ecological plausibility. Only assessable lines are counted. Letting m denote met lines and u unmet lines among n assessable lines:

• T1 (Very high confidence): *u* = 0 and *n* ≥ 5.

• T2 (High confidence): *m* ≥ 3 with either *u* = 0 or a single moderate Coverage shortfall.

• T3 (Supported): *u* ≤ 2 and *m* ≥ 2.

• T4 (Tentative): *m* ≥ 1.

• T5 (Weak support): *m* = 0 (present only).

• T6 (Blank-associated): Evaluated first; assigned to user-listed contaminants or blank-enriched taxa.

Damage can only lower a tier, and undamaged libraries are capped at T2 by design. Tier symbols and figure labels align conceptually with the MetaMerge support scale (Murchie, Cocker, et al., 2026; Murchie, Emery, et al., 2026), though the two schemes are computed on distinct underlying metrics. In our evaluation, a taxon is scored as a false positive when false-positive reads outnumber true and near-true reads (the family-level placeholder Camelidae sp. PDM-2021 in Patagonia is counted as a true positive). The stacking-related tier rules were finalized prior to scoring Marine and Australia, and toggling tier rules leaves read assignments byte-identical. Because the simulations lacked extraction blanks and the ecological-plausibility table was partially circular, those two lines remain provisional until validated on empirical sediments.

In Fillet v1.1.0, an optional post-hoc safeguard (c6_t1_guard, enabled by default) caps a species-rank taxon from T1 to T2 when its regional ecological support exists only at genus rank or when a same-family sister taxon in the same library has ≥ 20× more direct reads and a median fragment length ≥ 7 nt longer.

Because this rule was fitted post hoc on the fourteen simulated libraries—reducing T1 false positives from 3 to 0 at the cost of demoting 1 of 460 true T1 calls (Supplementary Results S5.2)—our v1.1.0 T1/T2 precision represents an in-sample estimate, whereas disabling the guard reproduces the exact pre-guard benchmark tiers.

#### RELIC C and A scores and the spider chart

*In plain terms*, the seven-spoke spider chart acts as a visual report card for each taxon, summarized by two display metrics: **C** (classification quality: *is this the right organism at this rank?*) and **A** (authenticity: *does this taxon look genuinely ancient and free of contamination?*). Unmeasurable spokes are marked not assessable rather than defaulted to 1 (Fig. 10; Supplementary Figure S18; Supplementary Methods S1.11):

• **Damage:** Are the taxon’s read ends more deamination mismatched than the interiors? Maps the lower bound of a one-sided 95% Wilson confidence interval on excess terminal deamination (terminal 5’ C-to-T and 3’ G-to-A rate minus interior background) piecewise-linearly to [0, 1] (0 at ≤ 0 excess, 0.4 at 0.02, 0.8 at 0.05, and 1.0 at ≥ 0.15). Using the lower bound means that a taxon must show damage convincingly, not merely on average. With fewer than 20 terminal observations, or in a library treated with UDG, the spoke is not assessable.

• **Coverage:** Are a taxon’s reads spread across its reference or piled up on one genomic region? Reads from a real (or at least closely related) taxon tend to land across its genome whereas false positives artefacts tend to stack in conserved loci. Coverage combines reference breadth, occupied 50-bp windows relative to random expectation, and a gap check, penalized for read stacking or uneven depth.

• **Posterior:** Scales mean read posterior via (mean posterior − 0.80) / 0.20, clamped to 0-1, so a mean of 0.80 or less gives 0 and 1.0 gives 1.

• **Reads:** Are there enough reads? Scales read count n via log_10_(n/2)/log_10_(2500), clamped to [0, 1] (giving 0.21 at 10 reads, 0.59 at 200 reads, and 1.0 at ≥ 5,000 reads).

• **Blank control:** Asks whether the taxon is as common in a blank as in the sample. Scales the shrunk blank-to-sample per-read rate ratio r via clamp(-log_10_ r/2) (giving 1.0 at r ≤ 0.01, 0.5 at r = 0.1, and 0 at r ≥ 1.0). Not assessable without blank libraries.

• **Robustness:** Asks whether the evidence is concentrated on distinctive sequence. Averages normalized sequence concentration (1 − H / Hmax, entropy against its rank ceiling) and mean hit uniqueness weight u_h_.

• **Identity (species rank and below):** Determines how close the matches are after allowing for damage. This metric scales damage-corrected sequence identity via (identity − 95) / 4.5, clamped to [0, 1] and weighted by query alignment coverage.

**C** *(classification quality: is this the right organism at this rank?)* combines *Coverage*, *Reads*, *Posterior*, and *Robustness* as a weighted geometric mean so that a severe weakness on any single spoke (such as localized stacking) pulls the overall score down rather than being masked by high read counts. At species rank and below, *Identity* acts solely as a gentle downward brake when below 0.6 (∼97.7% damage-corrected identity):

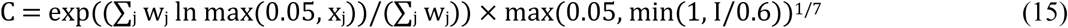

with weights wj = (1, 1, 0.5, 0.5) for *Coverage*, *Reads*, *Posterior*, and *Robustness*, spoke floor 0.05, and Identity spoke I. Damage and blank controls never enter C.

**A** *(authenticity: does the taxon look ancient and not like a contaminant*?) is the geometric mean of the *Damage* (D) and *Blank control* (K) components (each floored at 0.05; if one is unassessable, A equals the other, and if neither is assessable, A displays as a dash). In undamaged or UDG-treated libraries, *Damage* is omitted from A, and taxa falling confidently below half the library’s overall damage rate are flagged.

To prevent laboratory contaminants from appearing authentic, A is capped at 0.19 (red) when a taxon is at least as abundant per read in a blank as in the sample, ramping in smoothly between 5 and 20 blank reads (b) and lower-bound blank-to-sample ratios (r_lo_) between 1 and 2:

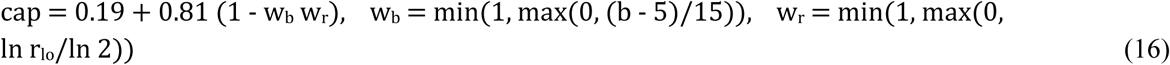

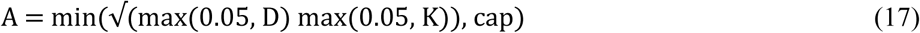

where cap = 1 when no blank veto applies. The ecological-context badge (*fossil*, *native*, *GBIF*, *nearby*, *neutral*, *implausible*, *no record*, or *not checked*) is displayed alongside C and A without altering either score. The classifier’s own gate composite (Eq. 14) is not part of C or A and is listed in tooltips and exports.

#### Browser and outputs

Each run outputs a per-taxon summary TSV, per-read classification table, run profile (fillet_run.toml), and a portable SQLite database embedding all alignments for exploration in the Qt browser (Fig. 9; Supplementary Methods S1.10). Publication-ready evidence heatmaps (taxa × samples with corner tier badges) can be generated directly from .fillet files via the CLI (fillet plot --type evidence-heatmap) or browser GUI, exporting vector (PDF, SVG), raster (PNG), and tabular (TSV) outputs, and has options for the tier filter (--tier-filter), direct or cumulative cells (--cells) and the number of taxa (--top-n).

### Benchmark design and evaluation

All benchmark evaluations were conducted on whole-read runs graded with a single scorer version (v2).

#### Simulated datasets

Synthetic ground-truth metagenomes with one known source taxon per read pair were generated using gargammel (Renaud et al., 2017) for fragment simulation, post-mortem deamination, and adapter ligation, followed by ART (Huang et al., 2012) for 2 × 75 bp paired-end sequencing. Simulated fragment lengths followed a log-normal distribution (20–150 bp, mode ∼40 bp), and double-stranded deamination (5’ C-to-T and 3’ G-to-A) was simulated via deamSim under the Briggs–Johnson model with single-strand deamination rates scaled by scenario age (0.30–0.65; Supplementary Methods S2). Standard Illumina adapters were added with adptSim; single-stranded chemistry, UDG treatment, and extraction blanks were not simulated.

Each regional dataset shares a 30-genome prokaryotic background (Ontario adds seven soil microbes) alongside a region-specific community. New Zealand (NZ, 1,061,146 read pairs; focal source *Anomalopteryx didiformis*, 230,000 reads or 22%) and East Africa (EAfrica, 1,058,746 read pairs; focal source *Loxodonta africana*, 230,000 reads) yielded 1,137,529 and 1,133,926 alignment queries after adapter trimming, mate merging (914,320 and 912,550 merged reads, plus 119,443 and 118,895 unmerged pairs evaluated as separate mate records), adapter-remnant removal (6,279 and 6,616 records), and deduplication (9,398 and 9,798 records), with 20.6% and 21.2% of queries producing no alignment and 1,020,585 and 1,017,531 read pairs surviving for per-pair scoring (Supplementary Table S13). Marine (898,346 read pairs) and Australia (1,083,346 read pairs) followed the same design, while a blinded 390-species community (SEA390, 50 million single reads) is planned for the full journal submission.

#### Compared methods

Fillet was run with default settings across all datasets. Two new comparison workflows were executed following established practice (Camacho et al., 2009; Fellows Yates et al., 2021; Huson et al., 2007): preprocessing with nf-core/eager, followed by either **(A)** Map-filter→BLASTn→MEGAN, read mapping against a regional organelle panel (curated PNW-QuatRefs-Hakai reference for the Yukon libraries and, for every other region, a region-specific reference built with TackleBox: FlyGuide and Spinner), Picard deduplication, and BLASTn search, or **(B)** megablast→MEGAN, megablast search of all preprocessed reads (≥ 24 bp, exact-sequence deduplicated). Both workflows queried NCBI nt (2026-06-11) followed by MEGAN blast2rma LCA assignment (top 15%, minimum bitscore 50, maximum *E*-value 10⁻⁷, minimum support 3 for BLASTn and 10 for megablast; Supplementary Methods S3.1). BLASTn and megablast outputs were graded with the same descendant-aware scorer and taxonomy as Fillet so calls more specific than the simulated truth were not penalized as wrong branches. Fillet queried nt (2026-07-20); BLASTn results from this study (nt 2026-06-11) and the archived coprolite benchmarks (nt 2024-04-09) are reported separately and never pooled.

For the Yukon series only, (Murchie, Cocker, et al., 2026) were graded under identical rules: nf-core/eager + Kraken 2 against a RefSeq mitochondrial database (Wood et al., 2019), MALT against a custom organelle database (Herbig et al., 2016), aMeta with KrakenUniq or MALT (Pochon et al., 2023) (settings in Supplementary Table S15), and BLASTn against nt (2024-04-09; Supplementary Methods S3.2). Because Holi outputs (Pedersen et al., 2021, 2026) survived only as per-taxon counts summing to 6.9× the input read count, they were conformed to ground truth at the taxon level under optimistic, neutral, and pessimistic assumptions and are reported as a range (Supplementary Note S4).

#### Per-read scoring

*In plain terms*, per-read scoring evaluates two questions: how much of the true taxonomic lineage did a call recover (*recall*), and how much of the called lineage is incorrect (*divergence*)? Picture the true lineage from root to species as a chain of ten nodes. A call at the true genus recovers nine nodes with zero wrong nodes (score 0.9); a call to a sister species in the same genus recovers nine nodes but adds one wrong species node (0.9 − 0.1 = 0.8); a call to an incorrect family sharing six nodes scores 0.6 − 0.4 = 0.2; and an unclassified read scores zero. Deeper true calls earn higher scores, while wrong turns are penalized proportionally to how far down an incorrect branch they descend.

*Formally*, for a read with true source taxon s and called taxon c, let S and C be their lineages in the NCBI taxonomy from the root to the taxon, inclusive, and m = |C ∩ S| the number of shared nodes. Lineage recall, divergence and the per-read taxonomic accuracy score are

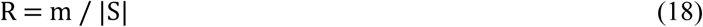

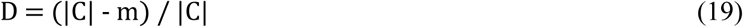

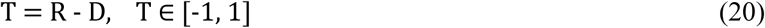

Correct ancestor calls have D = 0 and lose credit only for coarser rank, whereas unclassified reads receive R = D = T = 0. Each classified read is also assigned to a discrete outcome category:

• **Exact:** Called at or below the true taxon.

• **Near:** Correct ancestor at genus rank, or a sister species within the correct genus (shared ancestor at species or genus rank).

• **Ancestor:** Correct ancestor at family rank or above.

• **FP_moderate:** Wrong-branch call sharing an ancestor from family up to class (or unranked shared ancestors with T ≥ 0.20).

• **FP_severe:** Wrong-branch call sharing an ancestor above class (FP denotes FP_moderate + FP_severe).

A small curated table of taxonomic equivalences (*Equus lambei* / *E. ferus* / *E. caballus*; *Cylindrospermopsis* / *Raphidiopsis*; *Urocitellus parryii* / *U. richardsonii*) is graded as *near* regardless of which member is called to prevent unsettled nomenclature from inflating wrong-branch counts (Supplementary Methods S2.3). In Figs. 3 and 4, the false-positive group (red outline) comprises all wrong-branch calls plus non-ancestor *near* calls (wrong species within the correct genus, including curated sister pairs). Reads removed prior to alignment are categorized as true negatives (TN: duplicates per each method’s own rule, or out-of-scope taxa; Supplementary Methods S2.3) or removed before alignment (pairs shorter than 24 bp after fastp trimming, or adapter remnants; grouped with unclassified reads).

#### Scoring population and summaries

*In plain terms*, all classifiers are evaluated against the exact same denominator—all reads entering the pipeline—so a method cannot inflate accuracy by discarding difficult reads. TAS (taxonomic accuracy score) measures call quality among classified reads; TAS-FN (TAS minus false negatives) measures total correct lineage recovered across the entire unique input, penalizing missed reads; and the false-discovery proportion (FDP) measures the fraction of classified reads placed on a wrong branch. For example, classifying 100 of 200 unique reads at a mean score of 0.9 yields TAS = 0.90 but TAS-FN = 0.45.

*Formally*, every method is evaluated over the original input of N read pairs; removed reads remain accounted for within N so all categories sum to N. With n_c_ classified reads:

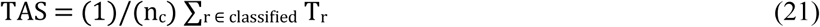

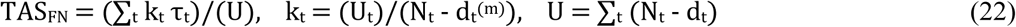

where τ_t_ is the sum of T over classified reads of true taxon t, d_t_ is the duplicate count removed by Fillet, and d_t_^(m)^ is the duplicate count removed by comparator m (d_t_^(m)^ = 0 for methods that do not de-duplicate). Thus, k_t_ = 1 for Fillet and k_t_ rescales non-deduplicating comparators to the unique-read universe U under the assumption that removed copies inherit their representative’s assignment.

Unclassified, out-of-scope, and pre-alignment filtered reads contribute zero to the numerator while remaining in U. False-positive summaries are reported across three denominators—classified reads (FDP), unique input (FPU), and total input (FPN):

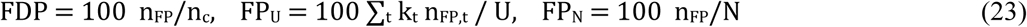

Because deduplicated copies are scored as true negatives by convention, no classical true-negative universe exists and FPU and FPN are percentages rather than classical false-positive rates. Pooled metrics are computed strictly as ratios of summed numerators and denominators rather than averages of ratios (Supplementary Methods S2.6). Because deterministic settings were used for single runs, replicate variance intervals are not reported (taxon-level bootstrap intervals are planned).

### Compute environment

All benchmarks were executed on a shared Linux server (*ursus*; Red Hat Enterprise Linux 9; dual-socket Intel Xeon Gold 6548N CPUs, 64 physical / 128 logical cores; 2,015 GiB RAM). Both Fillet and the BLAST pipelines were allocated 48 threads, though concurrent background jobs occasionally overlapped (host load reached ∼60 during the Patagonia build). Wall time, CPU time, and peak memory (summed resident set size in GiB, including memory-mapped database pages) were recorded per pathway with BenchMark and per sub-stage with Fillet’s internal BenchMark profiler (Fig. 11; software versions in Supplementary S8, Table S26).

### Software development and use of AI

Fillet was designed, directed, and validated by the first author (T.J.M.) over ∼8 months (April to late December 2026) using Claude Code (Anthropic) in a hierarchical agentic workflow in which sub-agents implemented and tested code modules while independent adversarial verifier agents audited consequential claims. Multiple models were used throughout the recursive hierarchical workflow to cross-validate and iterate in an agentic loop (e.g. Sonnet, Opus, Fable). All architectural decisions, scientific judgments, validation criteria, and final acceptance of code, results, and manuscript text rested solely with T.J.M and L.N. The v1.1.0 repository (commit 2546844) comprises ∼158,000 non-comment lines of Python and ∼127,000 lines of automated tests; the final sharded test run passed 11,630 tests (nine load-sensitive tests passed immediately upon standalone rerun). Benchmark evaluations ran on a frozen development snapshot (f3641f9b3070) with all effective parameters logged in 00_RUN_INFO.json and independently re-scored against ground truth.

#### Release identity

The release (Fillet v1.1.0) contains minor post-benchmark updates. We verified classification equivalence directly: the sole modified classification code path—an optional per-sample damage_mode metadata column—was absent from all eight benchmark batch sheets, and re-running Yukon_up (86,016 deduplicated reads) produced byte-identical read assignments and taxon tables, differing only in the displayed C and A scores of two taxa (Supplementary Methods S1.12). Subsequent interface and performance commits (e.g. tier icons, node badges, launch-wizard layout, built-in evidence heatmap, panel display fixes, screening database page-cache release, and optional alignment database pre-warming) do not touch alignment, taxonomy, or classification logic. The sole tier-logic addition (c6_t1_guard; *Methods, Evidence tiers*) affects only displayed tiers and reproduces pre-guard benchmark tiers identically when disabled.

## Data and code availability

Fillet v1.1.0 is open-source software released under the AGPL-3.0-or-later license, uniform across the TackleBox suite (Fillet, PalaeoSCOPE, FlyGuide, FlyForge, Spinner, MetaMerge, and BenchMark). Source code (scheduled for public release in mid-December 2026) is hosted on GitHub for Fillet (https://github.com/tjmurchie/Fillet, release tag v1.1.0), TackleBox (https://github.com/tjmurchie/TackleBox), and BenchMark (https://github.com/tjmurchie/BenchMark), with the archived release deposited in the Zenodo record https://doi.org/10.5281/zenodo.24843029 (commit 2546844, together with the data described below); GitHub continues to carry later releases.

Benchmark evaluations used frozen development snapshot f3641f9b3070. Reference databases were built from NCBI nt snapshot 2026-07-20 and the NCBI taxonomy dump retrieved 11–12 June 2026 (snapshot label 2026-06-11), with build manifests and the screening-database identifier (FILLET-KRAKEN-2026-07-20-6a33038d) recorded in *Methods*; the bundled palaeo-occurrence database (65 MB SQLite) ships directly with Fillet. Simulated reads, ground-truth tables, per-read scored outputs, and benchmark summaries, with checksums, are deposited in the same Zenodo record; the blinded 390-species challenge (SEA390) will be deposited as a separate, later record. Occurrence tables for the ecological prior derive from GBIF, the Paleobiology Database, and Neotoma.

## Author contributions

**Libby Natola** (L.N.) generated the six core Yukon simulated libraries (Yukon_up, Yukon_up_damage, Yukon_up_bac, Yukon_up_bac_damage, Yukon_up_bac_euk and Yukon_up_bac_euk_damage; not Yukon_varlen), executed the runs and benchmarks for Holi, aMeta, and all non-BLAST comparators, and edited the manuscript.

**Tyler J. Murchie** (T.J.M.) conceived the study, designed and developed Fillet and the other TackleBox software, generated the regional simulated libraries and Yukon_varlen, executed the nf-core/eager→BLASTn/megablast→MEGAN workflows, performed all scoring and statistical analyses, prepared the figures, and wrote the manuscript.

## AI-assistance statement

Fillet was developed by the first author (T.J.M.) using Claude Code (Anthropic) and, in part, GPT-5.x (OpenAI); companion TackleBox modules (`FlyGuide`, `FlyForge`, `Spinner`, `MetaMerge`) were initiated with GPT-5.x and completed and refined with Claude Code (*Methods, Software development and use of AI*). Under T.J.M.’s direction, these tools assisted with code implementation, test generation, documentation, and drafting or editing manuscript text, tables, and figure scripts. Study design, algorithmic architecture, scientific judgment, validation criteria, and final acceptance of all code, results, figures and prose rested exclusively with the authors, and no AI system is listed as an author. T.J.M. independently audited all outputs, traced every reported statistic to recorded run logs, and verified consequential claims using separate adversarial AI reviewer agents alongside manual review. No confidential data, personal information, or access credentials were provided to AI tools; all work used simulated reads, public databases (NCBI, GBIF, Paleobiology Database, Neotoma), and software logs, consistent with bioRxiv authorship and AI-use policies. Illustrations of relevant organisms in the figures were generated with Firefly (Adobe). Various models in ChatGPT (OpenAI) and Gemini (Google) were used as additional adversarial reviewers to cross-check the final manuscript.

## Acknowledgements

We thank our colleagues at the Hakai Institute—particularly ancient DNA team members Danielle Grant, McIntyre Barrera, Chris Hebda, and Evan Morien—along with other members of the Biodiversity Genomics division for their feedback and support throughout development. Thanks to Sam Albers, Matthew Foster, and other members of the Hakai IT team for their ongoing support. We are especially grateful to Eric Peterson and Christina Munck. This work was supported by an NSERC Alliance grant with Hendrik Poinar, and so we thank the McMaster Ancient DNA Centre and all of its members for their ongoing collaboration and support.

