## Supplemental materials for "Evidence-weighted taxonomic classification of ancient metagenomes with TackleBox: Fillet"


#### Table of contents



- S1. Supplementary Methods ... 3
  - S1.1 Pipeline stages, entry points and default settings ... 3
  - S1.2 Databases used for the reported runs ... 5
  - S1.3 Reference curation rules (RefKing) ... 5
  - S1.4 Damage-tolerant alignment ... 6
  - S1.5 RELIC-LCA, step by step ... 8
  - S1.6 UniqWeight (Eqs 1-2) ... 10
  - S1.7 Damage assessment, authenticity and evidence tiers ... 11
  - S1.8 Ecological plausibility priors ... 11
  - S1.9 Code identity and settings ... 12
  - S1.10 Browser ... 12
  - S1.11 RELIC C and A scores, spokes and how Coverage is computed ... 12
  - S1.12 Release-identity check ... 14
  - S1.13 Within-clade deconvolution (display only) ... 14
- S2. Benchmark data and scoring ... 15
  - S2.1 Simulated regions and libraries ... 15
  - S2.2 Population rule ... 17
  - S2.3 Per-read outcome categories ... 17
  - S2.4 Per-read TAS and its components ... 19
  - S2.5 True-negative handling and metric complementarity ... 19
  - S2.6 Summary metrics ... 19
  - S2.7 Missing-taxa checks and read accounting ... 21
  - S2.8 Simulated taxa in all 14 libraries (Table S13) ... 22
  - Table S13.1: Yukon_up ... 23
  - Table S13.2: Yukon_up_damage ... 24
  - Table S13.3: Yukon_up_bac ... 25
  - Table S13.4: Yukon_up_bac_damage ... 26
  - Table S13.5: Yukon_up_bac_euk ... 27

- Table S13.6: Yukon_up_bac_euk_damage ... 30
- Table S13.7: Yukon_varlen ... 33
- Table S13.8: Patagonia ... 36
- Table S13.9: Ontario ... 38
- Table S13.10: WEurope ... 42
- Table S13.11: NZ ... 45
- Table S13.12: EAfrica ... 47
- Table S13.13: Marine ... 49
- Table S13.14: Australia ... 51
- Table S14. The shared background of 30 bacteria ... 54

S3. Comparison methods ... 57

- S3.1 BLASTn and megablast pathways run for this study ... 57
- S3.2 Archived tests of Murchie, Cocker, et al., 2026, Yukon libraries only ... 57
- S3.3 Labelling rules ... 58

S4. Holi per-taxon conformation and limitations ... 59

S5. Supplementary results ... 60

- S5.1 Headline metrics ... 60
- S5.2 Evidence-tier precision (Table S17) ... 63
- S5.3 Sources of the false-positive taxa (Table S19) ... 67
- S5.4 Read length and error (Table S20) ... 70
- S5.5 The high-rank gate trigger (Table S21) ... 71
- S5.6 Resource use (Tables S22 and S23) ... 72
- S5.7 Reference-selection keyword audit (Table S24) ... 75

S6. Qualitative feature comparison with other tools (Supplementary Note S6) ... 77

S7. Planned analyses ... 83

S8. Software, data and code availability ... 84

References ... 86

S9. Glossary ... 91

Supplementary figures ... 92

**Abbreviations.** Spelled out at first appearance in this document and the main text: aDNA, ancient DNA; NCBI, National Center for Biotechnology Information; nt, NCBI's non-redundant nucleotide sequence database (as a unit of read length, nt denotes nucleotides); RefSeq, NCBI's curated reference sequences; GenBank, NCBI's archive of submitted sequences; BLAST, Basic Local Alignment Search Tool (BLASTn for nucleotide queries; megablast for highly similar sequences); MEGAN, MEtaGenome ANalyzer; MALT, MEGAN Alignment Tool; LCA, lowest common ancestor; RELIC-LCA, Read Evidence-weighted Likelihoods for Inferred Classification with LCA assignment; EM, expectation-maximisation; KrakenUniq, a *k*-mer classifier incorporating unique *k*-mer counts; LAST, adaptive-seed sequence aligner; MAF, multiple alignment format; RefKing, Fillet's kingdom-aware reference-selection rules; UniqWeight, hit uniqueness weight; TAS, taxonomic accuracy score (lineage recall minus divergence); TAS-FN, TAS over all unique input reads with unclassified reads scored as zero; FDP, false-discovery proportion (wrong-branch share of classified reads); FP, false positive (FP_moderate or FP_severe); TP, true positive; near_TP, near true positive (correct to genus but not species); pTP, partial true positive (correct ancestor at family rank or above); TN, true negative (read removed by rule, such as deduplication or out-of-scope filtering); C and A, RELIC classification-quality and authenticity display scores; T1–T6, evidence tiers (T1 strongest, T6 blank-associated/contaminant); SES, stack excess score; GBIF, Global Biodiversity Information Facility; PBDB, Paleobiology Database; UDG, uracil-DNA glycosylase; BAM, binary alignment map; WGS, whole-genome shotgun; FASTA/FASTQ, sequence file formats; DOI, digital object identifier; NZ, New Zealand; WEurope, Western Europe; EAfrica, East Africa; SEA390, blinded simulated South-East Asian community of 390 species; bp, base pairs; CPU-h, CPU-hours; GB, TB, GiB, TiB, gigabytes, terabytes, gibibytes, tebibytes.

**Conventions.** Reported figures reflect final evaluations across 14 simulated libraries (~15.4 million read pairs) from a single frozen Fillet snapshot (S1.9), graded under the scoring rules of S2. Method labels in tables and figures follow: "this study" for Fillet and the nf-core/eager + BLASTn/megablast pathways run here (nt 2026-06-11); "Murchie, Cocker, et al., 2026" (or "2026a") for archived Yukon benchmarks from that study (S3.2); and "older nt snapshot" for the archived BLASTn run on nt 2024-04-09 (S3.1, S3.3). Supplementary Tables are numbered S1–S27 in order of caption. Supplementary Figures are numbered S1–S19 (S1 in three parts, S1a–S1c), and sections S1–S9. Section S1.4 contains the detailed substitution-matrix and whole-read alignment analyses summarized in main-text *Methods*.

**Software development.** Fillet was designed and directed by the first author (T.J.M.) and implemented with Claude Code using a hierarchical multi-agent workflow with automated tests and adversarial verifier agents (see main-text *Methods*, *AI-assistance statement*, and S8).

**Contents:** S1 Supplementary Methods; S2 Benchmark data and scoring (including all simulated taxa); S3 Comparison methods; S4 Holi per-taxon conformation; S5 Supplementary results; S6 Qualitative feature comparison with other tools (Supplementary Note S6); S7 Planned analyses; S8 Software, data and code availability; S9 Glossary; Supplementary Figures S1–S19.

### S1. Supplementary Methods

#### *S1.1 Pipeline stages, entry points and default settings*

Fillet executes via `fillet batch` (multi-library metadata sheet sharing one batch reference build), `fillet metagenome` (single sample), or `fillet classify` (classifying existing alignments). Stages proceed sequentially—preprocess, screen, build reference, align, classify, and outputs—with resumable per-chunk completion markers during alignment. Table S1 summarizes each stage and its default configuration keys (logged in each run’s 00_RUN_INFO.json).

**Table S1. Pipeline stages and default settings.**

| Stage | Operation | Defaults |
| --- | --- | --- |
| 0 Preprocess | adapter trimming and pair merging (fastp; AdapterRemoval2 optional), poly-G trimming for two-colour chemistries, length filter, removal of exact-sequence duplicates | minimum read length 24 bp; duplicates removed here are scored as duplicate true negatives (S2.3) |
| 1 Screen | KrakenUniq (Kraken2 fallback) against a screening database built from the same nt snapshot; detected taxa become seeds for reference construction | at least 5 reads and 50 unique k-mers per taxon. Screening decides which references are built and removes no reads |
| 2 Reference build | kingdom-aware reference subset from NCBI nt (S1.3), per-taxon caps, LAST index, uniqueness-weight index (S1.6) | one database per batch, cached by the hash of the seed-taxon set; candidate lists can be pooled across libraries; reference mode `organelles-prokaryotes` |
| 3 Align | lastal -m 1000 -T 1 -P <threads> -p nt_adna.train (MAF output; whole-read scoring) with the damage-tolerant substitution matrix (S1.4) | chunked and parallel; MAF retained so aligned strings are available for damage assessment |
| 4 Classify | RELIC-LCA (RELIC: Read Evidence-weighted Likelihoods for Inferred Classification) per read, sample-level EM, taxon summaries, damage and authenticity assessment, plausibility annotation (S1.5, S1.7, S1.8) | settings below |
| 5 Outputs | `taxon_summary.tsv`, `read_assignments.tsv.gz`, a single portable SQLite file (`.fillet`) with per-read alignment evidence, spreadsheet report, damage plots | only taxa with at least 5 direct reads are written |
| Hit filters | bitscore / e-value / identity / alignment length | at least 40 / at most 1e-5 / at least 80% / at least 24 bp |
| Candidates | top-bitscore fraction | 0.80 |
| Damage | mode; probe size; ancient threshold; terminal bases; bitscore credit | auto; 50,000 reads; 0.05; 5; 8 bits per terminal mismatch (applies only to libraries resolved ancient; S1.4) |
| Score exponents | bitscore / query coverage / identity / aligned length / read length / prior / EM | 1.0 / 0.85 / 0.65 / 0.30 / 0.20 / 0.5 / 0.30 |
| Assignment | posterior thresholds species / genus / family / order / superorder / other; minimum margin | 0.78 / 0.72 / 0.66 / 0.85 / 0.90 / 0.65; 0.10 |
| Diversity boost | per additional class / order / family / genus among candidate hits | 0.10 / 0.10 / 0.10 / 0.0 |
| Within-genus aggregation | factor for clearly inferior congeneric species; tie band; kingdoms | 0.25; 3%; animals |
| Entropy pull-up | ceilings species / genus / family / order | 1.8 / 2.2 / 3.0 / 3.5 bits (on) |
| Outside-best-hit floor | margin: above genus rank / species and genus | 0.0 bits / 5.0 bits (on) |
| EM | iterations; reclassification posterior; ancestor ceiling | 1; below 0.80; genus |
| UniqWeight | k; window; group rank | 21; 50 bp; order (on when the index exists) |
| Output gate | composite authenticity v2 gate (above-genus and leaf rows); high-rank bar; above-LCA trigger | `hybrid_above_genus` (0.50 internal / 0.35 leaf); 0.60 for internal rows above order rank; 0.25 of direct reads |

##### *S1.2 Databases used for the reported runs*

**Table S2. Reference resources.**

| Resource | Version / location | Note |
| --- | --- | --- |
| NCBI nt (BLAST database) | snapshot 2026-07-20, with an accession index (`nt_accession_index.tsv.gz`) | used by Fillet reference construction and by the KrakenUniq screening build |
| NCBI taxonomy | dump of 2026-06-11 (directory `taxdb/2026-06-11`) | used by Fillet, by all scoring, and for rank and lineage logic |
| KrakenUniq screening database | build FILLET-KRAKEN-2026-07-20-6a33038d (kingdom-aware subset of nt) | about 740 GB on disk, of which the k-mer table `database.kdb` is 730 GB |
| LAST substitution matrix | `nt_adna.train` (S1.4) | trained on nt snapshot 2025-08-05; not retrained for later snapshots |
| Comparison pathway | nt snapshot 2026-06-11 for the BLAST pathways run here; nt 2024-04-09 for the older BLASTn run | S3 |

Two commands prepare a laboratory for use: `fillet download-nt` (wraps NCBI `update_blastdb.pl`, resumable, per-volume integrity check, builds the accession index, fetches the taxonomy dump, writes a build manifest) and `fillet build-kraken-db`. A laboratory with a local nt can build only the accession index. Build manifests record the snapshot date (derived from BLAST database metadata), tool versions, parameters and file fingerprints, and give each build a citable identifier. A pre-flight integrity check (`fillet check-db`) looks up a stratified per-volume sample of accessions with `blastdbcmd` and aborts a build if the returned accession or taxid differs from the request; per-call accession validation is repeated during reference extraction.

**Corrupted nt snapshots and the integrity checks.**

Prior to the final build, we discovered an accession-to-record index defect in two NCBI nt snapshots (2026-03-31 and 2026-06-11), where `blastdbcmd -entry` silently returned unrelated records (exit code 0). A stratified audit of 100 accessions per volume across five snapshots (~120,900 lookups) found zero mismatches in 2023-11-01 (116 volumes), 2025-02-27 (229), and 2025-08-05 (235), but 23.28% mismatches in 2026-03-31 (72 of 305 volumes, all in a contiguous high-numbered block) and 43.21% in 2026-06-11 (140 of 324 volumes, likewise contiguous). Affected volumes were 100% corrupted, and the defect reproduced across both `update_blastdb.pl` and parallel Aspera downloads despite valid NCBI MD5 checksums. Underlying sequence data were intact: for 21 of 22 mismatched accessions, a BLASTn sequence search against the same database recovered the true accession at 100% identity, confirming an index-only defect that did not affect sequence-based searches (such as our BLASTn and megablast comparison runs on nt 2026-06-11). We reported the issue to NCBI and excluded both snapshots from Fillet reference builds. Because corruption is localized to whole volumes, `fillet check-db` tests a fixed sample from every volume (default 3 per volume pre-flight; up to 100 for full audits) and fails on any single mismatch. During reference extraction, every record fetched via `blastdbcmd -target_only` (preventing false corruption flags on byte-identical sibling accessions, fixed in v0.10.2) is verified against its requested accession, with mismatches excluded and logged in the build manifest. The final nt 2026-07-20 snapshot passed pre-flight verification across all 345 volumes (1,035 lookups, 0 mismatches).

##### *S1.3 Reference curation rules (RefKing)*

*Rationale.* Because NCBI `nt` is dominated by nuclear contigs, scaffolds, and unverified entries containing cross-kingdom conserved loci (plastid genes, rDNA, housekeeping genes), unfiltered searches yield high-confidence false positives on short reads. RefKing restricts reference selection per seed taxon and kingdom to sequence classes informative for short, damaged fragments (Table S3).

**Table S3. RefKing record-quality tiers (1 preferred) and per-kingdom caps.**

| Tier | Record class | Kingdom rules |
| --- | --- | --- |
| 1 | organelle genomes (mitochondrial, plastid), including near-complete "partial genome" records (at least 80% of typical length) | Animals: mitochondrial genomes only, pool of 15 and 8 kept by greedy MinHash diversity, length ceiling 20,000 bp, no nuclear chromosomes. Plants: chloroplast and mitochondrial genomes, caps 3 plastid and 2 mitochondrial. Fungi: at most 2 organelle genomes. Other eukaryotes: at most 2 mitochondrial and 2 plastid genomes. Bacteria and archaea: no organelle records |
| 2 | RefSeq complete chromosomes / complete bacterial genomes | Bacteria and archaea: up to 3 complete genomes per taxon (15 Mb ceiling). Viruses: up to 3 complete genomes per taxon |
| 3 | RefSeq transcripts | |
| 4 | barcode markers (for example COI, ITS, 16S, rbcL, matK) | barcode caps, one flat budget per exact taxid across all loci in the mode used (a per-locus cap exists but is applied only to the screening database): bacteria 10 (16S/23S); animals 5 (CO1, cytb, 12S, 18S, 28S); plants 5; fungi 10; other eukaryotes 8; viruses 5. The keyword list that identifies barcode records does not include psbA-trnH, rpoC, ndhF, ycf6-psbM, trnS-psbZ or related plastid spacers (S5.3, S5.7, Table S24) |
| 5 | long GenBank records (1,000 bp or longer; not predicted, not scaffold) | bacteria cap 5; animals 0; plants 0; fungi 3; other eukaryotes 3; viruses 5 |
| 6 | predicted records (XM_/XR_) | |
| 7 | short GenBank records (300-999 bp) | cap 0 |
| 8 | scaffolds, unplaced and unverified records | always excluded |

Caps were traced in `builddb.py`.

*Universal filters and per-kingdom caps.* Viruses retain up to 3 complete genomes, 5 barcode records and 5 long GenBank records per taxon. Across all kingdoms, records $< 300$ bp, sequences with $> 5\%$ N bases after trimming, terminal adapter remnants, or $> 60\%$ low-complexity windows are excluded, and final batch databases are indexed with `lastdb`. During chunked screening-database construction, within-taxon sequences sharing $\geq 0.90$ 31-mer MinHash similarity (Jaccard) are collapsed, whereas batch alignment databases are thinned by the per-taxon caps in Table S3 (ranked RefSeq first, then longest first; S5.3): animals retain up to 8 mitogenomes (selected via greedy MinHash diversity from a pool of 15) plus barcode markers; prokaryotes retain up to 3 complete genomes ($< 15$ Mb) plus rRNA loci; plants retain 3 plastid and 2 mitochondrial genomes; and fungi and other eukaryotes retain 2 organelle genomes. Barcode records share a flat per-taxid budget (animals 5, plants 5, fungi 10, other eukaryotes 8), long non-barcode GenBank records are capped at 0 for animals/plants and 3 for fungi/other eukaryotes, and short GenBank records are excluded.

##### ***S1.4 Damage-tolerant alignment***

*Substitution matrix.* Fillet aligns reads with LAST using an ancient-DNA substitution matrix generated via `last-train` (LAST release 1650; last-train -P 64 <nt_2025-08-05_lastdb> <training_reads>) on 2,089,097 unique mapped reads ($\geq 24$ bp, adapter-filtered) from eight PalaeoChip-captured sediment and coprolite libraries (Table S4). The packaged matrix (md5 a140c295, gap opening 34, extension 5) is unmodified last-train output and was not retrained for later nt snapshots.

**Table S4. Training libraries of the substitution matrix.**

| Library | Source | Unique reads used |
| --- | --- | --- |
| UA-08b | Rowe et al. 2024 | 651,463 |
| SP-1 | Rowe et al. 2024 | 237,787 |
| C4 | Crawford Lake (Murchie, Emery, et al., 2026, Mol Ecol 35:e70529) | 22,097 |
| CLO-57-EAP | Crawford Lake (Murchie, Emery, et al., 2026, Mol Ecol 35:e70529) | 35,651 |
| SC-16-EAP | ground-squirrel coprolite (Murchie, Cocker, et al., 2026) | 617,485 |
| PHP-13, PHP-15, PHP-6 | Yukon permafrost series (Murchie, Kuch, et al., 2021; Murchie, Monteath, et al., 2021; Murchie et al., 2022; Murchie et al., 2023) | 195,330; 184,162; 145,122 |
| **Total** | | **2,089,097** |

Because `LAST` scores alignments position-independently, the matrix simply penalizes transitions less than transversions: C→T (−13) and G→A (−11) cost less than transversions against match scores of +5 to +8 (Table S5). Terminal deamination is modeled subsequently by Fillet via an +8-bit credit for 5' C→T (first 5 bases) and 3' G→A (last 5 bases) mismatches alongside damage-corrected identity (S1.5). Alignment runs via `lastal -m 1000 -T 1` for end-to-end scoring. In this document, "bitscore" and "bits" for LAST hits mean LAST's raw alignment score, not a normalised bit score; with this matrix one raw unit is about 0.34 true bits.

**Table S5. The substitution matrix (rows: reference base; columns: read base).**

| Reference \ read | A | C | G | T |
| --- | --- | --- | --- | --- |
| A | +5 | -26 | -18 | -24 |
| C | -29 | +6 | -21 | -13 |
| G | -11 | -23 | +8 | -27 |
| T | -30 | -14 | -23 | +5 |

*Worked example (Patagonia, 34-nt read).* A read from *Mylodon darwinii* carries a terminal 5' C→T mismatch (−13) at position 2 (raw score 169), whereas against *Pusa hispida* it carries an interior G→A mismatch (−11) at position 11 (raw score 171). Crediting +8 bits for the terminal deamination mismatch lifts *M. darwinii* to $b' = 177$ against 171 for *P. hispida*, restoring the true source (Fig. 1).

*Whole-read alignment and terminal clipping (Supplementary Figure S3).* Unlike LAST’s default local alignment (`-T 0`), which soft-clips mismatching read termini whenever doing so raises running score, Fillet enforces whole-read end-to-end alignment (`-T 1`). In a benchmark test on damaged library Yukon_up_bac_euk_damage (51-bp reads, 18.3% simulated 5' C→T at base 1), `-T 0` clipped ≥ 1 base from 10.9% (5') and 10.5% (3') of assigned reads, leaving 0% measured substitutions at aligned positions 1–2 (0 of 166,490 and 186,155 reference-C sites) and artificially shifting the damage peak to position 4 (4.3%; Supplementary Fig. S3a–c). Across libraries, local alignment understated pooled terminal damage (positions 0–4) by 1.9–4.5× (4.3–5.5% observed vs. 8.9% in fixed-length and 21.1% in Yukon_varlen). Under `-T 1`, clipping dropped to 43 (5') and 50 (3') reads, and measured 5' C→T rates at positions 1–3 (19.2%, 12.2%, 8.1%) closely tracked the simulated profile (18.3%, 11.4%, 7.2%), while the undamaged control remained ≤ 0.5% (0.2–0.4% at -T 1). Across ten development libraries (Yukon series, Patagonia, Ontario, WEurope), switching from `-T 0` to `-T 1` raised pooled TAS-FN from 0.7935 to 0.7997 (improving in 9 of 10 libraries; Supplementary Fig. S3d) and halved severe false positives (3,593 to

1,724), while the calibrated safeguards of S1.5 (steps 7 and 9) controlled the accompanying rise in moderate false positives (7,442 down to 3,054; e.g., 2,986 to 347 in Patagonia) with negligible change to exact-species calls (0.14% shifted to conservative-exact). Optional post-hoc soft-clip recovery was off in all runs. The model assumes double-stranded libraries; single-stranded and UDG-treated libraries were not benchmarked (udg_treatment forces ancient mode and down-weights the damage composite term).

*Damage mode stability (Table S6).* All benchmark libraries ran in automatic mode (damage_mode = auto, ancient_damage_threshold = 0.05, probing the first 50,000 classified reads). Replicating this probe on stored .fillet outputs (a lower-bound estimate where reads lacking computable termini count as 0) confirmed that all eleven damaged libraries resolved as ancient (probe means 0.061–0.169; Ontario lowest at 0.061) and all three undamaged Yukon libraries resolved as modern (0.0010–0.0017; Table S6). Across 20 random 50,000-read subsamples per library (280 samples total; probe_stability.tsv), 100% of samples fell on the same side of the 0.05 threshold (damaged means 0.069–0.191; undamaged $\leq 0.0075$), confirming mode stability regardless of read order.

**Table S6. Antiquity decision and measured terminal damage per library.**

| Library | Damage in the simulation | Probe mean | Resolved | Random samples min / median / max | Mean damage score | 5' C-to-T (3' G-to-A) |
| --- | --- | ---: | --- | ---: | ---: | ---: |
| Patagonia | damaged | 0.112 | ancient | 0.114 / 0.115 / 0.117 | 0.118 | 0.161 (0.161) |
| Ontario | damaged | 0.061 | ancient | 0.095 / 0.097 / 0.098 | 0.098 | 0.138 (0.137) |
| WEurope | damaged | 0.083 | ancient | 0.098 / 0.099 / 0.101 | 0.102 | 0.144 (0.143) |
| NZ | damaged | 0.086 | ancient | 0.090 / 0.092 / 0.093 | 0.094 | 0.129 (0.128) |
| EAfrica | damaged | 0.081 | ancient | 0.088 / 0.090 / 0.093 | 0.092 | 0.128 (0.127) |
| Yukon_varlen | damaged | 0.112 | ancient | 0.128 / 0.130 / 0.131 | 0.133 | 0.189 (0.188) |
| Yukon_up_damage | damaged | 0.084 | ancient | 0.124 / 0.126 / 0.128 | 0.124 | 0.195 (0.194) |
| Yukon_up_bac_damage | damaged | 0.083 | ancient | 0.073 / 0.074 / 0.076 | 0.074 | 0.100 (0.099) |
| Yukon_up_bac_euk_damage | damaged | 0.083 | ancient | 0.069 / 0.071 / 0.073 | 0.071 | 0.098 (0.097) |
| Yukon_up | none | 0.0017 | modern | 0.0027 / 0.0029 / 0.0031 | 0.0026 | 0.0045 (0.0043) |
| Yukon_up_bac | none | 0.0012 | modern | 0.0038 / 0.0041 / 0.0045 | 0.0040 | 0.0052 (0.0053) |
| Yukon_up_bac_euk | none | 0.0010 | modern | 0.0031 / 0.0034 / 0.0036 | 0.0036 | 0.0047 (0.0048) |
| Marine | damaged | 0.085 | ancient | 0.095 / 0.096 / 0.098 | 0.098 | 0.134 (0.132) |
| Australia | damaged | 0.169 | ancient | 0.188 / 0.189 / 0.191 | 0.192 | 0.270 (0.269) |

Probe mean: lower-bound statistic over the first 50,000 stored assignments. Random samples: 20 samples of 50,000 assigned reads (seed 81). Measured damage: direct-read-weighted mean over non-control taxa of `mean_damage_score` and of the 5' C-to-T frequency (3' G-to-A in parentheses) in the final taxon summaries.

*Mode logging and negative-control warnings.* Fillet v1.1.0 logs the resolved damage decision (mode, method, probe_mean, threshold) in the .fillet database, 00_RUN_INFO.json, run logs, and the GUI Parameters tab, and supports per-library overrides via a damage_mode metadata column (auto, ancient, modern). Negative-control libraries (negative, neg, blank, control_negative, extraction_blank, library_blank, field_blank) remain in auto mode and record a control_warning flag (without altering calls) if they resolve as ancient.

##### *S1.5 RELIC-LCA, step by step*

Detailed parameter bands and rules for main-text Eqs. 1–17:

1. **Hit filter.** Bitscore ≥ 40, *E*-value ≤ 1e-5, identity ≥ 80%, alignment length ≥ 24 bp, read length ≥ 24 bp.

2. **Candidate set (Eqs 3-4).** In ancient samples the bitscore of hit *h* is adjusted by +8 bits per terminal damage mismatch (C-to-T among the first 5 aligned read positions, G-to-A among the last 5), $b'_h = b_h + 8 n^{dmg}_h$. Candidates are hits with $b'_h$ at least 0.80 of the maximum $b'$. Ancient status is set automatically from a bounded pre-pass over the first 50,000 reads (mean damage score above 0.05); UDG-treated libraries are forced ancient (S1.4, Table S6). No per-genus cap is active at default settings.

3. **Per-hit score (Eq. 5).** $s_h = B_h^{1.0} \cdot Q_h^{0.85} \cdot I_h^{0.65} \cdot A_h^{0.30} \cdot Lr_h^{0.20} \cdot Qabs_h \cdot P_h^{0.5} \cdot E_h^{0.30}$, where B is the uniqueness-weighted bitscore relative to the read's best hit (a barcode weight, 1 by default, also enters B), Q the query coverage, I the damage-corrected identity, A = sqrt(aligned length / 80), Lr = sqrt(read length / 70) bounded to [0.15, 1.35] (constant within a read, so it cancels in the posterior), Qabs an absolute-quality factor (identity bands at least 98 / at least 95 / at least 90 / below: 1.00 / 0.85 / 0.55 / 0.20; coverage bands at least 0.98 / at least 0.90 / below: 1.00 / 0.75 / 0.30; bitscore at least 50: 1, else 0.35), P the ecological prior (S1.8) and E the EM prior, used only on the second pass (Eq. 11). Every factor lies in [0, 1] except Lr, which is bounded to [0.15, 1.35].

4. **Cross-clade suppression, coherence, and within-genus aggregation (Eq. 6):** Relative to the top single-hit taxon (ref), hits with an LCA at family or below keep weight 1.00; order 0.60; superorder/class 0.25; superclass/phylum 0.08; above phylum 0.02 (cross-clade ties cap at their shared LCA). A coherence factor $(0.5 + 0.5\ Coh)^{0.60}$ (where Coh is the largest score fraction sharing an informative ancestor) rewards clade agreement, and isolated hits (no sibling within 90% of the read’s best score) are scaled by 0.55 on multi-hit reads. For animals only, non-top species within each genus are multiplied by 0.25 unless within 3% of their genus leader and that leader lies within 3% of the read’s top hit, preventing redundant congeneric mitogenomes from outvoting cleaner lineages.

5. **Posterior and descent (Eqs 7-9).** Node evidence mass M(v) is the sum of $s_h$ over hits whose reference lineage passes through *v*; the posterior is pi(v) = M(v) / sum_h $s_h$. Starting at the root, the walk descends to the best-supported child v1 only if pi(v1) is at least theta(rank) + beta(v1) and pi(v1) − pi(v2) is at least 0.10, where v2 is the runner-up child. Rank thresholds: species 0.78, genus 0.72, family 0.66, order 0.85, superorder 0.90, other ranks 0.65 (named ranks between species and order inherit the nearest finer configured floor; unranked nodes use a look-down to the rank on which the evidence converges). The diversity boost beta is computed per read from the phylogenetic spread of its own candidate hits: beta = 0.10 × max(0, n_classes − 1) at every step, plus 0.10 × max(0, n_orders − 1) and 0.10 × max(0, n_families − 1) when descending into a node at order rank or finer (respectively family or finer), where n_classes, n_orders and n_families count the distinct classes, orders and families among the candidate hits (`hit_diversity_alpha` 0.10 for the class, order and family tiers; genus tier 0.0). A read whose hits all fall in one class, order and family has beta = 0. The call is the last node reached.

6. **Entropy pull-up (Eq. 10).** H = −sum $p_k$ log2 $p_k$ over species-pooled score shares. If H exceeds the ceiling for the assigned rank (species 1.8, genus 2.2, family 3.0, order 3.5 bits) the call moves to the parent, repeatedly. The rule is skipped when all candidates share one genus.

7. **Outside-best-hit floor.** If the strongest raw alignment lies outside the called lineage and exceeds the best alignment inside it by at least the margin, the call is raised to the LCA of the called node and the tied outside hits; results at root or domain become unclassified. The margin is 0.0 bits for calls above genus rank and 5.0 bits for species and genus calls (calibrated for whole-read alignment, in which a read can tie with many references outside its source lineage).
8. **EM refinement (Eq. 11; one iteration).** After a first pass with flat priors, a support map is built, sigma(x) = sum of posteriors of reads assigned to x + 0.5 · sum over reads assigned below x (the ancestor contribution is bounded at genus). Reads with posterior below 0.80 or flagged as conflicted are rescored with $E_h = 1 + 0.25 \ln(1 + \text{max sigma over the hit's lineage})$. The logarithmic form prevents abundant taxa from absorbing all ambiguous reads.
9. **Reporting.** Taxon rollups require at least 5 direct reads. A composite authenticity gate (`hybrid_above_genus`; 0.50 for internal rows and 0.35 for leaf rows) removes low-evidence above-genus detections without orphaning reads. An internal row ranked above order for which at least 25% of the direct reads have a candidate LCA strictly above the row must reach 0.60 instead of 0.50; the reads of a removed row roll up to the nearest surviving ancestor. These two settings (0.60 and 0.25) were calibrated for whole-read alignment.

Items present in the code but inactive at the shipped defaults (not part of the reported method): per-genus hit cap, family and subfamily dampening, a taxon-level damage-likelihood weight, additional entropy-ceiling rules, damage recovery.

**Margin condition at the shipped thresholds.** At the shipped thresholds (every $\theta \geq 0.65$) the margin condition cannot by itself stop the walk: a best child with $\pi(v_1) \geq 0.65$ leaves the runner-up at most 0.35 (sibling supports sum to no more than the parent's), a margin of at least 0.30, so a stop is always the posterior condition, and $\mu$ acts as a safeguard when thresholds are lowered (we also checked this by simulation on 20,000 random taxonomies against the shipped walk; the unshipped family-diversity dampening was not included in that check).

**Evidence-score factors.** In Eq. 5, $B_h$ is the bitscore relative to the read's best hit multiplied by $u_h$, $Q_h$ the query coverage, $I_h$ the identity (with terminal damage mismatches counted as matches in samples treated as ancient), $A_h = \sqrt{(l_h/80)}$ a clamped alignment-length factor, $L_h$ a clamped read-length factor (constant within a read), $F_h$ a step-wise absolute-quality factor (identity, coverage and bitscore bands), $P_h$ the ecological prior (Eq. 12) and $E_h$ the sample-level support term (Eq. 11; 1 in the first pass). The score is large for hits close to the best hit that cover the read at high identity in distinctive, plausible sequence (bands: Supplementary Methods S1.5). For animals, the score of a species that is not the best-scoring species of its genus on the read is multiplied by 0.25 before summation, unless it lies within a 3% tie band of that best and that best lies within 3% of the best score on the read, so that many near-identical congeneric references cannot accumulate evidence (step 4 above).

##### *S1.6 UniqWeight (Eqs 1-2)*

For each 21-mer in the batch reference, $g(k)$ is the number of distinct taxonomic orders whose references contain it, and its uniqueness is $1/g(k)$. A 50-bp window receives the mean uniqueness of the k-mers it spans (windows with a score of at least 0.99 are not stored and read as 1). The weight $u_h$ of a hit is the mean score over the windows covered by its subject interval (missing windows = 1). A perfect match to sequence shared by many orders (for example rbcL or 16S) therefore carries about $1/g$ of the weight of a match to order-specific sequence; sharing within one order costs nothing. The index is built with the reference database, stored beside it, and used automatically when present.

##### ***S1.7 Damage assessment, authenticity and evidence tiers***

*Per-taxon damage test (Eq. 13).* Terminal C-to-T (5') and G-to-A (3') mismatches within the first 5 positions are pooled over the reads of a taxon. The interior background rate $p0$ is estimated from interior positions (10-bp window) with shrinkage towards 0.02, $p0 = (\text{count} + 0.2)/(\text{denominator} + 10)$. A one-sided exact binomial test gives $P(X \text{ at least } k \mid n, p0)$. A taxon is called confidently damaged if $p < 1 - (1 - 0.01)^{(1/D2)}$, where $D2 = (\text{sum } c_i)^2 / \text{sum } c_i^2$ is the inverse-Simpson effective number of child lineages (Sidak correction).

*Composite authenticity v2 (Eq. 14).* $C_{auth} = \text{sum}_j\, w_j t_j x_j / \text{sum}_j\, w_j t_j$ over terms $x_j$ in [0, 1]: reference breadth (0.29), 1 − Gini of occupied bins (0.20), log10(evidence reads)/4 (0.18), mean terminal damage rate / 0.10 (0.15), depth ratio (0.11), mean posterior (0.04), windows ratio (0.03). The trust $t_j$ is 1 except for damage (reduced for UDG-treated libraries and down-weighted kingdoms) and the four coverage terms (dropped when reference lengths are unknown; the weights renormalise). Blank fraction beta = neg / (cumulative weighted reads + neg) was unexercised in these blank-free simulations.

*Evidence tiers (c6 default).* Tiers T1–T6 tally eight binary lines (met, unmet, or not assessable): (1) Damage (met if significantly above interior background; unmet if clearly below library damage; not assessed if inconclusive, UDG-treated, or modern); (2) Coverage (displayed Coverage ≥ 0.40; unmet if < 0.40 or if a stacking warning fires); (3) Posterior (mean ≥ 0.90); (4) Reads (≥ 50 direct reads); (5) Blank control (active only with blanks; met if blank fraction ≤ 0.10 without blank veto); (6) Robustness (≥ 0.70); (7) Identity (≥ 0.70, species rank and below); and (8) Ecological plausibility (met if supported by regional/pollen/fossil tables; unmet if flagged implausible; otherwise not assessed). Letting $m$ = met, $u$ = unmet, and $n$ = assessable lines:

- T1 (Very high confidence): $u = 0$ and $n >= 5$.
- T2 (High confidence): $m >= 3$ with $u = 0$ or one unmet *Coverage* line having displayed Coverage ≥ 0.25 (stacking warnings are tolerated above species rank for T2 but block T2 at species rank and below, pushing warned species to T3).
- T3 (Supported): $u <= 2$ and $m >= 2$.
- T4 (Tentative): $m >= 1$.
- T5 (Weak support): $m = 0$.
- T6 (Blank-associated): Evaluated first; assigned to listed contaminants, blank fraction > 0.50, or blank-vetoed taxa.

Damage caps lower tiers: taxa clearly less damaged than their library cap at T4, inconclusive damage in a damaged library caps at T3, and undamaged/UDG-treated libraries cap at T2. Tier labels align conceptually with MetaMerge (Murchie, Emery, et al., 2026) by rank order only and never gate read classification.

##### ***S1.8 Ecological plausibility priors***

`fillet plausibility` queries GBIF observation records across three concentric age-scaled bounding boxes (1× Holocene up to 5× for > 5.3 Ma; weights 1.25 native, 0.875 nearby, 0.55 broad) alongside a bundled palaeo-occurrence database (fillet build-palaeo-db; 147,796 records from 12 PBDB/Neotoma sources). Priors apply up to genus rank ($P_h = \max(0.05, \text{weight})$, entering Eq. 5 as $P^{0.5}$; neutral 1.0 if absent), and never_implausible (on by default) exempts *Homo sapiens*, domesticates, and commensals from implausible penalties. Benchmark runs used frozen regional tables (inputs/<region>/regional_taxa_v3final10.tsv) built from GBIF and palaeo records rather than simulated community lists. Because the separate fossil-support table listed simulated taxa, its circular effect on tier lines is quantified in S5.2.

##### *S1.9 Code identity and settings*

All reported runs used frozen snapshot `fillet_final_f3641f9b3070` with Table S1 defaults. Release v1.1.0 preserves identical classification logic (verified in S1.12), while tiers and displayed Coverage values reflect release tier code applied to stored benchmark summaries. Marine and Australia were held out from all parameter and tier calibration (S2.1).

##### *S1.10 Browser*

The Qt desktop browser (`fillet gui`) opens .fillet SQLite files to display the interactive taxonomy tree, read alignments, coverage and damage profiles, authentication tiers, seven-spoke RELIC charts, virtual unclassified branch, and read-fate funnel. Evidence heatmaps can be generated via `fillet plot --type evidence-heatmap` `(--tier-filter, --cells direct|cumulative, --top-n)` or the GUI (Analysis > Quick chart > Evidence heatmap); main-text Fig. 12 was produced via make_heatmap.py with manuscript-specific styling.

##### *S1.11 RELIC C and A scores, spokes and how Coverage is computed*

Display-only metrics (never gating classification), with unmeasurable spokes marked N/A (Supplementary Fig. S18):

- **Damage:** Piecewise-linear map of excess terminal rate (95% Wilson lower bound minus interior background: 0 -> 0, 0.02 -> 0.4, 0.05 -> 0.8, >= 0.15 -> 1.0; requires ≥ 20 terminal observations).
- **Identity (species and below):** clamp((damage_corrected_identity - 95) / 4.5, 0, 1) * coverage_factor.
- **Reads:** clamp(log10(n / 2) / log10(2500), 0, 1) over cumulative weighted reads n (1.0 at ≥ 5,000 reads; 0.91 at 2,500).
- **Posterior:** clamp((mean_posterior - 0.80) / 0.20, 0, 1).
- **Robustness:** Mean of $(1 - H / H_{max})$ and mean hit uniqueness $u_h$.
- **Blank control:** $\text{clamp}(-\log10(r_{eff}) / 2, 0, 1)$, where $r_{lo} = r \exp(-1.2816 \, \text{sqrt}(1/(b + 0.5) + 1/(s + 0.5)))$, $e = b / (b + 8)$, and $\log10 \, r_{eff} = e \, \log10 \, r_{lo} + (1 - e)(-1)$ shrinks sparse blank ratios toward 0.1.

**C** is the weighted geometric mean of *Coverage* (1.0), *Reads* (1.0), *Posterior* (0.5), and *Robustness* (0.5) (each floored at 0.05; computed as partial C if Coverage is N/A), multiplied at species rank and below by $\max(0.05, \min(1, \text{Identity} / 0.6))^{(1/7)}$ (unity when Identity ≥ 0.6, i.e., ~97.7% damage-corrected identity; floor 0.65). **A** is the geometric mean of *Damage* and *Blank control* (weights 1.0, floor 0.05; single-spoke if one is N/A; - if both are N/A), capped at 0.19 by the blank veto $\text{cap} = 0.19 + 0.81 \, (1 - w_b w_r)$ where w_b = clamp((b - 5)/15) and w_r = clamp(ln r_lo / ln 2) (reaching full strength at b >= 20 blank reads and r_lo >= 2). Color zones: red < 0.2, orange < 0.4, yellow < 0.6, yellow-green < 0.8, green >= 0.8.

**Table S7. Coverage computation.** Computed from direct evidence-read alignment intervals per reference accession

| Quantity | Definition |
| --- | --- |
| breadth (per reference) | read alignment intervals on the accession are merged; breadth = merged covered bases / reference length (base-level, not binned) |
| best-reference breadth | the maximum breadth over the taxon's accessions |
| 50-bp bins | each read is assigned to the 50-bp bin that contains its start position on the accession |
| windows | the number of distinct (accession, bin) pairs occupied |
| mean windows per reference | windows / number of references with reads |
| windows ratio | occupied bins observed / occupied bins expected if the same number of reads were placed uniformly at random; only references of known length enter; clamped to [0, 10] |
| stack concentration | peak overlap depth / number of evidence reads |
| stack excess score (SES) | (maximum 50-bp bin depth × total reference length) / (evidence reads × 50) |
| Gini coefficients | Gini of the 50-bp bin depths, zero-padded over all bins of the reference (`gini`), and over occupied bins only (`gini_occupied`) |

Raw Coverage (expectation-aware form, used whenever the windows ratio is available): let v_babs = clamp(log10(breadth / 0.01) / log10(50), 0, 1), v_spread = clamp((min(windows ratio, 1) − 0.5) / 0.5, 0, 1) and v_wloci = min(log1p(mean windows per reference) / log1p(100), 1). Then

Coverage_fine = (0.50 v_babs + 0.30 v_spread + 0.20 v_wloci) × (1 − stack concentration).

A coarse form uses about 200 bins of the primary reference: v_coarse = clamp((min(observed/expected occupied coarse bins, 1) − 0.25) / 0.70, 0, 1); v_gap = 1 − clamp((largest gap − H_n) / 0.40, 0, 1), where the largest gap is a fraction of the reference and H_n = (sum_{i=1..min(n, 2000)} 1/i) / n is the expected largest gap for n reads placed uniformly; v_core = (0.60 v_coarse + 0.25 v_gap + 0.15 v_babs) × (1 − stack concentration). The two are blended with confidence conf = min(1, expected_coarse × 200 / 10), expected_coarse being the expected occupied fraction of coarse bins:

Coverage_raw = conf × v_core + (1 − conf) × Coverage_fine.

Rows from older files that lack the windows ratio use a legacy form, the mean of breadth, log window count, 1 − Gini and 1 − stack concentration.

Displayed Coverage = Coverage_raw × (1 − 0.20 s) × f_stack. The evenness term uses s = clamp((gini_occupied − 0.45) / 0.40, 0, 1) and applies to every taxon. The stacking factor f_stack applies only when a stacking warning is raised: f_stack = 0.70 − 0.40 × severity, with severity = clamp(log10(SES / 2000) / log10(50), 0, 1), and severity = 1 when there are fewer than 3 windows per reference; otherwise f_stack = 1. The warning is raised for a taxon with at least 3 cumulative reads when the stack concentration is at least 0.80 (`stacked_locus_warning`), or when SES exceeds 2000 or the mean number of windows per reference is below 3 (`high_ses_warning`). The displayed value is the one used by the Coverage line of the evidence tier (S1.7) and by C; classification never reads it. An optional rank-aware SES threshold for ranks above species exists as a configuration key and is off.

Coverage class (A to D) is a display grade of the primary reference's exact base-level coverage, using all of the taxon's direct reads: A, at least 80% of the reference at 3x or more; B, at least 80% at 1x or more, or at least 50% at 3x or more (not A); C, at least 50% at 1x or more (not A or B); D, less than 50% at 1x or more (not an assembly candidate). It is shown in the coverage panel header and in the Assembly tab and the assembly-candidates table; it is not an evidence tier and never gates classification.

##### *S1.12 Release-identity check*

*Code audit.* Comparing frozen snapshot `fillet_final_f3641f9b3070` against release v1.1.0 (commit 2546844) confirmed that 107 core source modules—including taxonomy.py, io.py, align.py, report.py, damage_recovery.py, krakenutils.py, builddb.py, dbfetch.py, config.py, nt_adna.train, and the 65 MB palaeo-occurrence database—are byte-identical. Differences in relic_lca.py (SHA-256 59c747b4a8ad526551bde7a97870d28cc9b8867268b836653a79373940660a90 in v1.1.0) add only damage-mode logging and the display-only tier_guard_reason field without altering threshold logic. Changes in evidence_tier.py and authenticity_spokes.py affect only displayed Coverage, C/A scores, and the optional c6_t1_guard (S5.2), while metagenome.py (damage_mode metadata column, absent from all eight benchmark batch sheets) and plausibility.py (optional GUI map polygon) were unexercised in benchmark runs. All remaining changes across the release affect documentation, tests, GUI components, or database caching (--prewarm-last-db).

*Empirical check (Yukon_up).* Re-running classification on Yukon_up (86,016 deduplicated reads) with release code produced byte-identical read_assignments.tsv (SHA-256 c96ecf22...; all 86,016 reads across 53 columns), final_classifications.tsv, FINAL_read_classifications.tsv, read2tax.tsv, lineage_counts.tsv, and filter_removals.tsv. In taxon_summary.tsv (12 taxa, 121 columns), 10 taxa were identical in every column and two differed only in display-only C scores (taxid 1141645: 0.777 -> 0.754; *Urocitellus parryii*: 0.772 -> 0.763). With c6_t1_guard off, release tier code reproduces 0 differences across all 1,893 summary rows of the 14 benchmark libraries; with c6_t1_guard on, only the 4 capped rows change tier (S5.2).

##### *S1.13 Within-clade deconvolution (display only)*

Fillet includes a within-clade deconvolution step. It runs by default at the end of fillet classify and fillet metagenome and is skipped with --no-deconvolve. It asks whether the reads called to several close species of one genus or family are better explained by one source than by all of them. Every genus, and every family that is an ancestor of a species or subspecies row, is a candidate clade. A clade is tested when at least two of its species each have 10 or more hard reads and the clade as a whole has 20 or more reads.

In a tested clade the step fits a mixture model by expectation maximisation. Each read contributes the bitscores of its hits to the candidate species, turned into likelihoods by a softmax with a temperature of 50 bitscore units. The prior on the species proportions is a Dirichlet distribution whose concentration is raised by ecological, palaeo-occurrence and fossil support and by a damage signal, and lowered by a high blank fraction, by narrow breadth of reference coverage and by a user-flagged contaminant. For each species the output is the proportion (posterior mean), a 95% credible interval, a Bayes factor (the proportion times the number of species tested) and the supporting reads, which are the reads whose highest-responsibility species is that one.

The result is written to <prefix>.deconvolution.tsv and to a viewer table, shown in the node tooltip of the browser and in the Deconvolve ambiguous clades dialog. An optional enrichment of each clade with its own small reference database is off by default. The step is display only: it changes no read assignment, tier or score reported in this paper. Calls at genus rank or higher never receive an estimate of their own, only their species do. The step has not been validated; S5.3 gives a first check against the false-positive taxa.

### S2. Benchmark data and scoring

#### *S2.1 Simulated regions and libraries*

Synthetic ground-truth metagenomes—in which each read pair derives from one known source taxon—were generated with `gargammel` (`fragSim`, `deamSim`, `adptSim`) and `ART` (2 × 75 bp Illumina HiSeq 2500 profile). The seven regional panels share a 30-genome prokaryotic background (Ontario adds seven soil microbes) plus region-specific communities, while the seven Yukon libraries (designed by L. Natola) step from a single taxon to a full community. Fragment lengths in the seven regional libraries and Yukon_varlen follow a log-normal distribution (fragSim -m 20 -M 150 --loc 3.807 --scale 0.35; FASTQ header mean 47.4–47.5 bp, median 45 bp, mode 38 bp, 13.6–13.7% ≤ 30 bp), whereas the remaining six Yukon libraries use fixed 51-bp fragments. Post-mortem deamination follows the double-stranded Briggs–Johnson model (deamSim -damage 0.03,<overhang>,0.01,<delta_s>: 5' C→T, 3' G→A, nick frequency 0.03, double-strand rate 0.01), using overhang 0.4 and delta_s = 0.3 for the damaged fixed-length Yukon libraries and overhang 0.25 with age-scaled delta_s = clamp(0.30 + 0.010 * (age_kya - 5), 0.30, 0.65) for the regional libraries and Yukon_varlen (Table S8).

**Table S8.** Benchmark libraries: design, size, methods run and role. "This study" methods are Fillet and the Eager+BLASTn and Eager+megablast pathways run here (S3.1); "2026a" are the archived tests of Murchie, Cocker, et al., 2026 (S3.2); "older snapshot" marks a BLASTn run on nt 2024-04-09.

| Library | Context (age) | N (read pairs) | Damage (delta_s) / fragments | Fillet | Other methods | Role |
| --- | --- | ---: | --- | --- | --- | --- |
| Patagonia | Late Pleistocene cave sediment, focal host Mylodon darwinii (13 kya) | 1,101,346 | 0.38 / log-normal | yes | BLASTn, megablast | tuning; calibration set |
| Ontario | mid-Holocene lake and forest soil (insects, fungi, lichen, algae), no dominant host (7 kya) | 1,026,846 | 0.32 / log-normal | yes | none | tuning; calibration set |
| WEurope | early-Holocene north-western Europe, focal host Megaloceros giganteus (9 kya) | 1,118,146 | 0.34 / log-normal | yes | none | tuning; calibration set |
| Yukon_up | single source (Urocitellus parryii); about 92% of read pairs are exact duplicates (20 kya) | 1,150,000 | none / 51 bp | yes | BLASTn, megablast, 2026a | development; calibration set |
| Yukon_up_damage | as Yukon_up, with damage | 1,150,000 | 0.3 (overhang 0.4) / 51 bp | yes | BLASTn (older snapshot), 2026a | development; calibration set |
| Yukon_up_bac | Yukon_up plus 30 bacteria | 1,150,000 | none / 51 bp | yes | BLASTn, megablast, 2026a | development; calibration set |
| Yukon_up_bac_damage | as Yukon_up_bac, with damage | 1,150,000 | 0.3 (overhang 0.4) / 51 bp | yes | BLASTn, megablast, 2026a | development; calibration set |
| Yukon_up_bac_euk | plus 21 eukaryotes (52 source taxa) | 1,150,000 | none / 51 bp | yes | BLASTn, 2026a | development; calibration set |

| Library | Context (age) | N (read pairs) | Damage (delta_s) / fragments | Fillet | Other methods | Role |
|---|---|---|---|---|---|---|
| Yukon_up_bac_euk_damage | as Yukon_up_bac_euk, with damage | 1,150,000 | 0.3 (overhang 0.4) / 51 bp | yes | BLASTn (older snapshot), 2026a | development; not in the calibration set |
| Yukon_varlen | the Yukon_up_bac_euk_damage community rebuilt with variable fragment length and age-scaled damage (20 kya) | 1,150,000 | 0.45 / log-normal | yes | megablast | tuning; calibration set |
| NZ | moa and ratite panel, focal host Anomalopteryx didiformis (0.6 kya) | 1,061,146 | 0.30 / log-normal | yes | none | out-of-sample* (not used to set any classifier default or tier threshold) |
| EAfrica | East African savanna, focal host Loxodonta africana (4 kya) | 1,058,746 | 0.30 / log-normal | yes | none | out-of-sample* (not used to set any classifier default or tier threshold) |
| Marine | Arctic/North Atlantic shelf-sediment panel, signature taxon Pusa hispida (about 6 kya) | 898,346 | 0.31 / log-normal | yes | none | out-of-sample (also not used for the final tier recalibration; scored after the classifier and the tier rules were frozen) |
| Australia | Late Pleistocene Australian megafauna-window panel, focal host Vombatus ursinus (45 kya) | 1,083,346 | 0.65 / log-normal | yes | none | out-of-sample (also not used for the final tier recalibration; scored after the classifier and the tier rules were frozen) |
| SEA390 | blinded 390-species community (30 animals, 30 plants, 30 fungi, 260 bacteria, 25 archaea, 15 DNA viruses); 50,000,000 single reads | 50,000,000 | not applicable | run planned for journal submission v2 | none | blinded; every species exists in nt (74 of 390 at the chosen accession, 316 of 390 via another accession of the same species), so a blinded community test, not a novel-lineage test |

*Calibration vs. held-out roles.* Classifier defaults were tuned on Patagonia, Ontario, WEurope, and Yukon_varlen, with the remaining six Yukon libraries serving as the recurring development test set (Yukon_up_bac_euk_damage was excluded from the nine-library calibration set; Table S8). NZ and EAfrica were scored only after classifier defaults were frozen, though they informed subsequent recalibration of stacking-related tier rules (S1.7, S1.11). Marine and Australia were scored only after both classifier parameters and recalibrated tier rules were completely frozen.

*Community structure types (Supplementary Figure S19).* Libraries are classified into three community archetypes based on the fraction of eukaryotic reads held by the single most abundant eukaryote (Table S9): discrete tissue ($\geq 95\%$), mixed materials ($50\%$ to $< 95\%$), and environmental ($< 50\%$). These labels describe community abundance structure rather than physical sediment or tissue chemistry.

**Table S9.** Community structure type of each simulated library. Top eukaryote and its share of the eukaryote reads, number of eukaryote taxa, bacteria as a percentage of all reads, and the type by the rule: discrete tissue, top eukaryote at least 95% of eukaryote reads; mixed materials, 50% to under 95%; environmental, below 50%.

| Library | Top eukaryote | Share of eukaryote reads (%) | Eukaryote taxa | Bacteria (% of reads) | Type |
| --- | --- | ---: | ---: | ---: | --- |
| Yukon_up | *Urocitellus parryii* | 100.00 | 1 | 0.00 | discrete tissue |
| Yukon_up_damage | *Urocitellus parryii* | 100.00 | 1 | 0.00 | discrete tissue |
| Yukon_up_bac | *Urocitellus parryii* | 100.00 | 1 | 80.00 | discrete tissue |
| Yukon_up_bac_damage | *Urocitellus parryii* | 100.00 | 1 | 80.00 | discrete tissue |
| Yukon_up_bac_euk | *Urocitellus parryii* | 55.60 | 22 | 64.03 | mixed materials |
| Yukon_up_bac_euk_damage | *Urocitellus parryii* | 55.52 | 22 | 63.98 | mixed materials |
| Yukon_varlen | *Urocitellus parryii* | 55.52 | 22 | 63.98 | mixed materials |
| Patagonia | *Mylodon darwinii* | 62.91 | 15 | 66.80 | mixed materials |
| Ontario | *Amanita muscaria* | 25.00 | 21 | 75.92 | environmental |
| WEurope | *Megaloceros giganteus* | 60.15 | 19 | 65.80 | mixed materials |
| NZ | *Anomalopteryx didiformis* | 70.68 | 10 | 69.34 | mixed materials |
| EAfrica | *Loxodonta africana* | 71.21 | 14 | 69.49 | mixed materials |
| Marine | *Pusa hispida* | 36.90 | 14 | 81.90 | environmental |
| Australia | *Vombatus ursinus* | 66.17 | 13 | 67.91 | mixed materials |

##### *S2.2 Population rule*

Every method is evaluated over the exact same original input population of N read pairs. Reads removed by deduplication, scope filtering, or preprocessing remain accounted for within N under dedicated categories (S2.3) so all category counts sum strictly to N (sum_check_vs_N_input = OK across all rows of input_population_table_all.tsv). Per-taxon counts are derived from stage logs (accession to manifest taxid), counting /1 fragment records only to prevent double-counting unmerged mate-2 records, with a monotone cap (N >= trimmed >= deduplicated >= classifier-reached; zero clamping occurred for Fillet).

##### *S2.3 Per-read outcome categories*

For true taxon s and called taxon c with lineages L(x) from root to x (inclusive) and NCBI rank rank(.), calls are categorized in the following decision order:

1. (c, s) in curated taxonomic-equivalence pairs (*Equus caballus*/*ferus*/*lambei*, *Cylindrospermopsis*/*Raphidiopsis*, and *Urocitellus parryii*/*richardsonii*): near_TP.

2. c = s or s on L(c) (at or below truth): TP_exact.

3. c on L(s) (ancestor call): TP_conservative if rank(c) is species (infraspecific truth); near_TP if rank(c) is genus, subgenus, species group, or subgroup; otherwise pTP.

4. Sister branch with q = rank(LCA(c, s)): near_TP if q is species or genus; FP_moderate if q is family, order, class (including sub-/super-ranks, tribe, cohort), or unranked with per-read TAS $\geq$ 0.20; otherwise FP_severe (phylum or higher, no shared rank, or unranked with TAS < 0.20).

5. No assignment: unclassified.

6. Pre-classification removals: TN (duplicate or out-of-scope) and DROPPED_PREMAP (Table S10).

Reported "FP" percentages sum FP_moderate + FP_severe. In read-fate figures (main-text Figs. 3–4), the red false-positive outline encompasses FP_moderate, FP_severe, and non-ancestor near_TP calls (wrong species within the correct genus, including curated pairs). "Exact+near" (TP_exact + TP_conservative + near_TP) measures rank-level accuracy at genus or better.

*Taxonomy and the scorer.* Because NCBI retains names that literature has merged or left unresolved, curated equivalences prevent nomenclature artefacts from inflating wrong-branch counts. Key cases include *Emiliania huxleyi* / *Gephyrocapsa huxleyi* (Bendif et al., 2019, 2023), *Raphidiopsis curvispora* / *Cylindrospermopsis raciborskii* (Aguilera et al., 2018), *Equus lambei* / *E. ferus* / *E. caballus* (Heintzman et al., 2017), paraphyletic *Urocitellus parryii* / *U. richardsonii* (Murchie, Cocker, et al., 2026), *Empetrum rubrum* / *E. nigrum* (Popp et al., 2011), *Apteryx australis* / *A. rowi*, and *Megaloceros giganteus* vs. *Cervus*/*Dama* (Kuehn et al., 2005; Immel et al., 2015). Roughly 23% of eukaryotic wrong-species reads reflect unsettled taxonomy, though among the seven independent taxon-level false positives in the main text only Gephyrocapsa is a taxonomic synonymization and Camelidae sp. PDM-2021 an NCBI placeholder.

**Table S10.** Outcome categories of a read.

| Category | Definition | Examples |
| --- | --- | --- |
| TP_exact | call equals the true taxon, or lies below it (for example a strain under the true species) | |
| TP_conservative | call is the species when the truth is infraspecific | |
| near_TP | right genus or lower grouping but not the true species: an ancestor call at genus, subgenus or species group, a wrong species in the right genus, or a curated equivalence pair | |
| pTP (partial true positive) | correct but cautious ancestor call at family rank or above | |
| FP_moderate | wrong-branch call whose LCA with the truth is at family level or an intermediate rank, or an unranked clade with per-read TAS at least 0.20 | |
| FP_severe | wrong-branch call whose LCA with the truth is phylum or higher, has no shared rank, or is an unranked clade with TAS below 0.20 (including cross-domain calls) | |
| unclassified | the read reached the aligner or classifier and received no call (no hit, rejected by filters, or above domain) | Fillet: a retained representative with no LAST hit, plus the classifier's own unclassified; BLAST: no MEGAN assignment |
| TN (duplicate) | read removed by the method's own duplicate removal; the surviving representative carries the call; counted correct | Fillet exact-sequence deduplication; Picard deduplication; exact-string deduplication before BLAST |
| TN (out of scope) | read outside the method's reference scope by design; counted correct | bacterial reads for organelle-only pathways (Eager+BLASTn via mapping to a regional organelle panel; Eager+Kraken2 and MALT with organelle databases) |
| DROPPED_PREMAP | read lost before the aligner or classifier, shown with the no-call group | trimming, length, merge or quality loss; adapter-remnant filter; host-genome mapping removal; low-complexity filters; reads not mapped to the BLAST-pathway organelle reference (non-bacterial) |

***Attribution rules.*** For Fillet, preprocessing losses (N - trimmed) and adapter-remnant removals are DROPPED_PREMAP, while exact-sequence duplicates are TN (duplicate). For nf-core/eager + BLASTn, unmapped bacterial reads are TN (out of scope) and unmapped non-bacterial reads are DROPPED_PREMAP; Picard positional deduplication removed 153,935 reads in Patagonia (167,916 in Yukon_up_bac) vs. 7,973 (198,801) exact duplicates in Fillet, placing non-exact positional duplicates in the visual TN segment without altering TAS-FN (as they remain in U). megablast searched all reads with zero out-of-scope TN.

##### *S2.4 Per-read TAS and its components*

For true lineage $S = L(s)$, called lineage $C = L(c)$, and shared nodes $m = |C \cap S|$, lineage recall is $R = m / |S|$, divergence is $D = (|C| - m) / |C|$, and per-read accuracy is $T = R - D \in [-1, +1]$ (unclassified or unmapped taxids score $R = D = T = 0$). Exact and descendant calls score $D = 0$, $T = 1$ (descendant-aware scoring); ancestor calls score $D = 0$, $T = |C| / |S|$; and sister calls score negatively when off-branch depth exceeds shared depth. All comparators were graded with this identical descendant-aware scorer (S5.1).

##### *S2.5 True-negative handling and metric complementarity*

Because `FP_moderate` reads still earn positive `T` (~0.4–0.85), `TAS` over classified reads does not penalize false positives or unclassified reads; `TAS` and `TAS-FN` are therefore always paired with `FP` percentages, precision, and `Exact+near`. Because duplicates and out-of-scope reads are `TN` by rule, `FP` percentages are proportions rather than classical false-positive rates, and non-bacterial subsets are reported separately alongside whole-library totals so organelle-only tools are fairly evaluated.

##### *S2.6 Summary metrics*

With N_t input read pairs and d_t Fillet-removed duplicates for true taxon t, unique input is U_t = N_t - d_t and U = sum_t U_t (Table S11). Pooled metrics sum numerators and denominators rather than averaging ratios.

**Table S11.** Summary metrics.

| Metric | Definition |
| --- | --- |
| TAS (over classified) | sum_classified T / n_classified; also R_cls and D_cls, with TAS = R_cls − D_cls |
| TAS-FN, all-input form | sum_classified T / N; unclassified, TN and DROPPED_PREMAP contribute 0 |
| TAS-FN (duplicates excluded; headline) | sum_t k_t tau_t / U, tau_t = sum of T over classified reads of taxon t; k_t = U_t / (N_t − d_t^method) for every method, d_t^method being the copies of taxon t removed by the method's own duplicate removal (0 for Eager+Kraken2, aMeta KrakenUniq, aMeta MALT and Holi, which classify every copy). k_t = 1 for Fillet by construction and close to 1 for the BLAST and MALT pathways, but not identically 1 (Patagonia BLASTn: the headline 0.138 is 1.7 times sum T / U = 0.080 because Picard removed 153,935 reads that are mostly not sequence duplicates). The rescaling assumes a removed copy would have received its representative's call: an estimate. The BLASTn run on the older snapshot submitted unique reads, so k_t = 1 and the denominator is U_t |

| Metric | Definition |
| --- | --- |
| Fraction of classified reads with zero divergence | 100 × (classified reads with D = 0) / n_classified; the divergence-class histogram uses bins 0, (0, 0.1], (0.1, 0.25], (0.25, 0.5], above 0.5 |
| FP % of classified (false-discovery proportion) | 100 n_FP / n_classified |
| FP % of unique input | 100 sum_t k_t FP_t / U |
| FP % of all input | 100 n_FP / N |
| Precision (unique) | 1 − sum k FP / sum k n_classified |
| Exact+near % of unique | 100 (TP_exact + TP_conservative + near_TP) / U |
| Classified % of unique | 100 n_classified / U |
| Recall / divergence | mean R and mean D over classified reads (and over U and over N in the extended tables) |

Table S12 reports mean wrong taxa per library across minimum read-support floors (N = 1, 3, 5, 10; main-text Fig. 6d) under both majority-wrong (FP > TP) and any-wrong-read (FP >= 1) rules at any rank and at genus or below.

**Table S12.** Wrong taxa per library by minimum read support (Fig. 6d). Mean number of wrong taxa per library among the taxa a method called with at least N reads, N = 1, 3, 5 or 10. A taxon is a called taxon at any rank; its support is the total number of reads a method called to it (reads in any scored category except unclassified and dropped). In the plotted rule ("majority wrong") a taxon is wrong when more of its reads are wrong (false-positive moderate or severe) than correct (exact, conservative, near or partial true positive). The extra columns give the same rule at genus rank or below, and the stricter rule in which a taxon is wrong if at least one of its reads is wrong ("any wrong read"), at any rank and at genus rank or below. The comparator methods have no read floor, so their rows show how their raw output looks to a user who filters it by hand; Fillet's shipped output floor is 5 reads per taxon (the N = 5 rows). Library sets, as in Fig. 6d: Fillet over the six Yukon libraries and, separately, over all 14 libraries; Eager + Kraken2, MALT, aMeta KrakenUniq, aMeta MALT and BLASTn + MEGAN on the older nt (2024-04-09) over the six Yukon libraries; megablast + MEGAN over Yukon_up, Yukon_up_bac and Yukon_up_bac_damage; BLASTn + MEGAN on nt 2026-06-11 over Yukon_up, Yukon_up_bac, Yukon_up_bac_damage and Yukon_up_bac_euk (its Patagonia result is in the deposited file and is left out here to match Fig. 6d). Holi is omitted because only per-taxon counts exist. The values for every method, library and floor are in the deposited file `SOM_table_wrong_taxa_by_minreads.tsv in the folder tables/benchmark_core/` (Table S26).

| Method | Libraries | Minimum reads N | Majority wrong, any rank (plotted in Fig. 6d) | Majority wrong, genus or below | Any wrong read, any rank | Any wrong read, genus or below |
| --- | --- | ---: | ---: | ---: | ---: | ---: |
| Fillet | 6 Yukon | 1 | 0.000 | 0.000 | 16.667 | 7.167 |
| Fillet | 6 Yukon | 3 | 0.000 | 0.000 | 16.667 | 7.167 |
| Fillet | 6 Yukon | 5 | 0.000 | 0.000 | 16.500 | 7.167 |
| Fillet | 6 Yukon | 10 | 0.000 | 0.000 | 16.333 | 7.167 |
| Fillet (14 libraries) | all 14 | 1 | 0.786 | 0.571 | 37.500 | 13.357 |
| Fillet (14 libraries) | all 14 | 3 | 0.714 | 0.571 | 37.429 | 13.357 |
| Fillet (14 libraries) | all 14 | 5 | 0.714 | 0.571 | 37.286 | 13.357 |
| Fillet (14 libraries) | all 14 | 10 | 0.714 | 0.571 | 37.071 | 13.357 |
| Eager + Kraken2 | 6 Yukon | 1 | 680.167 | 564.500 | 703.167 | 568.333 |
| Eager + Kraken2 | 6 Yukon | 3 | 322.000 | 257.333 | 344.833 | 261.000 |
| Eager + Kraken2 | 6 Yukon | 5 | 228.500 | 179.000 | 250.833 | 182.667 |
| Eager + Kraken2 | 6 Yukon | 10 | 134.500 | 104.500 | 155.667 | 107.667 |
| MALT | 6 Yukon | 1 | 20.000 | 4.833 | 29.833 | 4.833 |
| MALT | 6 Yukon | 3 | 16.833 | 4.667 | 26.667 | 4.667 |
| MALT | 6 Yukon | 5 | 15.333 | 4.667 | 25.167 | 4.667 |
| MALT | 6 Yukon | 10 | 8.167 | 2.333 | 17.833 | 2.333 |

| Method | Libraries | Minimum reads N | Majority wrong, any rank (plotted in Fig. 6d) | Majority wrong, genus or below | Any wrong read, any rank | Any wrong read, genus or below |
|---|---|---:|---:|---:|---:|---:|
| aMeta KrakenUniq | 6 Yukon | 1 | 2360.167 | 2089.667 | 2451.667 | 2148.333 |
| aMeta KrakenUniq | 6 Yukon | 3 | 685.833 | 575.167 | 771.000 | 627.833 |
| aMeta KrakenUniq | 6 Yukon | 5 | 429.500 | 351.833 | 508.667 | 398.833 |
| aMeta KrakenUniq | 6 Yukon | 10 | 252.333 | 202.500 | 321.333 | 240.000 |
| aMeta MALT | 6 Yukon | 1 | 6.333 | 5.667 | 24.667 | 19.500 |
| aMeta MALT | 6 Yukon | 3 | 6.167 | 5.500 | 24.500 | 19.333 |
| aMeta MALT | 6 Yukon | 5 | 6.167 | 5.500 | 24.500 | 19.333 |
| aMeta MALT | 6 Yukon | 10 | 6.167 | 5.500 | 24.500 | 19.333 |
| Megablast + MEGAN | 3 Yukon | 1 | 23.667 | 13.000 | 44.333 | 18.667 |
| Megablast + MEGAN | 3 Yukon | 3 | 19.333 | 12.667 | 40.000 | 18.333 |
| Megablast + MEGAN | 3 Yukon | 5 | 18.333 | 12.333 | 39.000 | 18.000 |
| Megablast + MEGAN | 3 Yukon | 10 | 17.333 | 12.333 | 38.000 | 18.000 |
| BLASTn + MEGAN (nt 2026-06-11) | 4 Yukon | 1 | 0.500 | 0.250 | 1.750 | 0.250 |
| BLASTn + MEGAN (nt 2026-06-11) | 4 Yukon | 3 | 0.250 | 0.250 | 1.500 | 0.250 |
| BLASTn + MEGAN (nt 2026-06-11) | 4 Yukon | 5 | 0.000 | 0.000 | 1.250 | 0.000 |
| BLASTn + MEGAN (nt 2026-06-11) | 4 Yukon | 10 | 0.000 | 0.000 | 1.250 | 0.000 |
| BLASTn + MEGAN (older nt 2024-04-09) | 6 Yukon | 1 | 1.500 | 0.333 | 5.000 | 0.333 |
| BLASTn + MEGAN (older nt 2024-04-09) | 6 Yukon | 3 | 1.333 | 0.333 | 4.833 | 0.333 |
| BLASTn + MEGAN (older nt 2024-04-09) | 6 Yukon | 5 | 1.333 | 0.333 | 4.833 | 0.333 |
| BLASTn + MEGAN (older nt 2024-04-09) | 6 Yukon | 10 | 0.500 | 0.000 | 4.000 | 0.000 |

##### S2.7 Missing-taxa checks and read accounting

*Missing-taxa check.* For every manifest species of every region a per-taxon table lists input pairs N, records after trimming, after deduplication and scored non-TN rows (<region>_per_taxon_counts.tsv, repository). Species whose ground-truth names are synonyms in the taxonomy dump could not be resolved to a taxid from the manifest name alone and would have been omitted from scoring without a warning, so explicit taxids were supplied for them: *Janthinobacterium svalbardensis* (368607) and *Cylindrospermopsis curvispora* (747548) in every regional library, and *Youhaiella tibetensis* (1447062) in all regional libraries except Patagonia; these affect 2.0% (22,000 input pairs, Patagonia), 2.9% (29,330, Ontario) and 2.6% (29,330, WEurope) of N. In the NZ, EAfrica, Marine and Australia runs these three bacteria had no alignment rows under their truth taxid and were graded by explicit taxid. The Yukon manifests carry a taxid column and were unaffected.

Species with low scored yield that are not naming artefacts include *Fibrobacter succinogenes* (74-91 scored rows of about 7,040 de-duplicated reads in Patagonia, Ontario and WEurope), an uncultured *Brevundimonas* (2,599-2,765 of about 7,030) and *Berberis microphylla* in Patagonia (no LAST hit; its source, a 723-bp *ycf6-psbM* spacer, MH495725.1, was not retained by the reference build because the barcode keyword list lacks *ycf6-psbM*; S5.3). The accession-level check of every simulation source against each region's reference database is part of Table S13 and is discussed in S5.3.

##### ***S2.8 Simulated taxa in all 14 libraries (Table S13)***

Table S13 details all 543 library–taxon entries (164 distinct species) across the 14 libraries (SEA390 excluded; S7), collapsing the shared 30-taxon bacterial background into one summary row per library (detailed individually in Table S14).

##### ***Table S13.1: Yukon_up***

| Taxon | TaxID | Group (family) | Role | Source (accession; type; bp) | Read pairs (%) | Source in ref DB | Exact/near | Ancestor | Wrong |
|---|---:|---|---|---|---:|---|---:|---:|---:|
| Urocitellus parryii (Arctic ground squirrel) | 9999 | Metazoa (Sciuridae) | community member (focal host) | NC_059785.1; mitochondrial genome; 16,460 | 1,150,000 (100.00%) | yes | 47,928 | 37,972 | 0 |

Design: 1,150,000 read pairs; age 20 kya; damage: none (no deamSim step in the scenario log); length: fixed 51-bp fragments (fragSim -l 51; every fragment in the FASTQ headers is 51 bp); reads 2 x 75 bp (ART HiSeq 2500 profile) with adapter read-through.

Purpose: simplest member of the Yukon series, a single-source undamaged library, used to check clean recovery of one taxon and duplicate handling. Context: design description: Central Yukon ground-squirrel burrow/midden coprolite; Late Pleistocene Beringian steppe-tundra (20,000 years BP; metadata site label 'Urocitellus coprolites', lat 64.06, lon -139.43), simulated by L. Natola (PECH project, scenario 'up' of the SC-10c gargammel series). Community: a single source taxon, Urocitellus parryii (Arctic ground squirrel; mitochondrial genome NC_059785.1, 16,460 bp), all 1,150,000 read pairs; because every fragment derives from one 16.5 kb genome, 91.8% of read pairs were removed as duplicates. Role: development (recurring Yukon development test set; included in the nine calibration libraries). Quirk: the Yukon truth manifest is shared by all seven Yukon libraries (1,947 accessions); only NC_059785.1 has reads here. Scoring (final run): 85,900 reads classified, 3 unclassified, 1,055,182 duplicates set aside (91.8% of read pairs; true negatives), 8,915 removed before mapping; all 1,150,000 read pairs are accounted for in the per-taxon table.

##### ***Table S13.2: Yukon_up_damage***

| Taxon | TaxID | Group (family) | Role | Source (accession; type; bp) | Read pairs (%) | Source in ref DB | Exact/near | Ancestor | Wrong |
|---|---|---|---|---|---|---|---|---|---|
| Urocitellus parryii (Arctic ground squirrel) | 9999 | Metazoa (Sciuridae) | community member (focal host) | NC_059785.1; mitochondrial genome; 16,460 | 1,150,000 (100.00%) | yes | 119,932 | 108,231 | 0 |

Design: 1,150,000 read pairs; age 20 kya; damage: deamSim -damage 0.03,0.4,0.01,0.3 (Briggs-Johnson: nick frequency 0.03, overhang parameter 0.4, double-strand deamination 0.01, single-strand deamination 0.3); applied to all fractions; length: fixed 51-bp fragments (fragSim -l 51; every fragment in the FASTQ headers is 51 bp); reads 2 x 75 bp (ART HiSeq 2500 profile) with adapter read-through.

Purpose: as Yukon_up, with ancient-DNA deamination, to test the damage terms on a single taxon. Context: same Yukon scenario as Yukon_up (design description: Central Yukon ground-squirrel burrow/midden coprolite; Late Pleistocene Beringian steppe-tundra; scenario 'up+damage'). Community: single source Urocitellus parryii (NC_059785.1), all 1,150,000 read pairs. Role: development (recurring Yukon development test set; included in the nine calibration libraries). Quirk: the deamination parameters of the fixed-length Yukon series (overhang parameter 0.4, single-strand rate 0.3) differ from the age-scaled model of the regional libraries (overhang 0.25, delta_s by age). Scoring (final run): 228,163 reads classified, 7 unclassified, 912,623 duplicates set aside (79.4% of read pairs; true negatives), 9,207 removed before mapping; all 1,150,000 read pairs are accounted for in the per-taxon table.

##### ***Table S13.3: Yukon_up_bac***

| Taxon | TaxID | Group (family) | Role | Source (accession; type; bp) | Read pairs (%) | Source in ref DB | Exact/near | Ancestor | Wrong |
|---|---|---|---|---|---|---|---|---|---|
| Urocitellus parryii (Arctic ground squirrel) | 9999 | Metazoa (Sciuridae) | focal host | NC_059785.1; mitochondrial genome; 16,460 | 230,000 (20.00%) | yes | 23,349 | 19,787 | 0 |
| Background bacteria and archaea (30 taxa; Table S14) | various | Bacteria | bacterial / background component | 1,925 accessions (genomes or draft contigs) | 920,000 (80.00%) | accession-level: 0 of 30 sources exact | 789,441 | 61,629 | 60 |

Design: 1,150,000 read pairs; age 20 kya; damage: none (no deamSim step in the scenario log); length: fixed 51-bp fragments (fragSim -l 51; every fragment in the FASTQ headers is 51 bp); reads 2 x 75 bp (ART HiSeq 2500 profile) with adapter read-through.

Purpose: focal taxon plus a 30-genome bacterial background, undamaged; tests whether abundant bacterial reads or the host are mislabelled and how damage affects bacterial reads. Context: design description: Central Yukon ground-squirrel burrow/midden coprolite; Late Pleistocene Beringian steppe-tundra (20,000 years BP; scenario 'up+bac', L. Natola, PECH). Community: 31 source taxa: focal host Urocitellus parryii at 230,000 read pairs (20.0% of the library) and 30 background bacteria/archaea (920,000 read pairs, 80.0%); in this scenario the bacteria fill the whole remainder of the library, so their per-genome counts are higher than in the regional libraries. Role: development (recurring Yukon development test set; included in the nine calibration libraries). Quirk: the Yukon manifest assigns 44 read pairs of contig NC_019761.1 to Bacillus amyloliquefaciens although the design counts them within Allocoleopsis franciscana. Reference-database check (the library's own batch_shared.des). Scoring (final run): 894,266 reads classified, 49,583 unclassified, 198,801 duplicates set aside (17.3% of read pairs; true negatives), 7,350 removed before mapping; all 1,150,000 read pairs are accounted for in the per-taxon table.

##### ***Table S13.4: Yukon_up_bac_damage***

| Taxon | TaxID | Group (family) | Role | Source (accession; type; bp) | Read pairs (%) | Source in ref DB | Exact/near | Ancestor | Wrong |
|---|---|---|---|---|---|---|---|---|---|
| Urocitellus parryii (Arctic ground squirrel) | 9999 | Metazoa (Sciuridae) | focal host | NC_059785.1; mitochondrial genome; 16,460 | 230,000 (20.00%) | yes | 43,326 | 39,947 | 0 |
| Background bacteria and archaea (30 taxa; Table S14) | various | Bacteria | bacterial / background component | 1,925 accessions (genomes or draft contigs) | 920,000 (80.00%) | accession-level: 0 of 30 sources exact | 794,142 | 61,595 | 110 |

Design: 1,150,000 read pairs; age 20 kya; damage: deamSim -damage 0.03,0.4,0.01,0.3 (Briggs-Johnson: nick frequency 0.03, overhang parameter 0.4, double-strand deamination 0.01, single-strand deamination 0.3); applied to all fractions; length: fixed 51-bp fragments (fragSim -l 51; every fragment in the FASTQ headers is 51 bp); reads 2 x 75 bp (ART HiSeq 2500 profile) with adapter read-through.

Purpose: focal taxon plus a 30-genome bacterial background, with damage; tests whether abundant bacterial reads or the host are mislabelled and how damage affects bacterial reads. Context: design description: Central Yukon ground-squirrel burrow/midden coprolite; Late Pleistocene Beringian steppe-tundra (20,000 years BP; scenario 'up+bac+damage', L. Natola, PECH). Community: 31 source taxa: focal host Urocitellus parryii at 230,000 read pairs (20.0% of the library) and 30 background bacteria/archaea (920,000 read pairs, 80.0%); in this scenario the bacteria fill the whole remainder of the library, so their per-genome counts are higher than in the regional libraries. Role: development (recurring Yukon development test set; included in the nine calibration libraries). Quirk: the Yukon manifest assigns 44 read pairs of contig NC_019761.1 to Bacillus amyloliquefaciens although the design counts them within Allocoleopsis franciscana (see truth_note). Reference-database check (the library's own batch_shared.des). Scoring (final run): 939,120 reads classified, 50,685 unclassified, 152,703 duplicates set aside (13.3% of read pairs; true negatives), 7,492 removed before mapping; all 1,150,000 read pairs are accounted for in the per-taxon table.

#### ***Table S13.5: Yukon_up_bac_euk***

| Taxon | TaxID | Group (family) | Role | Source (accession; type; bp) | Read pairs (%) | Source in ref DB | Exact/near | Ancestor | Wrong |
| --- | ---: | --- | --- | --- | ---: | --- | ---: | ---: | ---: |
| Urocitellus parryii (Arctic ground squirrel) | 9999 | Metazoa (Sciuridae) | focal host | NC_059785.1; mitochondrial genome; 16,460 | 230,000 (20.00%) | yes | 23,428 | 19,702 | 0 |
| Salix interior (sandbar willow) | 75712 | Viridiplantae (Salicaceae) | community member (plant) | NC_024681; plastid genome (chloroplast); 156,620 | 13,965 (1.21%) | version only | 1,662 | 9,736 | 3 |
| Carex gibba | 418163 | Viridiplantae (Cyperaceae) | community member (plant) | NC_061300; plastid genome (chloroplast); 181,332 | 13,867 (1.21%) | version only | 5,006 | 7,976 | 0 |
| Poa palustris | 269377 | Viridiplantae (Poaceae) | community member (plant) | NC_027484; plastid genome (chloroplast); 135,446 | 13,787 (1.20%) | version only | 0 | 10,703 | 2 |
| Picea chihuahuana | 162305 | Viridiplantae (Pinaceae) | community member (plant) | NC_039584; plastid genome (chloroplast); 123,488 | 13,783 (1.20%) | version only | 3,233 | 9,580 | 11 |
| Alnus alnobetula subsp. maximowiczii | 253216 | Viridiplantae (Betulaceae) | community member (plant) | NC_036754; plastid genome (chloroplast); 160,586 | 13,770 (1.20%) | version only | 1,389 | 9,578 | 5 |
| Plantago maritima (sea plantain) | 197809 | Viridiplantae (Plantaginaceae) | community member (plant) | NC_028519; plastid genome (chloroplast); 158,358 | 13,726 (1.19%) | version only | 5,225 | 6,672 | 3 |
| Potentilla simplex | 667283 | Viridiplantae (Rosaceae) | community member (plant) | NC_087036; plastid genome (chloroplast); 156,223 | 13,709 (1.19%) | version only | 1,255 | 9,433 | 2 |
| Ranunculus reptans | 286986 | Viridiplantae (Ranunculaceae) | community member (plant) | NC_036977; plastid genome (chloroplast); 157,239 | 13,702 (1.19%) | version only | 2,137 | 9,321 | 1 |
| Artemisia annua (sweet wormwood) | 35608 | Viridiplantae (Asteraceae) | community member (plant) | NC_034683; plastid genome (chloroplast); 150,952 | 13,642 (1.19%) | version only | 0 | 9,818 | 5 |
| Betula pendula (European white birch) | 3505 | Viridiplantae (Betulaceae) | community member (plant) | LT996895; plastid genome (chloroplast); 160,534 | 13,611 (1.18%) | no | 1,166 | 9,266 | 3 |
| Lagopus lagopus (willow ptarmigan) | 52650 | Metazoa (Phasianidae) | community member (animal) | NC_035568; mitochondrial genome; 16,677 | 4,349 (0.38%) | version only | 3,134 | 919 | 0 |

| Taxon | TaxID | Group (family) | Role | Source (accession; type; bp) | Read pairs (%) | Source in ref DB | Exact/near | Ancestor | Wrong |
|---|---:|---|---|---|---:|---|---:|---:|---:|
| Rangifer tarandus (reindeer) | 9870 | Metazoa (Cervidae) | community member (animal) | NC_007703; mitochondrial genome; 16,362 | 4,238 (0.37%) | no | 1,965 | 1,985 | 0 |
| Mammuthus primigenius (woolly mammoth) | 37349 | Metazoa (Elephantidae) | community member (animal) | NC_007596; mitochondrial genome; 16,770 | 4,226 (0.37%) | version only | 1,316 | 2,644 | 0 |
| Equus lambei (Yukon horse) | 1542494 | Metazoa (Equidae) | community member (animal) | KT168322; mitochondrial genome (labelled partial genome); 16,657 | 4,224 (0.37%) | version only | 1,830 | 2,138 | 0 |
| Ovis dalli (Dall sheep) | 9943 | Metazoa (Bovidae) | community member (animal) | NC_039432; mitochondrial genome; 16,464 | 4,198 (0.36%) | version only | 1,118 | 2,815 | 0 |
| Bison priscus (steppe bison) | 268291 | Metazoa (Bovidae) | community member (animal) | NC_027233; mitochondrial genome; 16,318 | 4,189 (0.36%) | version only | 1,167 | 2,785 | 0 |
| Scotoplanes sp. TT-2017 | 1979181 | Metazoa (Elpidiidae) | community member (animal) | LC416624; mitochondrial genome; 15,913 | 4,182 (0.36%) | version only | 775 | 3,155 | 0 |
| Lepus americanus (snowshoe hare) | 48086 | Metazoa (Leporidae) | community member (animal) | NC_024043; mitochondrial genome; 17,042 | 4,162 (0.36%) | version only | 2,910 | 962 | 0 |
| Panthera leo atrox (American cave lion) | 402889 | Metazoa (Felidae) | community member (animal) | OK513020; mitochondrial genome (labelled partial genome); 16,685 | 4,148 (0.36%) | no | 2,747 | 1,120 | 0 |
| Dicrostonyx groenlandicus (northern collared lemming) | 85953 | Metazoa (Cricetidae) | community member (animal) | NC_034313; mitochondrial genome; 16,341 | 4,106 (0.36%) | version only | 2,992 | 833 | 0 |
| Canis lupus (wolf) | 9612 | Metazoa (Canidae) | community member (animal) | NC_008092; mitochondrial genome; 16,729 | 4,068 (0.35%) | version only | 3,085 | 751 | 0 |
| Background bacteria and archaea (30 taxa; Table S14) | various | Bacteria | bacterial / background component | 1,925 accessions (genomes or draft contigs) | 736,348 (64.03%) | accession-level: 0 of 30 sources exact | 632,168 | 51,206 | 80 |

**Table S13.5: Yukon_up_bac_euk**

Design: 1,150,000 read pairs; age 20 kya; damage: none (no deamSim step in the scenario log); length: fixed 51-bp fragments (fragSim -l 51; every fragment in the FASTQ headers is 51 bp); reads 2 x 75 bp (ART HiSeq 2500 profile) with adapter read-through.

Purpose: full-complexity Yukon community, undamaged: the base design from which the regional panels were derived. Context: design description: Central Yukon ground-squirrel burrow/midden coprolite; Late Pleistocene Beringian steppe-tundra (20,000 years BP; scenario 'up+bac+euk', L. Natola, PECH). Community: 52 source taxa: focal host Urocitellus parryii at 230,000 read pairs (20.0% of the library), 11 other animals, 10 plants and green algae and 30 background bacteria/archaea (736,348 read pairs, 64.0%); eukaryotes sit in two fixed abundance tiers (4,068 to 13,965 read pairs per taxon; about 4,200 per animal and 13,800 per plant). Beringian steppe-tundra fauna and flora supplied as organelle genomes. Role: development (recurring Yukon development test set; included in the nine calibration libraries). Quirks: 21 eukaryote source accessions are unversioned in the truth files; Contig NC_019761.1 is assigned to Bacillus in the manifest (see truth_note). Reference-database check (the library's own batch_shared.des): eukaryote source accessions absent from the classification reference database (the taxon is usually still represented by other accessions): Betula pendula LT996895 (160,534 bp); Rangifer tarandus NC_007703 (16,362 bp); Panthera leo atrox OK513020 (16,685 bp); 18 eukaryote source accessions are in the database only under another version number (same base accession; the legacy Yukon truth files hold unversioned names). Scoring (final run): 882,921 reads classified, 56,260 unclassified, 202,077 duplicates set aside (17.6% of read pairs; true negatives), 8,742 removed before mapping; all 1,150,000 read pairs are accounted for in the per-taxon table.

##### ***Table S13.6: Yukon_up_bac_euk_damage***

| Taxon | TaxID | Group (family) | Role | Source (accession; type; bp) | Read pairs (%) | Source in ref DB | Exact/near | Ancestor | Wrong |
|---|---:|---|---|---|---:|---|---:|---:|---:|
| Urocitellus parryii (Arctic ground squirrel) | 9999 | Metazoa (Sciuridae) | focal host | NC_059785.1; mitochondrial genome; 16,460 | 230,000 (20.00%) | yes | 43,365 | 39,981 | 3 |
| Betula pendula (European white birch) | 3505 | Viridiplantae (Betulaceae) | community member (plant) | LT996895; plastid genome (chloroplast); 160,534 | 13,942 (1.21%) | no | 1,239 | 10,284 | 67 |
| Artemisia annua (sweet wormwood) | 35608 | Viridiplantae (Asteraceae) | community member (plant) | NC_034683; plastid genome (chloroplast); 150,952 | 13,914 (1.21%) | version only | 0 | 10,852 | 27 |
| Picea chihuahuana | 162305 | Viridiplantae (Pinaceae) | community member (plant) | NC_039584; plastid genome (chloroplast); 123,488 | 13,820 (1.20%) | version only | 3,165 | 9,827 | 60 |
| Poa palustris | 269377 | Viridiplantae (Poaceae) | community member (plant) | NC_027484; plastid genome (chloroplast); 135,446 | 13,820 (1.20%) | version only | 0 | 11,228 | 181 |
| Ranunculus reptans | 286986 | Viridiplantae (Ranunculaceae) | community member (plant) | NC_036977; plastid genome (chloroplast); 157,239 | 13,800 (1.20%) | version only | 2,151 | 9,797 | 147 |
| Plantago maritima (sea plantain) | 197809 | Viridiplantae (Plantaginaceae) | community member (plant) | NC_028519; plastid genome (chloroplast); 158,358 | 13,770 (1.20%) | version only | 5,292 | 7,153 | 20 |
| Alnus alnobetula subsp. maximowiczii | 253216 | Viridiplantae (Betulaceae) | community member (plant) | NC_036754; plastid genome (chloroplast); 160,586 | 13,754 (1.20%) | version only | 1,401 | 10,069 | 86 |
| Carex gibba | 418163 | Viridiplantae (Cyperaceae) | community member (plant) | NC_061300; plastid genome (chloroplast); 181,332 | 13,712 (1.19%) | version only | 5,064 | 7,971 | 31 |
| Potentilla simplex | 667283 | Viridiplantae (Rosaceae) | community member (plant) | NC_087036; plastid genome (chloroplast); 156,223 | 13,692 (1.19%) | version only | 1,232 | 10,111 | 53 |
| Salix interior (sandbar willow) | 75712 | Viridiplantae (Salicaceae) | community member (plant) | NC_024681; plastid genome (chloroplast); 156,620 | 13,670 (1.19%) | version only | 1,605 | 10,013 | 62 |
| Ovis dalli (Dall sheep) | 9943 | Metazoa (Bovidae) | community member (animal) | NC_039432; mitochondrial genome; 16,464 | 4,305 (0.37%) | version only | 1,155 | 2,991 | 0 |

| Taxon | TaxID | Group (family) | Role | Source (accession; type; bp) | Read pairs (%) | Source in ref DB | Exact/near | Ancestor | Wrong |
|---|---|---|---|---|---|---|---|---|---|
| Lagopus lagopus (willow ptarmigan) | 52650 | Metazoa (Phasianidae) | community member (animal) | NC_035568; mitochondrial genome; 16,677 | 4,269 (0.37%) | version only | 3,119 | 993 | 0 |
| Panthera leo atrox (American cave lion) | 402889 | Metazoa (Felidae) | community member (animal) | OK513020; mitochondrial genome (labelled partial genome); 16,685 | 4,246 (0.37%) | no | 2,806 | 1,261 | 0 |
| Canis lupus (wolf) | 9612 | Metazoa (Canidae) | community member (animal) | NC_008092; mitochondrial genome; 16,729 | 4,227 (0.37%) | version only | 3,205 | 825 | 0 |
| Dicrostonyx groenlandicus (northern collared lemming) | 85953 | Metazoa (Cricetidae) | community member (animal) | NC_034313; mitochondrial genome; 16,341 | 4,226 (0.37%) | version only | 3,071 | 919 | 0 |
| Mammuthus primigenius (woolly mammoth) | 37349 | Metazoa (Elephantidae) | community member (animal) | NC_007596; mitochondrial genome; 16,770 | 4,224 (0.37%) | version only | 1,217 | 2,824 | 9 |
| Bison priscus (steppe bison) | 268291 | Metazoa (Bovidae) | community member (animal) | NC_027233; mitochondrial genome; 16,318 | 4,207 (0.37%) | version only | 1,210 | 2,851 | 0 |
| Lepus americanus (snowshoe hare) | 48086 | Metazoa (Leporidae) | community member (animal) | NC_024043; mitochondrial genome; 17,042 | 4,203 (0.37%) | version only | 2,921 | 1,080 | 0 |
| Scotoplanes sp. TT-2017 | 1979181 | Metazoa (Elpidiidae) | community member (animal) | LC416624; mitochondrial genome; 15,913 | 4,199 (0.37%) | version only | 785 | 3,212 | 0 |
| Rangifer tarandus (reindeer) | 9870 | Metazoa (Cervidae) | community member (animal) | NC_007703; mitochondrial genome; 16,362 | 4,178 (0.36%) | no | 1,998 | 2,009 | 0 |
| Equus lambei (Yukon horse) | 1542494 | Metazoa (Equidae) | community member (animal) | KT168322; mitochondrial genome (labelled partial genome); 16,657 | 4,076 (0.35%) | version only | 1,826 | 2,115 | 0 |
| Background bacteria and archaea (30 taxa; Table S14) | various | Bacteria | bacterial / background component | 1,925 accessions (genomes or draft contigs) | 735,746 (63.98%) | accession-level: 0 of 30 sources exact | 634,548 | 50,828 | 176 |

**Table S13.6: Yukon_up_bac_euk_damage**

Design: 1,150,000 read pairs; age 20 kya; damage: deamSim -damage 0.03,0.4,0.01,0.3 (Briggs-Johnson: nick frequency 0.03, overhang parameter 0.4, double-strand deamination 0.01, single-strand deamination 0.3); applied to all fractions; length: fixed 51-bp fragments (fragSim -l 51; every fragment in the FASTQ headers is 51 bp); reads 2 x 75 bp (ART HiSeq 2500 profile) with adapter read-through.

Purpose: full-complexity Yukon community, with damage: the base design from which the regional panels were derived. Context: design description: Central Yukon ground-squirrel burrow/midden coprolite; Late Pleistocene Beringian steppe-tundra (20,000 years BP; scenario 'up+bac+euk+damage', L. Natola, PECH). Community: 52 source taxa: focal host Urocitellus parryii at 230,000 read pairs (20.0% of the library), 11 other animals, 10 plants and green algae and 30 background bacteria/archaea (735,746 read pairs, 64.0%); eukaryotes sit in two fixed abundance tiers (4,076 to 13,942 read pairs per taxon; about 4,200 per animal and 13,800 per plant). Beringian steppe-tundra fauna and flora supplied as organelle genomes. Role: development set, not in the calibration set of the nine libraries. Quirks: 21 eukaryote source accessions are unversioned in the truth files; Contig NC_019761.1 is assigned to Bacillus in the manifest (see truth_note). Reference-database check (the library's own batch_shared.des): eukaryote source accessions absent from the classification reference database (the taxon is usually still represented by other accessions): Betula pendula LT996895 (160,534 bp); Panthera leo atrox OK513020 (16,685 bp); Rangifer tarandus NC_007703 (16,362 bp); 18 eukaryote source accessions are in the database only under another version number (same base accession; the legacy Yukon truth files hold unversioned names). Scoring (final run): 932,491 reads classified, 54,012 unclassified, 154,869 duplicates set aside (13.5% of read pairs; true negatives), 8,628 removed before mapping; all 1,150,000 read pairs are accounted for in the per-taxon table.

##### ***Table S13.7: Yukon_varlen***

| Taxon | TaxID | Group (family) | Role | Source (accession; type; bp) | Read pairs (%) | Source in ref DB | Exact/near | Ancestor | Wrong |
| --- | ---: | --- | --- | --- | ---: | --- | ---: | ---: | ---: |
| Urocitellus parryii (Arctic ground squirrel) | 9999 | Metazoa (Sciuridae) | focal host | NC_059785.1; mitochondrial genome; 16,460 | 230,000 (20.00%) | yes | 101,093 | 89,701 | 146 |
| Betula pendula (European white birch) | 3505 | Viridiplantae (Betulaceae) | community member (plant) | LT996895; plastid genome (chloroplast); 160,534 | 13,942 (1.21%) | no | 1,198 | 9,101 | 131 |
| Artemisia annua (sweet wormwood) | 35608 | Viridiplantae (Asteraceae) | community member (plant) | NC_034683; plastid genome (chloroplast); 150,952 | 13,914 (1.21%) | version only | 0 | 9,914 | 64 |
| Picea chihuahuana | 162305 | Viridiplantae (Pinaceae) | community member (plant) | NC_039584; plastid genome (chloroplast); 123,488 | 13,820 (1.20%) | version only | 2,990 | 8,314 | 105 |
| Poa palustris | 269377 | Viridiplantae (Poaceae) | community member (plant) | NC_027484; plastid genome (chloroplast); 135,446 | 13,820 (1.20%) | version only | 0 | 10,049 | 224 |
| Ranunculus reptans | 286986 | Viridiplantae (Ranunculaceae) | community member (plant) | NC_036977; plastid genome (chloroplast); 157,239 | 13,800 (1.20%) | version only | 1,985 | 8,351 | 362 |
| Plantago maritima (sea plantain) | 197809 | Viridiplantae (Plantaginaceae) | community member (plant) | NC_028519; plastid genome (chloroplast); 158,358 | 13,770 (1.20%) | version only | 4,723 | 6,229 | 51 |
| Alnus alnobetula subsp. maximowiczii | 253216 | Viridiplantae (Betulaceae) | community member (plant) | NC_036754; plastid genome (chloroplast); 160,586 | 13,754 (1.20%) | version only | 1,356 | 8,845 | 114 |
| Carex gibba | 418163 | Viridiplantae (Cyperaceae) | community member (plant) | NC_061300; plastid genome (chloroplast); 181,332 | 13,712 (1.19%) | version only | 4,477 | 6,779 | 62 |
| Potentilla simplex | 667283 | Viridiplantae (Rosaceae) | community member (plant) | NC_087036; plastid genome (chloroplast); 156,223 | 13,692 (1.19%) | version only | 1,140 | 8,882 | 128 |
| Salix interior (sandbar willow) | 75712 | Viridiplantae (Salicaceae) | community member (plant) | NC_024681; plastid genome (chloroplast); 156,620 | 13,670 (1.19%) | version only | 1,540 | 8,833 | 113 |
| Ovis dalli (Dall sheep) | 9943 | Metazoa (Bovidae) | community member (animal) | NC_039432; mitochondrial genome; 16,464 | 4,305 (0.37%) | version only | 1,135 | 2,587 | 0 |

| Taxon | TaxID | Group (family) | Role | Source (accession; type; bp) | Read pairs (%) | Source in ref DB | Exact/near | Ancestor | Wrong |
|---|---:|---|---|---|---:|---|---:|---:|---:|
| Lagopus lagopus (willow ptarmigan) | 52650 | Metazoa (Phasianidae) | community member (animal) | NC_035568; mitochondrial genome; 16,677 | 4,269 (0.37%) | version only | 2,767 | 909 | 0 |
| Panthera leo atrox (American cave lion) | 402889 | Metazoa (Felidae) | community member (animal) | OK513020; mitochondrial genome (labelled partial genome); 16,685 | 4,246 (0.37%) | no | 2,504 | 1,144 | 3 |
| Canis lupus (wolf) | 9612 | Metazoa (Canidae) | community member (animal) | NC_008092; mitochondrial genome; 16,729 | 4,227 (0.37%) | version only | 2,805 | 816 | 0 |
| Dicrostonyx groenlandicus (northern collared lemming) | 85953 | Metazoa (Cricetidae) | community member (animal) | NC_034313; mitochondrial genome; 16,341 | 4,226 (0.37%) | version only | 2,713 | 875 | 0 |
| Mammuthus primigenius (woolly mammoth) | 37349 | Metazoa (Elephantidae) | community member (animal) | NC_007596; mitochondrial genome; 16,770 | 4,224 (0.37%) | version only | 1,242 | 2,376 | 8 |
| Bison priscus (steppe bison) | 268291 | Metazoa (Bovidae) | community member (animal) | NC_027233; mitochondrial genome; 16,318 | 4,207 (0.37%) | version only | 1,093 | 2,520 | 3 |
| Lepus americanus (snowshoe hare) | 48086 | Metazoa (Leporidae) | community member (animal) | NC_024043; mitochondrial genome; 17,042 | 4,203 (0.37%) | version only | 2,581 | 1,040 | 8 |
| Scotoplanes sp. TT-2017 | 1979181 | Metazoa (Elpidiidae) | community member (animal) | LC416624; mitochondrial genome; 15,913 | 4,199 (0.37%) | version only | 763 | 2,797 | 0 |
| Rangifer tarandus (reindeer) | 9870 | Metazoa (Cervidae) | community member (animal) | NC_007703; mitochondrial genome; 16,362 | 4,178 (0.36%) | no | 1,763 | 1,819 | 2 |
| Equus lambei (Yukon horse) | 1542494 | Metazoa (Equidae) | community member (animal) | KT168322; mitochondrial genome (labelled partial genome); 16,657 | 4,076 (0.35%) | version only | 1,740 | 1,783 | 1 |
| Background bacteria and archaea (30 taxa; Table S14) | various | Bacteria | bacterial / background component | 1,925 accessions (genomes or draft contigs) | 735,746 (63.98%) | accession-level: 0 of 30 sources exact | 545,607 | 44,024 | 206 |

**Table S13.7: Yukon_varlen**

Design: 1,150,000 read pairs; age 20 kya; damage: deamSim -damage 0.03,0.25,0.01,0.45 (Briggs-Johnson: nick frequency 0.03, overhang parameter 0.25, double-strand deamination 0.01, single-strand deamination 0.45); delta_s = clamp(0.30 + 0.010 x (age_kya - 5), 0.30, 0.65) for age 20 kya; applied to all fractions (focal, community, bacteria); length: lognormal fragSim -m 20 -M 150 --loc 3.807 --scale 0.35 (design: 20-150 bp, mode about 40 bp); fragment lengths in the FASTQ headers: mean 47.51, median 45, mode 38, 13.6% <= 30 bp; reads 2 x 75 bp (ART HiSeq 2500 profile) with adapter read-through.

Purpose: the same Yukon community as Yukon_up_bac_euk_damage, rebuilt with an aDNA-like variable fragment-length distribution and age-scaled damage (the realistic Yukon reference). Context: design description: Central Yukon ground-squirrel burrow/midden coprolite; Late Pleistocene Beringian steppe-tundra (20,000 years BP; lat 64.06, lon -139.43); rebuilt in this project (sim_varlen/make_varlen_sim.py) from the references and abundances of L. Natola (set Yukon-GSq-cop-20kya). Community: 52 source taxa: focal host Urocitellus parryii at 230,000 read pairs (20.0% of the library), 11 other animals, 10 plants and green algae and 30 background bacteria/archaea (735,746 read pairs, 64.0%); 52 taxa at the original relative amounts. Role: tuning (defaults tuned on it) and calibration set. Quirk: the manifest assigns 44 read pairs of contig NC_019761.1 to Bacillus (design: Allocoleopsis franciscana); the same 30 bacteria are used in all regional libraries (Ontario adds seven soil microbes). Reference-database check (the library's own batch_shared.des): eukaryote source accessions absent from the classification reference database (the taxon is usually still represented by other accessions): Betula pendula LT996895 (160,534 bp); Panthera leo atrox OK513020 (16,685 bp); Rangifer tarandus NC_007703 (16,362 bp); 18 eukaryote source accessions are in the database only under another version number (same base accession; the legacy Yukon truth files hold unversioned names). Scoring (final run): 926,634 reads classified, 179,822 unclassified, 6,008 duplicates set aside (0.5% of read pairs; true negatives), 37,536 removed before mapping; all 1,150,000 read pairs are accounted for in the per-taxon table.

##### ***Table S13.8: Patagonia***

| Taxon | TaxID | Group (family) | Role | Source (accession; type; bp) | Read pairs (%) | Source in ref DB | Exact/near | Ancestor | Wrong |
| --- | --- | --- | --- | --- | --- | --- | --- | --- | --- |
| Mylodon darwinii | 48784 | Metazoa (Mylodontidae) | focal host | NC_037941.1; mitochondrial genome; 16,443 | 230,000 (20.88%) | yes | 154,903 | 39,961 | 50 |
| Araucaria araucana (monkey-puzzle tree) | 42754 | Viridiplantae (Araucariaceae) | community member (plant) | NC_045394.1; plastid genome (chloroplast); 146,005 | 13,800 (1.25%) | yes | 2,491 | 9,050 | 45 |
| Berberis microphylla | 186729 | Viridiplantae (Berberidaceae) | community member (plant) | MH495725.1; plastid marker / spacer (partial sequence); 723 | 13,800 (1.25%) | no | 0 | 0 | 0 |
| Chusquea culeou | 323895 | Viridiplantae (Poaceae) | community member (plant) | NC_042672.1; plastid genome (chloroplast); 138,137 | 13,800 (1.25%) | yes | 484 | 9,312 | 56 |
| Drimys winteri | 3419 | Viridiplantae (Winteraceae) | community member (plant) | DQ407045.1; plastid marker / spacer (partial sequence); 2,521 | 13,800 (1.25%) | no | 0 | 11,756 | 0 |
| Empetrum rubrum | 45919 | Viridiplantae (Ericaceae) | community member (plant) | HM146968.1; plastid marker / spacer (partial sequence); 996 | 13,800 (1.25%) | no | 2,769 | 8,626 | 0 |
| Festuca pallescens | 2026103 | Viridiplantae (Poaceae) | community member (plant) | OP081825.1; plastid marker / spacer (partial sequence); 604 | 13,800 (1.25%) | no | 418 | 10,742 | 2 |
| Nothofagus antarctica | 28933 | Viridiplantae (Nothofagaceae) | community member (plant) | PQ296518.1; plastid marker / spacer (partial sequence); 791 | 13,800 (1.25%) | no | 1,275 | 9,147 | 1 |
| Nothofagus pumilio | 28950 | Viridiplantae (Nothofagaceae) | community member (plant) | PV239906.1; plastid marker / spacer (partial sequence); 1,290 | 13,800 (1.25%) | yes | 2 | 11,787 | 2 |
| Hippidion saldiasi | 216182 | Metazoa (Equidae) | community member (animal) | KM881679.1; mitochondrial genome (labelled partial genome); 16,639 | 4,200 (0.38%) | no | 1,504 | 2,046 | 1 |
| Lama guanicoe (guanaco) | 9840 | Metazoa (Camelidae) | community member (animal) | NC_011822.1; mitochondrial genome; 16,649 | 4,200 (0.38%) | yes | 109 | 3,536 | 4 |
| Panthera onca (jaguar) | 9690 | Metazoa (Felidae) | community member (animal) | OR863197.1; mitochondrial genome; 17,063 | 4,200 (0.38%) | yes | 2,031 | 1,533 | 2 |

| Taxon | TaxID | Group (family) | Role | Source (accession; type; bp) | Read pairs (%) | Source in ref DB | Exact/near | Ancestor | Wrong |
|---|---:|---|---|---|---:|---|---:|---:|---:|
| Pudu puda | 163861 | Metazoa (Cervidae) | community member (animal) | NC_020740.1; mitochondrial genome; 16,347 | 4,200 (0.38%) | yes | 995 | 2,616 | 0 |
| Rhea pennata (lesser rhea) | 8795 | Metazoa (Rheidae) | community member (animal) | NC_002783.2; mitochondrial genome; 16,749 | 4,200 (0.38%) | yes | 3,485 | 163 | 9 |
| Vicugna vicugna (vicugna) | 9843 | Metazoa (Camelidae) | community member (animal) | NC_013558.1; mitochondrial genome; 16,084 | 4,200 (0.38%) | yes | 290 | 3,160 | 179 |
| Background bacteria and archaea (30 taxa; Table S14) | various | Bacteria | bacterial / background component | 1,925 accessions (genomes or draft contigs) | 735,746 (66.80%) | accession-level: 0 of 30 sources exact | 552,029 | 43,589 | 173 |

##### Table S13.8: Patagonia

Design: 1,101,346 read pairs; age 13 kya; damage: deamSim -damage 0.03,0.25,0.01,0.38 (Briggs-Johnson: nick frequency 0.03, overhang parameter 0.25, double-strand deamination 0.01, single-strand deamination 0.38); delta_s = clamp(0.30 + 0.010 x (age_kya - 5), 0.30, 0.65) for age 13 kya; applied to all fractions (focal, community, bacteria); length: lognormal fragSim -m 20 -M 150 --loc 3.807 --scale 0.35 (design: 20-150 bp, mode about 40 bp); fragment lengths in the FASTQ headers: mean 47.49, median 45, mode 38, 13.6% <= 30 bp; reads 2 x 75 bp (ART HiSeq 2500 profile) with adapter read-through.

Purpose: southern-hemisphere megafauna cave-sediment panel, taxa unrelated to Yukon, Mylodon darwinii (extinct ground sloth) as focal host. Context: design description: Patagonian cave sediment; Late Glacial Nothofagus/Andean-Patagonian steppe-forest ecotone; 13,000 years BP; metadata site label 'Cueva del Milodon-type cave' (Chile/Argentina), lat -51.25, lon -72.5. Community: 45 source taxa: focal host Mylodon darwinii at 230,000 read pairs (20.9% of the library), 6 other animals, 8 plants and green algae and 30 background bacteria/archaea (735,746 read pairs, 66.8%). Choice: organelle genomes (animal mitogenomes, plant chloroplasts) of taxa known from or plausible for the region plus the shared 30 bacteria; candidate taxa without a GenBank organelle genome (Macrauchenia patachonica, Hippocamelus bisulcus, Lycalopex culpaeus, Dusicyon avus) were not simulated (fetch log). The genus Nothofagus is shared with Australia and NZ as a species-resolution probe. Role: tuning and calibration set (in-sample). Scorer silent-drop list: 2 simulated taxa (Janthinobacterium svalbardense; Raphidiopsis curvispora). Reference-database check (the library's own batch_shared.des): eukaryote source accessions absent from the classification reference database (the taxon is usually still represented by other accessions): Berberis microphylla MH495725.1 (723 bp); Drimys winteri DQ407045.1 (2,521 bp); Empetrum rubrum HM146968.1 (996 bp); Festuca pallescens OP081825.1 (604 bp); Nothofagus antarctica PQ296518.1 (791 bp); Hippidion saldiasi KM881679.1 (16,639 bp). Scoring (final run): 890,333 reads classified, 168,746 unclassified, 7,973 duplicates set aside (0.7% of read pairs; true negatives), 34,294 removed before mapping; all 1,101,346 read pairs are accounted for in the per-taxon table.

##### ***Table S13.9: Ontario***

| Taxon | TaxID | Group (family) | Role | Source (accession; type; bp) | Read pairs (%) | Source in ref DB | Exact/near | Ancestor | Wrong |
|---|---:|---|---|---|---:|---|---:|---:|---:|
| Amanita muscaria (fly agaric) | 41956 | Fungi (Amanitaceae) | elevated signature taxon (60,000 reads, no single true host) | NC_045199.1; mitochondrial genome; 62,233 | 60,000 (5.84%) | yes | 46,667 | 3,869 | 0 |
| Armillaria mellea | 47429 | Fungi (Physalacriaceae) | community member (fungi) | PX094859.1; mitochondrial genome; 135,289 | 13,800 (1.34%) | yes | 9,441 | 2,217 | 0 |
| Asterionella formosa | 210441 | Eukaryota (Tabellariaceae) | community member (algae/lichen) | NC_032029.1; mitochondrial genome; 61,877 | 13,800 (1.34%) | yes | 11,550 | 17 | 1 |
| Cantharellus cinnabarinus | 57193 | Fungi (Hydnaceae) | community member (fungi) | PX925899.1; nuclear rDNA ITS marker (partial sequence); 1,172 | 13,800 (1.34%) | yes | 9,572 | 1,878 | 2 |
| Chlamydomonas reinhardtii | 3055 | Viridiplantae (Chlamydomonadaceae) | community member (algae/lichen) | NC_001638.1; mitochondrial genome; 15,758 | 13,800 (1.34%) | yes | 12,025 | 18 | 1 |
| Cladonia rangiferina (grey reindeer lichen) | 111670 | Fungi (Cladoniaceae) | community member (algae/lichen) | PZ295079.1; nuclear rDNA ITS marker (partial sequence); 855 | 13,800 (1.34%) | no | 6,491 | 4,842 | 149 |
| Fomitopsis pinicola | 40483 | Fungi (Fomitopsidaceae) | community member (fungi) | OX579598.1; mitochondrial genome; 66,498 | 13,800 (1.34%) | yes | 11,093 | 448 | 4 |
| Laccaria bicolor | 29883 | Fungi (Hydnangiaceae) | community member (fungi) | NC_042773.1; mitochondrial genome; 95,304 | 13,800 (1.34%) | yes | 11,007 | 707 | 3 |
| Morchella esculenta (yellow morel) | 39407 | Fungi (Morchellaceae) | community member (fungi) | MH859160.1; nuclear rDNA ITS marker (partial sequence); 1,116 | 13,800 (1.34%) | no | 6,336 | 5,315 | 12 |
| Suillus americanus | 48561 | Fungi (Suillaceae) | community member (fungi) | BK074295.1; mitochondrial genome; 70,774 | 13,800 (1.34%) | yes | 8,374 | 3,170 | 0 |

| Taxon | TaxID | Group (family) | Role | Source (accession; type; bp) | Read pairs (%) | Source in ref DB | Exact/near | Ancestor | Wrong |
| --- | ---: | --- | --- | --- | ---: | --- | ---: | ---: | ---: |
| Trichoderma reesei | 51453 | Fungi (Hypocreaceae) | community member (fungi) | NC_003388.1; mitochondrial genome; 42,130 | 13,800 (1.34%) | yes | 6,170 | 5,528 | 0 |
| Bacillus subtilis | 1423 | Bacillati (Bacillaceae) | community member (soilmicrobe) | NZ_CP170582.1; bacterial genome (chromosome); 4,163,299 | 7,300 (0.71%) | no | 5,788 | 311 | 1 |
| Frankia alni ACN14a | 326424 | Bacillati (Frankiaceae) | community member (soilmicrobe) | CT573213.2; bacterial genome (chromosome); 7,497,934 | 7,300 (0.71%) | yes | 6,289 | 229 | 0 |
| Mycolicibacter terrae | 1788 | Bacillati (Mycobacteriaceae) | community member (soilmicrobe) | NZ_AP022564.1; bacterial genome (chromosome); 4,566,186 | 7,300 (0.71%) | no | 5,584 | 934 | 5 |
| Nitrosomonas europaea | 915 | Pseudomonadati (Nitrosomonadaceae) | community member (soilmicrobe) | NZ_CP157069.1; bacterial genome (chromosome); 2,892,991 | 7,300 (0.71%) | no | 6,102 | 266 | 3 |
| Nitrososphaera viennensis | 1034015 | Thermoproteati (Nitrososphaeraceae) | community member (soilmicrobe) | NZ_CP007536.1; archaeal genome (chromosome); 2,527,938 | 7,300 (0.71%) | no | 6,234 | 164 | 0 |
| Rhizobium leguminosarum | 384 | Pseudomonadati (Rhizobiaceae) | community member (soilmicrobe) | NZ_CP125635.1; bacterial genome (chromosome); 4,892,895 | 7,300 (0.71%) | no | 5,398 | 782 | 0 |
| Streptomyces coelicolor | 1902 | Bacillati (Streptomycetaceae) | community member (soilmicrobe) | NZ_CP042324.1; bacterial genome (chromosome); 8,667,664 | 7,300 (0.71%) | no | 5,963 | 591 | 1 |
| Anax junius (common green darner) | 214820 | Metazoa (Aeshnidae) | community member (animal) | OZ349814.1; mitochondrial genome; 15,891 | 4,200 (0.41%) | yes | 2,581 | 981 | 0 |
| Bombus impatiens (common eastern bumble bee) | 132113 | Metazoa (Apidae) | community member (animal) | BK063623.1; mitochondrial genome; 17,161 | 4,200 (0.41%) | yes | 3,186 | 309 | 0 |

| Taxon | TaxID | Group (family) | Role | Source (accession; type; bp) | Read pairs (%) | Source in ref DB | Exact/near | Ancestor | Wrong |
| --- | ---: | --- | --- | --- | ---: | --- | ---: | ---: | ---: |
| Camponotus pennsylvanicus | 104422 | Metazoa (Formicidae) | community member (animal) | CM042604.1; mitochondrial genome; 16,536 | 4,200 (0.41%) | no | 2,255 | 387 | 6 |
| Folsomia candida | 158441 | Metazoa (Isotomidae) | community member (animal) | NC_060643.1; mitochondrial genome; 15,177 | 4,200 (0.41%) | yes | 3,488 | 72 | 0 |
| Harpalus pensylvanicus | 331376 | Metazoa (Carabidae) | community member (animal) | NC_046953.1; mitochondrial genome; 16,434 | 4,200 (0.41%) | yes | 1,769 | 1,740 | 1 |
| Lucanus capreolus | 617990 | Metazoa (Lucanidae) | community member (animal) | MN164010.1; mitochondrial COI barcode (partial sequence); 620 | 4,200 (0.41%) | yes | 2,175 | 1,137 | 5 |
| Magicicada septendecim (seventeen-year cicada) | 44679 | Metazoa (Cicadidae) | community member (animal) | NC_041650.1; mitochondrial genome; 14,436 | 4,200 (0.41%) | yes | 3,310 | 241 | 1 |
| Narceus americanus | 58771 | Metazoa (Spirobolidae) | community member (animal) | AF370843.1; mitochondrial COI barcode (partial sequence); 426 | 4,200 (0.41%) | yes | 3,402 | 98 | 3 |
| Photinus pyralis (common eastern firefly) | 7054 | Metazoa (Lampyridae) | community member (animal) | KY778696.1; mitochondrial genome; 17,081 | 4,200 (0.41%) | yes | 3,250 | 303 | 0 |
| Trachelipus rathkii | 1720764 | Metazoa (Trachelipodidae) | community member (animal) | MF187612.1; mitochondrial genome (labelled partial genome); 14,080 | 4,200 (0.41%) | yes | 3,489 | 86 | 1 |
| Background bacteria and archaea (30 taxa; Table S14) | various | Bacteria | bacterial / background component | 1,925 accessions (genomes or draft contigs) | 735,746 (71.65%) | accession-level: 0 of 30 sources exact | 554,973 | 44,429 | 204 |

**Table S13.9: Ontario**

Design: 1,026,846 read pairs; age 7 kya; damage: deamSim -damage 0.03,0.25,0.01,0.32 (Briggs-Johnson: nick frequency 0.03, overhang parameter 0.25, double-strand deamination 0.01, single-strand deamination 0.32); delta_s = clamp(0.30 + 0.010 x (age_kya - 5), 0.30, 0.65) for age

7 kya; applied to all fractions (focal, community, bacteria); length: lognormal fragSim -m 20 -M 150 --loc 3.807 --scale 0.35 (design: 20-150 bp, mode about 40 bp); fragment lengths in the FASTQ headers: mean 47.47, median 45, mode 38, 13.6% <= 30 bp; reads 2 x 75 bp (ART HiSeq 2500 profile) with adapter read-through.

Purpose: eighth regional panel, an insect, fungal, algal/lichen and soil-microbe community without a single dominant host (mirrors the Marine design). Context: design description: Crawford Lake area, Ontario (varved lake; forest soil / lake-margin sediment), early-to-middle Holocene mixed hardwood forest, insect/fungal/algal-lichen/soil-microbe community (build note project_ontario_soil_sim_dataset); 7,000 years BP; metadata site label 'Crawford Lake-type forest soil/lake-margin sediment' (Canada), lat 43.47, lon -79.95. Community: 58 source taxa: elevated signature taxon Amanita muscaria at 60,000 read pairs (5.8% of the library), 10 other animals, 1 plants and green algae, 8 fungi (including lichen), 1 other eukaryotes (algae, protists), 7 soil microbes and 30 background bacteria/archaea (735,746 read pairs, 71.7%). Amanita muscaria is the elevated signature taxon (60,000 read pairs); insects/arthropods are at 4,200 each, fungi/algae/lichen at 13,800 each and soil microbes at 7,300 each. Choice: species were found by a live tiered NCBI search (RefSeq complete organelle/genome preferred, then GenBank complete, partial mitogenome, COI or ITS marker); historically introduced North American species (e.g. Apis mellifera, Coccinella septempunctata) were excluded as anachronistic; Fragilaria had no hit and was replaced by Asterionella formosa. Role: tuning and calibration set (in-sample). Quirks: several sources are short markers rather than genomes (Lucanus capreolus COI 620 bp, Narceus americanus COI 426 bp, Morchella esculenta ITS 1,116 bp, Cantharellus cinnabarinus ITS 1,172 bp, Cladonia rangiferina ITS 855 bp) yet are simulated at full community-tier counts, giving very deep coverage; Trachelipus rathkii MF187612.1 is a labelled partial mitogenome; Ontario was not run through the eager/BLAST/MEGAN comparison. Scorer silent-drop list: 3 simulated taxa (Janthinobacterium svalbardense; Paradevosia tibetensis; Raphidiopsis curvispora). Reference-database check (the library's own batch_shared.des): eukaryote source accessions absent from the classification reference database (the taxon is usually still represented by other accessions): Cladonia rangiferina PZ295079.1 (855 bp); Morchella esculenta MH859160.1 (1,116 bp); Camponotus pennsylvanicus CM042604.1 (16,536 bp). Scoring (final run): 845,434 reads classified, 147,428 unclassified, 1,525 duplicates set aside (0.1% of read pairs; true negatives), 32,459 removed before mapping; all 1,026,846 read pairs are accounted for in the per-taxon table.

##### ***Table S13.10: WEurope***

| Taxon | TaxID | Group (family) | Role | Source (accession; type; bp) | Read pairs (%) | Source in ref DB | Exact/near | Ancestor | Wrong |
| --- | ---: | --- | --- | --- | ---: | --- | ---: | ---: | ---: |
| Megaloceros giganteus (Irish elk) | 227166 | Metazoa (Cervidae) | focal host | MW802577.1; mitochondrial genome (labelled partial genome); 16,291 | 230,000 (20.57%) | yes | 30,774 | 160,941 | 200 |
| Alnus glutinosa | 3517 | Viridiplantae (Betulaceae) | community member (plant) | NC_039930.1; plastid genome (chloroplast); 160,770 | 13,800 (1.23%) | yes | 1,386 | 8,862 | 18 |
| Betula pubescens (downy birch) | 38787 | Viridiplantae (Betulaceae) | community member (plant) | PP545466.1; plastid genome (chloroplast); 160,621 | 13,800 (1.23%) | yes | 1,177 | 9,100 | 19 |
| Calluna vulgaris (heather flower) | 13385 | Viridiplantae (Ericaceae) | community member (plant) | ON684578.1; plastid marker / spacer (partial sequence); 1,521 | 13,800 (1.23%) | no | 4,324 | 7,144 | 0 |
| Corylus avellana (European hazelnut) | 13451 | Viridiplantae (Betulaceae) | community member (plant) | NC_031855.1; plastid genome (chloroplast); 159,641 | 13,800 (1.23%) | yes | 0 | 10,254 | 16 |
| Fraxinus excelsior subsp. excelsior | 505214 | Viridiplantae (Oleaceae) | community member (plant) | PP336750.1; plastid genome (chloroplast); 155,574 | 13,800 (1.23%) | yes | 0 | 9,859 | 16 |
| Pinus sylvestris (Scots pine) | 3349 | Viridiplantae (Pinaceae) | community member (plant) | NC_035069.1; plastid genome (chloroplast); 119,758 | 13,800 (1.23%) | yes | 4,892 | 6,538 | 92 |
| Quercus robur (English oak) | 38942 | Viridiplantae (Fagaceae) | community member (plant) | NC_046388.1; plastid genome (chloroplast); 161,172 | 13,800 (1.23%) | yes | 173 | 10,252 | 25 |
| Ulmus glabra | 172265 | Viridiplantae (Ulmaceae) | community member (plant) | MT165931.1; plastid genome (chloroplast); 159,305 | 13,800 (1.23%) | yes | 646 | 9,516 | 23 |
| Alces alces (Eurasian elk) | 9852 | Metazoa (Cervidae) | community member (animal) | OP838909.1; mitochondrial genome; 16,414 | 4,200 (0.38%) | yes | 1,877 | 1,725 | 0 |
| Bos primigenius (aurochs) | 9909 | Metazoa (Bovidae) | community member (animal) | OQ160855.1; mitochondrial genome; 16,337 | 4,200 (0.38%) | no | 873 | 2,784 | 1 |
| Canis lupus (wolf) | 9612 | Metazoa (Canidae) | community member (animal) | PZ198064.1; mitochondrial genome; 16,814 | 4,200 (0.38%) | yes | 2,778 | 883 | 1 |

| Taxon | TaxID | Group (family) | Role | Source (accession; type; bp) | Read pairs (%) | Source in ref DB | Exact/near | Ancestor | Wrong |
| --- | ---: | --- | --- | --- | ---: | --- | ---: | ---: | ---: |
| Capreolus capreolus (Western roe deer) | 9858 | Metazoa (Cervidae) | community member (animal) | NC_020684.1; mitochondrial genome; 16,358 | 4,200 (0.38%) | yes | 2,175 | 1,460 | 0 |
| Castor fiber subsp. birulai | 297337 | Metazoa (Castoridae) | community member (animal) | PQ325572.1; mitochondrial genome; 17,002 | 4,200 (0.38%) | yes | 3,137 | 492 | 1 |
| Cervus elaphus xanthopygus (Manchurian Wapiti) | 9865 | Metazoa (Cervidae) | community member (animal) | OP764653.1; mitochondrial genome; 16,430 | 4,200 (0.38%) | yes | 975 | 2,653 | 4 |
| Lynx lynx (Eurasian lynx) | 13125 | Metazoa (Felidae) | community member (animal) | NC_027083.1; mitochondrial genome; 17,046 | 4,200 (0.38%) | yes | 1,715 | 1,911 | 2 |
| Sus scrofa domesticus (domestic pig) | 9825 | Metazoa (Suidae) | community member (animal) | PZ534484.1; mitochondrial genome; 16,730 | 4,200 (0.38%) | no | 2,684 | 937 | 1 |
| Tetrao urogallus cantabricus | 311392 | Metazoa (Phasianidae) | community member (animal) | PP681185.1; mitochondrial genome; 16,683 | 4,200 (0.38%) | yes | 1,751 | 1,923 | 1 |
| Ursus arctos (brown bear) | 9644 | Metazoa (Ursidae) | community member (animal) | OQ318974.1; mitochondrial genome; 16,449 | 4,200 (0.38%) | no | 2,288 | 1,334 | 5 |
| Background bacteria and archaea (30 taxa; Table S14) | various | Bacteria | bacterial / background component | 1,925 accessions (genomes or draft contigs) | 735,746 (65.80%) | accession-level: 0 of 30 sources exact | 554,254 | 43,923 | 182 |

#### Table S13.10: WEurope

Design: 1,118,146 read pairs; age 9 kya; damage: deamSim -damage 0.03,0.25,0.01,0.34 (Briggs-Johnson: nick frequency 0.03, overhang parameter 0.25, double-strand deamination 0.01, single-strand deamination 0.34); delta_s = clamp(0.30 + 0.010 x (age_kya - 5), 0.30, 0.65) for age 9 kya; applied to all fractions (focal, community, bacteria); length: lognormal fragSim -m 20 -M 150 --loc 3.807 --scale 0.35 (design: 20-150 bp, mode about 40 bp); fragment lengths in the FASTQ headers: mean 47.39, median 45, mode 38, 13.7% <= 30 bp; reads 2 x 75 bp (ART HiSeq 2500 profile) with adapter read-through.

Purpose: north-western European early-Holocene panel with heavy shared-genus overlap with Yukon (Betula, Alnus, Salix, Poa, Canis lupus, Ursus) as a species-resolution cross-check, extinct Irish elk as focal host. Context: design description: Western Europe (Ireland/France); early Holocene temperate deciduous forest; 9,000 years BP; metadata site label 'Irish/French early Holocene bog/cave site' (Ireland/France), lat 49.0, lon

-1.0. Community: 49 source taxa: focal host Megaloceros giganteus at 230,000 read pairs (20.6% of the library), 10 other animals, 8 plants and green algae and 30 background bacteria/archaea (735,746 read pairs, 65.8%). Choice: Megaloceros giganteus focal host (author's choice), forest mammals and birds as mitogenomes, trees and heath as chloroplast genomes, plus the shared 30 bacteria. Role: tuning and calibration set (in-sample). Scorer silent-drop list: 3 simulated taxa (Janthinobacterium svalbardense; Paradevosia tibetensis; Raphidiopsis curvispora). Reference-database check (the library's own batch_shared.des): eukaryote source accessions absent from the classification reference database (the taxon is usually still represented by other accessions): Calluna vulgaris ON684578.1 (1,521 bp); Bos primigenius OQ160855.1 (16,337 bp); Sus scrofa domesticus PZ534484.1 (16,730 bp); Ursus arctos OQ318974.1 (16,449 bp). Scoring (final run): 910,977 reads classified, 163,672 unclassified, 7,879 duplicates set aside (0.7% of read pairs; true negatives), 35,618 removed before mapping; all 1,118,146 read pairs are accounted for in the per-taxon table.

##### ***Table S13.11: NZ***

| Taxon | TaxID | Group (family) | Role | Source (accession; type; bp) | Read pairs (%) | Source in ref DB | Exact/near | Ancestor | Wrong |
|---|---|---|---|---|---|---|---|---|---|
| Anomalopteryx didiformis (little bush moa) | 8811 | Metazoa (Emeidae) | focal host | NC_002779.1; mitochondrial genome; 16,716 | 230,000 (21.67%) | yes | 26,866 | 162,592 | 7,040 |
| Agathis australis | 58027 | Viridiplantae (Araucariaceae) | community member (plant) | EU025980.1; plastid marker / spacer (partial sequence); 1,218 | 13,800 (1.30%) | no | 380 | 10,801 | 1 |
| Dacrydium cupressinum | 56890 | Viridiplantae (Podocarpaceae) | community member (plant) | MW470977.1; plastid genome (chloroplast); 131,755 | 13,800 (1.30%) | yes | 3,542 | 8,059 | 36 |
| Metrosideros excelsa (New Zealand Christmas tree) | 62696 | Viridiplantae (Myrtaceae) | community member (plant) | MK138962.1; plastid marker / spacer (partial sequence); 735 | 13,800 (1.30%) | no | 0 | 11,394 | 0 |
| Nothofagus menziesii | 28945 | Viridiplantae (Nothofagaceae) | community member (plant) | MF044990.1; plastid marker / spacer (partial sequence); 1,428 | 13,800 (1.30%) | yes | 125 | 11,658 | 47 |
| Phormium tenax | 51475 | Viridiplantae (Asphodelaceae) | community member (plant) | MW528270.1; plastid genome (chloroplast); 157,154 | 13,800 (1.30%) | no | 1,804 | 8,096 | 199 |
| Podocarpus totara | 56901 | Viridiplantae (Podocarpaceae) | community member (plant) | NC_020361.1; plastid genome (chloroplast); 133,259 | 13,800 (1.30%) | yes | 2,644 | 9,046 | 24 |
| Apteryx australis (Southern brown kiwi) | 8822 | Metazoa (Apterygidae) | community member (animal) | MN356385.1; mitochondrial genome (labelled partial genome); 16,694 | 4,200 (0.40%) | yes | 2,817 | 818 | 8 |
| Gallirallus australis (weka) | 9125 | Metazoa (Rallidae) | community member (animal) | PQ723594.1; mitochondrial genome; 17,969 | 4,200 (0.40%) | yes | 2,144 | 1,529 | 0 |
| Strigops habroptila (Kakapo) | 2489341 | Metazoa (Psittacidae) | community member (animal) | NC_005931.1; mitochondrial genome; 15,599 | 4,200 (0.40%) | yes | 2,592 | 1,099 | 0 |
| Background bacteria and archaea (30 taxa; Table S14) | various | Bacteria | bacterial / background component | 1,925 accessions (genomes or draft contigs) | 735,746 (69.34%) | accession-level: 0 of 30 sources exact | 557,201 | 44,399 | 176 |

**Table S13.11: NZ**

Design: 1,061,146 read pairs; age 0.6 kya; damage: deamSim -damage 0.03,0.25,0.01,0.30 (Briggs-Johnson: nick frequency 0.03, overhang parameter 0.25, double-strand deamination 0.01, single-strand deamination 0.30); delta_s = clamp(0.30 + 0.010 x (age_kya - 5), 0.30, 0.65) for age 0.6 kya; applied to all fractions (focal, community, bacteria); length: lognormal fragSim -m 20 -M 150 --loc 3.807 --scale 0.35 (design: 20-150 bp, mode about 40 bp); fragment lengths in the FASTQ headers: mean 47.5, median 45, mode 38, 13.6% <= 30 bp; reads 2 x 75 bp (ART HiSeq 2500 profile) with adapter read-through.

Purpose: moa/ratite showcase region; out-of-sample test. Context: design description: New Zealand moa-era site; pre-European Holocene temperate rainforest; 600 years BP; metadata site label 'North Island moa subfossil site' (New Zealand), lat -45.0, lon 169.0. Community: 40 source taxa: focal host Anomalopteryx didiformis at 230,000 read pairs (21.7% of the library), 3 other animals, 6 plants and green algae and 30 background bacteria/archaea (735,746 read pairs, 69.3%). Choice: little bush moa (Anomalopteryx didiformis) focal host; candidate taxa without a GenBank mitogenome (Dinornis, Pachyornis, Hieraaetus moorei) were not simulated (fetch log). Role: out-of-sample: not used to set any classifier default or tier threshold (scored after the classifier defaults were fixed; in view when the stacking-related tier rules were designed). Scorer silent-drop list: 3 simulated taxa (Janthinobacterium svalbardense; Paradevosia tibetensis; Raphidiopsis curvispora) had no alignment rows under their truth taxid (Fillet could not resolve the truth taxid during alignment; they were regraded from the final classifications). Reference-database check (the library's own batch_shared.des): eukaryote source accessions absent from the classification reference database (the taxon is usually still represented by other accessions): Agathis australis EU025980.1 (1,218 bp); Metrosideros excelsa MK138962.1 (735 bp); Phormium tenax MW528270.1 (157,154 bp). Scoring (final run): 877,137 reads classified, 143,448 unclassified, 7,256 duplicates set aside (0.7% of read pairs; true negatives), 33,305 removed before mapping; all 1,061,146 read pairs are accounted for in the per-taxon table.

##### ***Table S13.12: EAfrica***

| Taxon | TaxID | Group (family) | Role | Source (accession; type; bp) | Read pairs (%) | Source in ref DB | Exact/near | Ancestor | Wrong |
|---|---|---|---|---|---|---|---|---|---|
| Loxodonta africana (African savanna elephant) | 9785 | Metazoa (Elephantidae) | focal host | NC_000934.1; mitochondrial genome; 16,866 | 230,000 (21.72%) | yes | 43,536 | 148,985 | 138 |
| Adansonia digitata (baobab) | 69109 | Viridiplantae (Malvaceae) | community member (plant) | MT052998.1; plastid genome (chloroplast); 160,068 | 13,800 (1.30%) | yes | 329 | 9,856 | 76 |
| Sorghum bicolor (sorghum) | 4558 | Viridiplantae (Poaceae) | community member (plant) | PP098517.1; plastid genome (chloroplast); 140,814 | 13,800 (1.30%) | yes | 0 | 9,723 | 158 |
| Themeda triandra (kangaroo grass) | 106636 | Viridiplantae (Poaceae) | community member (plant) | NC_035016.1; plastid genome (chloroplast); 138,865 | 13,800 (1.30%) | yes | 0 | 9,827 | 175 |
| Vachellia tortilis subsp. raddiana | 1095369 | Viridiplantae (Fabaceae) | community member (plant) | PZ161428.1; plastid genome (chloroplast); 166,011 | 13,800 (1.30%) | yes | 1,268 | 8,949 | 55 |
| Connochaetes taurinus (brindled gnu) | 9927 | Metazoa (Bovidae) | community member (animal) | NC_020699.1; mitochondrial genome; 16,410 | 4,200 (0.40%) | yes | 1,606 | 2,059 | 3 |
| Crocuta crocuta (spotted hyena) | 9678 | Metazoa (Hyaenidae) | community member (animal) | NC_020670.1; mitochondrial genome; 17,138 | 4,200 (0.40%) | yes | 2,749 | 917 | 1 |
| Equus quagga quagga | 555873 | Metazoa (Equidae) | community member (animal) | NC_044858.1; mitochondrial genome; 16,606 | 4,200 (0.40%) | yes | 1,968 | 1,700 | 1 |
| Giraffa camelopardalis camelopardalis (Nubian giraffe) | 1870831 | Metazoa (Giraffidae) | community member (animal) | OM974096.1; mitochondrial genome; 16,434 | 4,200 (0.40%) | no | 2,569 | 1,089 | 8 |
| Hippopotamus amphibius (hippopotamus) | 9833 | Metazoa (Hippopotamidae) | community member (animal) | NC_000889.1; mitochondrial genome; 16,407 | 4,200 (0.40%) | yes | 2,913 | 771 | 2 |
| Panthera leo (lion) | 9689 | Metazoa (Felidae) | community member (animal) | NC_028302.1; mitochondrial genome; 16,620 | 4,200 (0.40%) | yes | 2,635 | 1,036 | 1 |

| Taxon | TaxID | Group (family) | Role | Source (accession; type; bp) | Read pairs (%) | Source in ref DB | Exact/near | Ancestor | Wrong |
|---|---|---|---|---|---|---|---|---|---|
| Papio anubis (olive baboon) | 9555 | Metazoa (Cercopithecidae) | community member (animal) | OQ538072.1; mitochondrial genome; 16,477 | 4,200 (0.40%) | no | 2,384 | 1,229 | 1 |
| Struthio camelus camelus | 1333622 | Metazoa (Struthionidae) | community member (animal) | PZ593154.1; mitochondrial genome; 16,594 | 4,200 (0.40%) | yes | 3,519 | 135 | 0 |
| Syncerus caffer caffer (Cape buffalo) | 37445 | Metazoa (Bovidae) | community member (animal) | BK062572.1; mitochondrial genome; 16,361 | 4,200 (0.40%) | no | 2,261 | 1,398 | 0 |
| Background bacteria and archaea (30 taxa; Table S14) | various | Bacteria | bacterial / background component | 1,925 accessions (genomes or draft contigs) | 735,746 (69.49%) | accession-level: 0 of 30 sources exact | 556,956 | 44,051 | 194 |

**Table S13.12: EAfrica**

Design: 1,058,746 read pairs; age 4 kya; damage: deamSim -damage 0.03,0.25,0.01,0.30 (Briggs-Johnson: nick frequency 0.03, overhang parameter 0.25, double-strand deamination 0.01, single-strand deamination 0.30); delta_s = clamp(0.30 + 0.010 x (age_kya - 5), 0.30, 0.65) for age 4 kya; applied to all fractions (focal, community, bacteria); length: lognormal fragSim -m 20 -M 150 --loc 3.807 --scale 0.35 (design: 20-150 bp, mode about 40 bp); fragment lengths in the FASTQ headers: mean 47.52, median 45, mode 38, 13.6% <= 30 bp; reads 2 x 75 bp (ART HiSeq 2500 profile) with adapter read-through.

Purpose: East African savanna panel with large mammals and the African elephant as focal host; out-of-sample test. Context: design description: East African savanna; mid-late Holocene grassland/savanna; 4,000 years BP; metadata site label 'East African Rift savanna site' (Kenya/Tanzania), lat -1.0, lon 37.5. Community: 44 source taxa: focal host Loxodonta africana at 230,000 read pairs (21.7% of the library), 9 other animals, 4 plants and green algae and 30 background bacteria/archaea (735,746 read pairs, 69.5%). Choice: Loxodonta africana focal host; savanna mammals and plants (genus Panthera is shared with Patagonia and Yukon as a genus-resolution probe). Role: out-of-sample: not used to set any classifier default or tier threshold (scored after the classifier defaults were fixed; in view when the stacking-related tier rules were designed). Quirks: the Syncerus caffer source BK062572.1 is a TPA_asm record whose species name was initially corrupted in the truth manifest by that tag (fixed 2026-08 before this region was run). Scorer silent-drop list: 3 simulated taxa (Janthinobacterium svalbardense; Paradevosia tibetensis; Raphidiopsis curvispora) had no alignment rows under their truth taxid (Fillet could not resolve the truth taxid during alignment; they were regraded from the final classifications). Reference-database check (the library's own batch_shared.des): eukaryote source accessions absent from the classification reference database (the taxon is usually still represented by other accessions): Giraffa camelopardalis camelopardalis OM974096.1 (16,434 bp); Papio anubis OQ538072.1 (16,477 bp); Syncerus caffer caffer BK062572.1 (16,361 bp). Scoring (final run): 867,231 reads classified, 150,300 unclassified, 7,650 duplicates set aside (0.7% of read pairs; true negatives), 33,565 removed before mapping; all 1,058,746 read pairs are accounted for in the per-taxon table.

##### ***Table S13.13: Marine***

| Taxon | TaxID | Group (family) | Role | Source (accession; type; bp) | Read pairs (%) | Source in ref DB | Exact/near | Ancestor | Wrong |
|---|---|---|---|---|---|---|---|---|---|
| Pusa hispida (ringed seal) | 9718 | Metazoa (Phocidae) | elevated signature taxon (60,000 reads, no single true host) | NC_008433.1; mitochondrial genome; 16,754 | 60,000 (6.68%) | yes | 6,920 | 45,239 | 17 |
| Emiliania huxleyi | 2903 | Eukaryota (Noelaerhabdaceae) | community member (algae) | ON867010.1; mitochondrial genome; 27,215 | 13,800 (1.54%) | no | 0 | 11,176 | 488 |
| Fucus vesiculosus | 49266 | Eukaryota (Fucaceae) | community member (algae) | NC_016735.1; plastid genome (chloroplast); 124,986 | 13,800 (1.54%) | yes | 6,921 | 4,623 | 5 |
| Saccharina latissima | 309358 | Eukaryota (Laminariaceae) | community member (algae) | NC_049039.1; plastid genome (chloroplast); 130,619 | 13,800 (1.54%) | yes | 1,118 | 10,511 | 6 |
| Thalassiosira pseudonana | 35128 | Eukaryota (Thalassiosiraceae) | community member (algae) | NC_008589.1; plastid genome (chloroplast); 128,814 | 13,800 (1.54%) | yes | 6,514 | 5,100 | 5 |
| Zostera marina | 29655 | Viridiplantae (Zosteraceae) | community member (plant) | NC_036014.1; plastid genome (chloroplast); 143,877 | 13,800 (1.54%) | yes | 4,723 | 6,395 | 25 |
| Balaena mysticetus (bowhead whale) | 27602 | Metazoa (Balaenidae) | community member (animal) | NC_005268.1; mitochondrial genome; 16,390 | 4,200 (0.47%) | yes | 1,326 | 2,330 | 8 |
| Calanus finmarchicus | 6837 | Metazoa (Calanidae) | community member (animal) | MG001887.1; mitochondrial genome (labelled partial genome); 17,682 | 4,200 (0.47%) | yes | 3,648 | 29 | 1 |
| Clupea harengus (Atlantic herring) | 7950 | Metazoa (Clupeidae) | community member (animal) | PX070016.1; mitochondrial genome; 16,700 | 4,200 (0.47%) | no | 3,170 | 477 | 0 |
| Gadus morhua (Atlantic cod) | 8049 | Metazoa (Gadidae) | community member (animal) | NC_002081.1; mitochondrial genome; 16,696 | 4,200 (0.47%) | yes | 1,872 | 1,792 | 3 |
| Mallotus villosus (capelin) | 30960 | Metazoa (Salangidae) | community member (animal) | PZ284649.1; mitochondrial genome; 16,629 | 4,200 (0.47%) | yes | 2,716 | 962 | 4 |

| Taxon | TaxID | Group (family) | Role | Source (accession; type; bp) | Read pairs (%) | Source in ref DB | Exact/near | Ancestor | Wrong |
|---|---|---|---|---|---|---|---|---|---|
| Mytilus edulis (blue mussel) | 6550 | Metazoa (Mytilidae) | community member (animal) | MF407668.1; mitochondrial genome; 16,749 | 4,200 (0.47%) | yes | 3,553 | 104 | 0 |
| Odobenus rosmarus rosmarus (Atlantic walrus) | 62698 | Metazoa (Odobenidae) | community member (animal) | NC_004029.2; mitochondrial genome; 16,565 | 4,200 (0.47%) | yes | 2,914 | 761 | 0 |
| Strongylocentrotus droebachiensis (green sea urchin) | 7671 | Metazoa (Strongylocentrotidae) | community member (animal) | NC_009940.1; mitochondrial genome; 15,717 | 4,200 (0.47%) | yes | 2,925 | 718 | 0 |
| Background bacteria and archaea (30 taxa; Table S14) | various | Bacteria | bacterial / background component | 1,925 accessions (genomes or draft contigs) | 735,746 (81.90%) | accession-level: 0 of 30 sources exact | 556,377 | 44,305 | 177 |

**Table S13.13: Marine**

Design: 898,346 read pairs; age 6 kya; damage: deamSim -damage 0.03,0.25,0.01,0.31 (Briggs-Johnson: nick frequency 0.03, overhang parameter 0.25, double-strand deamination 0.01, single-strand deamination 0.31); delta_s = clamp(0.30 + 0.010 x (age_kya - 5), 0.30, 0.65) for age 6 kya; applied to all fractions (focal, community, bacteria); length: lognormal fragSim -m 20 -M 150 --loc 3.807 --scale 0.35 (design: 20-150 bp, mode about 40 bp); fragment lengths in the FASTQ headers: mean 47.51, median 45, mode 38, 13.6% <= 30 bp; reads 2 x 75 bp (ART HiSeq 2500 profile) with adapter read-through.

Purpose: Arctic/North Atlantic shelf-sediment panel testing marine plausibility and non-vascular taxa; out-of-sample library (not used for the final tier recalibration). Context: design description: Arctic/North Atlantic shelf-sediment panel; mid-Holocene marine/coastal shelf; about 6,000 years BP; no site coordinates. Community: 44 source taxa: elevated signature taxon Pusa hispida at 60,000 read pairs (6.7% of the library), 8 other animals, 1 plants and green algae, 4 other eukaryotes (algae, protists) and 30 background bacteria/archaea (735,746 read pairs, 81.9%). Choice: a sediment core has no single true host, so Pusa hispida (ringed seal) is an elevated signature taxon at 60,000 read pairs instead of a 230,000-read host; the other taxa sit at the standard animal (4,200) and plant/algae (13,800) tiers. Role: out-of-sample: classified and scored only after the classifier and the tier rules were frozen (not used for the final tier recalibration). Quirk: the Emiliania huxleyi source ON867010.1 (mitochondrion, 27,215 bp) was dropped by the per-taxon organelle cap of the reference build (the two longest mitogenomes are kept); the Clupea harengus source PX070016.1 is also absent from the database. Scorer silent-drop list: 3 simulated taxa (Janthinobacterium svalbardense; Paradevosia tibetensis; Raphidiopsis curvispora) had no alignment rows under their truth taxid (Fillet could not resolve the truth taxid during alignment; they were regraded from the final classifications). Reference-database check (the library's own batch_shared.des): eukaryote source accessions absent from the classification reference database (the taxon is usually still represented by other accessions): Emiliania huxleyi ON867010.1 (27,215 bp); Clupea harengus PX070016.1 (16,700 bp); bacteria: the exact source accessions were fully present for 0 of 30 sources, and 27 of 30 taxids have at least one other database record. Scoring (final run): 739,958 reads classified, 129,795 unclassified, 562 duplicates set aside (0.1% of read pairs; true negatives), 28,031 removed before mapping; all 898,346 read pairs are accounted for in the per-taxon table.

##### ***Table S13.14: Australia***

| Taxon | TaxID | Group (family) | Role | Source (accession; type; bp) | Read pairs (%) | Source in ref DB | Exact/near | Ancestor | Wrong |
|---|---:|---|---|---|---:|---|---:|---:|---:|
| Vombatus ursinus (common wombat) | 29139 | Metazoa (Vombatidae) | focal host | NC_003322.1; mitochondrial genome; 16,996 | 230,000 (21.23%) | yes | 148,839 | 39,620 | 139 |
| Acacia mearnsii | 139012 | Viridiplantae (Fabaceae) | community member (plant) | ON881709.1; plastid genome (chloroplast); 166,877 | 13,800 (1.27%) | no | 0 | 9,880 | 456 |
| Allocasuarina thalassoscopica | 228148 | Viridiplantae (Casuarinaceae) | community member (plant) | ON594415.1; plastid marker / spacer (partial sequence); 444 | 13,800 (1.27%) | no | 0 | 2,429 | 4,696 |
| Banksia serrata | 199795 | Viridiplantae (Proteaceae) | community member (plant) | EU642656.1; plastid marker / spacer (partial sequence); 2,178 | 13,800 (1.27%) | no | 0 | 9,749 | 716 |
| Callitris rhomboidea | 13383 | Viridiplantae (Cupressaceae) | community member (plant) | NC_034940.1; plastid genome (chloroplast); 121,117 | 13,800 (1.27%) | yes | 6,011 | 5,338 | 37 |
| Eucalyptus regnans | 87681 | Viridiplantae (Myrtaceae) | community member (plant) | NC_022386.1; plastid genome (chloroplast); 160,031 | 13,800 (1.27%) | yes | 556 | 9,837 | 99 |
| Nothofagus moorei | 28946 | Viridiplantae (Nothofagaceae) | community member (plant) | MF044991.1; plastid marker / spacer (partial sequence); 1,428 | 13,800 (1.27%) | yes | 71 | 11,498 | 49 |
| Xanthorrhoea preissii | 470286 | Viridiplantae (Asphodelaceae) | community member (plant) | NC_035996.1; plastid genome (chloroplast); 158,116 | 13,800 (1.27%) | yes | 1,304 | 8,487 | 342 |
| Dromaius novaehollandiae (emu) | 8790 | Metazoa (Dromaiidae) | community member (animal) | NC_002784.1; mitochondrial genome; 16,711 | 4,200 (0.39%) | yes | 3,346 | 163 | 3 |
| Macropus giganteus (eastern gray kangaroo) | 9317 | Metazoa (Macropodidae) | community member (animal) | KY996502.1; mitochondrial genome; 16,885 | 4,200 (0.39%) | yes | 1,986 | 1,553 | 1 |
| Osphranter rufus (red kangaroo) | 9321 | Metazoa (Macropodidae) | community member (animal) | KY996501.1; mitochondrial genome; 17,014 | 4,200 (0.39%) | yes | 1,719 | 1,807 | 6 |

| Taxon | TaxID | Group (family) | Role | Source (accession; type; bp) | Read pairs (%) | Source in ref DB | Exact/near | Ancestor | Wrong |
| --- | --- | --- | --- | --- | --- | --- | --- | --- | --- |
| Sarcophilus harrisii (Tasmanian devil) | 9305 | Metazoa (Dasyuridae) | community member (animal) | NC_018788.1; mitochondrial genome; 17,117 | 4,200 (0.39%) | yes | 3,019 | 507 | 0 |
| Thylacinus cynocephalus (Tasmanian wolf) | 9275 | Metazoa (Thylacinidae) | community member (animal) | PP155469.1; mitochondrial genome; 17,411 | 4,200 (0.39%) | yes | 2,958 | 544 | 0 |
| Background bacteria and archaea (30 taxa; Table S14) | various | Bacteria | bacterial / background component | 1,925 accessions (genomes or draft contigs) | 735,746 (67.91%) | accession-level: 0 of 30 sources exact | 534,824 | 40,613 | 227 |

**Table S13.14: Australia**

Design: 1,083,346 read pairs; age 45 kya; damage: deamSim -damage 0.03,0.25,0.01,0.65 (Briggs-Johnson: nick frequency 0.03, overhang parameter 0.25, double-strand deamination 0.01, single-strand deamination 0.65); delta_s = clamp(0.30 + 0.010 x (age_kya - 5), 0.30, 0.65) for age 45 kya; applied to all fractions (focal, community, bacteria); length: lognormal fragSim -m 20 -M 150 --loc 3.807 --scale 0.35 (design: 20-150 bp, mode about 40 bp); fragment lengths in the FASTQ headers: mean 47.51, median 45, mode 38, 13.6% <= 30 bp; reads 2 x 75 bp (ART HiSeq 2500 profile) with adapter read-through.

Purpose: Late Pleistocene Australian megafauna-window panel (oldest age, strongest damage) with marsupials and sclerophyll plants; out-of-sample library (not used for the final tier recalibration). Context: design description: Australian megafauna site; Late Pleistocene extinction window, sclerophyll woodland; 45,000 years BP; metadata site label 'Naracoorte/Cuddie Springs-type site' (Australia), lat -36.0, lon 140.5. Community: 43 source taxa: focal host Vombatus ursinus at 230,000 read pairs (21.2% of the library), 5 other animals, 7 plants and green algae and 30 background bacteria/archaea (735,746 read pairs, 67.9%). Choice: common wombat (Vombatus ursinus) as focal host because Diprotodon, Thylacoleo and Genyornis have no GenBank mitogenome (fetch log). Role: out-of-sample: classified and scored only after the classifier and the tier rules were frozen (not used for the final tier recalibration). Quirks: the Allocasuarina thalassoscopica source ON594415.1 is a 444 bp trnH-psbA spacer simulated at the plant tier of 13,800 read pairs, so it is covered extremely deeply; it is absent from the database (psbA-trnH spacers fall into a zero-cap barcode tier of the reference build). The Acacia mearnsii plastome source ON881709.1 (166,877 bp) was fetched live from Entrez and is not in the NT snapshot used for the database. Banksia serrata EU642656.1 (2,178 bp) is also absent. Scorer silent-drop list: 3 simulated taxa (Janthinobacterium svalbardense; Paradevosia tibetensis; Raphidiopsis curvispora) had no alignment rows under their truth taxid (Fillet could not resolve the truth taxid during alignment; they were regraded from the final classifications). Reference-database check (the library's own batch_shared.des): eukaryote source accessions absent from the classification reference database (the taxon is usually still represented by other accessions): Acacia mearnsii ON881709.1 (166,877 bp); Allocasuarina thalassoscopica ON594415.1 (444 bp); Banksia serrata EU642656.1 (2,178 bp); bacteria: the exact source accessions were fully present for 0 of 30 sources, and 27 of 30 taxids have at least one other database record. Scoring (final run): 853,429 reads classified, 189,641 unclassified, 5,480 duplicates set aside (0.5% of read pairs; true negatives), 34,796 removed before mapping; all 1,083,346 read pairs are accounted for in the per-taxon table.

#### *Table S14. The shared background of 30 bacteria*

| Taxon | TaxID | Phylum (family) | Source type | Source accessions | Source length (bp) | Regional libraries | Yukon_varlen | Yukon_up_bac_euk | Yukon_up_bac_euk_damage | Yukon_up_bac | Yukon_up_bac_damage | Source accession in ref DB |
| --- | ---: | --- | --- | ---: | ---: | ---: | ---: | ---: | ---: | ---: | ---: | --- |
| Lactiplantibacillus pentosus | 1589 | Bacillota (Lactobacillaceae) | bacterial genome (chromosome) | 4 | 3,702,061 | 353,564 | 353,564 | 352,600 | 353,564 | 440,968 | 441,513 | no |
| Richelia sinica | 1357545 | Cyanobacteriota (Nostocaceae) | bacterial genome (chromosome) | 1 | 5,729,487 | 81,074 | 81,074 | 80,793 | 81,074 | 101,349 | 101,603 | no |
| Bacillus amyloliquefaciens | 1390 | Bacillota (Bacillaceae) | bacterial genome (chromosome) | 1 | 3,957,624 | 66,419 | 66,463 | 66,764 | 66,462 | 82,964 | 82,939 | no |
| Xanthomonas albilineans | 29447 | Pseudomonadota (Lysobacteraceae) | bacterial genome (chromosome) | 1 | 3,785,042 | 21,983 | 21,983 | 22,533 | 21,983 | 28,003 | 27,807 | no |
| Janthinobacterium svalbardense | 368607 | Pseudomonadota (Oxalobacteraceae) | bacterial metagenome-assembled genome (draft contigs) | 420 | 5,929,405 | 14,694 | 14,694 | 14,525 | 14,694 | 18,436 | 18,368 | no |
| Streptomyces sp. T12 | 477697 | Actinomycetota (Streptomycetaceae) | bacterial genome (chromosome) | 3 | 11,483,874 | 14,657 | 14,657 | 14,844 | 14,657 | 18,356 | 18,428 | no |
| Candidatus Pseudothioglobus singularis | 1427364 | Pseudomonadota (Candidatus Pseudothioglobaceae) | bacterial metagenome-assembled genome (draft contigs) | 50 | 863,517 | 14,604 | 14,604 | 14,793 | 14,604 | 18,474 | 18,066 | no |
| Novosphingobium sp. P6W | 1609758 | Pseudomonadota (Sphingomonadaceae) | bacterial genome (chromosome) | 4 | 6,606,532 | 7,555 | 7,555 | 7,321 | 7,555 | 9,054 | 9,146 | no |
| Leptothermofonsia sichuanensis | 2917832 | Cyanobacteriota (Leptolyngbyaceae) | bacterial genome (chromosome) | 1 | 6,426,061 | 7,534 | 7,534 | 7,493 | 7,534 | 9,165 | 9,229 | no |
| Arthrobacter sunyaminii | 2816859 | Actinomycetota (Micrococcaceae) | bacterial genome (chromosome) | 1 | 3,914,265 | 7,452 | 7,452 | 7,439 | 7,452 | 9,223 | 9,153 | no |
| Thalassobaculum sp. OXR-137 | 3100173 | Pseudomonadota (Thalassobaculaceae) | bacterial genome (chromosome) | 3 | 5,646,840 | 7,424 | 7,424 | 7,266 | 7,424 | 9,232 | 9,108 | no |
| Serinicoccus marinus | 247333 | Actinomycetota (Ornithinimicrobiaceae) | bacterial draft genome (WGS contigs) | 19 | 3,372,668 | 7,416 | 7,416 | 7,477 | 7,416 | 9,103 | 9,106 | no |
| Muribaculum intestinale | 1796646 | Bacteroidota (Muribaculaceae) | bacterial metagenome-assembled genome (draft contigs) | 83 | 2,788,026 | 7,383 | 7,383 | 7,536 | 7,383 | 9,218 | 9,295 | no |

| Taxon | TaxID | Phylum (family) | Source type | Source accessions | Source length (bp) | Regional libraries | Yukon_varlen | Yukon_up_bac_euk | Yukon_up_bac_euk_damage | Yukon_up_bac | Yukon_up_bac_damage | Source accession in ref DB |
|---|---:|---|---|---:|---:|---:|---:|---:|---:|---:|---:|---|
| Fibrobacter succinogenes | 833 | Fibrobacterota (Fibrobacteraceae) | bacterial metagenome-assembled genome (draft contigs) | 780 | 3,409,458 | 7,333 | 7,333 | 7,273 | 7,333 | 9,263 | 9,255 | no |
| Paradevosia tibetensis | 1447062 | Pseudomonadota (Devosiaceae) | bacterial draft genome (WGS contigs) | 3 | 4,425,532 | 7,330 | 7,330 | 7,467 | 7,330 | 9,196 | 8,913 | no |
| Pseudomonas sp. F3-2 | 3141539 | Pseudomonadota (Pseudomonadaceae) | bacterial genome (chromosome) | 1 | 6,004,892 | 7,328 | 7,328 | 7,347 | 7,328 | 9,055 | 9,248 | no |
| Arthrobacter alpinus | 656366 | Actinomycetota (Micrococcaceae) | bacterial draft genome (WGS contigs) | 2 | 4,424,046 | 7,327 | 7,327 | 7,284 | 7,327 | 9,158 | 9,321 | no |
| Pseudomonas sp. MAG733B | 3122079 | Pseudomonadota (Pseudomonadaceae) | bacterial genome (chromosome) | 1 | 6,652,015 | 7,322 | 7,322 | 7,224 | 7,322 | 9,318 | 9,198 | no |
| Devosia algicola | 3026418 | Pseudomonadota (Devosiaceae) | bacterial genome (chromosome) | 1 | 3,600,470 | 7,319 | 7,319 | 7,414 | 7,319 | 9,125 | 9,160 | no |
| Arthrobacter jiangjiafuii | 2817475 | Actinomycetota (Micrococcaceae) | bacterial genome (chromosome) | 1 | 3,593,579 | 7,314 | 7,314 | 7,382 | 7,314 | 9,125 | 9,279 | no |
| Mycolicibacterium fortuitum | 1766 | Actinomycetota (Mycobacteriaceae) | bacterial genome (chromosome) | 1 | 6,336,487 | 7,311 | 7,311 | 7,419 | 7,311 | 9,232 | 9,227 | no |
| Raphidiopsis curvispora | 747548 | Cyanobacteriota (Aphanizomenonaceae) | bacterial genome (chromosome) | 2 | 4,057,210 | 7,306 | 7,306 | 7,406 | 7,306 | 9,226 | 9,197 | no |
| Pseudomonas sp. FP2196 | 2954086 | Pseudomonadota (Pseudomonadaceae) | bacterial genome (chromosome) | 1 | 6,237,476 | 7,304 | 7,304 | 7,409 | 7,304 | 9,193 | 9,213 | no |
| Mycolicibacterium arabiense | 1286181 | Actinomycetota (Mycobacteriaceae) | bacterial draft genome (WGS contigs) | 36 | 6,406,347 | 7,299 | 7,299 | 7,273 | 7,299 | 9,210 | 9,058 | no |
| Stenotrophomonas maltophilia | 40324 | Pseudomonadota (Lysobacteraceae) | bacterial genome (chromosome) | 1 | 4,718,802 | 7,293 | 7,293 | 7,387 | 7,293 | 9,269 | 9,072 | no |
| Allocoleopsis franciscana | 2886352 | Cyanobacteriota (Coleofasciculaceae) | bacterial genome (chromosome) | 9 | 7,966,510 | 7,280 | 7,236 | 7,339 | 7,237 | 9,022 | 9,249 | no |

| Taxon | TaxID | Phylum (family) | Source type | Source accessions | Source length (bp) | Regional libraries | Yukon_varlen | Yukon_up_bac_euk | Yukon_up_bac_euk_damage | Yukon_up_bac | Yukon_up_bac_damage | Source accession in ref DB |
|---|---|---|---|---|---|---|---|---|---|---|---|---|
| uncultured Brevundimonas sp. | 213418 | Pseudomonadota (Caulobacteraceae) | bacterial metagenome-assembled genome (draft contigs) | 220 | 2,540,475 | 7,259 | 7,259 | 7,430 | 7,259 | 9,270 | 9,148 | no |
| Pseudomonas vancouverensis | 95300 | Pseudomonadota (Pseudomonadaceae) | bacterial draft genome (WGS contigs) | 214 | 6,492,809 | 7,256 | 7,256 | 7,271 | 7,256 | 9,349 | 9,206 | no |
| Proteus mirabilis | 584 | Pseudomonadota (Morganellaceae) | bacterial genome (chromosome) | 1 | 4,045,184 | 7,237 | 7,237 | 7,268 | 7,237 | 9,210 | 9,337 | no |
| Pseudomonas granadensis | 1421430 | Pseudomonadota (Pseudomonadaceae) | bacterial draft genome (WGS contigs) | 60 | 6,003,500 | 7,169 | 7,169 | 7,371 | 7,169 | 9,234 | 9,158 | no |

**Table S14. The shared background of 30 bacteria**

The same 30 genomes (complete chromosomes, draft WGS contigs or metagenome-assembled genomes) form the background of every library that contains bacteria. Read counts per genome are identical in the seven regional libraries (Patagonia, Ontario, WEurope, NZ, EAfrica, Marine, Australia; identical = True by check); the Yukon libraries were drawn independently, so their counts differ slightly (Yukon_up_bac_euk, Yukon_up_bac_euk_damage, Yukon_varlen) or substantially (Yukon_up_bac and Yukon_up_bac_damage, where the bacteria fill the 920,000 pairs not assigned to the focal host). Ontario additionally carries 7 soil microbes (its own table above). Source accessions = number of contigs/accessions in the source FASTA (all contigs of the assembly). The 44 read pairs of contig NC_019761.1 counted under Bacillus amyloliquefaciens in the Yukon truth manifest belong to Allocoleopsis franciscana in the design (counts here follow the manifest).

### S3. Comparison methods

#### *S3.1 BLASTn and megablast pathways run for this study*

Two standard nf-core/eager (v2.4.7) → BLAST+ → MEGAN (v7.0.9) workflows were run against NCBI nt (2026-06-11; session eager_blast_megan_comparison_20261005_190148) using strict LCA settings from prior studies (Murchie, Kuch, et al., 2021; Murchie, Monteath, et al., 2021; Murchie, Cocker, et al., 2026; Table S15):

| Step | Parameters |
| --- | --- |
| Preprocessing and mapping | nf-core/eager 2.4.7; reads mapped (bwa aln) to a regional organelle reference panel |
| Pathway A (BLASTn) | mapped-only, Picard-deduplicated reads, at least 24 bp, converted to FASTA; exact-string deduplication |
| Pathway B (megablast) | full mapped plus unmapped BAM; at least 24 bp, adapter-remnant filter, exact-string deduplication |
| Search | BLAST+ against NCBI nt snapshot 2026-06-11 (older than Fillet's 2026-07-20) |
| LCA | MEGAN 7.0.9 `blast2rma` with `-mpi 96 -mrc 98 -mrl 28 -ms 50 -me 1e-7 -top 15`; minimum support 3 (A) or 10 (B); `-mrc 98` |
| Calls | `rma2info -r2c Taxonomy` per read |

The LCA parameters were set following prior studies (Murchie, Kuch, et al., 2021; Murchie, Monteath, et al., 2021; Murchie, Cocker, et al., 2026) and are intentionally strict, to remove false positives. The settings are consistent within each stream. Only reads mapped to the regional organelle panel reach BLAST in pathway A, so bacteria are out of scope by construction (scored as TN, out of scope). Pathway B searches the full read set against full nt.

**Settings across the streams.** The settings are consistent within each stream (the BLASTn settings used previously are the same as those used now), with minor differences between the blastn and megablast streams (BLASTn and megablast: top 15%, minimum score 50, maximum E-value 1e-7, minimum support 3 and 10; the archived MALT run: top 15%, minimum score 50, maximum expected 1e-8, minimum support 5; aMeta MALT: workflow defaults; all recorded in Supplementary Table S15).

#### *S3.2 Archived tests of Murchie, Cocker, et al., 2026, Yukon libraries only*

Archived Yukon outputs from Murchie, Cocker, et al. (2026)—generated earlier with distinct preprocessing and database snapshots—were re-graded under the current descendant-aware rules (Table S15). Re-grading shifted only aMeta + KrakenUniq (TAS-FN 0.629 -> 0.634) and MALT (+0.00004), while Holi remains a conformed range (S4). Archived runs lack comparable resource logs and are excluded from compute benchmarks (S5.6). They are labelled "2026a" and are planned to be replaced by reruns. Table S15 describes them together with the MEGAN-based streams of S3.1.

**Table S15.** Comparison methods and recorded LCA settings. Top percent, minimum score, maximum e-value and minimum support are those of the MEGAN or MALT assignment step as recorded; no stream was rerun for this study.

| Method (label) | Tool and version | Database | Key parameters | LCA settings (top percent / min score / max e-value / min support) | Caveat |
|---|---|---|---|---|---|
| Eager+BLASTn (this study) | nf-core/eager 2.4.7, BLAST+, MEGAN 7.0.9 | NCBI nt 2026-06-11 | S3.1, pathway A | 15 / 50 / 1e-7 / 3 | organelle-mapped reads only; bacteria out of scope |
| Eager+megablast (this study) | as above | NCBI nt 2026-06-11 | S3.1, pathway B | 15 / 50 / 1e-7 / 10 | full read set |
| Eager+Kraken2 (2026a) | nf-core/eager 2.4.7 (bwa host removal against GRCh38, bbduk entropy 0.7), Kraken 2.1.2 | RefSeq mitochondrion database (organelle only) | defaults | not MEGAN | no deduplication; bacteria out of scope |
| MALT (2026a) | MALT 0.6.2 (BlastN mode); prinseq dedup and dust | custom organelle database (104,418 sequences, built 2024-10-29) | maxExp 1e-8, topPercent 15, minSupport 5, minBitScore 50, percent-identity filter off | 15 / 50 / 1e-8 / 5 | organelle only; the 2025-03 run is used |
| aMeta KrakenUniq (2026a) | aMeta workflow | full-nt KrakenUniq database | workflow defaults | not MEGAN | no deduplication; pseudo-taxids translated with L.N.'s table |
| aMeta MALT (2026a) | aMeta workflow | nt-derived MALT database | workflow defaults | workflow defaults | no deduplication |
| BLASTn, older nt snapshot | BLASTn (500 hits), MEGAN | NCBI nt 2024-04-09 (date from the file-name tag) | mapped, at least 24 bp, adapter-filtered unique reads | as the BLASTn stream above, as recorded by the authors; numeric values not recovered from the archived run files | scored separately from the new run, on all six Yukon libraries (main-text Figs 6 and 7, Table S16); part of the archived tests of Murchie, Cocker, et al., 2026 (2026a) |
| Holi (2026a) | Bowtie2 competitive mapping (-k 1000); metaDMG-cpp 0.38 (LCA, minimum similarity 0.95) | custom reference databases including bacteria, taxonomy 2025-02-27 | | LCA by metaDMG | per-taxon counts only (S4); Pedersen et al. 2021, 2026 (as cited in the main text) |

##### *S3.3 Labelling rules*

Across all tables and figures: "this study" denotes Fillet (nt 2026-07-20) and the new BLASTn/megablast runs (nt 2026-06-11); "2026a" denotes archived Murchie, Cocker, et al. (2026) runs (Eager+Kraken2, MALT, aMeta KrakenUniq, aMeta MALT, Holi, and older nt 2024-04-09 BLASTn). The two BLASTn runs are never pooled: main-text Fig. 3 plots the archived 2024-04-09 run (which covers all four pooled Yukon libraries), while per-library Supplementary Figs. S4–S17 display nt 2026-06-11 where available (S4, S7, S9, S10, S11) and nt 2024-04-09 for Yukon_up_damage (S8) and Yukon_up_bac_euk_damage (S12); Supplementary Fig. S2 compares both BLASTn runs across their four shared libraries.

#### S4. Holi per-taxon conformation and limitations

Holi (Pedersen et al. 2021; release 2026) output exists in the archived runs only as per-node cumulative counts (metaDMG node table: every node including ancestors, with N_reads and lineage); per-read assignments are not recoverable. Holi is therefore represented by an approximate conformation of its per-taxon counts onto the original input of each library, and it is never shown as a single estimate.

1. Cumulative counts are converted to exclusive counts E_T = cum_T − sum of the children's cum, clamped at 0 (clamped mass 4-18% of the root count; children can sum to more than their parent, indicating multiple counting).
2. *Exact credit.* For each true taxon t, A_t = sum of E over t and the nodes below it; min(A_t, n_t) is credited as TP_exact.
3. *Correct ancestors.* Remaining true mass is matched with E at ancestor nodes of t, deepest first, proportionally; these are graded by the standard categorisation (near_TP or pTP by rank).
4. *Unmatched pool X* (species-level excess, ancestor leftovers, sister or unrelated nodes) is treated in three variants. Optimistic: if the total H = sum E exceeds N, the entire pool X is regarded as counting inflation (neither FP nor placed); if H is at most N the pool is used as in the neutral variant. Neutral: X is transported onto the still-unmatched true reads, closest clade first (by LCA depth) and graded per (true taxon, node) pair; total FP is capped by the unmatched true mass; leftover X is over-count, not placed. Pessimistic: all counts are first divided by lambda = H/N (when H > N) and then treated as neutral, which penalises correct counts too.
5. True reads left unmatched are unclassified (missed, duplicate-removed or lost; not separable). Largest-remainder rounding makes every library sum to N. No TN or DROPPED_PREMAP is assigned: Holi's databases include bacteria (no scope TN) and preparation losses cannot be separated from misses.

*Limitations.* Total Holi counts H equal 0.5–0.6 N in single-taxon libraries (where variants coincide) but reach 3–12 N in bacteria-bearing libraries (8.3 N in Yukon_up_bac, 12.0 N in Yukon_up_bac_euk, 6.9 N pooled), meaning over-counting dominates and read-level fate cannot be uniquely recovered. Additionally, Holi did not deduplicate the ~92% PCR duplicates in single-taxon libraries, inflating FP (49% of N). Across the six pooled Yukon libraries, Holi’s conformed TAS-FN spans 0.205 / 0.756 / 0.789 (pessimistic / neutral / optimistic) with FP of classified counts at 64.9% / 30.6% / 20.9%. Supplementary Figure S1 shows the per-taxon comparison (a), the three variants (b) and the per-species simulated versus reported counts (c).

### S5. Supplementary results

All values come from single deterministic runs, so no confidence intervals are given (a bootstrap over true taxa is planned; S7). Column abbreviations in Table S16: TAS, over classified reads; TAS-FN, duplicates-excluded headline form; FP cls and FP uniq, false-positive percentage of classified reads and of unique input; Ex+near, exact plus near calls as a percentage of unique input (correct to genus or better); Class., classified reads as a percentage of unique input.

#### *S5.1 Headline metrics*

Table S16 gives the headline metrics of the final Fillet run for every library and pool, and of each comparison method wherever it was run. Comparison methods exist only for the Yukon libraries (BLASTn and megablast also for Patagonia); none was run on NZ, EAfrica, Marine or Australia. All methods were scored with the same descendant-aware scorer and the same unique-input denominators, so calls below the true taxon are not penalised (S2.4). BLASTn is reported separately for the run of this study (nt 2026-06-11) and the archived run (nt 2024-04-09); the two are never pooled (S3.3), and where a comparison needs the same libraries the Fillet rows are repeated over that set. For the three methods that do not de-duplicate (Eager+Kraken2, aMeta KrakenUniq, aMeta MALT), the false-discovery proportion is over all classified copies, with the value over unique reads in parentheses.

The archived 2026a calls were regraded with the final scorer. Only aMeta KrakenUniq moved (pooled six-library TAS 0.824 to 0.828 and TAS-FN 0.629 to 0.634, because 0.2% of its reads are calls below the true taxon); MALT changed by +0.00004, and Eager+Kraken2 and aMeta MALT did not change. False-discovery percentages, classified shares and genus-or-better shares do not depend on the descendant rule. Holi remains a conformed per-taxon range (S4). The non-bacterial false-discovery proportion of Fillet was 0.14% in the nine calibration libraries and 1.31% outside them (1.70% in Marine and Australia, which were outside the final tier recalibration).

Table S16. Headline metrics of Fillet and the comparison methods (duplicates are true negatives; other losses count as lost). Bacterial and non-bacterial rows use the unique input U of the subset as denominator; n/c, not computed.

| Set (N) | Method | TAS | TAS-FN | FP cls % | FP uniq % | Ex+near % | Class. % |
| --- | --- | ---: | ---: | ---: | ---: | ---: | ---: |
| All 14 libraries (15,397,922) | Fillet | 0.913 | 0.783 | 0.187 | 0.160 | 67.6 | 85.8 |
| 14 libraries, bacterial reads (U 9,206,040; unique input) | Fillet | 0.934 | 0.799 | 0.025 | n/c | 79.3 | 85.6 |
| 14 libraries, non-bacterial reads (U 3,471,294; unique input) | Fillet | 0.857 | 0.739 | 0.61 | n/c | 36.5 | 86.3 |
| 12 libraries without Yukon_up and Yukon_up_damage (13,097,922) | Fillet | 0.913 | 0.781 | 0.192 | 0.165 | 68.0 | 85.5 |
| Like-for-like, four libraries (4,551,346) | Fillet | 0.921 | 0.825 | 0.025 | 0.022 | 77.2 | 89.6 |
| | megablast (this study) | 0.924 | 0.707 | 0.270 | 0.207 | 64.4 | |
| | BLASTn + MEGAN (this study, nt 2026-06-11) | 0.694 | 0.094 | 0.310 | 0.032 | 1.5 | 13.4 |
| Like-for-like, non-bacterial reads (1,975,600) | Fillet | 0.878 | 0.764 | 0.069 | 0.060 | 49.0 | 87.0 |
| | megablast (this study) | 0.827 | 0.550 | 0.857 | 0.488 | 25.4 | |
| | BLASTn + MEGAN (this study, nt 2026-06-11) | 0.700 | 0.506 | 0.291 | 0.167 | 8.2 | 72.0 |
| Five libraries of the BLASTn run of this study (Patagonia, Yukon_up, _bac, _bac_damage, _bac_euk; 5,701,346) | Fillet | 0.911 | 0.823 | 0.022 | 0.020 | 76.4 | 90.4 |
| | BLASTn + MEGAN (this study, nt 2026-06-11) | 0.677 | 0.107 | 0.167 | 0.026 | 1.6 | 15.5 |
| Yukon, six libraries pooled (6,900,000) | Fillet | 0.906 | 0.850 | 0.030 | 0.029 | 76.7 | 93.8 |
| | aMeta KrakenUniq (2026a) | 0.828 | 0.634 | 24.6 (31.9) | 24.8 | 41.9 | |
| | aMeta MALT (2026a) | 0.858 | 0.483 | 18.2 (7.7) | 4.4 | 23.1 | |
| | MALT (2026a) | 0.893 | 0.161 | 0.29 | 0.055 | 9.5 | |
| | Eager+Kraken2 (2026a) | 0.936 | 0.155 | 2.28 (8.2) | 1.45 | 11.7 | |
| | BLASTn + MEGAN † (older nt 2024-04-09; 2026a) | 0.758 | 0.078 | 0.042 | 0.004 | 2.8 | 10.3 |
| | Holi (2026a, approximate) | n/a | 0.205-0.789 | 20.9-64.9 | n/a | n/a | |
| Yukon, four libraries of the BLASTn run of this study (Yukon_up, _bac, _bac_damage, _bac_euk; 4,600,000) | Fillet | 0.910 | 0.852 | 0.010 | 0.010 | 80.2 | 93.7 |
| | BLASTn + MEGAN (this study, nt 2026-06-11) | 0.665 | 0.096 | 0.029 | 0.002 | 1.1 | 14.1 |

| Set (N) | Method | TAS | TAS-FN | FP cls % | FP uniq % | Ex+near % | Class. % |
|---|---|---|---|---|---|---|---|
| | BLASTn + MEGAN † (older nt 2024-04-09; 2026a), same four libraries | 0.762 | 0.058 | 0.039 | 0.003 | 2.1 | 7.6 |
| Yukon, non-bacterial reads (3,587,906) | Fillet | 0.828 | 0.776 | 0.088 | 0.082 | 41.2 | 93.7 |
| | aMeta KrakenUniq (2026a) | 0.837 | 0.707 | 12.2 | 8.2 | 41.4 | |
| | aMeta MALT (2026a) | 0.877 | 0.298 | 50.6 | 10.5 | 13.9 | |
| | MALT (2026a) | 0.895 | 0.718 | 0.11 | 0.092 | 42.4 | |
| | Eager+Kraken2 (2026a) | 0.937 | 0.694 | 2.20 | 6.2 | 52.2 | |
| | BLASTn + MEGAN † (older nt 2024-04-09; 2026a) | 0.761 | 0.346 | 0.031 | 0.014 | 12.5 | 45.5 |
| Yukon, four libraries of the BLASTn run of this study, non-bacterial reads (2,023,652) | Fillet | 0.815 | 0.754 | 0.008 | 0.008 | 40.9 | 92.5 |
| | BLASTn + MEGAN (this study, nt 2026-06-11) | 0.669 | 0.642 | 0.013 | 0.007 | 7.5 | 94.1 |
| | BLASTn + MEGAN † (older nt 2024-04-09; 2026a), same four libraries | 0.766 | 0.386 | 0.022 | 0.011 | 14.1 | 50.4 |
| Patagonia (1,101,346) | Fillet | 0.913 | 0.744 | 0.059 | 0.048 | 66.1 | 81.4 |
| | megablast (this study) | 0.901 | 0.496 | 0.517 | 0.287 | 41.1 | |
| | BLASTn + MEGAN (this study, nt 2026-06-11) | 0.699 | 0.138 | 0.438 | 0.090 | 3.0 | 19.5 |
| Ontario (1,026,846) | Fillet | 0.930 | 0.767 | 0.048 | 0.039 | 74.5 | 82.5 |
| WEurope (1,118,146) | Fillet | 0.902 | 0.740 | 0.067 | 0.055 | 55.7 | 82.1 |
| Yukon_up (1,150,000) | Fillet | 0.888 | 0.804 | 0.000 | 0.000 | 50.5 | 90.6 |
| Yukon_up_damage (1,150,000) | Fillet | 0.890 | 0.855 | 0.000 | 0.000 | 50.5 | 96.1 |
| Yukon_up_bac (1,150,000) | Fillet | 0.922 | 0.867 | 0.007 | 0.006 | 85.4 | 94.0 |
| Yukon_up_bac_damage (1,150,000) | Fillet | 0.929 | 0.875 | 0.012 | 0.011 | 84.0 | 94.2 |
| Yukon_up_bac_euk (1,150,000) | Fillet | 0.879 | 0.819 | 0.013 | 0.012 | 73.8 | 93.1 |
| Yukon_up_bac_euk_damage (1,150,000) | Fillet | 0.899 | 0.842 | 0.099 | 0.093 | 72.6 | 93.7 |
| Yukon_varlen (1,150,000) | Fillet | 0.903 | 0.731 | 0.187 | 0.151 | 60.1 | 81.0 |
| NZ (1,061,146) | Fillet | 0.918 | 0.764 | 0.859 | 0.715 | 56.9 | 83.2 |
| EAfrica (1,058,746) | Fillet | 0.919 | 0.758 | 0.094 | 0.077 | 59.4 | 82.5 |
| Marine (898,346) | Fillet | 0.925 | 0.762 | 0.100 | 0.082 | 67.4 | 82.4 |
| Australia (1,083,346) | Fillet | 0.925 | 0.732 | 0.793 | 0.628 | 65.4 | 79.2 |

Notes to Table S16. (1) Yukon_up and Yukon_up_damage are mostly exact duplicates of one taxon (about 92% and 79% of read pairs), so TAS-FN is high for any method that classifies the surviving copies. On these two libraries Eager+Kraken2 has a higher TAS-FN than Fillet (0.889 vs 0.804 on Yukon_up; 0.872 vs 0.855 on Yukon_up_damage), with 0.08% and 0.77% false-positive reads where Fillet had none. (2) Eager+BLASTn scores about 0 on bacteria by construction (bacterial reads are out-of-scope TN). Megablast searched all reads, so its bacterial value is a real comparison. (3) On unique reads, TAS is 0.879 for Eager+Kraken2, 0.815 for aMeta KrakenUniq, 0.844 for MALT and 0.850 for aMeta MALT. Negative bacterial TAS values for Eager+Kraken2 and MALT come from the very few bacterial reads these organelle-only tools classify (2,694 and 1,439 reads), all of them false. (4) On non-bacterial reads many correct Fillet calls stop at ancestor ranks, so Ex+near is lower than TAS suggests. (5) The six-library Yukon rows use the archived BLASTn run, because the run of this study covers four Yukon libraries (four-library blocks). (6) Megablast subsets (TAS / TAS-FN): like-for-like four libraries, bacterial 0.939 / 0.742 and non-bacterial 0.827 / 0.550. Three Yukon libraries (Yukon_up, Yukon_up_bac, Yukon_up_bac_damage): bacterial TAS-FN 0.841, non-bacterial 0.646. Five libraries including Yukon_varlen: bacterial 0.683, non-bacterial 0.519. (7) Regional TAS-FN: Australia 0.732, WEurope 0.740, Patagonia 0.744, EAfrica 0.758, Marine 0.762, NZ 0.764, Ontario 0.767. Australia, scored after all rules were frozen, was lowest (79.2% classified) and had the second-highest false-discovery proportion. Its plants were weak (exact plus near 8.3% of plant reads, TAS-FN 0.537, mostly ancestor calls); mammals reached 65.4% and bacteria 72.7%. (8) Fillet and megablast had similar TAS over classified reads (0.921 and 0.924); BLASTn was lower (0.694) because its calls are mostly ancestor-level. Fillet recovers more correct lineage per unique read. On bacteria, TAS-FN was 0.838 (Fillet), 0.742 (megablast) and 0.0003 (BLASTn, out of scope). On non-bacterial reads, which all three pathways could classify, it was 0.764, 0.550 and 0.506, with genus-or-better calls for 49.0%, 25.4% and 8.2%. On Patagonia alone: 0.744, 0.496 and 0.138. (9) Full TAS tables for every library and method set are deposited (tas_full_table_*.tsv in the folder tables/s26_additional/tas_full_table/, Table S26); the per-library values are also in per_library_metrics.tsv (folder tables/benchmark_core/), and the descendant-aware bacterial and non-bacterial subset tables are in tables/scoring_per_taxon_tables.tar.gz (blast_subsets_* and archived2026a_subsets_*; Table S26).

##### ***S5.2 Evidence-tier precision (Table S17)***

Table S17 gives the observed precision of each evidence tier over the 1,242 taxon calls of the 14 libraries. A taxon is counted once per library in which it has direct and scored reads, and it is a false positive when it has more false-positive reads than true and near-true reads. The benchmark had no blank libraries, so no rows were excluded as negative controls. There is one exception to the read-count rule: Camelidae sp. PDM-2021 (taxid 2865737; Patagonia, T3; true source *Vicugna vicugna*; 182 direct reads, 168 labelled FP_moderate by the scorer) is an NCBI species-rank placeholder directly under "unclassified Camelidae", with no genus in its lineage. The call is correct at family level, so it is counted as a true positive; under the scorer's label alone, T3 would hold 5 false-positive taxa (8 of 1,242 overall). The nine calibration libraries (S2.1) hold 694 taxa; the five others (Yukon_up_bac_euk_damage, NZ, EAfrica, Marine, Australia) hold 548, including 219 from Marine and Australia.

Table S17. Observed precision per evidence tier (Fillet v1.1.0, T1 guard on). Cells: taxa (share of taxa); exact-species / near or higher-rank true positives; false-positive taxa. T1 and T2 are in-sample, because the guard was fitted on these libraries; pre-guard values are in S5.2 and Table S18.

| Tier | MetaMerge name | Nine calibration libraries (694 taxa; in-sample) | Five other libraries (548 taxa) | All 14 libraries (1,242 taxa) | Direct-read share, 14 libraries | Taxa changing tier if the ecological line is not assessable |
|---|---|---|---|---|---:|---:|
| T1 | Very high confidence | 234 (33.7%); 160 / 74; 0 | 225 (41.1%); 153 / 72; 0 | 459 (37.0%); 313 / 146; 0 | 53.9% | 0 |
| T2 | High confidence | 148 (21.3%); 55 / 93; 0 | 79 (14.4%); 4 / 72; 3 | 227 (18.3%); 59 / 165; 3 | 15.4% | 0 |
| T3 | Supported | 308 (44.4%); 26 / 282; 0 | 243 (44.3%); 10 / 229; 4 | 551 (44.4%); 36 / 511; 4 | 30.7% | 0 |
| T4 | Tentative | 4 (0.6%); 1 / 3; 0 | 1 (0.2%); 1 / 0; 0 | 5 (0.4%); 2 / 3; 0 | 0.0% | 0 |
| T5 | Weak support | 0 | 0 | 0 | 0 | 0 |
| T6 | Blank-associated | 0 | 0 | 0 | 0 | 0 |

Precision (taxa that are not false positives) is 100% in T1 (459 of 459), 98.7% in T2 (224 of 227), 99.3% in T3 (547 of 551) and 100% in T4 (5 of 5). The nine calibration libraries have no false-positive taxon; the five other libraries hold all seven (7 of 548). Of 410 exact-species true positives, 313 (76.3%) are in T1, 59 (14.4%) in T2, 36 (8.8%) in T3 and 2 in T4. T1 and T2 together hold 686 taxa (55.2%), 69.3% of direct reads and three false positives, with or without the guard. All seven false-positive taxa are sister-genus calls within the correct family (four species-rank, three genus-rank; Table S19). A tier cannot catch a call to a near-identical sister, so T1 means strongly supported, not guaranteed.

Before the T1 guard (benchmark run), T1 held 463 taxa (235 calibration, 228 other; 314 exact and 146 near; 3 false positives; precision 99.4%) and T2 223 (147 calibration, 76 other; 58 exact and 165 near; no false positive). The guard was fitted post hoc on these libraries, so the T1 and T2 precision above is in-sample, and "rules frozen before Marine and Australia were scored" applies to the pre-guard tiers only. In Marine and Australia, T1 held 100 of 102 correct taxa before the guard (Marine 51 of 51, Australia 49 of 51) and T2 33 taxa with no false positive. With the guard, T1 holds 100 taxa (all correct) and T2 35, two of them false positives (*Albizia* and *Lasiorhinus*, both Australia). Their 84 T3 taxa include two more false positives (*Gephyrocapsa*, Marine; *Casuarina*, Australia).

**Circularity of the ecological line.** The fossil table given to the benchmark runs listed the simulated taxa, so the ecological line could be met from information a real analysis would not have. We recomputed every tier with this line set to not assessable (the recomputation first reproduced every recorded tier with the line as recorded). The line was met for 122 of 1,242 taxa (Yukon_up 1, Yukon_up_damage 2, Yukon_up_bac 1, Yukon_up_bac_damage 1, Yukon_up_bac_euk 9, Yukon_up_bac_euk_damage 11, Yukon_varlen 16, Patagonia 9, Ontario 19, WEurope 13, NZ 8, EAfrica 13, Marine 9, Australia 10) and unmet for none. No taxon changed tier when it was removed, so the precision in Table S17 does not depend on this line.

**When the tier rules were fixed.** The stacking-related display rules (graded Coverage penalty, evenness term, tolerance of stacking warnings at T2 above species rank) were set with the first twelve libraries in view; Marine and Australia were scored afterwards under the frozen rules. Read assignments are byte-identical with these rules on or off; only tiers and displayed Coverage change, and each rule is a recorded configuration key. The Blank-control and ecological lines have not been tested against data (no blanks were simulated and the plausibility table is partly circular), so the tier scheme is provisional until validated on real libraries. Undamaged libraries are capped at T2 by design.

**The T1 guard (added after the benchmark).** The benchmark run was made without the guard; Table S18 gives its numbers without and with it, and Table S17 reports v1.1.0 tiers (guard on). The guard (c6_t1_guard; on by default in v1.1.0; switch off with --no-t1-guard or on the launch-wizard Advanced page) caps a species-rank taxon (species, subspecies or strain) from T1 to T2 when either (R02) its plausibility category is genus_only_neutral (the regional table has the genus but no species-level record) or (R06b) a same-family sister taxon in the same sample (not nested within it) has at least 20 times its direct reads and a median fragment at least 7 nt longer. R02 never fires when plausibility was not run or no regional table was given. Only the displayed tier, the badge and a new tier_guard_reason column change; four configuration keys are recorded (c6_t1_guard, c6_t1_guard_r02, c6_t1_guard_sister_ratio = 20, c6_t1_guard_frag_diff_nt = 7), and a capped taxon stays in every table as T2.

The rule and its thresholds were chosen after the fact, from an offline search on the same 14 libraries (3 real T1 false positives, 1 true T1 call demoted). Every number below is therefore in-sample, and the drop from 3 to 0 is an upper bound on what the guard would do on new data. The held-out libraries are not an independent test either: Australia supplies two of the three false positives the rule was designed around.

**Method and result.** The guard was applied offline to the saved tier tables of the 14 final libraries (1,893 summary rows; 1,242 labelled taxon calls: 410 exact, 824 near and 8 false-positive taxa under the scorer's labels; NCBI taxonomy 2026-06-11). T1 false positives fell from 3 to 0: *Elephas maximus* (EAfrica; R02, R06b also eligible), *Albizia odoratissima* (Australia; R02) and *Lasiorhinus krefftii* (Australia; R06b; its sister *Vombatus ursinus* had 1,407 times its reads and a median fragment of 49 vs 34 nt). One true T1 call was lost (*Carex gibba*, Yukon_varlen; R02). T1 went from 463 to 459 calls: 4 of 463 T1 rows (0.9%) were capped and 1 of 460 true T1 calls (0.2%) was demoted. The whole recall cost sits in R02; the sister rule alone caps only *Elephas* and *Lasiorhinus*. The four Yukon libraries without T1 rows (Yukon_up, Yukon_up_damage, Yukon_up_bac, Yukon_up_bac_euk) are unaffected.

Table S18. Effect of the T1 guard per library (default thresholds: 20 times, 7 nt, R02 on).

| Library | T1 without | T1 with | T2 without | T2 with | T1 false positives without / with | True T1 calls lost | Rows capped |
| --- | ---: | ---: | ---: | ---: | ---: | ---: | --- |
| Yukon_up | 0 | 0 | 0 | 0 | 0 / 0 | 0 | |
| Yukon_up_damage | 0 | 0 | 0 | 0 | 0 / 0 | 0 | |
| Yukon_up_bac | 0 | 0 | 32 | 32 | 0 / 0 | 0 | |
| Yukon_up_bac_damage | 31 | 31 | 12 | 12 | 0 / 0 | 0 | |
| Yukon_up_bac_euk | 0 | 0 | 36 | 36 | 0 / 0 | 0 | |
| Yukon_up_bac_euk_damage | 38 | 38 | 12 | 12 | 0 / 0 | 0 | |
| Yukon_varlen | 46 | 45 | 16 | 17 | 0 / 0 | 1 | *Carex gibba* (true; R02) |
| Patagonia | 42 | 42 | 20 | 20 | 0 / 0 | 0 | |
| Ontario | 73 | 73 | 16 | 16 | 0 / 0 | 0 | |
| WEurope | 43 | 43 | 15 | 15 | 0 / 0 | 0 | |
| NZ | 40 | 40 | 15 | 15 | 0 / 0 | 0 | |
| EAfrica | 48 | 47 | 16 | 17 | 1 / 0 | 0 | *Elephas maximus* (false; R02, also R06b-eligible) |
| Marine | 51 | 51 | 15 | 15 | 0 / 0 | 0 | |
| Australia | 51 | 49 | 18 | 20 | 2 / 0 | 0 | *Albizia odoratissima* (false; R02), *Lasiorhinus krefftii* (false; R06b) |
| **Pooled** | **463** | **459** | **223** | **227** | **3 / 0** | **1** | 4 rows |

**Sensitivity.** Over a grid of sister ratios (10, 20, 50 times) and fragment differences (5, 7, 10 nt), with R02 on, the same four rows are capped for every ratio of 20 or more, and all three false positives stay capped across the whole grid. At 10 times the rule starts capping true positives (*Bison priscus* in Yukon_varlen at 7 nt or less; a *Pseudomonas* species in Marine at 5 nt). The grid shows a plateau from 20 times up, not a fitted optimum, and three positives cannot show that the rule generalises.

**Misfire checks.** Among species-level T1 rows, none of the 192 bacterial rows was capped (bacteria have no regional category, so R02 is silent, and no sister has 20 times the reads), and none of the 7 fungal rows. Of 9 plant rows, 2 were capped, one false (*Albizia*) and one true (*Carex gibba*), so plants are the riskiest group; of 52 metazoan rows, 2 were capped, both false positives. Genus-rank and higher rows with category genus_only_neutral (43 T1 rows) are never capped, because the guard applies only to species-level rows. Without plausibility data, or with blank categories and missing fragment lengths, the guard is silent.

All 14 libraries are single-sample, so multi-sample data are untested (a synthetic test shows that a sister in another sample never caps a row). The main misfire risk is R02 in a real study whose regional table is incomplete at species level: a true species recorded only to genus is capped by design. Here the regional tables derive from the simulation, so the real-world R02 capping rate is unmeasured. Users with genus-level regional tables should switch R02 off (c6_t1_guard_r02 = false) and keep the sister rule, which cost no true positive here.

**Tier identity with the guard off.** Recomputing all 14 libraries through the production path with the guard off reproduced the saved tier, badge, support-line fields and tier scheme of all 1,893 summary rows (0 mismatches; no non-empty tier_guard_reason). No other summary field (reads, posteriors, coverage terms, damage, plausibility, displayed C and A) differed between guard on and off. The guard reads finished summary rows and never touches read assignments; a unit test confirms that the classification fields are identical either way. A full re-classification with the release was not repeated for this check. Files saved before the guard existed open as saved. The validation script, inputs and per-row outputs are deposited in the Zenodo record doi:10.5281/zenodo.24843029 (folder T1_guard_validation/ in Fillet_record1_tables_truth_tools.zip).

##### *S5.3 Sources of the false-positive taxa (Table S19)*

The seven false-positive taxa fall into the four classes of the main-text Discussion (The last false positives). The facts behind that discussion are collected here.

Table S19. False-positive taxa (14 libraries; v1.1.0, T1 guard on) and the Patagonian placeholder counted as a true positive. Read counts are direct reads of the taxon row; the main text gives the scorer's count of reads from the true source (Casuarina 4,595, Albizia 399, Lasiorhinus 92, Elephas 121).

| Taxon (rank) | Library | Tier | Class | True source | False-positive reads | Cause |
|---|---|---|---|---|---|---|
| *Elephas maximus* (species) | EAfrica | T2 (T1 in the benchmark run) | B | *Loxodonta africana* | 143 direct reads | true reference present; damage-induced conversion toward a sister allele |
| *Albizia odoratissima* (species) | Australia | T2 (T1 in the benchmark run) | A | *Acacia mearnsii* | 409 | true plastome ON881709.1 absent from nt snapshot; only five short *A. mearnsii* markers in the database |

| Taxon (rank) | Library | Tier | Class | True source | False-positive reads | Cause |
|---|---|---|---|---|---|---|
| *Lasiorhinus krefftii* (species) | Australia | T2 (T1 in the benchmark run) | B | *Vombatus ursinus* | 106 | true reference present; damage-induced conversion (best hit at 97.1% identity) |
| *Emeus* (genus) | NZ | T3 | C | *Anomalopteryx didiformis* | 5,139 direct (4,751 false-positive) | ties in conserved windows with a better-represented sister |
| *Emeus crassus* (species) | NZ | T3 | C | *Anomalopteryx didiformis* | 1,642 direct (1,396) | as above |
| *Gephyrocapsa* (genus) | Marine | T3 | D | *Emiliania huxleyi* | 434 | 315 reads tie with *E. huxleyi* |
| *Casuarina* (genus) | Australia | T3 | A | *Allocasuarina thalassoscopica* | 3,966 | true source ON594415.1 (444-bp trnH-psbA spacer) not in the database |
| Camelidae sp. PDM-2021 (placeholder; counted as a true positive) | Patagonia | T3 | D | *Vicugna vicugna* | 182 (168 labelled false-positive) | 180 reads tie with *Vicugna*; correct at family level |

**Class A: the true locus is missing from the reference (*Casuarina*, *Albizia*).** *Allocasuarina thalassoscopica* (Australia) was simulated from a 444-bp trnH-psbA spacer (ON594415.1). RefKing finds barcode records by title keyword and its keyword list has no psbA or trnH entry, so these records fall into the short-GenBank tier, whose cap is zero (Table S3); only 32 of 175,738 plant psbA-trnH records in nt 2026-07-20 reach the barcode tier (Table S24). The database held three other short *Allocasuarina* markers and complete *Casuarina* plastomes. Of the 3,966 false-positive reads, 3,965 had no hit to any *Allocasuarina* reference and matched *Casuarina* at 93-96% identity; in all, 4,696 reads of this source were wrong-branch calls (Table S13.14). The simulation drew 13,800 read pairs from this one spacer, a depth no real library would show, so the case is partly a benchmark artefact. It is a known limitation of the tested version (v1.1.0); the fix is released separately (v1.1.1 adds an opt-in option that keeps such short plastid records), so the tested behaviour stays reproducible.

In the second case, the *Acacia mearnsii* plastome (ON881709.1, 166.9 kb) was fetched live from Entrez for the simulation and is not in the nt snapshot of 2026-07-20; the database held five short *A. mearnsii* markers, and 409 reads matched the *Albizia odoratissima* plastome (median identity 100%). The simulation did not deliberately hold out any source: each source is the top Entrez hit for its species.

**Class B: damage and error leakage from a very abundant true sister (*Elephas*, *Lasiorhinus*).** The true reference is present, but in a short read one deaminated or mis-sequenced base can turn the read into a perfect match to the sister allele. *Elephas maximus* (EAfrica) collected 143 direct reads against 30,108 for the true *Loxodonta africana* (210 times more); 111 of the 143 reads have a strictly better *Elephas* hit and 32 tie. *Lasiorhinus krefftii* (Australia) collected 106 direct reads against 149,142 for *Vombatus ursinus* (1,407 times more); 41.5% of its reads carry a damage signal and its best hit is at 97.1% identity (Table S19). These reads show the damage profile of the true species, so damage cannot separate the two and every assessable evidence line is met.

**Class C: exact ties with a better-represented sister (*Emeus*, *Emeus crassus*).** In NZ, 5,033 of the 5,139 *Emeus* reads and 1,488 of the 1,642 *E. crassus* reads tie exactly in bitscore with the true *Anomalopteryx* *didiformis* and are spread over the whole mitogenome. Reads called *Emeus* have the same mean identity as those of the true species (98.8%), so the reference cannot separate them. They end at *Emeus* because support is summed per reference accession and the sister has more accessions in the tied hit lists (8 against 2); tie handling acts only across clades, not within a family. Both rows sit in T3 because Posterior and Robustness are unmet. Counting evidence per taxon rather than per accession is the remedy under development (main-text Discussion).

**Class D: unsettled taxonomy (*Gephyrocapsa*; related case Camelidae sp. PDM-2021).** In Marine, 315 of 434 *Gephyrocapsa* reads tie with the true *Emiliania huxleyi*, which is now placed in *Gephyrocapsa* (Bendif et al., 2019, 2023); this is the one false positive of this kind. In Patagonia, 180 of the 182 reads of the placeholder Camelidae sp. PDM-2021 tie with *Vicugna vicugna*; the call is correct at family level and is counted as a true positive (S5.2). Both rows sit in T3.

**Other sources absent from the database.** The accession-level check of Table S13 found 25 non-bacterial simulation sources of the seven regional libraries absent from their region's database (Patagonia 6, Ontario 4, WEurope 4, NZ 3, EAfrica 3, Marine 2, Australia 3), and three more in the Yukon libraries. Of these 28, 20 keep the same locus through other accessions and 8 lose it. A harmless case: the *Emiliania huxleyi* mitogenome ON867010.1 (Marine) was dropped because RefKing keeps at most two mitogenomes per taxon for other eukaryotes (longest first) and it ranks about fifth; four near-identical strain mitogenomes remained and species-level calls were unaffected.

**Under-recovered taxa.** *Berberis microphylla* (Patagonia) received no LAST hit for any of its 12,791 de-duplicated reads: its source, a 723-bp ycf6-psbM spacer (MH495725.1), was not retained by the reference build because the barcode keyword list lacks ycf6-psbM (S5.7). Two other taxa whose sources are absent were under-recovered: *Allocasuarina thalassoscopica* (Australia; 42% of reads unclassified) and the carpenter ant *Camponotus pennsylvanicus* (Ontario; 35% unclassified). Plants simulated from whole plastomes (for example *Chusquea culeou*, *Sorghum bicolor*, *Themeda triandra*, *Artemisia annua*) were called mostly at ancestor rank (67-80% of de-duplicated reads, by library and plant), because plastid genomes are conserved among related species (Table S13).

**Moderate false-positive reads by source.** The NZ and Australian excesses each come from one or two simulated species. In NZ, 7,040 of 7,359 moderate false-positive reads (95.7%) derive from the little bush moa (*A. didiformis*; 230,000 reads, 22% of the library). By called taxon they are *Emeus* 4,751, *E. crassus* 1,396 (together 2.7% of that species' reads), Neoaves 881 (a wrong clade: the moa is a palaeognath, so the LCA is Aves) and about 250 plant reads at high ranks. This is not a truth, naming or database artefact: *Anomalopteryx* is not a synonym of *Emeus*, and the truth taxon resolves natively (taxid 8811, present in nt).

EAfrica has the same design but one sister genus: 121 *L. africana* reads (0.05% of that species' reads) were called *E. maximus*. Moa reads spill into *Emeus* at about 50 times this rate, because the Emeidae contain several near-identical moa mitogenomes. In Australia, of 6,565 moderate false-positive reads, 4,595 came from *A. thalassoscopica* (called *Casuarina*), 399 from *A. mearnsii* (called *A. odoratissima*) and 92 from *V. ursinus* (called *L. krefftii*). The single wrong-clade call (Neoaves) shows that the higher-rank gate does not remove every wrong-clade call (S5.5; main-text Limitations).

**Deconvolution audit.** We checked what the display-only deconvolution step (S1.13) says about the seven false-positive taxa, using the final runs of all 14 libraries. Three are flagged cleanly. In EAfrica *Elephas maximus* receives a proportion of 0.000127 (95% interval 0.00008 to 0.000185; Bayes factor 0.0003; 7

supporting reads) against 0.99987 for *Loxodonta africana*. In Australia *Lasiorhinus krefftii* receives 0.000058 against 0.99994 for *Vombatus ursinus*, and in NZ *Emeus crassus* receives 0.000175 against 0.99983 for *Anomalopteryx didiformis*. The genus-rank *Emeus* is reached only through its species child. *Albizia odoratissima*, *Casuarina* and *Gephyrocapsa* are not covered, because no sister has 10 or more reads: the true source is missing from the database or the call sits at genus rank. For no false positive did the step agree with the call. The per-library tables are deposited (Table S26, row <Library>.deconvolution.tsv).

We also tested one flagging rule, fixed beforehand and not tuned: flag a species whose proportion is below 0.01 when the top species of its clade holds 0.9 or more. Of the 474 true-positive species, subspecies and strain rows, 247 sit in a tested clade, and the rule flags 30 of them. None is an exact call and all 30 are near-correct calls: *Cylindrospermopsis raciborskii* (12 libraries), *Lactiplantibacillus plantarum* (11) and *L. argentoratensis* (3), *Urocitellus richardsonii* (2), and *Apteryx rowi* and *Rhea americana* (1 each). A looser rule (proportion below 0.05) flags 34, three of them exact (*Capreolus capreolus*, *Alces alces* and *Cervus elaphus* in WEurope). Camelidae sp. PDM-2021, a true positive by our rule, gets 0.78 against 0.22 for *Vicugna vicugna* and is not flagged. These numbers are in-sample, from development data, and the seven Yukon libraries are one dataset run several ways. The three flagged false positives each have a much larger sister (210 times the reads for *Elephas*, 1,407 times for *Lasiorhinus* and about 16 times for *Emeus crassus*, on direct reads), so the rule may not hold for sisters of comparable size.

##### ***S5.4 Read length and error (Table S20)***

Short fragments are where the trade-off between precision and recall is hardest. In Yukon_varlen, 16 of 3,719 bison reads with stored hits (0.43%) were placed in a wrong clade, all 28-37 nt long; the fixed-length (51-bp) Yukon libraries had none. In 15 of the 16 the true bison alignment was missing from the stored hits, which fits a reporting floor of about 165 raw LAST score units (56 true bits) at every length from 28 to 37 nt. Fillet does not set the lastal score threshold (-e), so lastal uses its automatic default; the value of 165 raw score units was derived from LAST's formula for the automatic minimum score, e = ceil(ln(2KmD)/lambda), with lambda 0.23539, K 0.4396, a database of 69.5 billion letters and -D 1,000,000 (the formula was checked on 20 synthetic databases). It was not read from the real index header, because the 464 GB index loaded too slowly from network storage to finish, and no MAF was kept. It agrees with the lowest stored best alignment score among the 143 false-positive Elephas maximus reads in EAfrica, which is exactly 165.0. A perfect 28-36 nt alignment scores only about 165-200 raw score units and one deamination mismatch costs about 16 units, so a damaged true alignment can fall below the floor before Fillet's damage-aware scoring sees it, while a sister carrying the damaged base survives. Fourteen of the 16 reads carry terminal C-to-T or G-to-A mismatches on the bison reference; after the report filters, 12 are correct-lineage calls at a parent rank and 4 remain moderate false positives inside real simulated taxa.

Table S20. Wrong-clade calls and false-positive rate by read length. (a) Bison reads of Yukon_varlen. (b) Pooled false-positive rate of calls in the six variable-length libraries other than Marine and Australia.

| (a) Read length | Bison reads with stored hits | Placed in a wrong clade |
| --- | ---: | ---: |
| 29 nt or shorter | 111 | 3 |
| 30-37 nt | 713 | 13 |
| 38-49 nt | 1,257 | 0 |

| (a) Read length | Bison reads with stored hits | Placed in a wrong clade |
| --- | ---: | ---: |
| 50 nt or longer | 1,638 | 0 |

| (b) Read length | False-positive rate of calls |
| --- | --- |
| 28-30 nt | about 0.7-0.8% (NZ alone 2.7-2.9%) |
| 34 nt | 0.40% |
| 37 nt | 0.25% |
| 50 nt or longer | 0.12-0.15% |

Among species-rank calls the false-positive rate is 0.26-0.35% at 28-30 nt against 0.02-0.04% at 50 nt and longer. Two false-positive taxa are carried by short reads: *Elephas maximus* (median 32 nt, 36% at 30 nt or shorter, against 47 nt for correct calls) and *Emeus crassus* (median 34 nt). A blunt length rule does not help. Capping reads shorter than 34 nt at genus rank, or giving them zero weight, removes 31-35% of false-positive reads but costs 7.2% of exact true reads: 80-120 true reads per false-positive read removed (zero weight) or 190-290 (genus cap). A taxon-level rule keyed to the share of short reads fits only one taxon (*Elephas maximus*) and would need held-out validation.

Real ancient libraries often have a median fragment of 35-50 nt, so the 30-37 nt band matters more for real data than the 20% of benchmark reads at 30 nt or shorter suggests. After the alignment-score check below, the next planned experiment is a damage-aware reporting floor: a lower aligner minimum score for reads shorter than about 40 nt, with the threshold applied after the +8-bit terminal credit (S7).

**Alignment-score floor (exploratory).** LAST's automatic minimum gapped alignment score is 165 raw score units (56.0 true bits; one raw unit is 0.3396 true bits), derived as described above and not read from the real index. The floor explains 72 of the 95 Elephas maximus-called EAfrica reads that lack a stored African elephant hit; the other 23, all D-loop tandem-repeat reads, are not explained by it. Fillet's own hit filter (maximum E-value 1e-5) cuts at about the same score, so lowering -e alone has no effect unless the E-value limit is also raised (to about 1e-3 at e = 150). A small experiment on stand-in databases, with a reconstructed classification (uniqueness weights fixed at 1, EM off, no tiers or T1 guard), found that e = 150 with a maximum E-value of 1e-3 gave about 18% more reads with an alignment, a 22% larger MAF, flat runtime and negligible random hits down to about e = 140. Of the 143 false-positive Elephas maximus reads (112 on a wrong branch in the reconstruction), 33-43% moved to Elephantidae-level calls, but none became a Loxodonta africana species call, because the 5-bit species margin decides. Short true Loxodonta reads left unclassified fell from 40 to 13 of 200, and for 3,377 other short reads about 170 more calls were species-exact, at the cost of about 10 more wrong-branch calls (0.3%). Aligning twice by read length was not worthwhile. These results are in-sample, come from stand-in databases and a reconstructed rather than the production classification, and have not been confirmed on the real database; they are not benchmark results. The planned confirmation is in S7.

##### *S5.5 The high-rank gate trigger (Table S21)*

The higher-rank gate (S1.5, step 9) triggers at 0.25. Table S21 is an offline what-if over 12 libraries (all but Marine and Australia), computed from the taxon summaries and the scorer's counts without reclassification. Removed false-positive reads are an upper bound: the reads of a removed node roll up to its surviving ancestor, which is off-lineage for some bacterial reads, and the no-orphan cascade and EM context could change. Candidate nodes are rows ranked above order that have a descendant with direct reads, a composite v2 score in [0.50, 0.60) and an above-LCA fraction below 0.25. Pooled false-positive reads (moderate plus severe) in these libraries: 12,816; reads with a correct-lineage call: 9,267,791.

Table S21. Effect of lowering the higher-rank gate trigger.

| Trigger | Nodes removed | False-positive reads removed (upper bound) | Share of pooled false positives | Correct-lineage reads made one rank coarser | Share |
| --- | --- | --- | --- | --- | --- |
| 0.25 (shipped) | 0 | 0 | 0 | 0 | 0 |
| 0.20 | 8 | 121 | 0.9% | 23,350 | 0.25% |
| 0.15 | 10 | 1,031 (881 are NZ Neoaves) | 8.0% | 25,976 | 0.28% |
| 0.10 | 18 | 1,189 | 9.3% | 39,730 | 0.43% |

The stricter 0.60 bar applies only to internal rows above order rank whose above-LCA fraction is at least 0.25. In NZ, Neoaves (1,359 direct reads, composite v2 0.519, above-LCA fraction 0.182) therefore passes the ordinary 0.50 bar and is kept. At 0.20 the gate would remove Alphaproteobacteria in NZ (19 severe false-positive reads; 1,989 ancestor-level correct reads). At 0.15 it also removes Neoaves (881 moderate false-positive reads; 1,041 ancestor-level reads), lowering NZ moderate false positives from 7,359 to about 6,478. No pure true-positive taxon is removed at 0.15 or 0.10, but every removed node also carries ancestor-level correct reads (for example Mammalia in Patagonia, 8,538 reads), and without the Neoaves node 0.15 would remove only 150 false-positive reads (1.2%). The trigger stays at 0.25: the gain at 0.15 is one node in one library, no summary feature separates Neoaves from legitimate high-rank nodes, and a change requires reclassifying all libraries.

##### *S5.6 Resource use (Tables S22 and S23)*

Timings come from the BenchMark daemon (per-step wall time, CPU time and peak resident memory) and Fillet's own run monitor, on a shared host (ursus; 2 × Intel Xeon Gold 6548N, 64 physical / 128 logical cores, 2,015 GiB memory; software versions in Table S26). They indicate scale; they are not a controlled timing benchmark. Every pathway requested 48 threads (Eager sub-processes more: bwa 90, AdapterRemoval 30, makeBWAIndex 16), but host load differed between runs and other users' jobs overlapped several of them. Timings were recorded with local alignment (-T 0) on the same LAST databases; the whole-read alignment used for all accuracy results took 2.5 h (Marine) and 1.1 h (Australia), and build times are unaffected.

Memory is summed resident set size including memory-mapped database pages, in GiB; shared index pages are counted once per process, so values are upper bounds on the physical requirement. Fillet's per-library CPU time is close to its wall time because KrakenUniq screening is I/O-bound and classification ran on about one core; only lastdb and lastal used many cores. Timings include read preparation, search and classification for every pathway (for BLAST: eager preprocessing, the BLAST search and MEGAN). They exclude the one-time download and formatting of nt and, for Fillet, the screening-database build (not timed). The 2026a methods have no comparable records.

**Time and cost per library** (main-text Fig. 11; Tables S22 and S23). The reference build is paid once per batch: 40.0-48.3 h across all eight builds. For the seven-library Yukon batch the build took 48.3 h (471

CPU-h, of which the lastdb index was about 460 CPU-h) and the seven runs 26.0 h in total (3.7 h each on average; 35.3 CPU-h), so with its share of the build a Yukon library cost 10.6 h and 72 CPU-h. Single-library batches took 3.8-9.5 h (median 6.4 h) after builds of 40.0-47.1 h. For one library (Patagonia), Fillet took 51.5 h and 491 CPU-h including the build, megablast 25.2 h and 55.5 CPU-h, and BLASTn 107.3 h and 1,448 CPU-h. The three Yukon datasets finished by both BLAST pathways took on average 11.8 h and 34 CPU-h per dataset with megablast and 17.2 h and 131 CPU-h with BLASTn; every finished dataset is listed in Table S22.

**Memory and disk.** Peak memory was 486-551 GiB (522-592 GB) for the Fillet reference build and 443-578 GiB (475-620 GB) for library runs, against 915-1,053 GiB (0.89-1.03 TiB) for BLAST against full nt; Fillet needs about 0.5 TiB on a 2 TiB host. lastal memory-maps the alignment database and reads pages on demand, so alignment on a cold or contended network file system can be orders of magnitude slower; a sequential pre-read of the database files (--prewarm-last-db) removes the problem. Disk use is about 1.0 TB for the nt snapshot and 740 GB for the screening database. Set-up is two commands (download nt; build the screening database), each writing a manifest of snapshot date, versions and parameters. SEA390 timings are planned for the journal version.

**Timing caveat.** Wall-clock times of the BLAST+ and Fillet runs were measured on a shared server, with input data, reference databases and outputs on a shared network file system (NFSv4.2, TrueNAS). Until 2026-12-08 that file system restarted every day at 04:00, which paused new file opens for about one to two minutes, and a scheduled integrity check (scrub) ran on the pool from 2026-11-29 to 2026-12-03. The reported times are therefore indicative of a shared, production setting and are not isolated benchmarks; CPU times are expected to be less affected.

Table S22. Resource use per Fillet batch and per finished BLAST dataset. Run hours exclude the database build, which is listed separately.

| Pathway | Batch (libraries) | Run wall h | Run CPU h | Peak run memory GiB | Build wall h | Build CPU h | Peak build memory GiB | Total wall h |
|---|---|---:|---:|---:|---|---|---|---:|
| Fillet | Patagonia (1) | 6.4 | 6.4 | 443 | 45.1 | 484 | 514 | 51.5 |
| Fillet | Ontario (1) | 4.4 | 4.1 | 499 | 43.4 | 438 | 501 | 47.7 |
| Fillet | WEurope (1) | 7.7 | 8.0 | 509 | 45.6 | 438 | 511 | 53.2 |
| Fillet | Yukon (7, one shared build) | 26.0 (3.7 per library) | 35.3 | 578 | 48.3 | 471 | 551 | 74.2 |
| Fillet | NZ (1) | 6.4 | 6.3 | 502 | 40.0 | 437 | 505 | 46.4 |
| Fillet | EAfrica (1) | 5.7 | 5.4 | 499 | 40.5 | 444 | 502 | 46.2 |
| Fillet | Marine (1) | 3.8 | 4.0 | 484 | 42.4 | 462 | 486 | 46.2 |
| Fillet | Australia (1) | 9.5 | 7.1 | 518 | 47.1 | 462 | 522 | 56.6 |
| BLASTn | Patagonia (1) | 107.3 | 1,447.7 | 1,021 | none | none | none | 107.3 |
| megablast | Patagonia (1) | 25.2 | 55.5 | 1,053 | none | none | none | 25.2 |
| BLASTn | Yukon (3 datasets) | 51.7 | 394.4 | 967 | none | none | none | 51.7 |
| megablast | Yukon (3 datasets) | 35.4 | 102.7 | 952 | none | none | none | 35.4 |
| megablast | Yukon_up (1 dataset) | 1.5 | 2.6 | 915 | none | none | none | 1.5 |
| megablast | Yukon_up_bac (1 dataset) | 13.8 | 44.4 | 951 | none | none | none | 13.8 |
| megablast | Yukon_up_bac_damage (1 dataset) | 20.1 | 55.8 | 952 | none | none | none | 20.1 |
| megablast | Yukon_varlen (1 dataset) | 28.8 | 72.5 | 1,006 | none | none | none | 28.8 |
| BLASTn | Yukon_up (1 dataset) | 7.6 | 99.7 | 944 | none | none | none | 7.6 |
| BLASTn | Yukon_up_bac (1 dataset) | 13.2 | 113 | 967 | none | none | none | 13.2 |
| BLASTn | Yukon_up_bac_damage (1 dataset) | 30.9 | 182 | 954 | none | none | none | 30.9 |
| BLASTn | Yukon_up_bac_euk (1 dataset) | 128.5 | 1,603 | 998 | none | none | none | 128.5 |

Not run: BLASTn and megablast for Ontario, WEurope, NZ, EAfrica, Marine and Australia; BLASTn on Yukon_varlen (hung and was stopped); megablast on Yukon_up_bac_euk; all pathways for SEA390 (S7).

Table S23. Stage breakdown (wall and CPU hours) for Patagonia and the Yukon batch.

| Batch | Stage | Wall h | CPU h |
| --- | --- | ---: | ---: |
| Patagonia | read preparation | 0.02 | 0.03 |
| Patagonia | KrakenUniq screening (I/O-bound; mean 0.05 cores) | 2.69 | 0.15 |
| Patagonia | reference database build (batch-shared) | 45.06 | 484.1 |
| Patagonia | LAST alignment | 1.01 | 3.26 |
| Patagonia | RELIC-LCA classification | 2.72 | 2.95 |
| Patagonia | Eager+BLASTn: eager (mapping, deduplication, QC) | about 0.4 | about 0.8 |
| Patagonia | Eager+BLASTn: BLAST search | 106.6 | 1,446.6 |
| Patagonia | Eager+BLASTn: MEGAN (parse and bin) | 0.32 | 0.36 |
| Patagonia | Eager+megablast: eager | about 0.3 | about 0.7 |
| Patagonia | Eager+megablast: BLAST search | 24.8 | 54.7 |
| Patagonia | Eager+megablast: MEGAN | 0.08 | 0.13 |
| Yukon (7) | read preparation | 0.12 | 0.2 |
| Yukon (7) | KrakenUniq screening | 5.23 | 0.6 |
| Yukon (7) | build: extract tier-sorted references | 2.60 | 0.9 |
| Yukon (7) | build: reference filtering | 9.28 | 8.1 |
| Yukon (7) | build: `lastdb` index | 33.14 | 460.1 |
| Yukon (7) | build: UniqWeight index | 3.04 | 2.3 |
| Yukon (7) | build: barcode and organelle index | 0.20 | 0.1 |
| Yukon (7) | LAST alignment (7 libraries) | 3.25 | 16.5 |
| Yukon (7) | classification (7 libraries) | 14.78 | 18.0 |
| Yukon (7) | reporting (viewer, simulation scoring, exports; file-time estimate) | 2.59 | n/a |

lastdb took 31.1 h for WEurope and 32.8 h for Ontario. Eager figures are sums of Nextflow task times (regional-panel indexing 0.30 h); nt index construction is counted in neither pathway. The data support one scaling statement only: cost depends on the size of the reference subset and on how many libraries share a build. nt keeps growing, whereas the subset database grows with the number of detected taxa; no scaling experiment across nt versions was run.

##### *S5.7 Reference-selection keyword audit (Table S24)*

Table S24. Title-keyword audit of NCBI nt (2026-07-20) by kingdom and marker. "In barcode tier": records RefKing places in tier 4 (Table S3); "In lower tiers": the remainder. Taxa are exact NCBI taxids. Counts for a marker outside its usual kingdom are small and may reflect title keywords. Source file: kw_audit.tsv.

| Marker | Kingdom | Total nt records | In barcode tier | In lower tiers | Taxa with the marker | Taxa with the marker only outside the barcode tier |
| --- | --- | ---: | ---: | ---: | ---: | ---: |
| psbA-trnH | plants | 175,738 | 32 | 175,706 | 53,677 | 53,656 |
| rps16 | plants | 89,666 | 1,334 | 88,332 | 35,225 | 34,718 |
| ndhF | plants | 55,826 | 982 | 54,844 | 31,313 | 30,953 |
| nuclear rDNA ETS/IGS | plants | 123,726 | 31,331 | 92,395 | 46,624 | 28,715 |
| rpl16 | plants | 43,038 | 112 | 42,926 | 18,855 | 18,837 |

| Marker | Kingdom | Total nt records | In barcode tier | In lower tiers | Taxa with the marker | Taxa with the marker only outside the barcode tier |
| --- | --- | ---: | ---: | ---: | ---: | ---: |
| ycf6/psbM/other plastid spacer | plants | 121,748 | 46,330 | 75,418 | 32,863 | 16,274 |
| trnS-trnG | plants | 44,262 | 0 | 44,262 | 15,309 | 15,309 |
| trnL-trnF/trnL intron | plants | 369,015 | 289,358 | 79,657 | 111,428 | 14,182 |
| rpoB/rpoC1 | plants | 41,764 | 20 | 41,744 | 12,748 | 12,740 |
| ND1/ND4/ND5 | plants | 21,833 | 40 | 21,793 | 9,028 | 8,996 |
| atpF-atpH | plants | 23,522 | 6 | 23,516 | 8,345 | 8,341 |
| ycf1 | plants | 20,274 | 45 | 20,229 | 7,962 | 7,945 |
| accD | plants | 13,593 | 3,412 | 10,181 | 6,684 | 5,104 |
| cytb | plants | 28,835 | 876 | 27,959 | 5,014 | 4,694 |
| 18S/SSU | plants | 286,720 | 225,040 | 61,680 | 86,268 | 4,393 |
| trnK/matK | plants | 260,882 | 233,231 | 27,651 | 89,916 | 4,362 |
| fungal TEF1/RPB1/RPB2/tub | plants | 10,837 | 1 | 10,836 | 4,026 | 4,025 |
| 28S/LSU | plants | 215,789 | 181,527 | 34,262 | 63,671 | 2,259 |
| COII/COIII | plants | 4,316 | 364 | 3,952 | 1,981 | 1,758 |
| ITS (any) | plants | 615,271 | 564,142 | 51,129 | 150,294 | 1,555 |
| ATP6/8 | plants | 2,444 | 5 | 2,439 | 1,124 | 1,120 |
| trnT-trnL | plants | 31,963 | 31,630 | 333 | 14,478 | 218 |
| 16S | plants | 3,366 | 2,624 | 742 | 1,092 | 124 |
| 12S | plants | 212 | 5 | 207 | 83 | 82 |
| COI | plants | 3,645 | 3,540 | 105 | 2,024 | 47 |
| rbcL | plants | 305,733 | 299,814 | 5,919 | 90,863 | 20 |
| D-loop | plants | 27 | 27 | 0 | 7 | 0 |
| 28S/LSU | animals | 731,109 | 307,649 | 423,460 | 182,891 | 71,793 |
| 18S/SSU | animals | 438,889 | 180,380 | 258,509 | 123,406 | 50,169 |
| ND1/ND4/ND5 | animals | 215,697 | 51,107 | 164,590 | 31,663 | 20,704 |
| COII/COIII | animals | 153,389 | 74,297 | 79,092 | 32,638 | 16,081 |
| fungal TEF1/RPB1/RPB2/tub | animals | 40,036 | 25 | 40,011 | 8,625 | 8,616 |
| 16S | animals | 404,256 | 386,400 | 17,856 | 108,464 | 5,031 |
| ATP6/8 | animals | 40,567 | 4,836 | 35,731 | 5,817 | 4,634 |
| cytb | animals | 806,479 | 751,612 | 54,867 | 70,169 | 2,739 |
| 12S | animals | 180,025 | 168,442 | 11,583 | 52,517 | 2,513 |
| nuclear rDNA ETS/IGS | animals | 71,718 | 1,739 | 69,979 | 2,277 | 1,884 |
| rbcL | animals | 4,843 | 234 | 4,609 | 1,406 | 1,360 |
| ITS (any) | animals | 387,942 | 284,298 | 103,644 | 45,906 | 1,267 |
| ycf6/psbM/other plastid spacer | animals | 3,879 | 1,040 | 2,839 | 1,458 | 1,210 |
| rps16 | animals | 2,535 | 1 | 2,534 | 1,071 | 1,070 |
| rpl16 | animals | 1,147 | 0 | 1,147 | 958 | 958 |
| trnK/matK | animals | 2,547 | 147 | 2,400 | 938 | 854 |
| trnL-trnF/trnL intron | animals | 87,061 | 84,128 | 2,933 | 19,421 | 815 |
| D-loop | animals | 718,593 | 717,984 | 609 | 13,154 | 159 |
| COI | animals | 4,832,177 | 4,831,056 | 1,121 | 843,417 | 38 |
| atpF-atpH | animals | 96 | 18 | 78 | 20 | 13 |
| rpoB/rpoC1 | animals | 1,015 | 809 | 206 | 184 | 10 |

| Marker | Kingdom | Total nt records | In barcode tier | In lower tiers | Taxa with the marker | Taxa with the marker only outside the barcode tier |
| --- | --- | ---: | ---: | ---: | ---: | ---: |
| ycf1 | animals | 6 | 0 | 6 | 5 | 5 |
| psbA-trnH | animals | 15 | 0 | 15 | 3 | 3 |
| accD | animals | 311 | 1 | 310 | 3 | 2 |
| fungal TEF1/RPB1/RPB2/tub | fungi | 544,029 | 32 | 543,997 | 48,155 | 48,132 |
| 28S/LSU | fungi | 1,472,753 | 1,187,797 | 284,956 | 143,610 | 16,444 |
| 18S/SSU | fungi | 1,160,430 | 1,000,638 | 159,792 | 117,044 | 10,341 |
| ATP6/8 | fungi | 4,578 | 5 | 4,573 | 1,717 | 1,712 |
| ITS (any) | fungi | 2,272,913 | 2,082,043 | 190,870 | 159,587 | 1,202 |
| 12S | fungi | 3,349 | 1,879 | 1,470 | 1,805 | 978 |
| COII/COIII | fungi | 4,476 | 1,636 | 2,840 | 1,056 | 930 |
| rbcL | fungi | 1,083 | 9 | 1,074 | 556 | 551 |
| cytb | fungi | 10,820 | 5,435 | 5,385 | 1,591 | 530 |
| ycf1 | fungi | 313 | 1 | 312 | 284 | 283 |
| nuclear rDNA ETS/IGS | fungi | 6,456 | 3,769 | 2,687 | 820 | 217 |
| rps16 | fungi | 250 | 0 | 250 | 164 | 164 |
| ND1/ND4/ND5 | fungi | 844 | 42 | 802 | 163 | 140 |
| rpl16 | fungi | 196 | 0 | 196 | 124 | 124 |
| 16S | fungi | 1,615 | 1,338 | 277 | 733 | 121 |
| ycf6/psbM/other plastid spacer | fungi | 333 | 1 | 332 | 121 | 120 |
| COI | fungi | 2,859 | 2,693 | 166 | 733 | 95 |
| rpoB/rpoC1 | fungi | 118 | 13 | 105 | 19 | 14 |
| trnK/matK | fungi | 67 | 19 | 48 | 5 | 2 |
| atpF-atpH | fungi | 9 | 6 | 3 | 3 | 1 |
| psbA-trnH | fungi | 1 | 0 | 1 | 1 | 1 |
| D-loop | fungi | 3 | 3 | 0 | 3 | 0 |
| accD | fungi | 4 | 4 | 0 | 1 | 0 |
| trnL-trnF/trnL intron | fungi | 40 | 40 | 0 | 11 | 0 |

For animals and fungi the principal barcodes (COI, cytb, D-loop, 12S and 16S; ITS) have more than 90% of their records in the barcode tier. For plants most plastid loci do not: psbA-trnH, ndhF, rps16, rpl16, rpoB/rpoC1, ycf1, trnS-trnG and atpF-atpH have more than 98% of their records outside it, and 7,945 to 53,656 plant taxa per locus hold the locus only there. Because plants have a zero cap for the lower GenBank tiers, such a plant taxon is represented only by its organelle genomes and the few loci the keyword list recognises. This is the locus gap behind Class A (S5.3; main-text Discussion, The last false positives). The planned remedy is a plant plastid keyword extension, a small allowance for the lower tiers and a per-locus barcode cap (S7).

#### S6. Qualitative feature comparison with other tools (Supplementary Note S6)

Each entry comes from the abstract, title or documentation of the cited publication, retrieved on 2026-11-28 (PubMed, Europe PMC, Crossref). "Not stated" means the consulted source does not mention the feature, not that the tool lacks it. Full texts and current documentation were not read, so readers should consult the cited papers for the current state of each tool. No performance numbers are given. Columns where nearly every tool is "Not stated" (uniqueness handling, reference construction) are kept because they mark where Fillet differs by design.

**Table S25.** Qualitative feature comparison.

| Tool (citation) | Read-level classification principle | Damage-aware | Uniqueness handling | Per-taxon authentication | Reference construction | Output / browser |
|---|---|---|---|---|---|---|
| Kraken (Wood and Salzberg 2014) | Exact alignment of k-mers to a reference database | Not stated | Not stated | Not stated | Not stated | Not stated |
| Kraken 2 (Wood et al. 2019) | K-mer based classification; translated search mode | Not stated | Not stated | Not stated | Not stated | Not stated |
| KrakenUniq (Breitwieser et al. 2018) | Kraken k-mer classification combined with unique k-mer counts (HyperLogLog estimator) | Not stated | Unique k-mer coverage per taxon assessed | Not stated | Not stated | Not stated |
| Bracken (Lu et al. 2017) | Species abundance estimation | Not stated | Not stated | Not stated | Not stated | Not stated |
| Centrifuge (Kim et al. 2016) | Burrows-Wheeler / FM-index search | Not stated | Not stated | Not stated | Indexes the NCBI nucleotide database | Not stated |
| Kaiju (Menzel et al. 2016) | Maximum (in)exact matches at the protein level using the Burrows-Wheeler transform | Not stated | Not stated | Not stated | Not stated | Web server mentioned; visual output not stated |
| CLARK (Ounit et al. 2015) | Discriminative k-mers; reads classified at species or genus level | Not stated | Discriminative k-mers (title) | Not stated | Not stated | Not stated |
| MetaPhlAn 4 (Blanco-Miguez et al. 2023) | Taxonomic profiling with unique marker genes of 26,970 species-level genome bins (profiling, not per-read assignment) | Not stated | Unique marker genes | Not stated | Curated reference and metagenome-assembled genomes | Not stated |
| MMseqs2 taxonomy (Mirdita et al. 2021) | Contig assignment: protein fragments, weighted voting | Not stated | Not stated | Not stated | Modules for creating and manipulating reference databases | Reporting and visualisation of assignments |
| BLAST+ with MEGAN (Camacho et al. 2009; Huson et al. 2007, 2016) | BLAST comparison against a database; MEGAN lowest-common-ancestor assignment of reads | Not stated | Not stated | Not stated | User-supplied database | MEGAN: graphical and statistical output; Community Edition: interactive exploration |
| MEGAN-LR (Huson et al. 2018) | LCA-based taxonomic binning algorithm for long reads | Not stated | Not stated | Not stated | Not stated | Interactive exploration of long-read alignments |

| Tool (citation) | Read-level classification principle | Damage-aware | Uniqueness handling | Per-taxon authentication | Reference construction | Output / browser |
| --- | --- | --- | --- | --- | --- | --- |
| MALT (Herbig et al. 2016, preprint) | Ultrafast alignment with a taxonomic binning algorithm assigning reads to bacterial species | Not stated | Not stated | Not stated | Not stated | Not stated |
| ngsLCA (Wang et al. 2022) | Fast, flexible lowest-common-ancestor inference | Not stated in the description consulted | Not stated | Not stated | Not stated | R functions for processing and plotting taxonomic profiles (as described in the publication record consulted) |
| metaDMG (Michelsen et al. 2022, preprint) | Damage estimation at taxonomic levels without prior classification, read splitting or realignment | Yes (post-mortem damage estimation and quantification) | Not stated | Damage estimates for reads, genomes and taxonomic levels | Not stated | Visualisation of damage |
| HOPS (Hubler et al. 2019) | Automated bacterial screening pipeline for ancient DNA | Authenticity assessment (details not stated in abstract) | Not stated | Species identification and authenticity information | Not stated | Not stated |
| aMeta (Pochon et al. 2023) | Metagenomic profiling workflow for ancient DNA designed to minimise false discoveries and memory use | Authentication included (details not stated in abstract) | Not stated | Microbial detection and authentication | Not stated | Not stated |
| nf-core/eager (Fellows Yates et al. 2021) | Ancient genome reconstruction workflow (Nextflow); taxonomic classification not described in abstract | Not stated in abstract | Not stated | Not stated | Not stated | Not stated |
| quicksand (Szymanski et al. 2025) | KrakenUniq classification followed by mapping and filtering, for mammalian mitochondrial DNA in sediments | Ancient DNA authentication included | Not stated | Authentication included | Not stated (targets mammalian mitochondrial DNA) | Not stated |

| Tool (citation) | Read-level classification principle | Damage-aware | Uniqueness handling | Per-taxon authentication | Reference construction | Output / browser |
| --- | --- | --- | --- | --- | --- | --- |
| Holi (Pedersen et al. 2021; 2026 release) | Bowtie2 competitive mapping of reads against nt (up to 1,000 alignments per read, bowtie2 -k 1000), followed by LCA with ngsLCA and damage estimation with metaDMG (the runs reported here used the LCA mode of metaDMG-cpp) | Via metaDMG | Not stated | Damage estimates per taxon via metaDMG | NCBI nt | Not stated |
| wholeskim (Elliott et al. 2025) | K-mer index of genome skims (kmindex, Bloom filters) queried with reads | Not stated | Not stated | Not stated | Unassembled genome skims | Not stated |
| Bamdam (De Sanctis et al. 2025) | Post-mapping, post-LCA toolkit (does not classify) | Authentication metrics | k-mer duplicity metric | Authentication metrics for each taxonomic node | Not applicable | Reduces large BAM files; other output not stated |
| PathoScope (Francis et al. 2013) | Bayesian framework with sequence quality; posterior probabilities of matches to target genomes | Not stated | Not stated | Not stated | Known database of target genomes | Not stated |
| Sigma (Ahn et al. 2015) | Assigns reads to most likely reference genomes; strain level | Not stated | Not stated | Not stated | Reference genomes of targets | Not stated |
| GRAMMy (Xia et al. 2011) | Maximum-likelihood genome relative abundance modelling read-assignment ambiguity | Not stated | Not stated | Not stated | Not stated | Not stated |
| Metalign (LaPierre et al. 2020) | Containment min hash pre-filter of the database, then alignment; uniquely and multi-aligned reads processed | Not stated | Handles uniquely and multi-aligned reads | Not stated | Pre-filtered reference database | Not stated |
| Damage tools: mapDamage 2.0 (Jonsson et al. 2013), PMDtools (Skoglund et al. 2014), DamageProfiler (Neukamm et al. 2021), PyDamage (Borry et al. 2021) | Not classifiers: damage profiling or scoring of reads (mapDamage 2.0: Bayesian damage parameters; PMDtools: post-mortem degradation score per sequence; PyDamage: likelihood ratio per contig; DamageProfiler: damage pattern calculation) | Yes | Not stated | Authentication of reads or contigs, not of taxa | Not applicable | Not stated |

| Tool (citation) | Read-level classification principle | Damage-aware | Uniqueness handling | Per-taxon authentication | Reference construction | Output / browser |
| --- | --- | --- | --- | --- | --- | --- |
| Fillet (this work) | RELIC-LCA: continuous evidence weights (identity, coverage, reference-window uniqueness, optional ecological prior) summed up the taxonomy; descent while one clade holds most weight and clearly leads; sample-level EM | Yes: damage-tolerant matrix and, for ancient-flagged samples, damage-adjusted candidate score and identity | Uniqueness weight discounts reference windows shared by many orders | Yes: per-taxon evidence tier (damage, coverage, blank control, plausibility) kept separate from read assignment | Per batch: KrakenUniq screen, then RefKing kingdom-aware subset of organelle genomes, markers and genomes by quality tier, indexed with LAST | MEGAN-like browser tracing a taxon to its alignments, damage, coverage and plausibility, in one portable file |

Sources: abstract-level PubMed and Europe PMC records of 2026-11-28; the ngsLCA and Holi entries rely partly on search-result summaries. The cited works are listed under References (S8).

#### S7. Planned analyses

These analyses are not part of this preprint. The first two are planned for the journal submission (version 2); the others are next development steps, listed so readers can see what the present results do not cover.

1. **SEA390 (journal version).** A blinded 390-species community (30 animals, 30 plants, 30 fungi, 260 bacteria, 25 archaea, 15 DNA viruses; 50,000,000 single reads; Table S8) that Fillet was never tuned on. Every species exists in nt, so it tests a blinded community, not novel lineages. It will be run with an improved Fillet and is not compared with other methods.
2. **Further method comparisons (journal version).** BLASTn and megablast on the remaining libraries (Ontario, WEurope, NZ, EAfrica, Marine, Australia and the other Yukon libraries); re-runs of the archived 2026a tests under common settings; quicksand, metaJAM and euka; and a Kraken 2 versus KrakenUniq comparison of the screening step.
3. **Ecological prior.** A priors-off run on the final code, to measure how much of the low false-discovery proportion comes from the regional prior that down-weights implausible taxa (S1.8).
4. **Short reads.** LAST's automatic minimum alignment score (165 raw score units; derived, not yet confirmed on the real database; S5.4) is the likely cause of missing alignments for reads of 30-36 nt. The next experiment is to confirm the floor on the real database (warm index; re-align the 23 D-loop reads and the 143 Elephas maximus reads with lastal -v at e = 165 and 150), then to rerun classification only on the 14 development libraries at e = 165 (control) and e = 150 (and 145, 140), each with maximum E-value 1e-5 and 1e-3, reporting false positives and recall together with intervals by read-length bin and terminal damage, to freeze the settings on the development libraries, and to score the held-out NZ, EAfrica, Marine and Australia once. This would change classification behaviour and is planned for v1.2 or later. After that come the damage-aware reporting floor for reads shorter than about 40 nt (S5.4), then per-position damage likelihoods in place of the flat terminal credit, per-sample and per-damage-level substitution matrices, and retraining on broader data (tissues, ages, kingdoms, held-out libraries).
5. **Reference construction.** Testing the plastid-locus fix for RefKing (psbA-trnH and related plastid spacers; opt-in in v1.1.1) with a view to making it the default, and a review of per-taxon organelle caps (S5.3); a reference-gap sentinel that flags calls whose likely true locus is absent; a test of eukaryote nuclear genomes (single-copy genes or selected assemblies for detected taxa).
6. **Evidence rules.** A rank-aware stacking threshold (configuration key, off), a sister-margin readout, and shadow-taxon and sister-genus rules, each to be validated on held-out libraries. Validation of the T1 guard on held-out data (SEA390, real libraries), since its precision effect is in-sample (S5.2). The choice between the 0.25 and 0.15 higher-rank gate trigger (S5.5). Whether ecological implausibility should count as an unmet evidence line (doing so would have demoted five exact-species true positives).
7. **Statistics.** Bootstrap confidence intervals over true taxa, an ablation of the evidence components and a reference-exclusion test.
8. **Real data.** Re-analysis of published real sedimentary and ancient environmental DNA datasets, and a blank-library benchmark of the Blank-control spoke.

9. **Range-aware tie-breaking.** Where reads cannot separate close species, compare the recorded GBIF and palaeo-occurrence range of each candidate with the site, possibly inside the deconvolution step (S1.13) and the tiers. The current ecological prior boosts supported taxa but never penalises a taxon with no record. The deconvolution step itself still needs validation on held-out libraries.

10. **Evidence per taxon in exact ties.** Credit evidence per taxon instead of per reference accession when hits tie exactly (Class C, S5.3), starting from the per-taxon hit cap (max_hits_per_taxon), which is currently off.

11. **Species-level recovery.** Test whether species-level calls can be recovered where the evidence is strong, since the archived BLASTn run reaches species for some taxa that Fillet leaves at genus or family, and tune this together with false-positive control on held-out libraries.

12. **Read accounting.** Record the fate of reads removed by fastp, for example by running fastp with --failed_out, and add a completeness check that all fates sum to the input.

#### S8. Software, data and code availability

Table S26. Software, data and files. Files marked with a folder path are inside Fillet_record1_tables_truth_tools.zip (extract it into an empty folder to restore the paths); the library bundles, the source-code archive and the README and manifests are separate files in the same Zenodo record.

| Item | Status |
| --- | --- |
| Software | TackleBox: Fillet 1.1.0, open source, Python package with command-line interface, Qt browser and launch wizard; licence AGPL-3.0-or-later (the licence used across TackleBox) |
| Repository and release | github.com/tjmurchie/Fillet (TackleBox: github.com/tjmurchie/TackleBox; BenchMark: github.com/tjmurchie/BenchMark); release Fillet v1.1.0 (GitHub release and tag v1.1.0); archived DOI: https://doi.org/10.5281/zenodo.24843029 (one Zenodo record holding the v1.1.0 source snapshot, commit 2546844, and the data files listed below; GitHub continues to carry later releases). The benchmark runs used the frozen snapshot `fillet_final_f3641f9b3070` (S1.9); the code release is planned for mid-December 2026 |
| `Fillet-v1.1.0-source.tar.gz` | source code of the v1.1.0 release (commit 2546844), AGPL-3.0-or-later; with NOTICE_ADDENDUM_for_v1.1.0.md (NOTICE addendum for the release) |
| Software versions | Fillet 1.1.0; LAST release 1650 (lastal 1650); KrakenUniq 1.0.4; Kraken 2 2.17.1 (installed on the host; `fillet run --check`); fastp 1.3.3; BLAST+ 2.16.0 (blastdbcmd 2.16.0). These are the versions installed on the benchmark host when checked on 2026-11-30 (`fillet run --check` and each program's version option); `fillet versions` writes a methods-ready software-versions block. Comparators: nf-core/eager 2.4.7; MEGAN 7.0.9; Kraken 2.1.2; MALT 0.6.2; metaDMG-cpp 0.38 |
| Reference data | NCBI nt BLAST snapshot 2026-07-20; NCBI taxonomy dump 2026-06-11; KrakenUniq screening database FILLET-KRAKEN-2026-07-20-6a33038d (public NCBI sources; build manifests with parameters and fingerprints) |
| Plausibility sources | GBIF.org occurrence records, queried through the GBIF API (occurrence search; access dates in the run logs); bundled PBDB- and Neotoma-derived palaeo-occurrence database (65 MB, 147,796 records, 12 sources); frozen regional table variant |

| Item | Status |
| --- | --- |
| Simulations | gargammel inputs, manifests and read files for each library (in the 14 separate bundles <Library>_reads_truth_perread.tar.gz); ground-truth manifests with taxid columns (in the folder truth/); deposited in the Zenodo record doi:10.5281/zenodo.24843029 |
| sim_taxa_all_libraries.xlsx, sim_taxa_all_libraries.tsv, sim_accessions_all_libraries.tsv | all simulated taxa of the 14 libraries (Table S13): names, taxids, sources, read counts, design notes, reference-database presence and Fillet's per-category results; accession-level detail; in the folder tables/sim_taxa_v2/ |
| tier_taxa_final.tsv | per-taxon evidence tier and the seven evidence lines for the 1,242 taxa, with the truth label; in the folder tables/scoring_final/tier/ |
| eco_sensitivity_per_library.tsv, eco_sensitivity_changed_taxa.tsv | ecological-line sensitivity of the tiers (S5.2); in the folder tables/s26_additional/ |
| <Library>.deconvolution.tsv | within-clade deconvolution output of the final run of each library (S1.13; audit in S5.3): for every tested clade the species proportions with 95% credible intervals, Bayes factors and supporting reads; 13 files, one per library except Yukon_up, where no clade qualified; display only, used in no score or tier; in the folder tables/deconvolution/ |
| probe_Marine.txt, probe_Australia.txt | antiquity-probe records of the Marine and Australia libraries (Table S6); in the folder tables/s26_additional/probe_stability_partial/; the per-slice and per-sample statistics of the other twelve libraries are not deposited as a file |
| category_counts_per_library_method.tsv, tas_full_table_*.tsv, per_library_metrics.tsv | outcome-category counts per library and method (including input pairs, reads that reached the classifier and pre-aligner drops), and full TAS tables for the Yukon libraries (with the comparison methods and Holi), Patagonia, Ontario and WEurope and for the pooled method sets; no comparison method was run on NZ, EAfrica, Marine or Australia, so these have no such table; per_library_metrics.tsv gives the headline metrics of Fillet for each of the 14 libraries (read pairs, unique reads, classified reads, TAS, TAS-FN, recall, divergence and false-positive percentages); in the folders tables/s26_additional/ (category_counts_per_library_method.tsv), tables/s26_additional/tas_full_table/ (tas_full_table_*.tsv) and tables/benchmark_core/ (per_library_metrics.tsv) |
| blast_subsets_* and archived2026a_subsets_* (inside tables/scoring_per_taxon_tables.tar.gz), old_vs_new_blastn_table.tsv | descendant-aware bacterial and eukaryote subset tables; old versus new BLASTn; old_vs_new_blastn_table.tsv is in the folder tables/s26_additional/ |
| holi_conformed_metrics.tsv, holi_conformed_fate.tsv, holi_conform_qc.tsv | conformed per-taxon metrics, fate and quality-control tables of the Holi conformation (S4); in the folder tables/s26_additional/holi_conformation/ |
| benchmark_combined.tsv | resource records behind Tables S22 and S23; in the folder tables/s26_additional/ |
| SOM_table_wrong_taxa_by_minreads.tsv | wrong taxa per method, library and minimum read support (N = 1, 3, 5, 10), with two wrong-taxon rules (majority of reads wrong; any wrong read) at any rank and at genus rank or below (Table S12; Fig. 6d); in the folder tables/benchmark_core/ |
| Per-read scored files | large; Zenodo only; deposited in the Zenodo record doi:10.5281/zenodo.24843029, as the 14 separate library bundles <Library>_reads_truth_perread.tar.gz |
| Legacy comparison outputs | these legacy run files are not part of the Zenodo record; they are held by L. Natola and are available on request |
| SEA390 | blinded 50-million-read challenge FASTQ with checksum: to be deposited separately as a later record (not in the v1.1.0 Zenodo record; no accession yet); Fillet run planned for journal submission v2 |

| Item | Status |
| --- | --- |
| Citations | GBIF.org occurrence records, queried through the GBIF API (occurrence search; access dates in the run logs); NCBI nt and taxonomy (O'Leary et al. 2016; Schoch et al. 2020); all cited works are listed in References (S8) |

**Software development and use of AI.** Fillet was designed and directed by the first author (T.J.M.) over about 6.5 months (12 May to the end of November 2026) with Claude Code (Anthropic's agentic coding command-line tool), in a hierarchical agentic workflow: a lead agent split the work into tasks for specialised sub-agents (coding, testing, investigation), a fresh adversarial verifier agent checked each consequential claim, and persistent memory files carried state across sessions, coordinated by a custom orchestrate skill that also guards host resources and token budget. Design decisions, scientific judgement, validation criteria and acceptance of all code, results and text rested with T.J.M. Several Claude models were used, so versions are not listed. Earlier ideation and some Fillet scripts used GPT-5.x (OpenAI; several versions). FlyGuide, FlyForge, Spinner and MetaMerge were started with GPT-5.x and completed in Claude Code; PalaeoSCOPE was developed in Claude Code.

**Scale.** Counting non-blank lines that are not comment-only (docstrings count as code) in the tagged v1.1.0 tree (commit 2546844), the Python package has about 158,000 lines in 266 modules (about 66,000 in the Qt interface; about 161,800 including tools), the tests about 127,000 lines in 354 files and the documentation about 10,000 lines of Markdown. In the final sharded run 11,630 tests passed (nine tests that fail intermittently under host load passed when rerun alone; none failed otherwise). The history has more than 450 commits between 19 June and 30 November 2026; it begins with a squashed first commit, and development began on 12 May 2026. The wider ecosystem (TackleBox: PalaeoSCOPE, Spinner, FlyForge, FlyGuide, MetaMerge; plus BenchMark) has about 583,000 lines of Python (about 329,000 source and 254,000 tests), 28,000 lines of R, Perl, shell and HTML templates and 47,000 lines of documentation (same counting rule; counted on 4 December 2026 in the working trees, Fillet at the v1.1.0 tag). The TackleBox monorepo spans 4 February to 3 December 2026 (275 commits on 60 active days).

Benchmark results come from a frozen code snapshot, with all effective parameters recorded in each run's 00_RUN_INFO.json, and every output was checked against the simulation ground truth and by independent re-scoring (main-text Results; S2-S5). AI-generated code was exercised by the test suite and by adversarial agent review, and the authors take responsibility for the final work. Language-model agents do not give identical output across sessions, so reproducibility rests on the released code, pinned software and database versions, the test suite and the recorded run parameters, not on repeating the AI-assisted process.

### S9. Glossary

Table S27. Terms not defined elsewhere in this document.

| Term | Definition |
| --- | --- |
| Original input (N) | read pairs of the simulated library as supplied; the scoring population for every method |
| Unique input (U) | N minus the duplicate copies removed by Fillet's own deduplication |
| Silent drop | a true taxon whose reads are absent from scoring because its truth taxid could not be resolved; guarded against in S2.7 |
| Recall (lineage); divergence | shared lineage nodes divided by true lineage nodes; called-lineage nodes off the true lineage divided by called-lineage nodes |
| Evidence tier | T1 (strongly supported in the browser; MetaMerge name Very high confidence) to T5 (possibly present; Weak support) from a tally of evidence lines that mirror the RELIC spokes plus ecological plausibility; T6 flagged as likely contamination or blank-associated (S1.7); display only |
| RELIC | Read Evidence-weighted Likelihoods for Inferred Classification |
| C, A | RELIC classification-quality and authenticity display scores (S1.11); never gate classification |
| Composite score | weighted mean of breadth, evenness, read number, damage, depth ratio, posterior and window terms (S1.7); the classifier's reporting gate |
| Stacking warning; SES | the warning is raised when reads pile onto few windows of a reference (stack concentration at least 0.80, SES above 2000, or fewer than 3 windows per reference); SES is the stack excess score of Table S7 |
| Surplus (Holi) | Holi counts exceeding the input reads of the matched taxa, reported as a multiple of N |
| Frozen snapshot | the exact code state used for every reported classification run (S1.9) |

### Supplementary figures

Supplementary Figures S4 to S17 show one page per library, drawn by one script from the scored per-read files of the final run. Panel d shows a single BLASTn run, named in each caption: the run of this study (nt 2026-06-11) for Patagonia and four Yukon libraries, and the archived run (nt 2024-04-09) for Yukon_up_damage and Yukon_up_bac_euk_damage (S3.3). Methods appear only where a run exists; "not scored" means no valid scored run, not zero. SEA390 is not shown (S7).

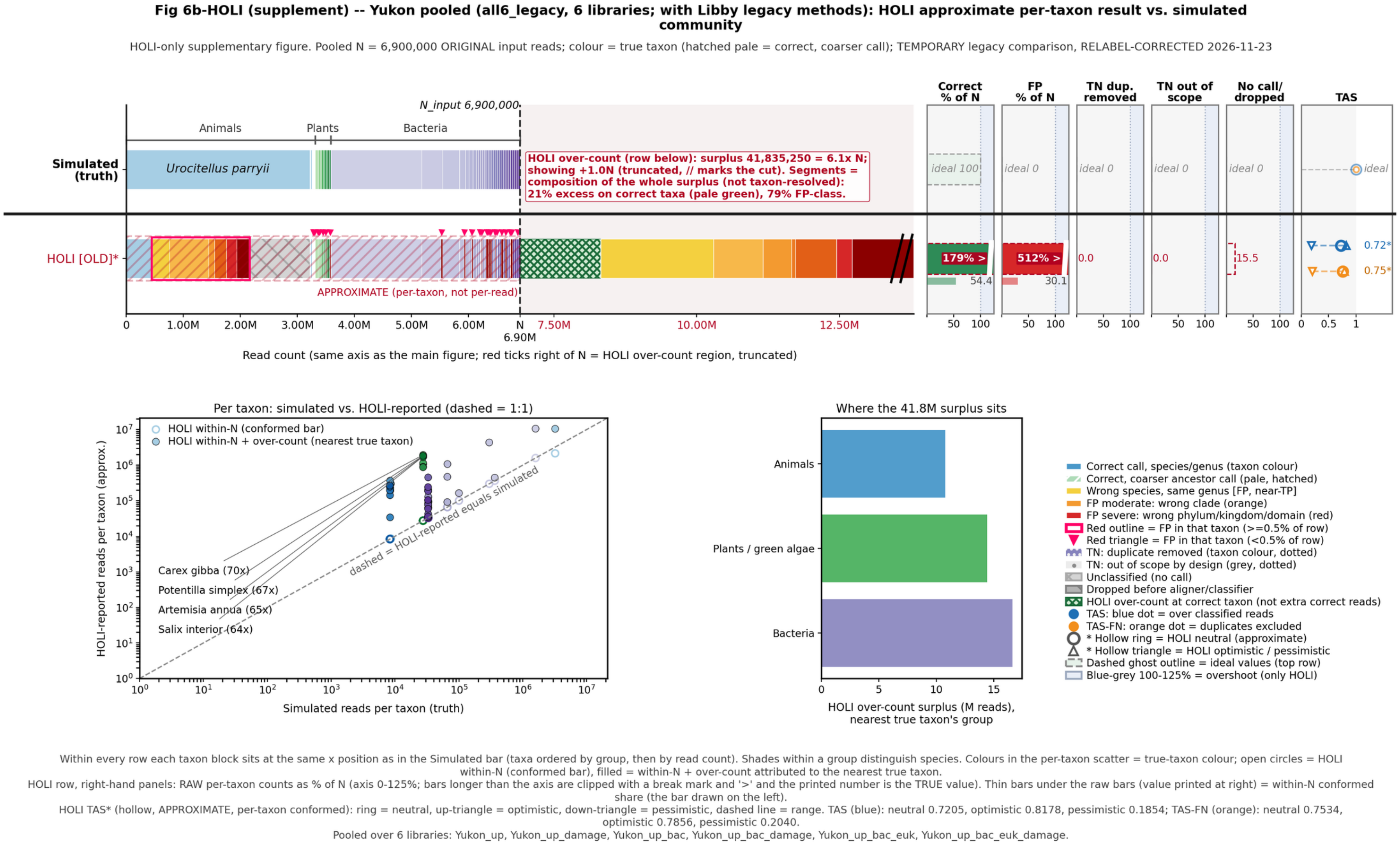


Supplementary Figure S1a. Holi per-taxon result against the simulated community (pooled six Yukon libraries; approximate, per-taxon conformed counts). Top: read fate in the style of main-text Fig. 4; bottom left: simulated versus Holi-reported reads per taxon; bottom right: where the 41.8 M surplus sits. See S4.

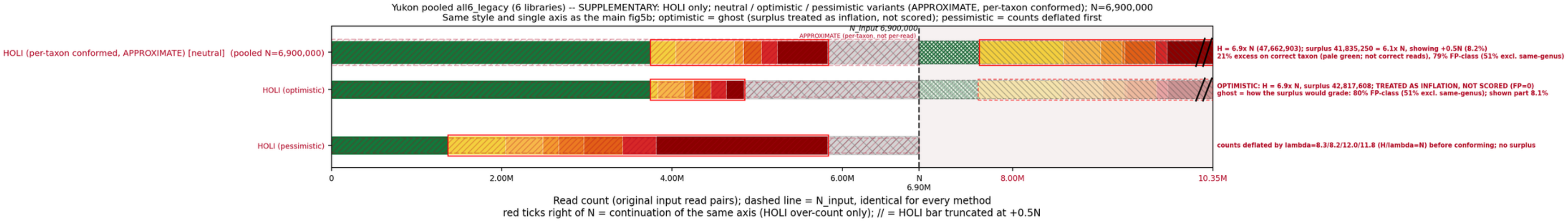


**Red outline / arrow = false positive, incl. wrong species in the same genus (fill shade = severity); outline where >=0.5% of reads, smaller groups marked by a red arrow above the bar.**

| Category | HOLI approx neutral | HOLI approx optimistic | HOLI approx pessimistic |
| --- | --- | --- | --- |
| Exact species (or deeper) | 3,746,828 (54.3%) | 3,746,831 (54.3%) | 1,371,221 (19.9%) |
| Correct species (truth was strain/subspecies) | 2,988 (0.0%) | 2,988 (0.0%) | 1,629 (0.0%) |
| Correct genus / subgenus / species-group (ancestor call) [near-TP] | 480 (0.0%) | 481 (0.0%) | 117 (0.0%) |
| Correct ancestor: family-level (family/tribe/subfamily..) [pTP] | 59 (0.0%) | 60 (0.0%) | 16 (0.0%) |
| Correct ancestor: order-level [pTP] | 61 (0.0%) | 61 (0.0%) | 8 (0.0%) |
| Correct ancestor: class-level [pTP] | 59 (0.0%) | 59 (0.0%) | 10 (0.0%) |
| Correct ancestor: above class (phylum/kingdom/clade..) [pTP] | 384 (0.0%) | 390 (0.0%) | 108 (0.0%) |
| Wrong species, same genus / other subspecies [near-TP; red-outlined as FP] | 291,165 (4.2%) | 81,519 (1.2%) | 671,981 (9.7%) |
| FP moderate: wrong clade, LCA = family-level | 690,116 (10.0%) | 310,688 (4.5%) | 436,112 (6.3%) |
| FP moderate: wrong clade, LCA = order-level | 103,000 (1.5%) | 103,000 (1.5%) | 187,514 (2.7%) |
| FP moderate: wrong clade, LCA = class-level | 960 (0.0%) | 960 (0.0%) | 292,668 (4.2%) |
| FP moderate: wrong clade, LCA = unranked clade (TAS >= 0.20) | 215,722 (3.1%) | 210,853 (3.1%) | 460,394 (6.7%) |
| FP severe: LCA = phylum/kingdom-level or low-TAS clade | 183,842 (2.7%) | 179,042 (2.6%) | 389,904 (5.7%) |
| FP severe: LCA = domain / root (e.g. bacteria vs eukaryote) | 591,989 (8.6%) | 208,360 (3.0%) | 2,015,971 (29.2%) |
| TN (duplicate removed, or out of scope by design) | 0 (0.0%) | 0 (0.0%) | 0 (0.0%) |
| Unclassified (no call, or lost in pre-filtering the method could classify) | 1,072,347 (15.5%) | 2,054,708 (29.8%) | 1,072,347 (15.5%) |
| Dropped before aligner/BLAST (trim/length/merge/adapter/unmapped; DROPPED_PREMAP) | 0 (0.0%) | 0 (0.0%) | 0 (0.0%) |
| Over-count at correct taxon (counts beyond the true reads; not extra correct reads) | 8,579,201 (1.2x N) | 8,579,201 (1.2x N) | 0 (0.0x N) |

HOLI footnote: HOLI reports per-taxon counts only (no per-read output), so its row is APPROXIMATE: per-taxon counts are conformed to the read-level truth (unmatched true reads = unclassified; no TN/dropped assigned; sums to N).
HOLI does not deduplicate and can report H > N (over-count). The HOLI bar continues to the right of the dashed N_input line on the SAME axis (all other methods stay within 0..N); // = bar truncated at +0.5N.
Over-count region (right of N) = diagonal hatch + dashed outline. Its segments are the per-count grading of the unplaced surplus against the nearest true taxon (same categories/colours as the main bars; FP-graded segments keep the FP colours and red outline/arrow).
Pale green with dense cross-hatch = excess counts on the CORRECT taxon (HOLI reported more reads at the true species than exist in truth); these are NOT additional correct reads.
Optimistic surplus is NOT scored (ghost = hypothetical grading, treated as inflation); pessimistic has no surplus (counts deflated by lambda = H/N first).

Supplementary Figure S1b. The three Holi conformation variants (neutral, optimistic, pessimistic) for the pooled six Yukon libraries ($N = 6,900,000$), with read counts per outcome category. See S4.

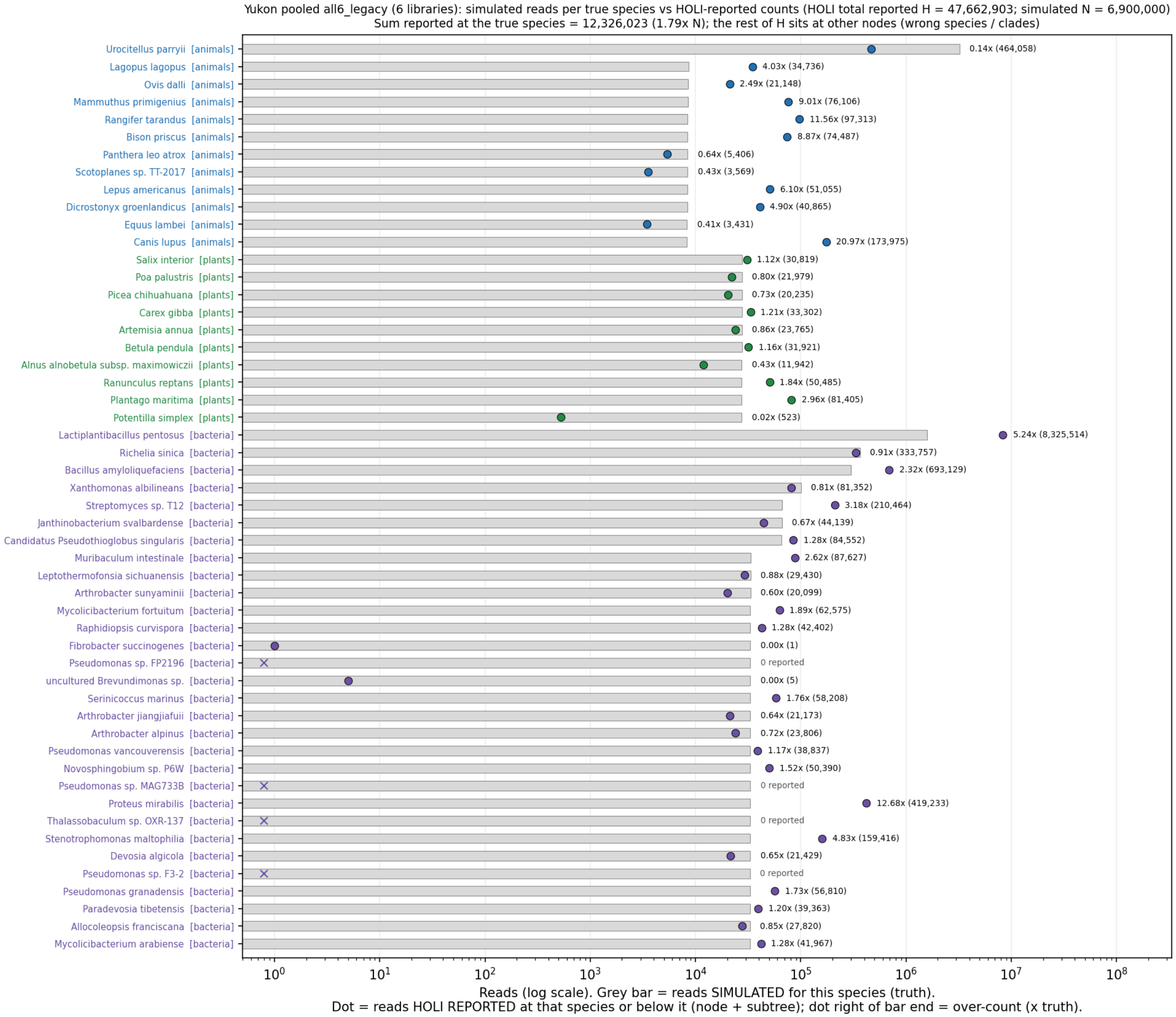


Supplementary Figure S1c. Simulated reads per true species against Holi-reported counts at that species or below (pooled six Yukon libraries). See S4.

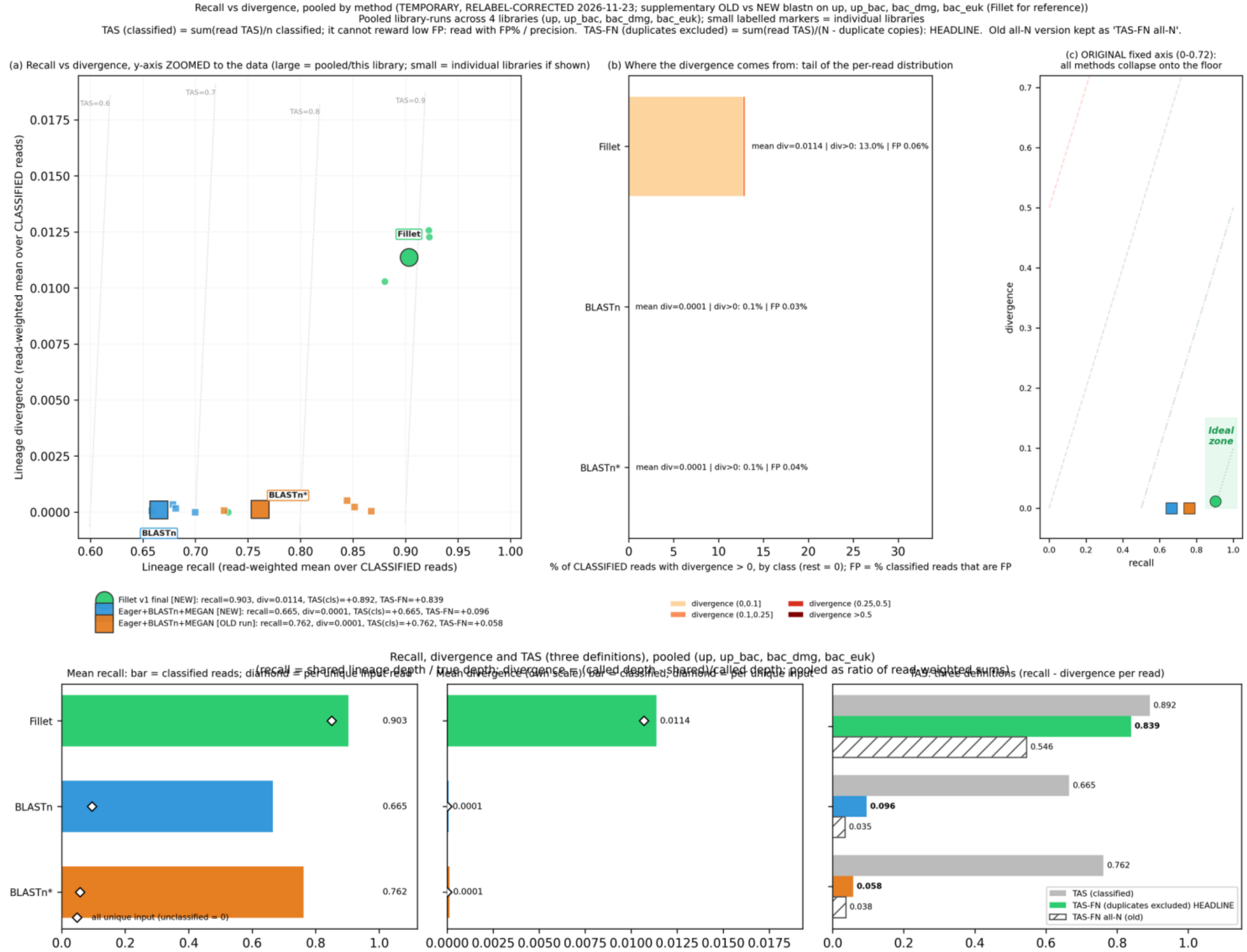


**Supplementary Figure S2.** BLASTn on the older nt snapshot (2024-04-09) versus the new BLASTn run on the four shared Yukon libraries. (a) Recall versus divergence. (b) TAS components. See S3.3.

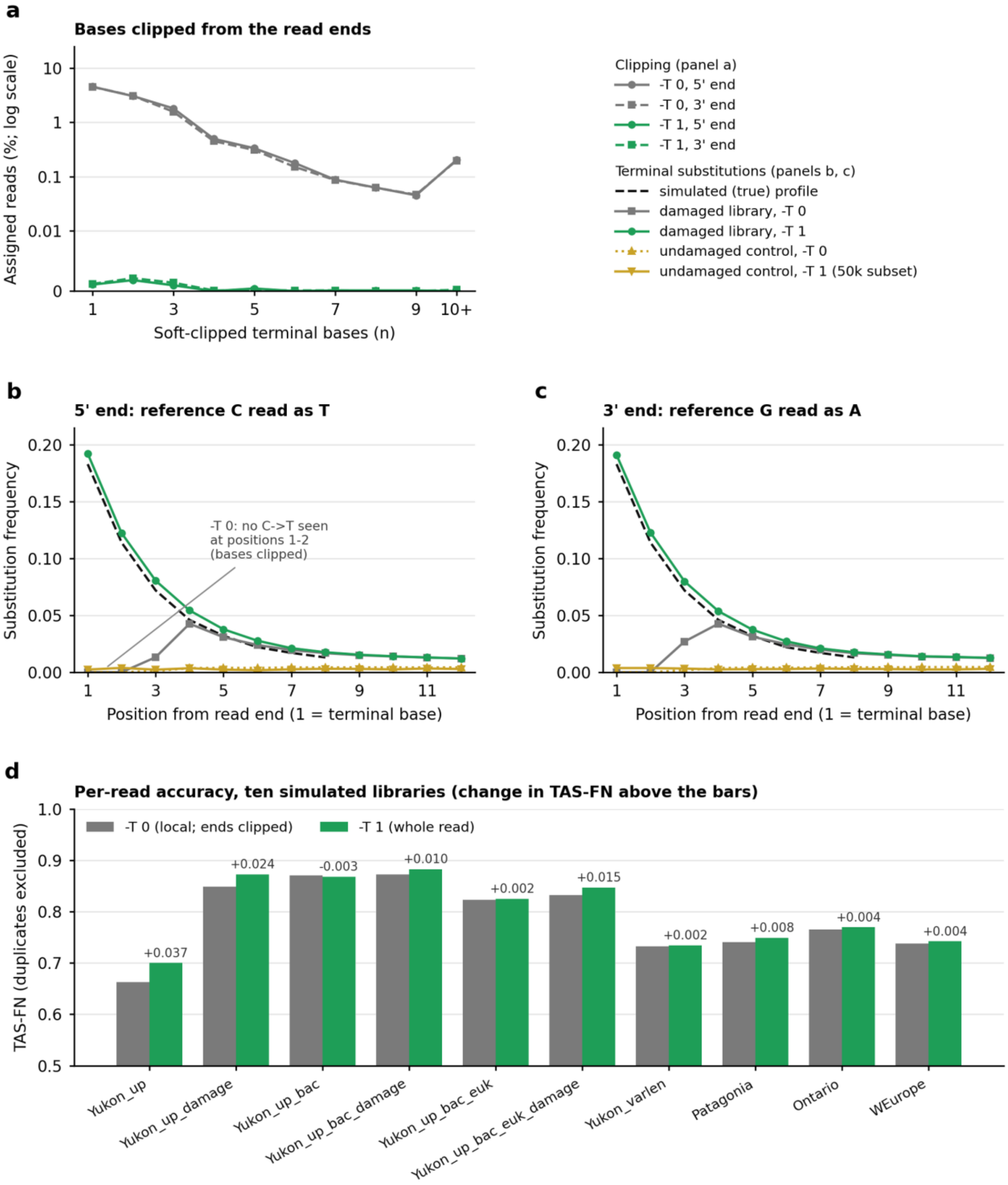


Supplementary Figure S3. Read-end handling under local (-T 0) and whole-read (-T 1, Fillet default) alignment in Yukon_up_bac_euk_damage. (a) Assigned reads with soft-clipped terminal bases. (b) 5' C-to-T and (c) 3' G-to-A frequency by position from the read end (shaded: 95% Wilson interval for -T 1), with the simulated profile (dashed) and an undamaged library (gold). (d) TAS-FN of ten libraries under -T 0 and -T 1. See S1.4.

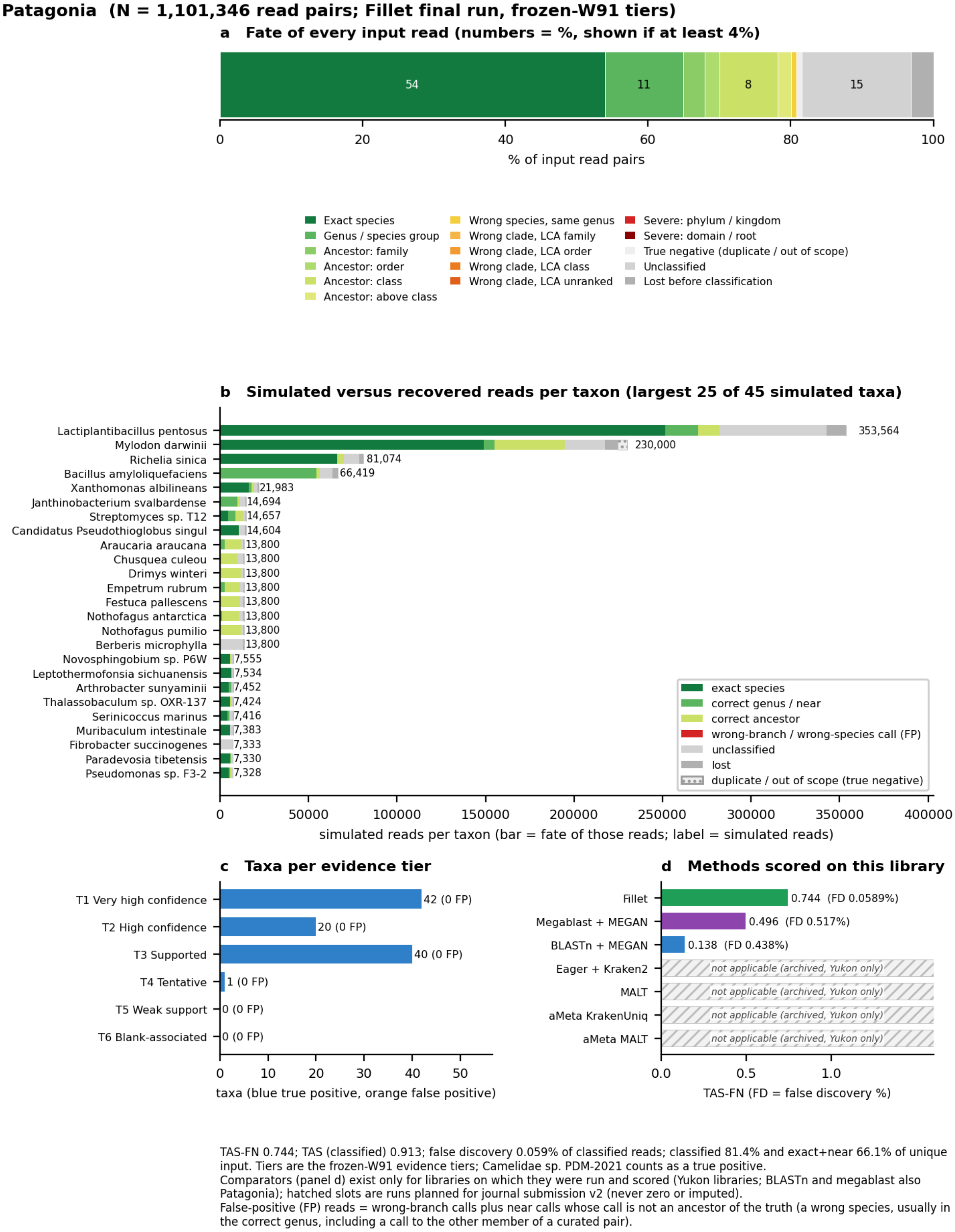


Supplementary Figure S4. Patagonia. (a) Fate of every input read pair. (b) Simulated versus recovered reads for the 25 largest simulated taxa. (c) Taxa per evidence tier, true (blue) and false (orange) positives. (d) TAS-FN and false discovery of every method scored on this library (BLASTn: run of this study, nt 2026-06-11).

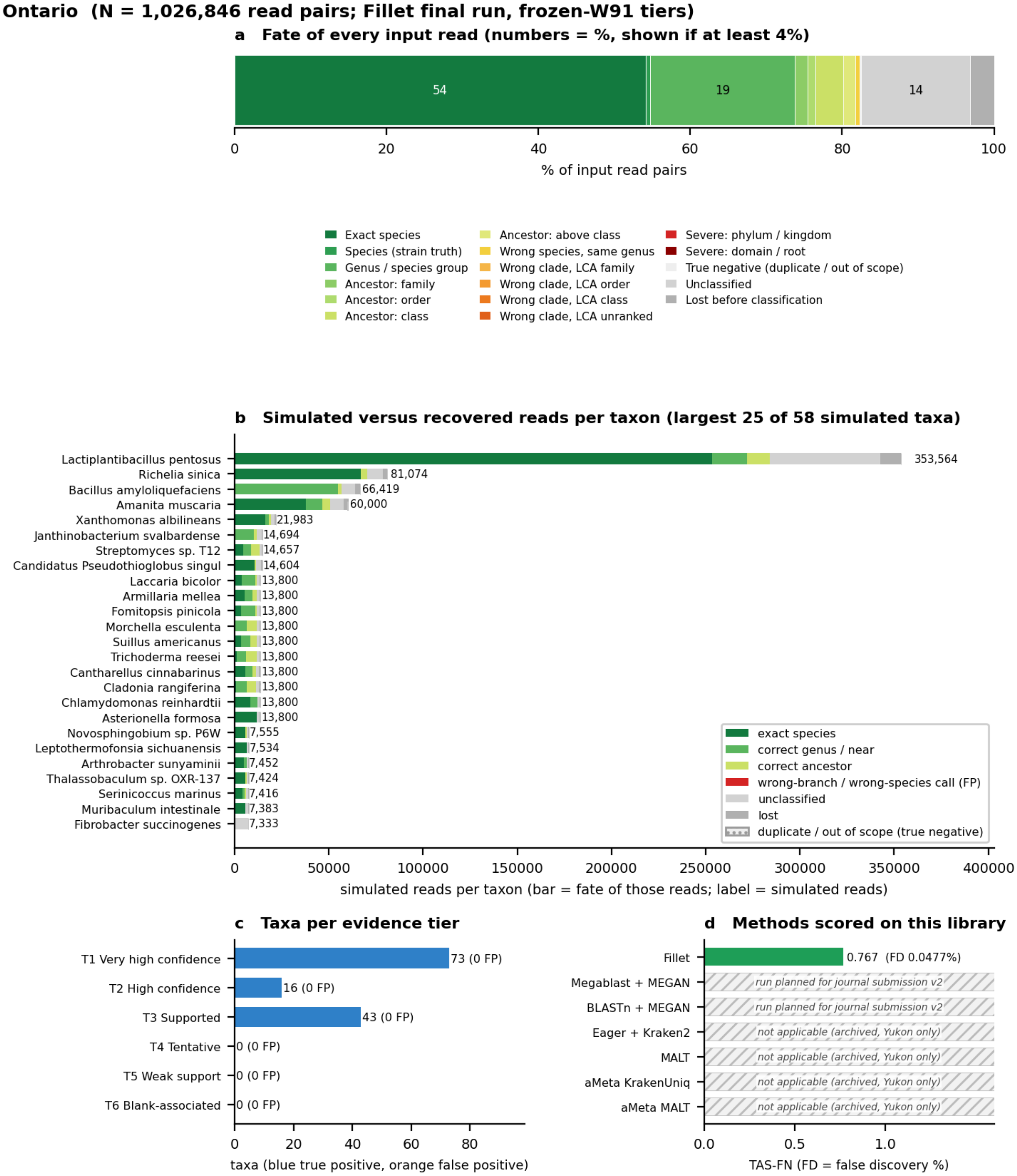


TAS-FN 0.767; TAS (classified) 0.930; false discovery 0.048% of classified reads; classified 82.5% and exact+near 74.5% of unique input. Tiers are the frozen-W91 evidence tiers; Camelidae sp. PDM-2021 counts as a true positive.
Comparators (panel d) exist only for libraries on which they were run and scored (Yukon libraries; BLASTn and megablast also Patagonia); hatched slots are runs planned for journal submission v2 (never zero or imputed).
False-positive (FP) reads = wrong-branch calls plus near calls whose call is not an ancestor of the truth (a wrong species, usually in the correct genus, including a call to the other member of a curated pair).

Supplementary Figure S5. Ontario. Panels as in Supplementary Figure S4.

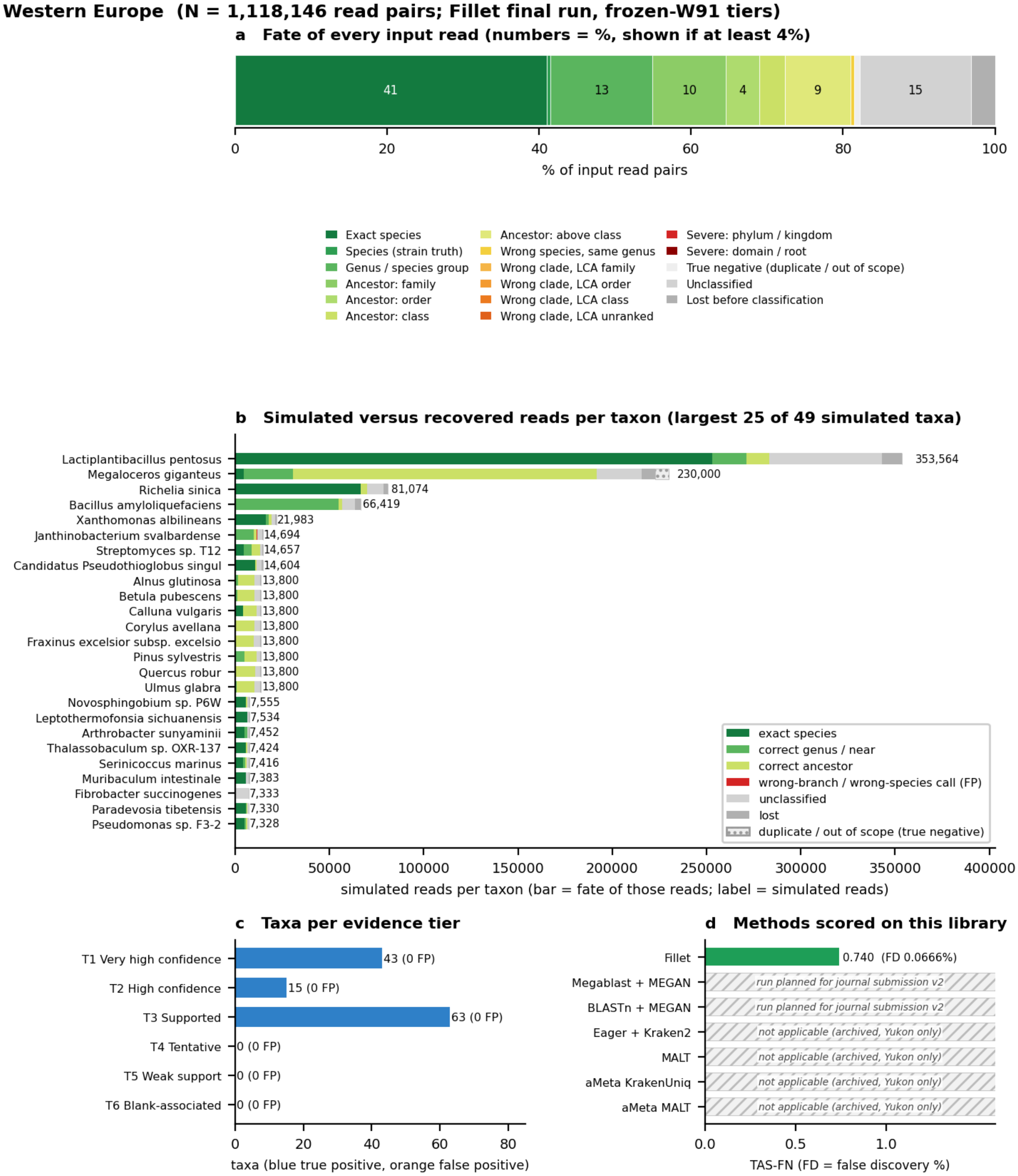


TAS-FN 0.740; TAS (classified) 0.902; false discovery 0.067% of classified reads; classified 82.1% and exact+near 55.7% of unique input. Tiers are the frozen-W91 evidence tiers; Camelidae sp. PDM-2021 counts as a true positive.
Comparators (panel d) exist only for libraries on which they were run and scored (Yukon libraries; BLASTn and megablast also Patagonia); hatched slots are runs planned for journal submission v2 (never zero or imputed).
False-positive (FP) reads = wrong-branch calls plus near calls whose call is not an ancestor of the truth (a wrong species, usually in the correct genus, including a call to the other member of a curated pair).

Supplementary Figure S6. WEurope. Panels as in Supplementary Figure S4.

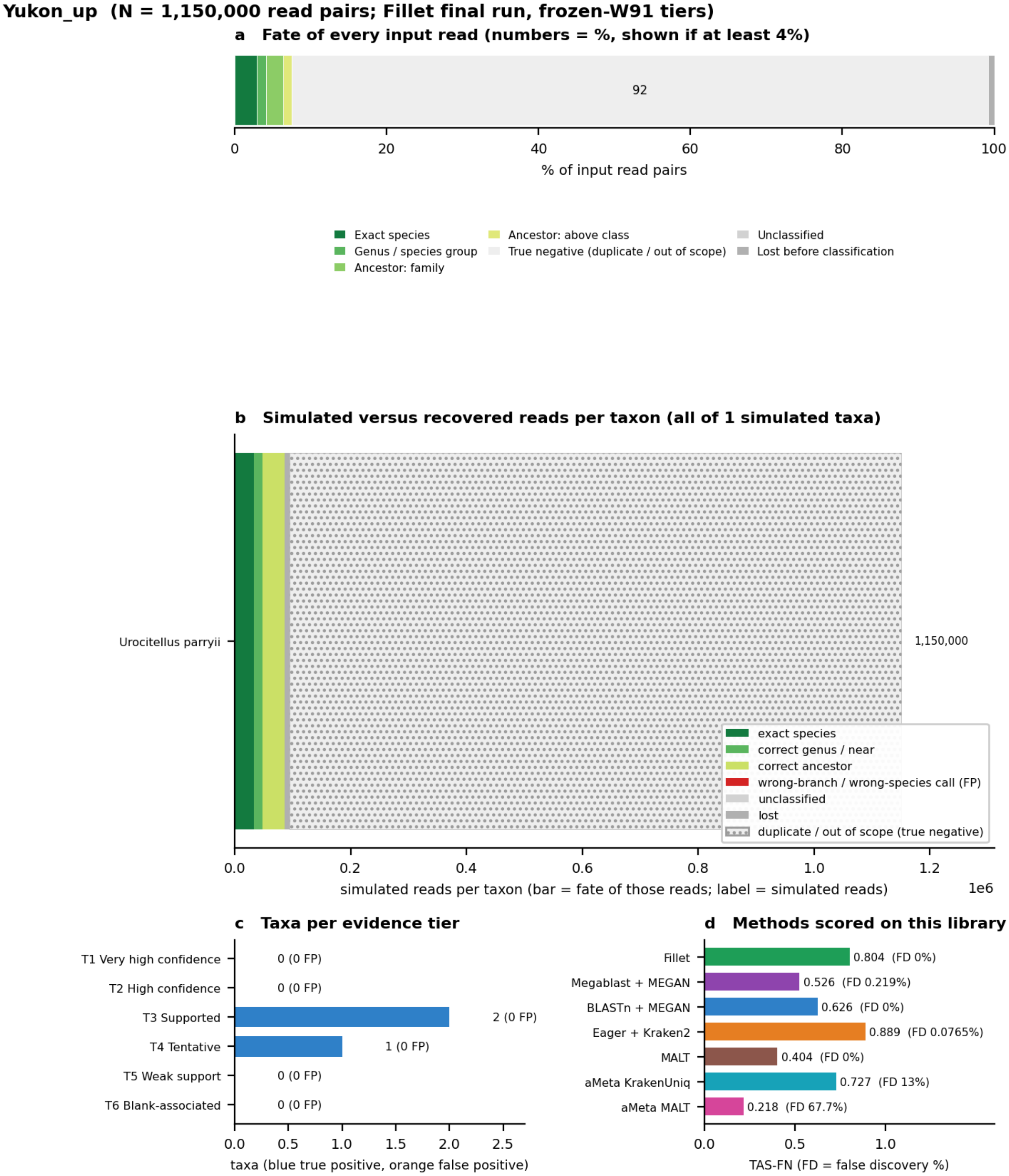


TAS-FN 0.804; TAS (classified) 0.888; false discovery 0.000% of classified reads; classified 90.6% and exact+near 50.5% of unique input. Tiers are the frozen-W91 evidence tiers; Camelidae sp. PDM-2021 counts as a true positive.
Comparators (panel d) exist only for libraries on which they were run and scored (Yukon libraries; BLASTn and megablast also Patagonia); hatched slots are runs planned for journal submission v2 (never zero or imputed).
False-positive (FP) reads = wrong-branch calls plus near calls whose call is not an ancestor of the truth (a wrong species, usually in the correct genus, including a call to the other member of a curated pair).

Supplementary Figure S7. Yukon_up. Panels as in Supplementary Figure S4; panel d shows the BLASTn run of this study (the archived run is compared in Supplementary Figure S2).

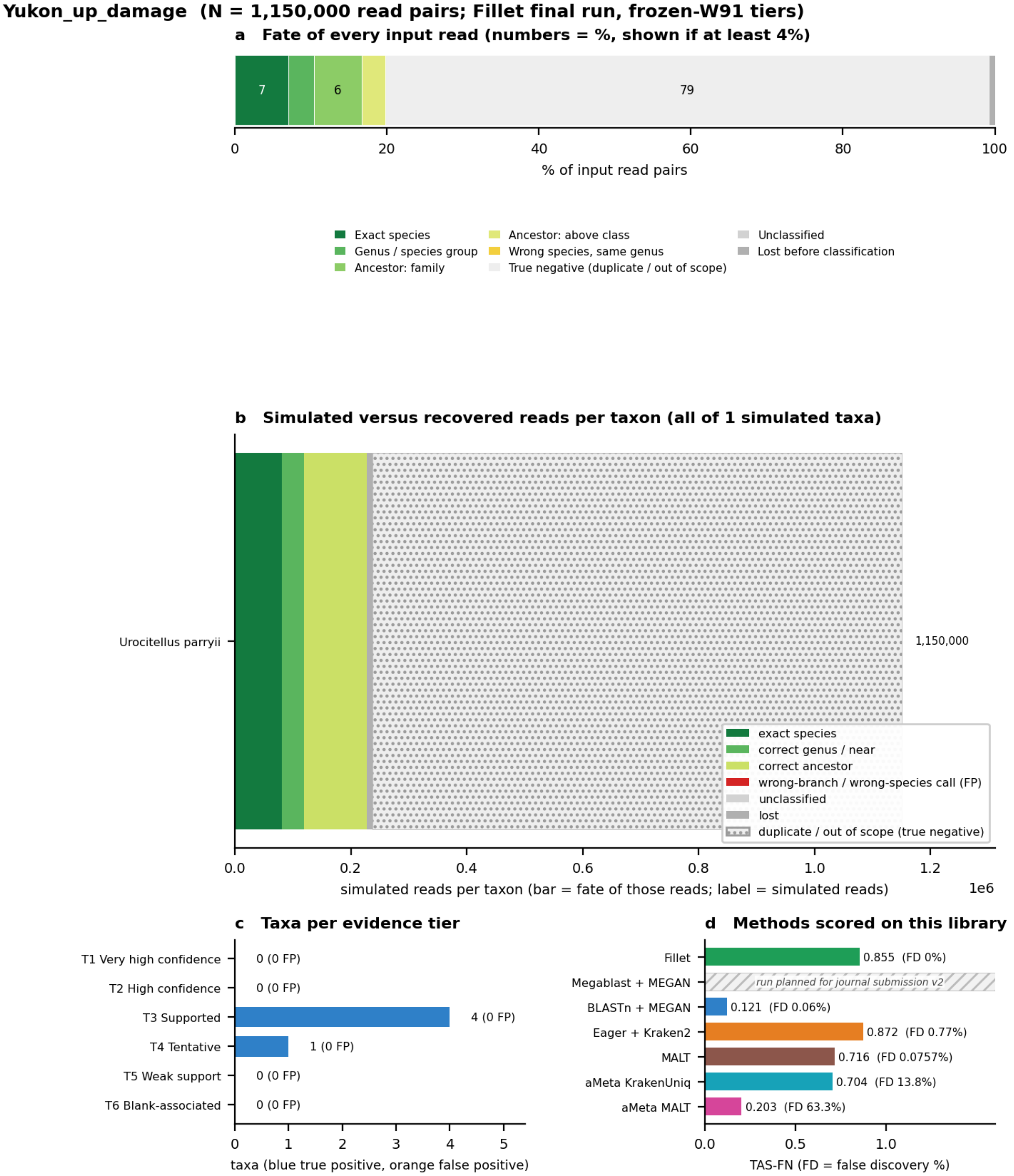


TAS-FN 0.855; TAS (classified) 0.890; false discovery 0.000% of classified reads; classified 96.1% and exact+near 50.5% of unique input. Tiers are the frozen-W91 evidence tiers; Camelidae sp. PDM-2021 counts as a true positive.
Comparators (panel d) exist only for libraries on which they were run and scored (Yukon libraries; BLASTn and megablast also Patagonia); hatched slots are runs planned for journal submission v2 (never zero or imputed).
False-positive (FP) reads = wrong-branch calls plus near calls whose call is not an ancestor of the truth (a wrong species, usually in the correct genus, including a call to the other member of a curated pair).

Supplementary Figure S8. Yukon_up_damage. Panels as in Supplementary Figure S4; panel d shows the archived BLASTn run (nt 2024-04-09), the only one for this library.

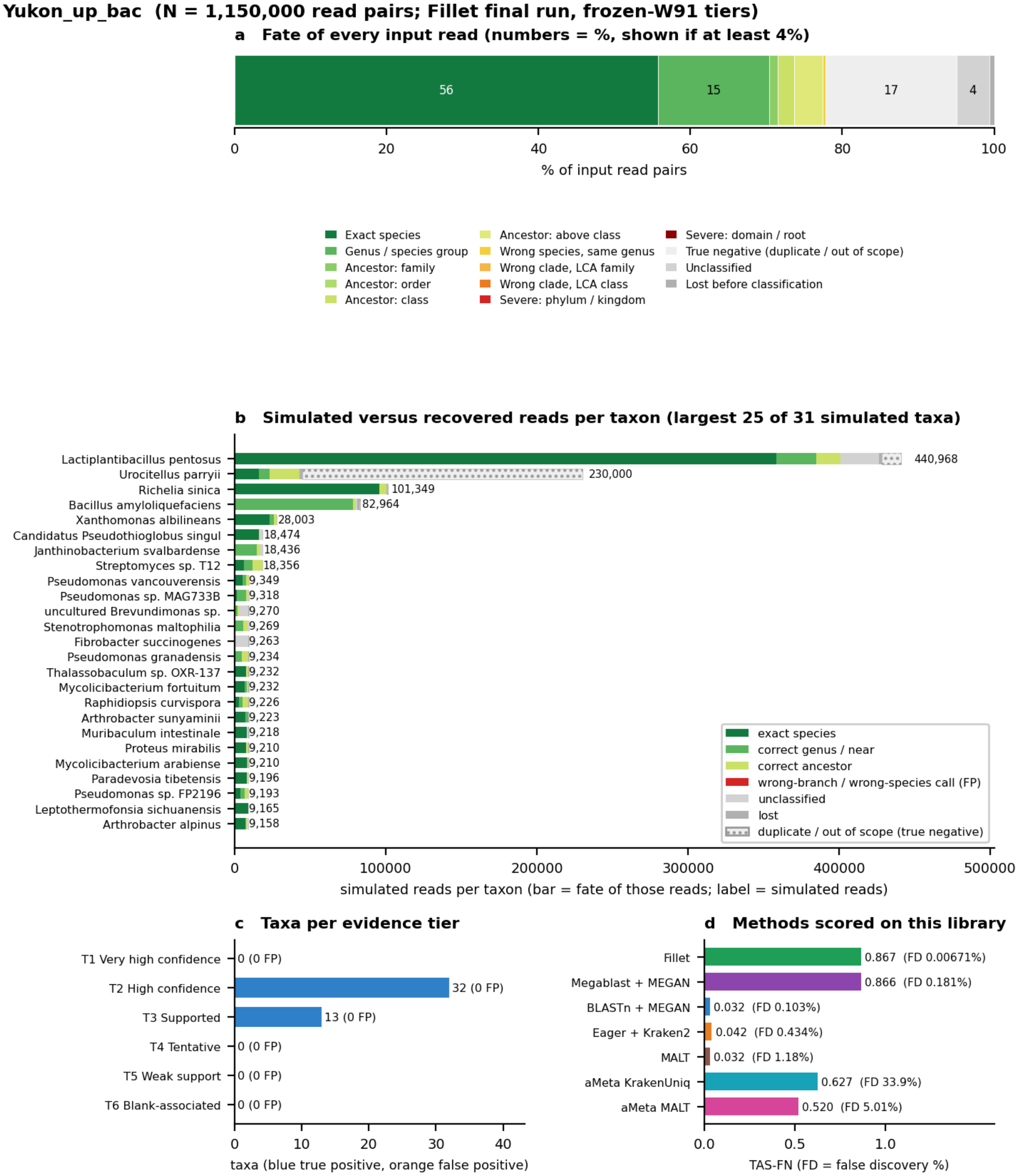


TAS-FN 0.867; TAS (classified) 0.922; false discovery 0.007% of classified reads; classified 94.0% and exact+near 85.4% of unique input. Tiers are the frozen-W91 evidence tiers; Camelidae sp. PDM-2021 counts as a true positive.

Comparators (panel d) exist only for libraries on which they were run and scored (Yukon libraries; BLASTn and megablast also Patagonia); hatched slots are runs planned for journal submission v2 (never zero or imputed).

False-positive (FP) reads = wrong-branch calls plus near calls whose call is not an ancestor of the truth (a wrong species, usually in the correct genus, including a call to the other member of a curated pair).

Supplementary Figure S9. Yukon_up_bac. Panels as in Supplementary Figure S4; panel d shows the BLASTn run of this study (the archived run is compared in Supplementary Figure S2).

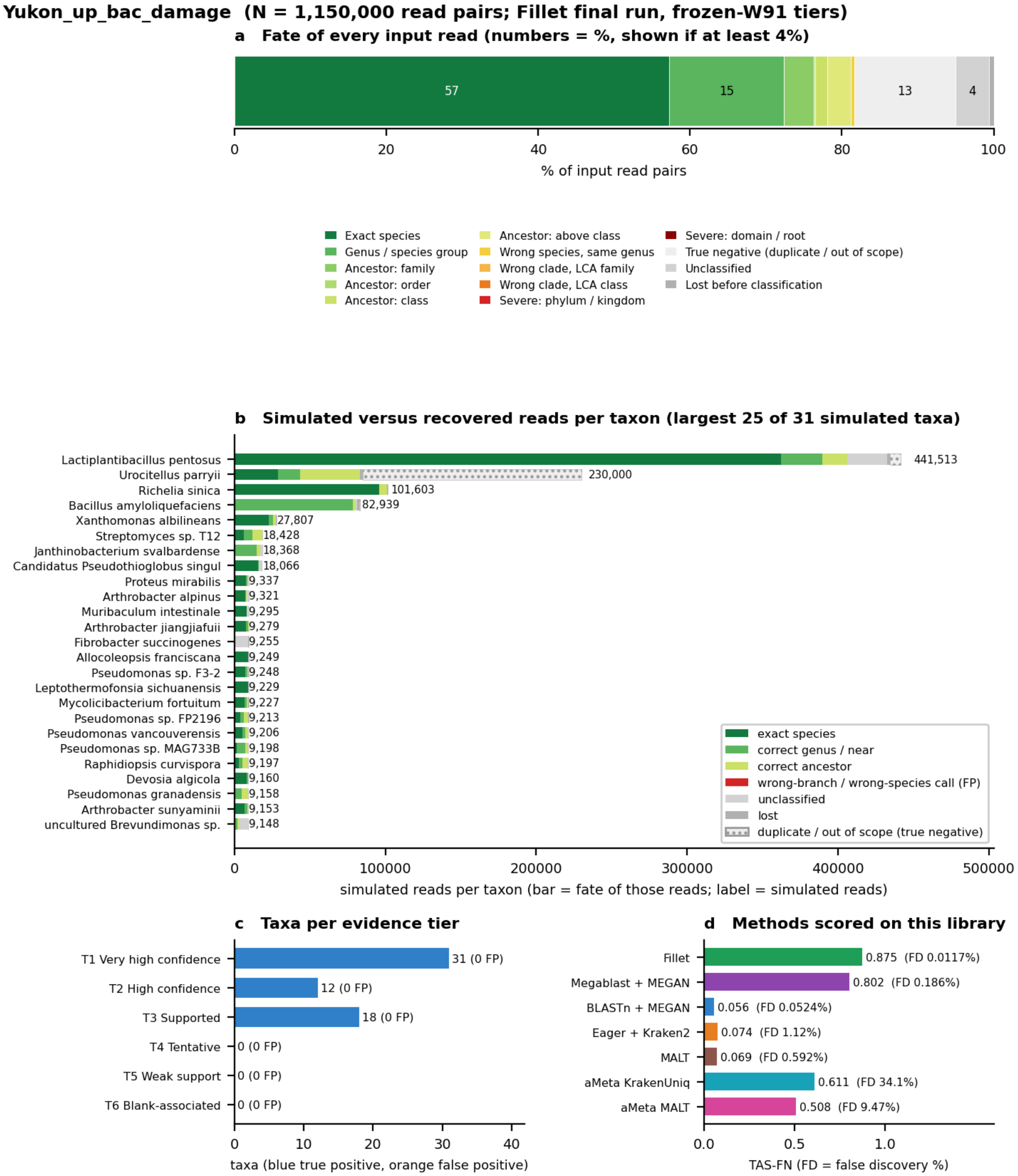


TAS-FN 0.875; TAS (classified) 0.929; false discovery 0.012% of classified reads; classified 94.2% and exact+near 84.0% of unique input. Tiers are the frozen-W91 evidence tiers; Camelidae sp. PDM-2021 counts as a true positive.
Comparators (panel d) exist only for libraries on which they were run and scored (Yukon libraries; BLASTn and megablast also Patagonia); hatched slots are runs planned for journal submission v2 (never zero or imputed).
False-positive (FP) reads = wrong-branch calls plus near calls whose call is not an ancestor of the truth (a wrong species, usually in the correct genus, including a call to the other member of a curated pair).

Supplementary Figure S10. Yukon_up_bac_damage. Panels as in Supplementary Figure S4; panel d shows the BLASTn run of this study (the archived run is compared in Supplementary Figure S2).

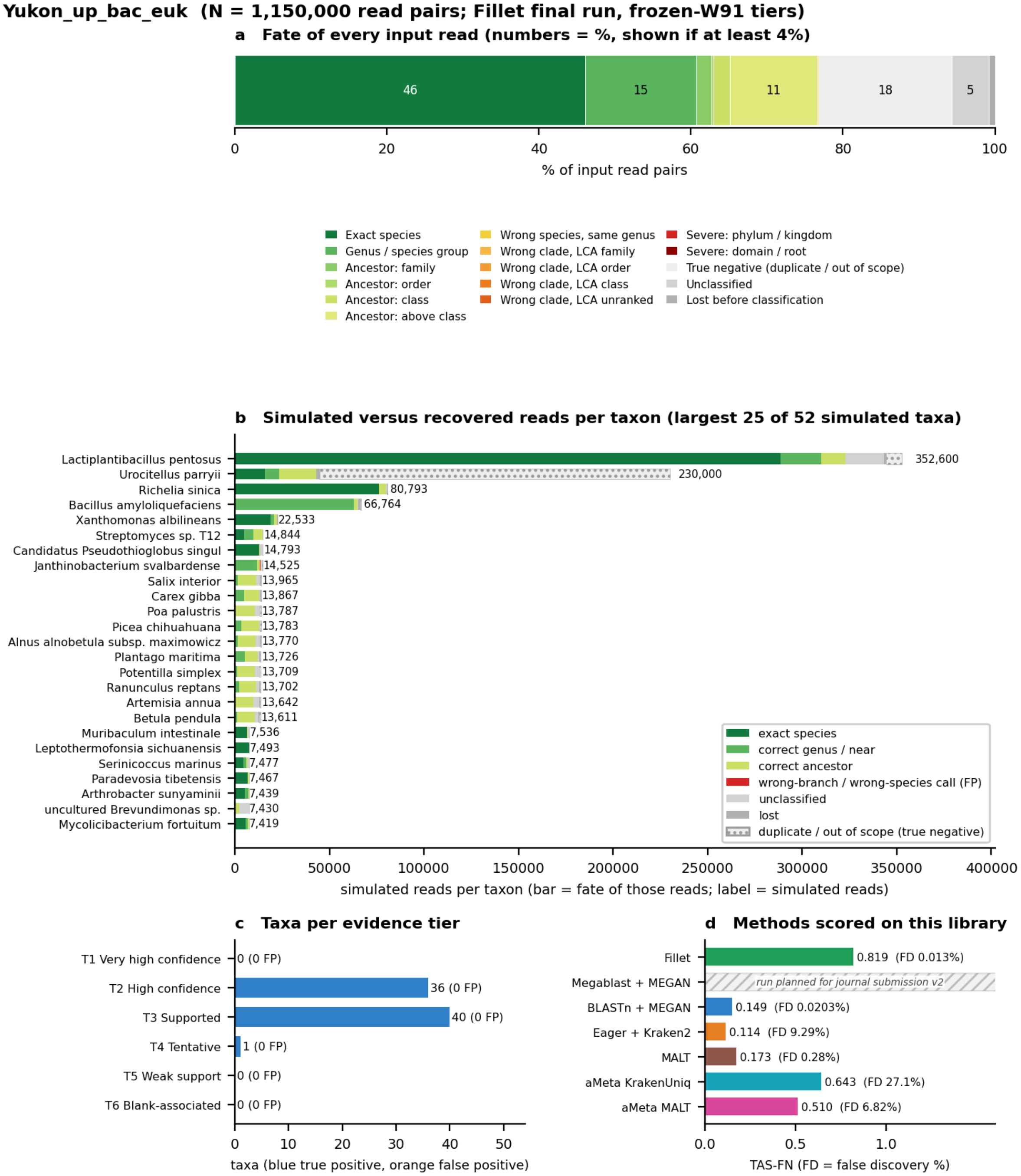


TAS-FN 0.819; TAS (classified) 0.879; false discovery 0.013% of classified reads; classified 93.1% and exact+near 73.8% of unique input. Tiers are the frozen-W91 evidence tiers; Camelidae sp. PDM-2021 counts as a true positive.
Comparators (panel d) exist only for libraries on which they were run and scored (Yukon libraries; BLASTn and megablast also Patagonia); hatched slots are runs planned for journal submission v2 (never zero or imputed).
False-positive (FP) reads = wrong-branch calls plus near calls whose call is not an ancestor of the truth (a wrong species, usually in the correct genus, including a call to the other member of a curated pair).

Supplementary Figure S11. Yukon_up_bac_euk. Panels as in Supplementary Figure S4; panel d shows the BLASTn run of this study (the archived run is compared in Supplementary Figure S2).

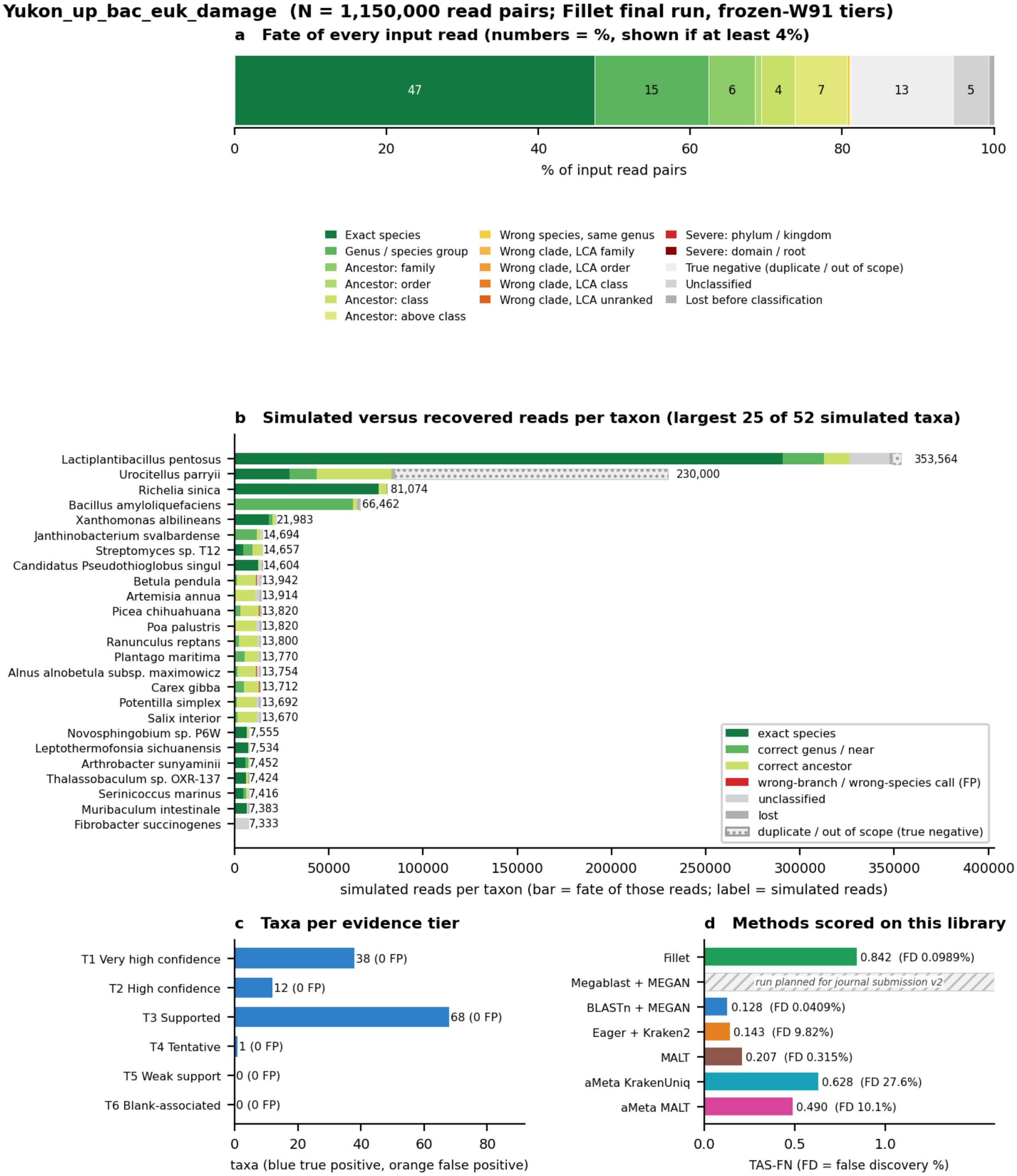


TAS-FN 0.842; TAS (classified) 0.899; false discovery 0.099% of classified reads; classified 93.7% and exact+near 72.6% of unique input. Tiers are the frozen-W91 evidence tiers; Camelidae sp. PDM-2021 counts as a true positive.
Comparators (panel d) exist only for libraries on which they were run and scored (Yukon libraries; BLASTn and megablast also Patagonia); hatched slots are runs planned for journal submission v2 (never zero or imputed).
False-positive (FP) reads = wrong-branch calls plus near calls whose call is not an ancestor of the truth (a wrong species, usually in the correct genus, including a call to the other member of a curated pair).

Supplementary Figure S12. Yukon_up_bac_euk_damage. Panels as in Supplementary Figure S4; panel d shows the archived BLASTn run (nt 2024-04-09), the only one for this library.

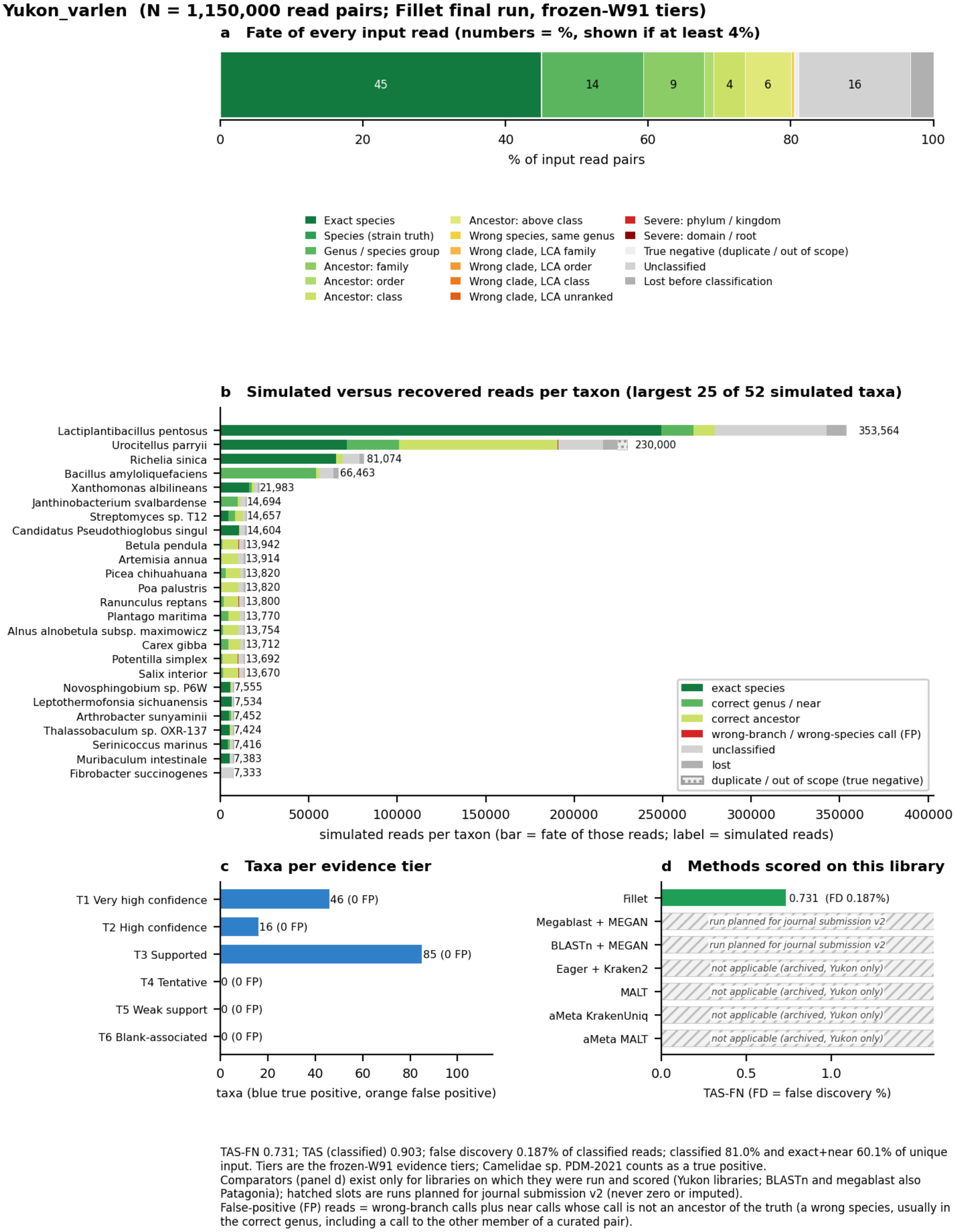


Supplementary Figure S13. Yukon_varlen. Panels as in Supplementary Figure S4.

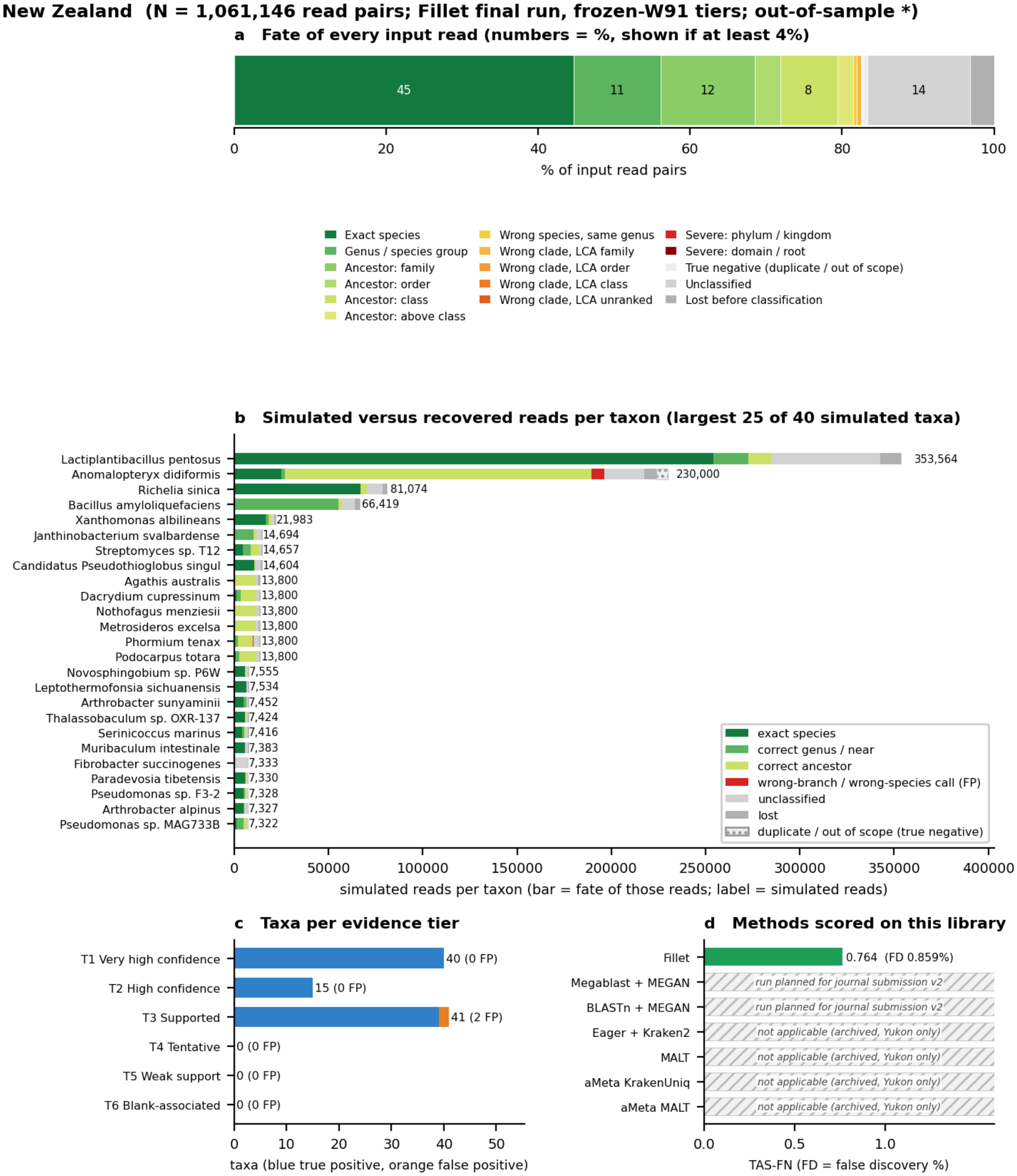


TAS-FN 0.764; TAS (classified) 0.918; false discovery 0.859% of classified reads; classified 83.2% and exact+near 56.9% of unique input. Tiers are the frozen-W91 evidence tiers; Camelidae sp. PDM-2021 counts as a true positive.
Comparators (panel d) exist only for libraries on which they were run and scored (Yukon libraries; BLASTn and megablast also Patagonia); hatched slots are runs planned for journal submission v2 (never zero or imputed).
False-positive (FP) reads = wrong-branch calls plus near calls whose call is not an ancestor of the truth (a wrong species, usually in the correct genus, including a call to the other member of a curated pair).
* Out-of-sample: not used for tuning thresholds.

Supplementary Figure S14. NZ (out-of-sample). Panels as in Supplementary Figure S4.

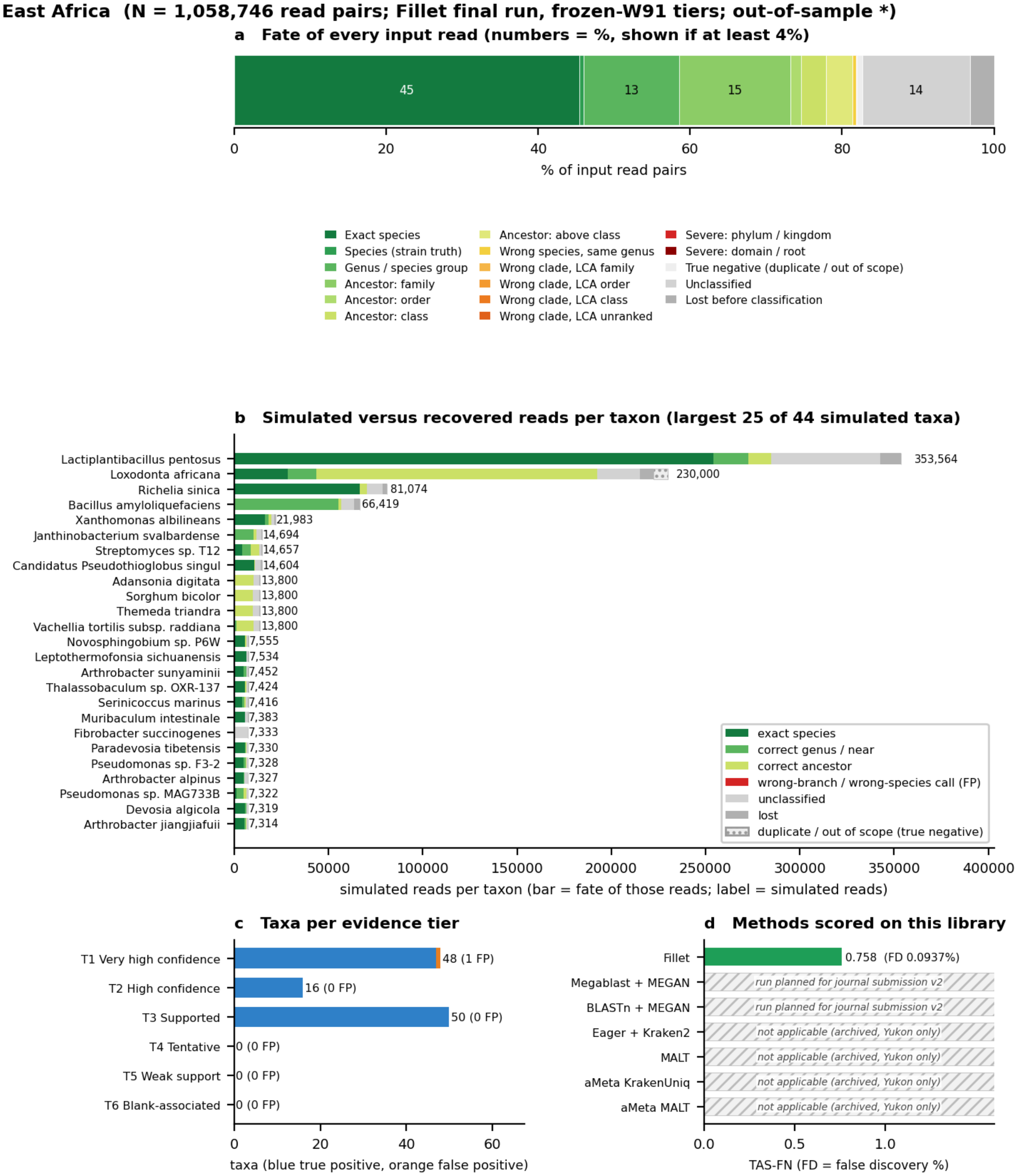


TAS-FN 0.758; TAS (classified) 0.919; false discovery 0.094% of classified reads; classified 82.5% and exact+near 59.4% of unique input. Tiers are the frozen-W91 evidence tiers; Camelidae sp. PDM-2021 counts as a true positive.
Comparators (panel d) exist only for libraries on which they were run and scored (Yukon libraries; BLASTn and megablast also Patagonia); hatched slots are runs planned for journal submission v2 (never zero or imputed).
False-positive (FP) reads = wrong-branch calls plus near calls whose call is not an ancestor of the truth (a wrong species, usually in the correct genus, including a call to the other member of a curated pair).
* Out-of-sample: not used for tuning thresholds.

Supplementary Figure S15. EAfrica (out-of-sample). Panels as in Supplementary Figure S4.

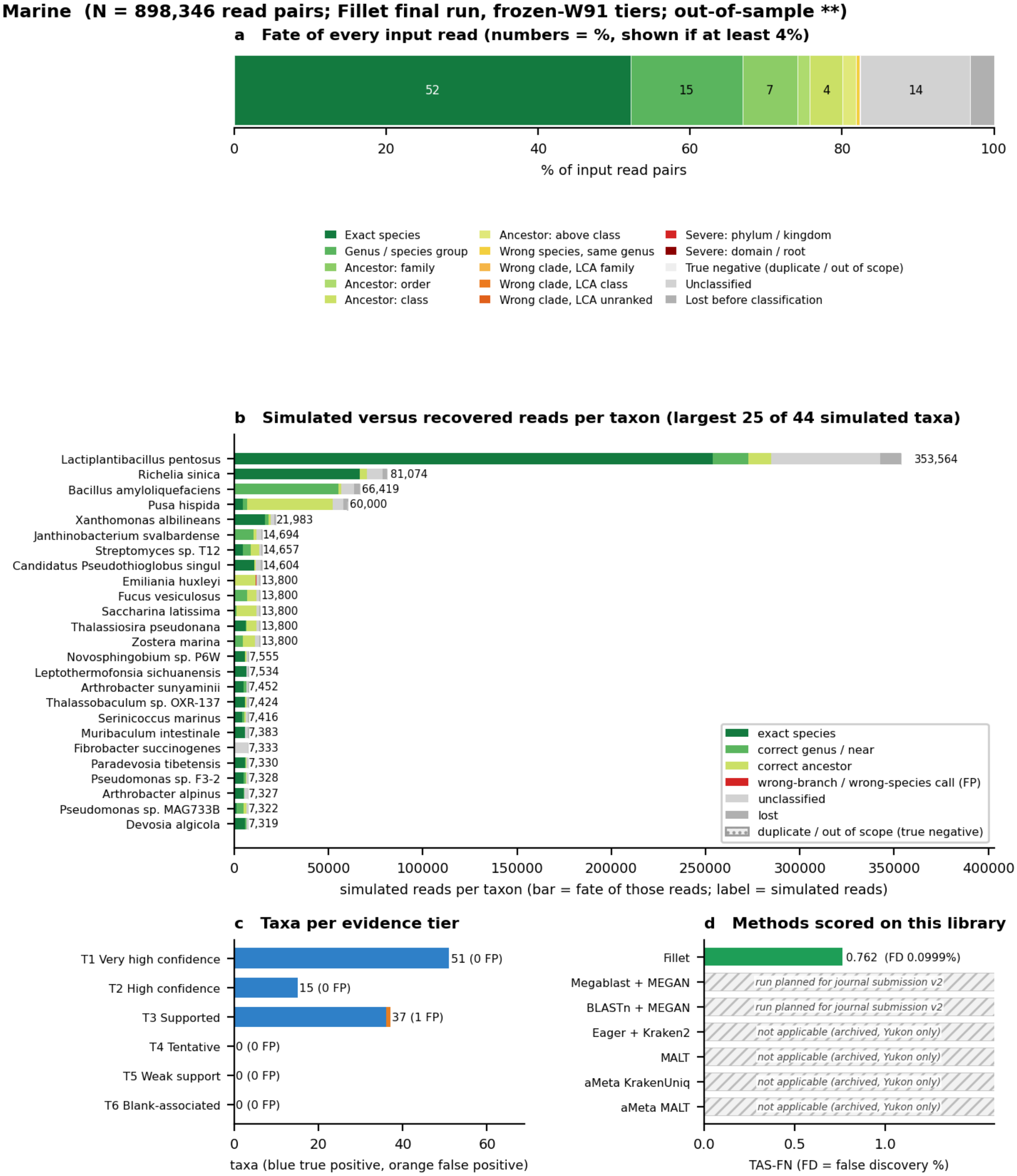



TAS-FN 0.762; TAS (classified) 0.925; false discovery 0.100% of classified reads; classified 82.4% and exact+near 67.4% of unique input. Tiers are the frozen-W91 evidence tiers; Camelidae sp. PDM-2021 counts as a true positive.
Comparators (panel d) exist only for libraries on which they were run and scored (Yukon libraries; BLASTn and megablast also Patagonia); hatched slots are runs planned for journal submission v2 (never zero or imputed).
False-positive (FP) reads = wrong-branch calls plus near calls whose call is not an ancestor of the truth (a wrong species, usually in the correct genus, including a call to the other member of a curated pair).
** Out-of-sample: not used for tuning thresholds, nor for the final tier recalibration (frozen before this library was scored).

Supplementary Figure S16. Marine (Arctic/North Atlantic shelf sediment; out-of-sample, held out from the final tier recalibration). Panels as in Supplementary Figure S4.

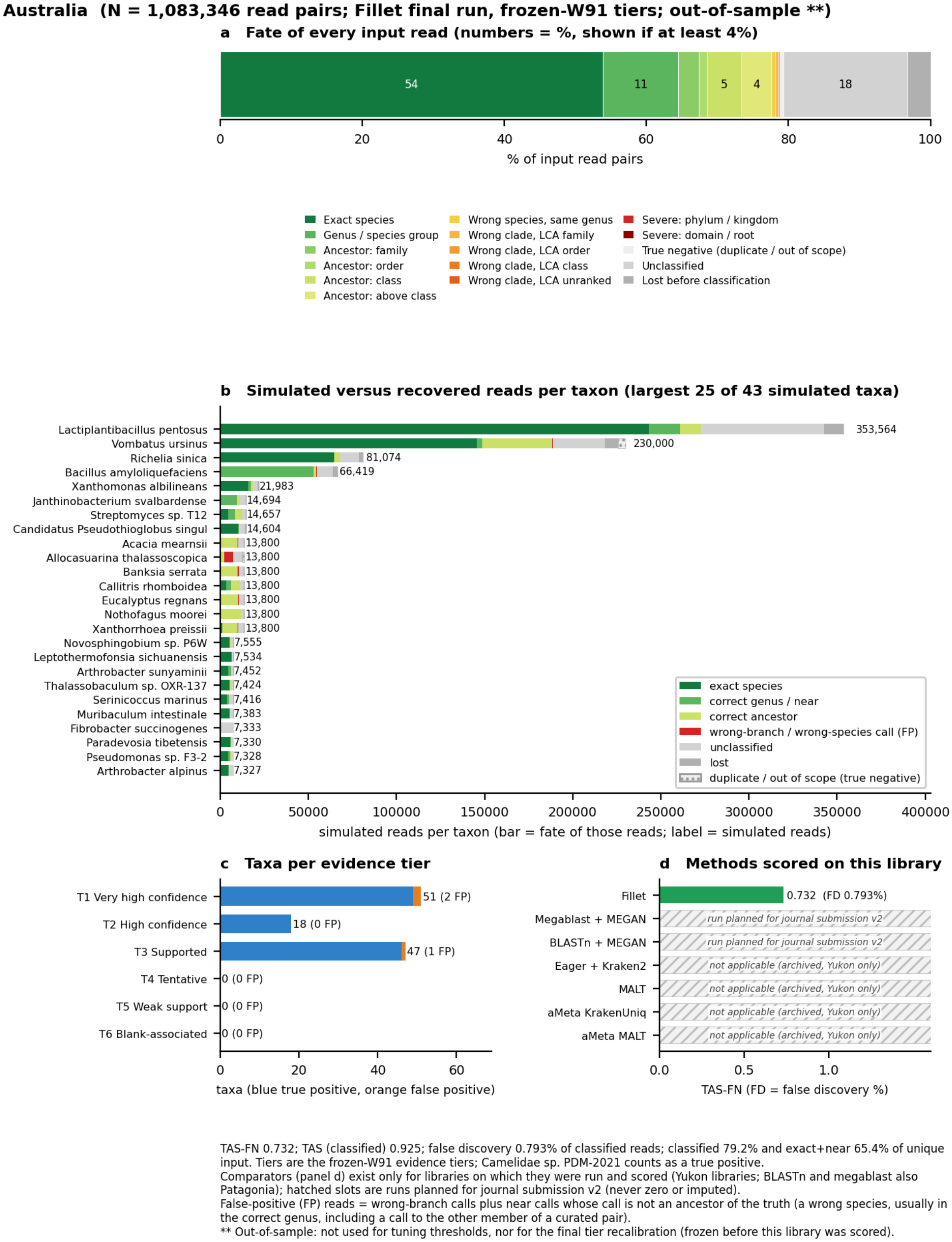


Supplementary Figure S17. Australia (out-of-sample, held out from the final tier recalibration). Panels as in Supplementary Figure S4.

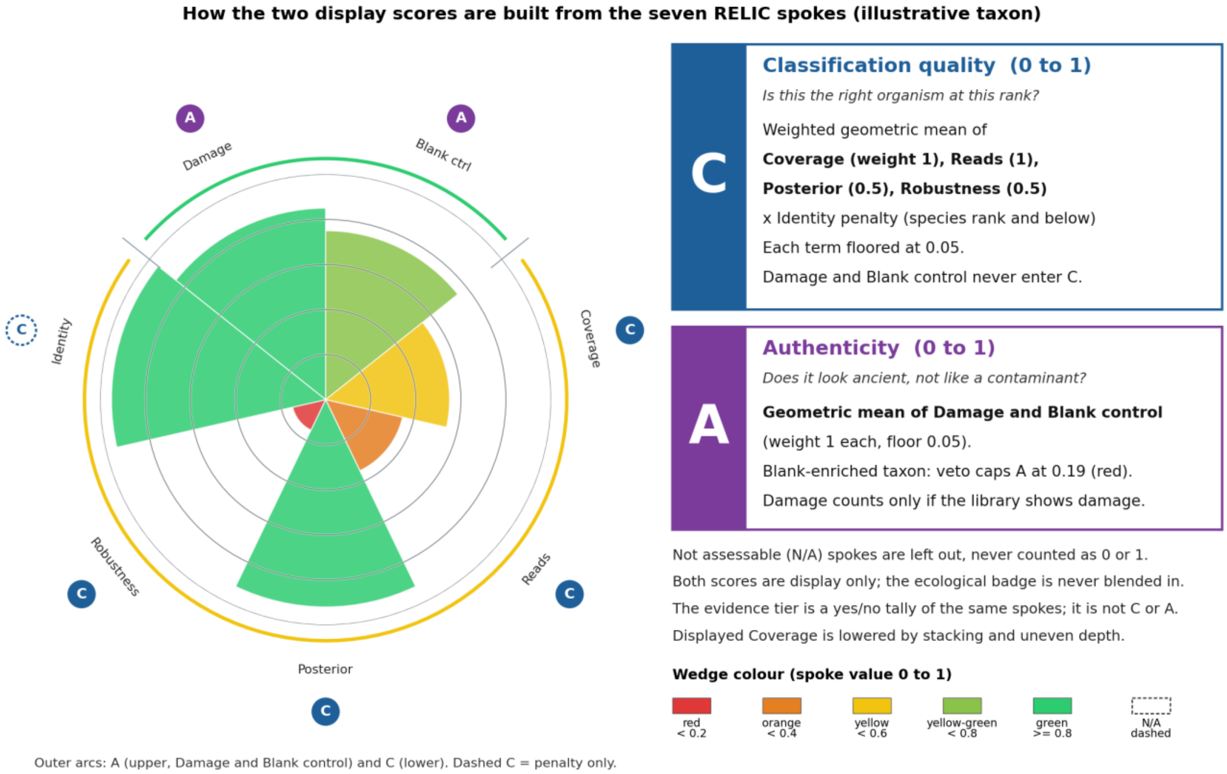


Supplementary Figure S18. How the RELIC display scores are built (illustrative values, not a real taxon). Wedge colour gives the spoke value (red $< 0.2$, orange $< 0.4$, yellow $< 0.6$, yellow-green $< 0.8$, green $\geq 0.8$; dashed outline, not assessable). C is the weighted geometric mean of Coverage, Reads, Posterior and Robustness, with an Identity penalty at species rank and below; A is the geometric mean of Damage and Blank control, capped at 0.19 for blank-enriched taxa. Both are display only. Definitions: S1.11.

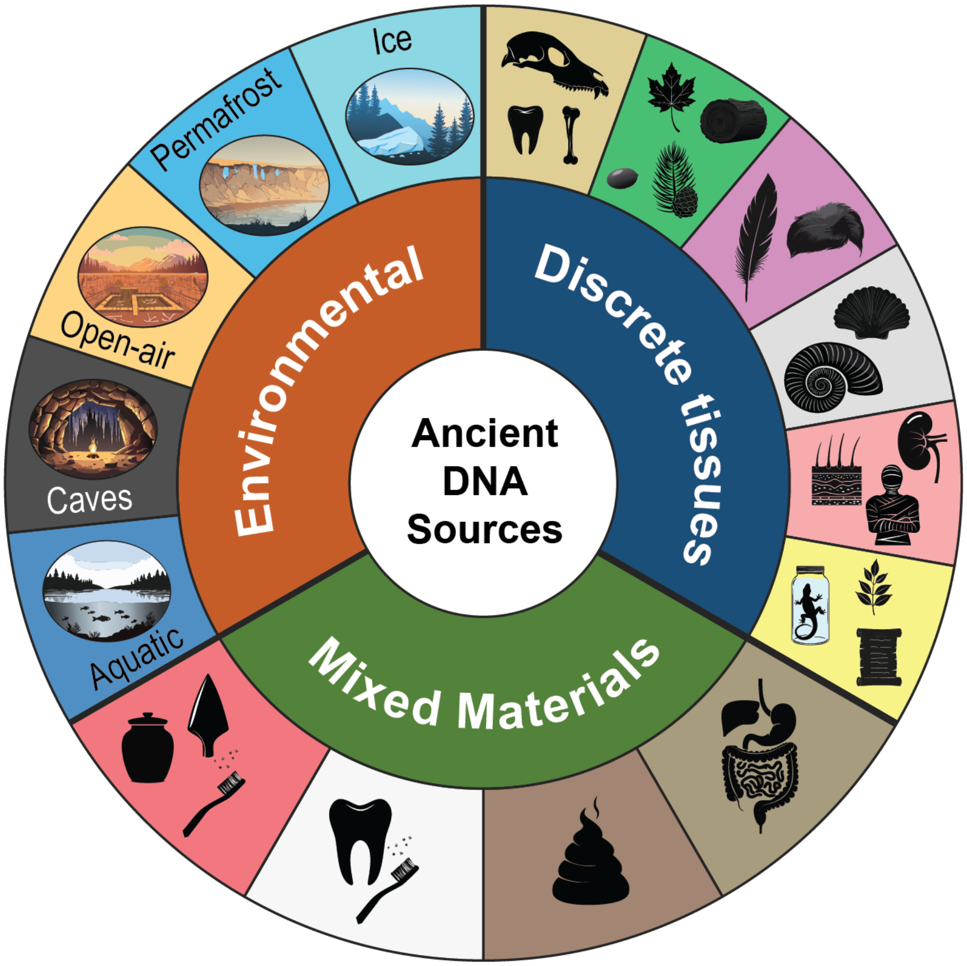


Supplementary Figure S19. Sources of ancient DNA: environmental (sediments and soils), mixed materials (residues, dental calculus, coprolites, gut contents) and discrete tissues (bone, teeth, plant remains, hair, shells and similar). The simulated libraries are analogues of these types by community structure (Table S9), not simulated materials.
